# More Variability, Less Diversity: Resolving the Heterogeneity Paradox in Aggregative Multicellularity through Reduced Heritability

**DOI:** 10.64898/2026.12.03.771286

**Authors:** J. Admin Cordoba de León, Eugenio Azpeitia, Luis R. Figueroa Martínez, Haydeé Contreras-Peruyero, L. Leticia Ramírez Ramírez

## Abstract

Multicellular organisms arise either by aggregation of free-living cells, producing genetically heterogeneous individuals, or by clonal division of a single ancestral cell, producing genetically uniform individuals. Because each aggregative individual can form from a different combination of cells, this heterogeneity should, in principle, produce greater diversity in multicellular forms than does clonal multicellularity. Paradoxically, aggregative organisms exhibit a lower degree of morphological diversity than clonal organisms. A prevailing explanation for this paradox is kin selection theory, which argues that high genetic relatedness, associated with low genetic heterogeneity, facilitates cooperation and coordinated development, enabling the evolution of a greater diversity of multicellular forms. In contrast, low genetic relatedness, associated with high genetic heterogeneity, can promote competition and constrain the range of forms that can evolve. However, another potential explanation for this paradox is that genetic heterogeneity itself may affect not only the generation of multicellular variation but also its transmission across generations. Aggregative organisms form de novo in each generation. Consequently, different individuals may contain different combinations of cells with distinct properties and may therefore develop different multicellular patterns. Such patterns may be difficult to reproduce across generations, potentially reducing their heritability. This raises the possibility that the same heterogeneity that promotes variation also constrains its inheritance, without requiring fitness differences among variants. Using in silico models of clonal and aggregative multicellularity, represented by homogeneous and heterogeneous cell populations, respectively, we show that heterogeneity in cell–cell adhesion increases the diversity of multicellular patterns that can arise while simultaneously reducing the heritability of individual patterns—even when adhesion properties are held constant across generations. Thus, heterogeneity in cell adhesion inversely couples the generation and inheritance of multicellular variation. This intrinsic constraint on the transmission of variation could help explain the lower morphological diversity of aggregative compared with clonal multicellularity, independently of selection.

**Impact Summary:** The Modern Synthesis has provided a remarkably successful framework for understanding the evolution of biological systems through natural selection. According to this framework, the evolution of a trait requires three conditions: phenotypic variation, heritability, and differences in fitness among variants. While differences in fitness have been extensively studied, evolutionary developmental biology has greatly advanced our understanding of how phenotypic variation arises. Yet, the presence of phenotypic variation and differences in fitness among variants do not, by themselves, fully explain evolutionary outcomes. The transmission of variation across generations is equally essential. In this context, it is worth asking whether some evolutionary trajectories fail to emerge not because they are developmentally infeasible or selectively disadvantageous, but because the underlying variation cannot be reliably transmitted across generations. We explore this possibility in the context of the evolution of multicellularity. Multicellular organisms can develop through two main modes: clonal development, in which a multicellular individual arises from a single ancestral cell, and aggregative development, in which previously independent cells come together to form a multicellular individual. Aggregation can bring together genetically different cells with distinct properties, potentially allowing a wider range of multicellular patterns to emerge. Yet aggregative organisms appear to have evolved a more limited diversity of body forms than clonal organisms. Here, we propose an explanation that does not rely on natural selection, based on how the mechanisms underlying multicellular pattern formation affect the inheritance of multicellular patterns. Using computational models, we show that heterogeneity in a single fundamental property—cell–cell adhesion—increases the diversity of multicellular patterns that can arise, while simultaneously reducing the reproducibility of those patterns across simulated generations. In other words, the same heterogeneity that generates variation also undermines its transmission. Our findings suggest that investigating how the mechanisms that generate biological variation also influence its intergenerational transmission may reveal previously overlooked constraints on evolutionary processes.

## Introduction

The rise of multicellular organisms was arguably the most remarkable of the major transitions in the evolutionary history of life (Herron et al., 2022; Smith & Szathmary, 1997). It gave birth to a new level of biological organization that transformed life on Earth and raised the ceiling on morphological, ecological and taxonomic diversity (Knoll, 2011; Ruiz-Trillo et al., 2007; Smith & Szathmary, 1997; Tong et al., 2022).

This diversity is partly shaped by how cells become organized within multicellular collectives. In particular, different cell types can be arranged into specific spatial patterns (Basu et al., 2005; Carrillo et al., 2025; Kim et al., 2020; Ruiz & Chen, 2008). A rich collection of such multicellular patterns has been described to date, highlighting the diverse ways in which cells can be spatially organized to produce multicellular structures (Kim et al., 2020; Tsai et al., 2022). Thus, the mechanisms that regulate this organization are a fundamental source of multicellular diversity.

One basic mechanism capable of generating many forms of patterned multicellularity is differential cell adhesion (i.e., differences in adhesion between cells). In particular Glazier & Graner (1992,1993), through in silico models, demonstrated that differential adhesion between two cell types alone is sufficient to generate a wide repertoire of spatial patterns. Based on these results, one might expect that greater heterogeneity in cell–cell adhesion could generate a greater diversity of multicellular forms, as different cellular assemblages may adopt distinct spatial configurations.

Yet this expectation contrasts sharply with the empirical reality. Multicellular lineages can be broadly divided into two categories: clonal lineages, which arise from a single founder cell and are genetically homogeneous, and aggregative lineages, which form through the physical assembly of genetically distinct cells and are inherently heterogeneous. Strikingly, clonal lineages have evolved a remarkable diversity of body plans, including those found in plants, fungi, and metazoans, whereas aggregative organisms have not achieved a comparable degree of morphological diversity (Márquez-Zacarías et al., 2021; Pentz et al., 2014, 2020, 2022). Why, then, do clonal organisms exhibit a greater diversity of multicellular forms despite their lower within-individual genetic heterogeneity?

This difference in the morphogenetic potential of clonal and aggregative multicellular organisms is commonly explained by kin selection theory (Hamilton, 1964a, 1964b; Pentz et al., 2020). This theory argues that the high genetic relatedness among the cells of clonal organisms aligns their evolutionary interests, limits the potential for within-organism conflict, and thereby facilitates the evolution of altruistic and cooperative traits, including division of labor (Michod & Nedelcu, 2004; Michod & Roze, 2001; Pentz et al., 2020). By contrast, aggregative groups consist of cells with low genetic relatedness, which is expected to generate conflicts of interest and favor the emergence of cheater strategies. Such conflicts may undermine the cooperation and functional integration required for the development of more elaborate multicellular forms (Strassmann et al., 2000). Thus, under kin selection theory, the high relatedness of clonal multicellularity facilitates the evolution of multicellular forms, whereas the low relatedness of aggregative multicellularity has the opposite effect.

However, the potential effect of genetic heterogeneity inherent to aggregative multicellularity on intergenerational reproducibility of phenotypes has received comparatively less attention. Genetic heterogeneity can translate into variation in cell properties that influence how cells interact and organize to form multicellular patterns, such as cell–cell adhesion. Consequently, when aggregates form de novo in each generation, given the parent’s heterogeneous composition, each new offspring may be made up of different combinations of cells with distinct properties, potentially giving rise to patterns that differ from the parental phenotype. Thus, heterogeneity may also affect how reliably patterns are reproduced across generations. Importantly, in this scenario, variation and heritability are not independent: the same cellular properties that shape the generation of multicellular patterns—in this case, differential cell–cell adhesion—also influence how reliably those patterns are transmitted across generations. Heterogeneity could therefore expand the morphological diversity accessible to aggregative organisms while simultaneously reducing the heritability of individual multicellular patterns. This raises a fundamental evolutionary question: could the same mechanism that generates variation in a trait also constrain its heritability—that is, could more variation come at the cost of less heritability? If so, such an effect could represent an intrinsic constraint on the evolutionary potential of aggregative multicellularity, independent of kin selection, and potentially apply to other biological traits whose variation and heritability depend on the same underlying mechanism.

Here, we explore this possibility using in silico models of multicellular pattern formation in clonal and aggregative organisms, modeled as homogeneous and heterogeneous cell populations, respectively. Specifically, we test whether increasing cell–cell adhesion heterogeneity among cell types increases pattern diversity while reducing the heritability of individual patterns. By doing so, we determine whether genetic heterogeneity can impose an intrinsic constraint on the evolutionary potential of aggregative multicellularity by limiting the reproducibility of multicellular patterns across generations, potentially explaining the difference in morphological diversity between aggregative and clonal organisms without invoking selection.

## Methods

### Computational model of multicellular patterns

To simulate the formation of multicellular patterns, we used the Cellular Potts Model (CPM), implemented in CompuCell3D v4.6.0, an open-source simulation environment for multicellular biological systems (Swat et al., 2012) that has been used to model cell aggregates (e.g. Mora Van Cauwelaert et al., 2015). Each aggregate consisted of 64 haploid cells of two types, A and B (32 each), initially arranged in a checkerboard configuration within a 100 × 100-pixel lattice. In CPM, cell rearrangements are simulated stochastically, with acceptance probabilities determined by changes in the effective energy of the system, *ΔH*. Effective energy, *H*, combines cell–cell contact energies, *J*, with volume and surface-area constraints that keep cells approximately rounded. Differential cell adhesion was implemented through these contact energies, with lower values corresponding to stronger adhesion. To ensure that cells remained within the aggregate, the cell–medium contact energy was fixed at 200, at least twice the maximum mean contact energy among cells. To prevent simulations from becoming trapped in suboptimal pattern configurations associated with local minima of the effective energy, we used annealing cycles (details in Supplementary Methods).

### Homogeneous and heterogeneous morphospaces

To characterize pattern diversity, we generated homogeneous and heterogeneous morphospaces describing the same three classes of cell–cell interactions: AA, AB, and BB. In the homogeneous scenario, all cells of a given type were assumed to share the same adhesion properties, corresponding to a single allele of a cell-type-specific adhesion protein. Each cell–cell interaction was then characterized by a contact energy determined by the combination of alleles carried by the interacting cells. Hence, the contact energies were *J_a1a1_*, *J_a1b1_* and *J_b1b1_*, corresponding to AA, AB, and BB contacts, respectively. Each *J* parameter independently took one of 11 values, *J* ∈ {*1*,*10*,*20*, …,*100*}, resulting in 11³=1,331 parameter combinations. Each combination of contact energies was used to simulate an aggregate, yielding a multicellular pattern (i.e., the spatial arrangement of cell types within the aggregate). We defined the morphospace as the set of 1,331 patterns generated across these combinations.

In the heterogeneous morphospace, each cell type was represented by two allelic variants of the adhesion protein, *a1* and *a2* for type A and *b1* and *b2* for type B. This configuration resulted in ten distinct pairwise interaction energies among the four variants: three class AA interactions (*J_a1a1_*, *J_a1a2_* and *J_a2a2_*), four class AB interactions (*J_a1b1_*, *J_a1b2_*, *J_a2b1_* and *J_a2b2_*), and three class BB interactions (*J_b1b1_*, *J_b1b2_*, and *J_b2b2_*). For each of the 1,331 parameter combinations, the ten heterogeneous interaction energies were independently sampled from Gamma distributions, with the mean of each distribution set to the homogeneous interaction energy of its corresponding class (AA, AB, or BB) and the standard deviation fixed at 20. Thus, each heterogeneous parameter combination had the same three mean interaction energies as its corresponding homogeneous combination, but distinct values for the ten individual cell–cell interactions. We refer to this within-class variation in contact energies as adhesion heterogeneity, in contrast with the homogeneous morphospace, where all interactions of the same class share the same contact energy. For each combination of *J* values, ten independent replicates (CPM simulations) were performed for homogeneous and ten for heterogeneous populations, yielding ten replicate morphospaces per condition, each containing one pattern per combination (1,331 patterns).

### Topological analysis of multicellular patterns

To analyze the spatial organization of multicellular patterns, we used topological data analysis, an applied mathematics approach that can characterize spatial patterns by capturing the shape, connectivity, and multi-scale organization of spatial data, and has been used for biological phenomena (Amézquita et al., 2020), including cell aggregates (Bhaskar et al., 2023; Singh et al., 2023). CPM configurations were converted into point clouds using the centroid coordinates of individual cells, and three representations of each pattern were analyzed: the complete aggregate and the configurations formed exclusively by cells of type A or B.

We characterized spatial organization using persistent homology with Vietoris–Rips filtration. The maximum filtration radius was set to 100 pixels, corresponding to the size of the simulation domain; this value was sufficient to capture full connectivity of the point clouds. Persistence diagrams summarize how topological features—*H_0_* and *H_1_* classes—appear (born) and disappear (die) across the filtration scale. *H_0_* classes correspond to connected components (groups of cells that remain connected across scales), whereas *H_1_* classes correspond to loops (empty regions enclosed by cells). From these diagrams, we computed, at each filtration radius, the number of *H_0_* and *H_1_* classes that were still alive (i.e., the Betti numbers *β_0_* and *β_1_* at each radius).

Topological distances among patterns were quantified using the *p* = *1* Wasserstein distance between persistence diagrams. The resulting distance matrices were subjected to hierarchical clustering using average linkage, which produces a dendrogram summarizing the topological relationships among patterns. Analyses were performed using GUDHI v3.8.0 and SciPy v1.15.3. Further details of the TDA procedures are provided in Supplementary Methods.

### Quantification of pattern diversity

To estimate pattern diversity, we compared the resulting dendrograms. For each pair of homogeneous and heterogeneous replicate morphospaces, we combined their topological distances into a joint dendrogram and recorded, at each bifurcation, whether clusters contained homogeneous patterns, heterogeneous patterns, or both. We also aligned dendrograms by parameter combination and compared the number of clusters across linkage distances. Cluster numbers at each linkage distance were compared with Mann–Whitney U tests. Analyses were performed in Python using SciPy v 1.17.1, NumPy v 2.4.6, DuckDB v 2.0.0, Matplotlib v3.10.9, Pandas v3.0.3, Seaborn v0.13.2.

### Quantification of pattern reproducibility

First, we compared pairwise Wasserstein distances among patterns within morphospaces using a reduced five-level grid: *J* ∈ {*1*, *25*, *50*, *75*, *100*} yielding 5³=125 contact energy combinations. For each combination and condition, we performed 100 independent simulations. In heterogeneous populations, each simulation used a new draw from the Gamma distributions with those means, so that simulations shared only the mean contact energies; in homogeneous populations, contact energies were fixed across simulations. We used these distances to assess whether patterns generated under the same mean contact energies were more variable in heterogeneous than in homogeneous morphospaces—an indication of lower reproducibility. Pairwise distance distributions were compared with Mann–Whitney U tests, and differences in the variability of *H_0_* and *H_1_* were assessed with the Conover squared-ranks test. All analyses except the Conover squared-ranks were performed in Python (Matplotlib v3.10.9, Numpy v2.4.6, Pandas v3.0.3, SciPy v1.17.1, Seaborn v0.13.2). The Conover squared-ranks test was performed in R v4.5.3 (ANSM5 1.1.1, data.table v1.18.6.1)

Second, we compared parental and F1 patterns generated with identical contact energies to assess whether patterns are reproduced across generations. For each of the 125 mean contact energy combinations, we generated ten independent replicates in heterogeneous populations, each corresponding to a new draw from the Gamma distributions, yielding ten sets of exact contact energies with the same means. In homogeneous populations, contact energies are fixed, so we used a single replicate per combination; preliminary checks showed negligible variation across homogeneous replicates. For each replicate, we performed 100 parental and 100 F1 simulations, and computed pairwise Wasserstein distances between the 100 parental and the 100 F1 patterns of that replicate. Pairwise distance distributions were then compared between conditions using Mann–Whitney U tests. Finally, using the same simulations, we compared the ratio of F1 to parental variance in *H_0_* and *H_1_* between conditions using a studentized bootstrap-t procedure with the test statistic:

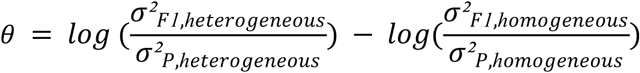

where *σ²* is the variance of the number of *H_o_* and *H_1_* among the 100 parental (P) or filial (F1) simulations. Analyses were performed in Python (NumPy v2.4.6, pandas v3.0.3, SciPy v1.17.1, Seaborn v0.13.2, PyArrow v25.0.0 and Matplotlib v3.10.9). Full procedural details are provided in the Supplementary Methods.

## Results

### 1. Pattern diversity in homogeneous and heterogeneous aggregates

To explore how heterogeneity in cell adhesion influences multicellular pattern diversity, we simulated aggregates of 64 haploid cells of two types, A and B (32 each). Each cell type expressed a single cell-adhesion protein. With two cell types, cell–cell interactions fell into three classes: AA, AB, and BB. Each interaction was characterized by a contact energy that depended on the combination of proteins in the interacting cells. Stronger adhesion was represented by lower contact energy values. Differential cell adhesion was therefore determined by the contact energies between cells.

In homogeneous (clonal) populations, each cell type carried a single allele, so each interaction class comprised a single interaction (i.e., a single contact energy). Their contact energies could take one of 11 values (1, 10, 20, …, 100), yielding 11³=1,331 parameter combinations, which defined the morphospace. In heterogeneous (aggregative) populations, each cell type carried two alleles, so each class comprised multiple interactions (i.e., multiple contact energies), one per allele pair (e.g., *a1* − *a1*, *a1* − *a2*, and *a2* − *a2* for AA). Individual energies were drawn from distributions whose means matched the corresponding homogeneous values (SD = 20), introducing variation in contact energies within each class, which we refer to as adhesion heterogeneity. Thus, differences in pattern diversity between conditions reflect within-class variation in contact energies (see Methods for details).

To assess whether heterogeneity in cell adhesion leads to greater diversity in multicellular patterns, we used Topological Data Analysis (TDA). TDA quantifies differences between patterns by comparing their persistence diagrams, which summarize their spatial organization. Specifically, persistence diagrams capture two spatial features: groups of connected cells (*H_0_*) and loops formed by the spatial arrangement of cells (*H_1_*). We computed topological distances between persistence diagrams separately for *H_0_* and *H_1_*, using either the complete aggregate or the 32 A or 32 B cells separately (see Methods for details).

Before comparing pattern diversity between heterogeneous and homogeneous conditions, we assessed whether they produced distinct patterns. To do so, we compared pairwise Wasserstein distances between persistence diagrams, which quantify differences in the spatial organization of patterns (see Methods for details). If the two conditions produce distinct sets of patterns, distance distributions should be more similar within than between conditions. Consistent with this expectation, distributions from independent heterogeneous and homogeneous morphospaces differed more from each other (mean pairwise D = 0.041–0.162) than distributions from replicate morphospaces of the same type (mean pairwise D = 0.006–0.018, permutation test, p = 1.1 × 10⁻⁵ in all cases; Suppl. S6). We also assessed whether the overall distributions of pairwise distances differed between conditions, which would further suggest that homogeneous and heterogeneous aggregates generate distinct sets of patterns. Indeed, the pooled distributions of distances among heterogeneous and homogeneous patterns differed significantly (pooled D = 0.040–0.162, permutation test over morphospaces, p = 1.1 × 10⁻⁵ in all cases; Suppl. S6). These differences were consistent across cell configurations (complete aggregate, the 32 A cells, or the 32 B cells) and homology dimensions (*H_0_* or *H_1_*). Together, these results suggest that heterogeneous and homogeneous aggregates generate distinct sets of multicellular patterns.

To determine whether the differences between patterns generated under heterogeneous and homogeneous conditions translate into differences in pattern diversity, we performed hierarchical clustering based on pairwise topological distances and quantified the number of clusters using three complementary approaches: (i) combined dendrograms of paired homogeneous and heterogeneous morphospaces, counting homogeneous and heterogeneous clusters at each bifurcation point (K; Suppl. S7.1-S7.4); (ii) dendrograms aligned by their tips and compared at each linkage distance (Suppl. S7.5-S7.8); and (iii) dendrograms with normalized heights compared at equivalent relative positions (Suppl S7.9-S7.12, see Methods for details). If heterogeneous patterns were distributed across more clusters, they would occupy a broader region of pattern space, indicating greater diversity.

At the root, all 1,331 patterns formed a single cluster in both conditions, whereas at the tips, each pattern formed an individual cluster, yielding 1,331 clusters. Thus, differences in cluster number could only occur at intermediate positions along the dendrograms. We hypothesized that heterogeneous morphospaces would contain more clusters at these positions and tested this using one-tailed Mann–Whitney U tests at each position. The number of clusters was significantly greater in heterogeneous than in homogeneous morphospaces at most intermediate positions (Figure 1b). This pattern was robust across cell configurations (complete aggregate, the 32 A cells, or the 32 B cells), homology dimensions (*H_0_* or *H_1_*), linkage method, and approaches used to quantify clusters (see Suppl. S7). Consistent with these observations, the ratio of heterogeneous to homogeneous clusters was greater than 1 at most intermediate positions, and approached or equaled 1 near the roots and tips (Figure 1c). Together, these results indicate greater pattern diversity in heterogeneous aggregates.

**Figure 1.**
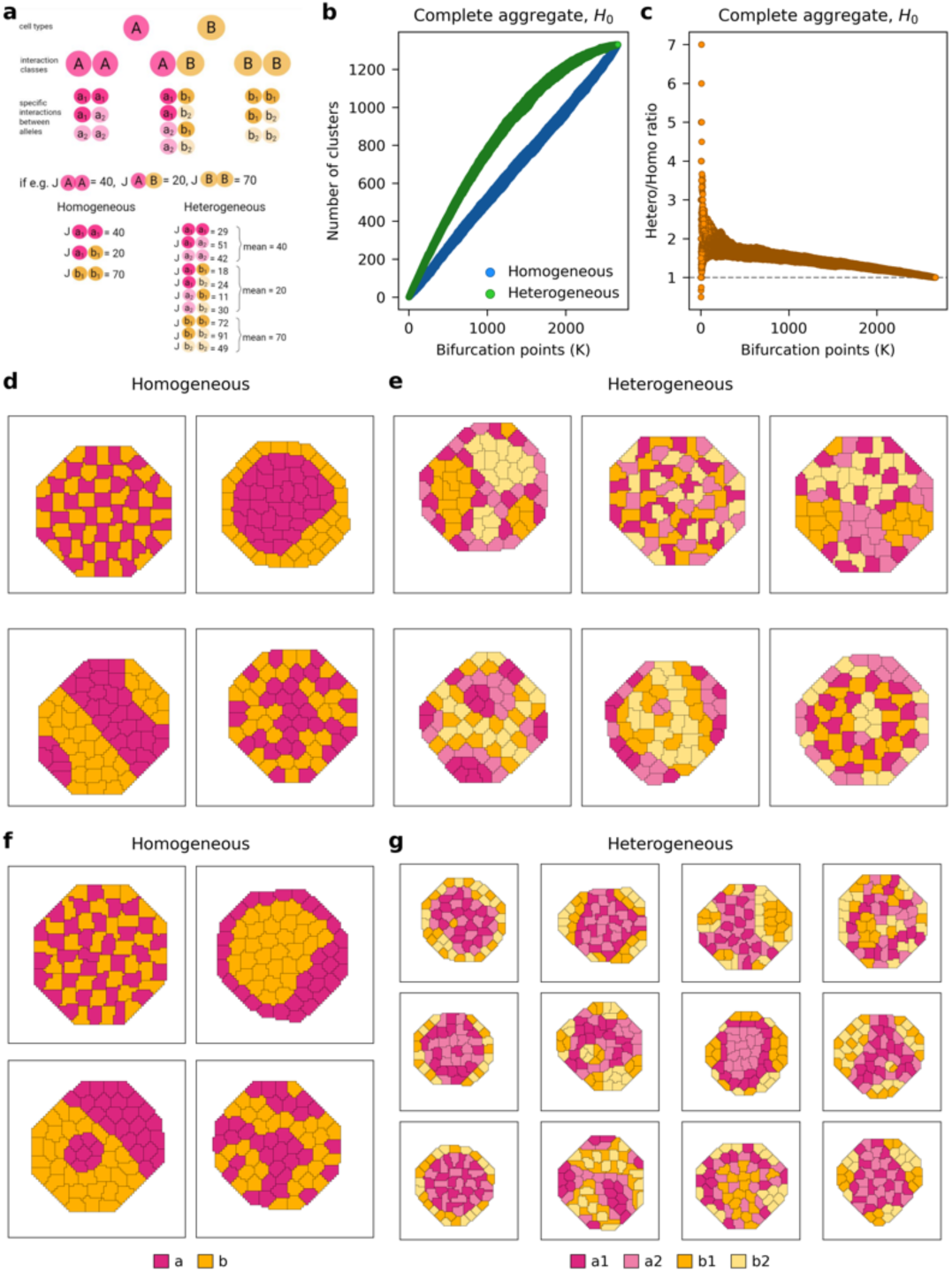
Heterogeneous adhesion generates a broader repertoire of multicellular patterns than homogeneous adhesion. (a) Schematic representation of the homogeneous and heterogeneous multicellular models. Each aggregate consists of two cell types (A and B), yielding three interaction classes (AA, AB, and BB). In homogeneous systems, all cells of a given type carry a single allele (*a_1_* or *b_1_*), so all interactions within a class share an identical contact energy (J). In heterogeneous systems, each cell type is represented by two allelic variants (*a_1_*/*a_2_* for type A; *b_1_*/*b_2_* for type B). Because cells are haploid, each individual cell carries only one allele, yielding ten distinct pairwise interaction energies among the four alleles. These individual interaction energies are sampled from distributions whose mean matches the homogeneous J value for that class (illustrated below for means of 40, 20, and 70 for AA, AB, and BB, respectively). (b–c) Comparison of multicellular pattern diversity between homogeneous and heterogeneous morphospaces using TDA and hierarchical clustering. Results are shown for the complete aggregate and topological class *H_0_*. (b) Number of clusters at each bifurcation point (K) along the combined dendrograms, from root to leaves, for homogeneous (blue) and heterogeneous (green) morphospaces. (c) Ratio of the number of clusters in heterogeneous to homogeneous morphospaces at each bifurcation point. The dashed line marks a ratio of 1. (d–g) Multicellular patterns at biologically meaningful dendrogram cut-offs. (d) Patterns found in the four clusters at the third bifurcation point (K = 3) of homogeneous dendrograms, corresponding to the checkerboard, engulfment, complete sorting, and partial sorting patterns described by Glazier and Graner (1993). (e) Patterns found in the six clusters at the linkage distance equivalent to K = 3 in a representative heterogeneous dendrogram; many do not correspond to the four Glazier–Graner categories. (f) Patterns found in the eight clusters at the seventh bifurcation point (K = 7) of homogeneous dendrograms. (g) Patterns found in the twelve clusters at the linkage distance equivalent to K = 7 in a representative heterogeneous dendrogram; again, several patterns fall outside the Glazier–Graner categories. Color legend: Homogeneous aggregates contain cell types A (magenta) and B (amber); heterogeneous aggregates contain alleles *a_1_* (magenta), *a_2_* (light pink), *b_1_* (amber), and *b_2_* (light yellow).

To further assess this conclusion, we examined patterns at biologically meaningful dendrogram cut-offs. These cut-offs were defined as the first points along the homogeneous dendrograms at which all clusters contained patterns corresponding to one of the four categories described by Glazier and Graner (1993): engulfment, complete sorting, partial sorting, or checkerboard. At the third bifurcation, when the dendrograms first contained four clusters, some homogeneous dendrograms already met this criterion. At this point, *p*-values were significant (0.00005–0.021), indicating differences between conditions. Notably, at the equivalent linkage distance, most heterogeneous dendrograms contained six clusters, some of which did not correspond to any of the four Glazier–Graner patterns (Figure 1d,e). At later bifurcations, an increasing proportion of homogeneous dendrograms met this criterion. By the seventh bifurcation (eight clusters), approximately one third of the homogeneous dendrograms fulfilled it. At this point, differences in cluster number between conditions were significant (*p* = 0.0001–0.00004). At the equivalent linkage distance, most heterogeneous dendrograms contained eleven clusters, some of which again did not correspond to the four patterns (Figure 1f,g). Thus, homogeneous aggregates exhibited a narrower range of clustering outcomes, whereas heterogeneous aggregates produced more clusters at equivalent linkage distances, some corresponding to patterns beyond the Glazier–Graner categories. Together, our results indicate that heterogeneity in cell adhesion increases the diversity of multicellular patterns.

### 2. Pattern heritability in homogeneous and heterogeneous aggregates

Our previous results showed that heterogeneous aggregates exhibited greater pattern diversity than homogeneous aggregates. We next asked whether this diversity is reproducible across generations, as lower reproducibility would suggest lower heritability. To address this question, we focused on patterns generated under the same combination of mean contact energies. We considered five values (1, 25, 50, 75, and 100) for the mean contact energy of each interaction class, yielding 125 combinations. For each combination, we performed 100 independent simulations of homogeneous and 100 of heterogeneous aggregates. In each heterogeneous simulation, a new set of contact energies was sampled from the corresponding Gamma distributions, using the selected values as distribution means.

We compared pattern variability between conditions using two complementary approaches. First, we calculated pairwise topological distances between persistence diagrams for pairs of homogeneous patterns and pairs of heterogeneous patterns under each combination. Second, we compared the dispersion in the number of connected components (*H_0_*) and loops (*H_1_*) across filtration radii between conditions, using the Conover squared-ranks test (see Methods for details). Because these topological descriptors capture features of the spatial organization of cell patterns, greater dispersion in their values indicates greater variation. Together, these analyses provided a first assessment of whether adhesion heterogeneity affects pattern reproducibility. If heterogeneity does not substantially affect pattern reproducibility, pairwise topological distances and the dispersion in *H_0_* and *H_1_* would be expected to be similar between heterogeneous and homogeneous patterns. Conversely, greater distances and dispersion among heterogeneous patterns would suggest that variation in individual contact energies increases pattern-to-pattern variability, even when the mean contact energies defining a single point in the morphospace are held constant.

Both analyses showed greater variability in heterogeneous aggregates. Pairwise topological distances were significantly greater in heterogeneous aggregates for most of the 125 adhesion combinations examined (Figure 2a). Similarly, dispersion in *H_0_* and *H_1_* was significantly greater in heterogeneous than in homogeneous aggregates across most combinations and intermediate filtration radii (Figure 2b). At the extremes of the filtration range, topological descriptors take the same value for every pattern (see Supplementary Methods), so dispersion was necessarily similar between conditions. These results were robust across cell configurations (complete aggregate, the 32 A cells, or the 32 B cells) and homology dimensions (*H_0_* or *H_1_*), although the effects were weaker when *J_a1b1_* = 1 (see Suppl. S2, S8-S9). This weaker effect may reflect how adhesion heterogeneity was parameterized (see Discussion). Together, these analyses support our hypothesis that adhesion heterogeneity could reduce pattern reproducibility by increasing variability, even when mean contact energies are held constant.

**Figure 2.**
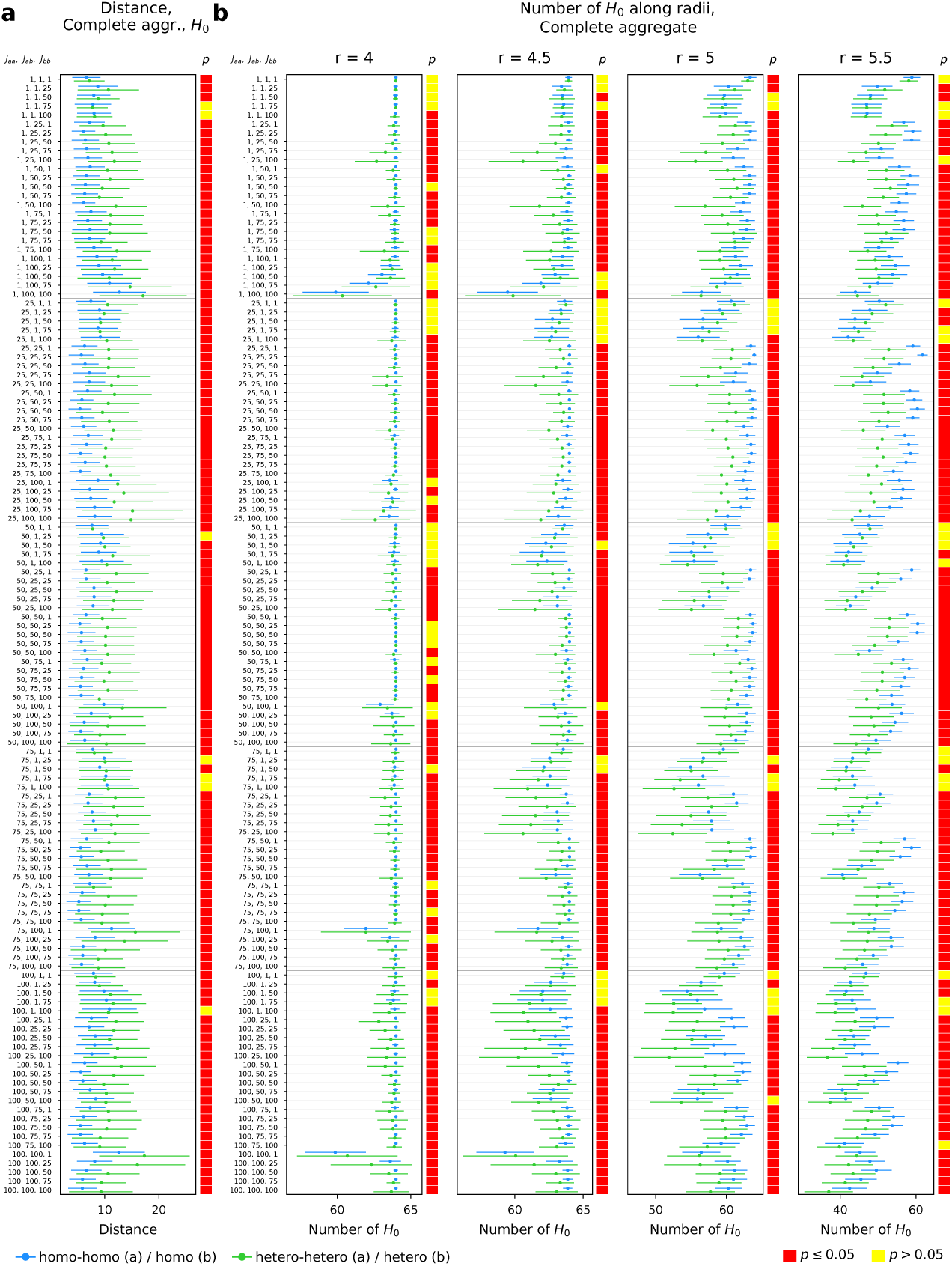
Heterogeneous adhesion increases pattern variability at equal mean contact energies. (a) Mean ± SD of pairwise topological distances among homogeneous patterns (blue) and among heterogeneous patterns (green). The colored squares to the right of the panel indicate the p-value of the Mann–Whitney U test: red indicates *p* ≤ *0*.*05*, meaning that distances among heterogeneous patterns are significantly larger than among homogeneous patterns; yellow indicates *p* > *0*.*05*. (b) Mean ± SD of the number of *H_0_* features in homogeneous (blue) and heterogeneous (green) aggregates at four intermediate filtration radii (*r* = 4, 4.5, 5 and 5.5). Each plot corresponds to a single radius. The colored squares to the right of each plot indicate the p-value of the Conover test: red indicates *p* ≤ *0*.*05*, meaning that the dispersion in the number of *H_0_* features is larger on heterogeneous than on homogeneous aggregates; yellow indicates *p* > *0*.*05*. Results in all panels are shown for the complete aggregate and topological class *H_0_*. In both panels, each row represents one of the 125 contact energy combinations, labelled by its contact energies (*J_aa_*, *J_ab_*, *J_bb_*).

The greater variability among heterogeneous aggregates under the same mean contact energies raises the question of whether multicellular patterns can be reliably reproduced across generations. Because allele frequencies are not expected to change substantially between successive generations, we assumed that the contact energies associated with each allele remain unchanged. However, because in natural populations aggregates form anew through cell aggregation in each generation, the relative frequencies of cells carrying each allele need not remain the same within each aggregate.

In the model, this scenario was implemented as follows. First, the total number of cells of each type (A and B) and the contact energies associated with the cell-cell interactions remained constant across generations. In heterogeneous aggregates, each parental aggregate comprised exactly 16 cells carrying each allele within each cell type (*a1*, *a2*, *b1*, and *b2*), ensuring that all parental aggregates had the same allelic composition. In contrast, the number of cells carrying each allele could differ among F1 aggregates, because each F1 cell was independently assigned one of the two alleles of its type with equal probability. This allowed us to assess whether adhesion heterogeneity, by generating variation in allelic composition among F1 aggregates, reduces the reproducibility of parental patterns across generations, as may occur in natural populations.

We used the same 125 combinations of mean contact energies as before. For each combination, we independently sampled ten sets of individual contact energy values from the corresponding Gamma distributions, preserving their means. Each set was then used to generate 100 parental and 100 F1 aggregates. Homogeneous aggregates, with fixed contact energy values, were not resampled. We then compared all pairwise topological distances and the variability in the number of topological features (*H_0_* and *H_1_*) between parental and F1 patterns. Greater distances and variability in F1 relative to parental patterns indicate lower intergenerational pattern reproducibility.

Topological distances and variability in the number of topological features (measured as F1-to-parental variance ratios) were generally greater between parental and F1 patterns in heterogeneous than in homogeneous aggregates, although differences in variability in the number of topological features were not always statistically significant (Figure 3a,b). These results were robust across cell configurations (complete aggregate, the 32 A cells, or the 32 B cells) and homology dimensions (*H_0_* or *H_1_*; see Suppl. S10-S11). Taken together, our results suggest that adhesion heterogeneity generates a greater diversity of multicellular patterns but also reduces their reproducibility across generations.

**Figure 3.**
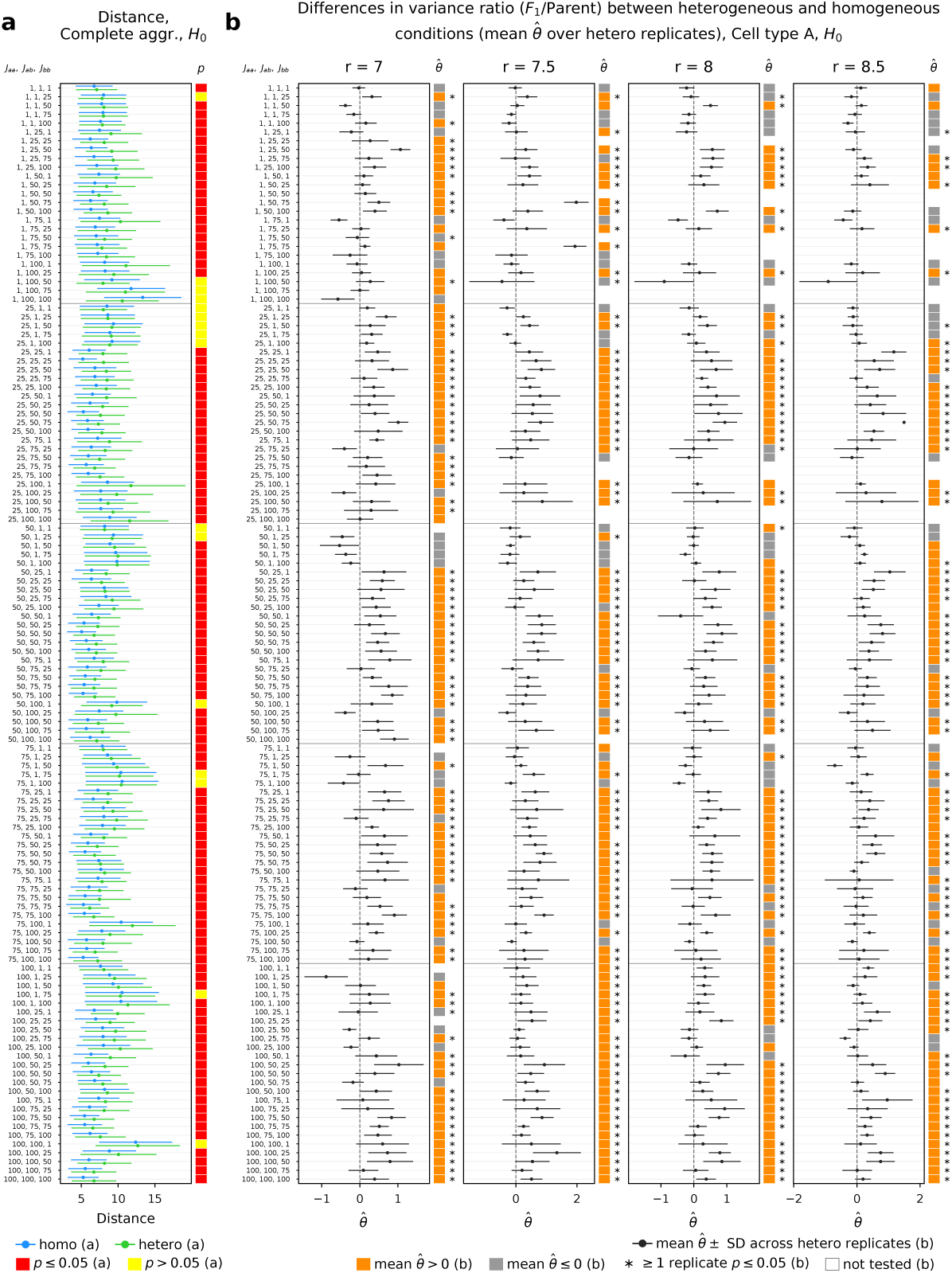
Heterogeneous adhesion reduces the reproducibility of patterns from parents to F1. (a) Mean ± SD of pairwise topological distances between parental and F1 patterns in homogeneous (blue) and heterogeneous (green) aggregates. Results are shown for the complete aggregate. The colored squares to the right indicate the p-value of the Mann–Whitney U test: red *p* ≤ *0*.*05* indicates that distances between parental and F1 patterns are significantly larger in heterogeneous than in homogeneous aggregates; yellow indicates *p* > *0*.*05*. (b) Mean ± SD of differences between heterogeneous and homogeneous conditions in the F1-to-parental variance ratio of the number of *H_0_* features at four filtration radii (*r* = 7, 7.5, 8 and 8.5). Results are shown for cell type A. Each plot corresponds to a single radius. The difference is measured using the test statistic *θ^* (see Methods), which represents the difference in the log-ratios of F1-to-parental variances between heterogeneous and homogeneous conditions. Values of *θ^* > *0* indicate that variance increases more from parents to F1 in heterogeneous than in homogeneous aggregates. Mean ± SD are computed across the ten heterogeneous replicates. The dashed line marks *θ^* = *0*. Orange boxes on the right of the panel show the cases where mean *θ^* > *0*. White boxes mark groups that were not tested because the number of features was constant or nearly so. Asterisks mark the cases in which at least one test of the ten replicates was statistically significant (*p* ≤ *0*.*05*). In both panels, results are shown for topological class *H_0_* and each row is one of the 125 contact energy combinations, labelled by its contact energies (*J_aa_*, *J_ab_*, *J_bb_*).

## Discussion

Heterogeneity can expand the range of phenotypic outcomes generated by biological systems (Ackermann, 2015; Woods et al., 2014). Paradoxically, aggregative organisms, whose constituent cells exhibit greater heterogeneity in genetic and cellular properties than clonal organisms, typically display less morphological diversity. Although kin selection has been proposed to explain this pattern (R. M. Fisher et al., 2013; Kuzdzal-Fick et al., 2011), an additional mechanistic explanation may lie in heterogeneity itself. Using in silico analyses, we show that heterogeneity in a single property, cell–cell adhesion, increases multicellular pattern diversity while reducing its reproducibility across generations. Because the transmission of phenotypic variation is necessary for its accumulation through evolution by natural selection, reduced pattern reproducibility may constrain evolutionary change. Thus, the coupling between variation and reproducibility provides a complementary explanation for this paradox that does not rely on differences in selection among variants.

Our work focused on a single cell property. According to the Dynamical Patterning Modules (DPMs) proposal (Newman & Bhat, 2008), cell–cell adhesion is just one of the physicochemical processes involved in shaping the form and spatial organization of cell groups. DPMs provide a framework for understanding how biophysically driven developmental processes contribute to multicellular organization and evolution. However, how the properties and dynamics of these processes affect both the generation and intergenerational transmission of phenotypic variation remains insufficiently explored. Our findings illustrate how heterogeneity in a cellular property encompassed by the DPM framework affects the diversity and intergenerational reproducibility of multicellular patterns. Investigating how other DPMs influence the generation and intergenerational transmission of phenotypic variation could provide broader insights into how biophysical and developmental processes shape evolutionary change.

Moreover, investigating how phenotypic variation and inheritance are coupled across biological systems could provide new evolutionary insights. For example, kin selection and game theory describe how cooperation is vulnerable to invasion by cheaters (Hamilton, 1964b; Press & Dyson, 2012; Smith & Price, 1973; Van Dyken et al., 2011). By introducing variation in the composition and dynamics of cooperative systems, cheaters invade cooperative populations. However, they may also depend on the cooperative interactions they exploit: if they eliminate all cooperators within a group, the conditions supporting their own persistence may also disappear. Thus, cheater invasions could depend not only on the selective advantages of cheating strategies, but also on the mechanisms maintaining the group organization that enables its reproduction. Although the conditions that prevent cheater invasion and allow the coexistence of cooperators and cheaters have been studied through theories such as frequency-dependent selection and group selection (Gore et al., 2009; Ross-Gillespie et al., 2007; Traulsen & Nowak, 2006), considering the coupling between variation and heritability may offer an additional perspective on how cooperative organization is maintained across generations. Could the variation introduced by cheaters into the composition of cooperative communities also compromise the intergenerational reproducibility of the conditions that enable their invasion? Although speculative, this possibility illustrates how this perspective could reveal additional constraints on evolutionary trajectories.

This possibility raises a broader question: Are there theoretical grounds to expect a coupling between variation and inheritance in biological phenomena? Evolutionary developmental biology has shown that phenotypic variation arises from developmental processes (Müller, 2007), whose dynamics can generate, constrain, and bias variation (González-Forero, 2023; Jaeger et al., 2012). Similarly, inheritance has been proposed as a dynamical process rather than simply the transmission of fixed entities such as genes (Jablonka & Lamb, 2005). Jablonka & Noble, (2019) describe hereditary traits as attractors of developmental landscapes reconstructed across generations. Together, these perspectives suggest that both phenotypic variation and heredity can be understood as properties of dynamical systems (Weber, 2011). Together with our results, these considerations suggest that, when they depend on shared components and interactions, variation and inheritance may represent interconnected aspects of a common system underlying the generation and transmission of phenotypes. In our model, cell–cell adhesion links variation and heredity, illustrating this possibility.

These considerations highlight the importance of understanding how the processes generating phenotypic variation relate to those enabling its transmission across generations. The Modern Synthesis has provided a successful framework for understanding evolution by natural selection, highlighting three fundamental requirements: phenotypic variation, heritability, and differential fitness. Extensive research has addressed differential fitness (Bell, 2008; Bouchard, 2008; Dobzhansky, 1971; R. Fisher, 1958; Fromhage et al., 2024; Godfrey-Smith, 2007; Hahn, 2008; Haldane, 1932; Huxley, 2010; Mallard et al., 2023; Simpson, 1944; Wright, 1932), while evolutionary developmental biology has expanded our understanding of the origins of phenotypic variation (Brakefield, 2006; Brigandt & Love, 2010; Carroll, 2008; De Robertis, 2008; Hall, 2003, 2012; Moczek et al., 2019; Müller, 2007). However, generating phenotypic variation and its potential selective advantages does not guarantee evolutionary persistence; transmitting that variation across generations is equally fundamental. From this perspective, understanding the accumulation of evolutionary change therefore requires considering how variation arises and affects fitness, as well as how its underlying mechanisms are transmitted across generations. Accordingly, and as illustrated by our model, some evolutionary trajectories may be constrained not because they are developmentally inaccessible or selectively unfavorable, but because the phenotypic variation they involve cannot be reliably transmitted across generations.

Our model provides a deliberately simplified scenario in which heterogeneity in a single cellular property, cell–cell adhesion, affects both the diversity and intergenerational reproducibility of multicellular patterns. The emergence of this relationship in a simple model suggests that the coupling between variation and inheritance does not necessarily require complex mechanisms. At the same time, the simplicity of our model limits the generalizability of our findings to biological systems, where multiple cellular properties and processes interact, and to systems whose organization depends on other properties. An important direction for future work will therefore be to investigate whether similar effects arise from heterogeneity in other cellular properties and developmental processes.

Several aspects of our model could be further explored to understand differences in morphological diversity between aggregative and clonal multicellular organisms. For example, cell–medium adhesion also contributes to bringing and maintaining cells together during the transition to multicellularity (Kloareg et al., 2021; Van Gestel & Wagner, 2021), and its heterogeneity could therefore influence multicellular pattern formation. Moreover, cellular heterogeneity has also been studied in contexts such as cancer, tissue development, and cell type diversification (Almendro et al., 2013; Biressi et al., 2007; Haas et al., 2018). Heterogeneity in biological systems can arise from multiple sources, including stochastic processes, differences in genetic and non-genetic cellular properties, and environmental fluctuations. Although often regarded as biological noise, heterogeneity is increasingly recognized as an important feature of cellular and multicellular systems, with potential consequences for their function, environmental responses, and evolution (Huang, 2009; Paszek et al., 2010; Walling & Shepard, 2011). A systems-level understanding of how heterogeneity is generated, maintained, and transmitted may help clarify how the coupling between phenotypic variation and inheritance contributes to differences in morphological diversity between aggregative and clonal multicellular organisms.

Overall, our findings suggest that the processes generating phenotypic variation may also influence its transmission across generations. By showing that heterogeneity in cell–cell adhesion can increase multicellular pattern diversity while reducing intergenerational reproducibility, our model illustrates how these two fundamental aspects of evolutionary change may be interconnected. Understanding this relationship across different biological systems may reveal constraints and opportunities for evolution that remain overlooked when the generation of variation and its inheritance are considered separately.

## Supporting information

It contain supplementary methods, tables and figures.

## Data and code availability statement

The data underlying this article are available in GitHub, at DOI: 10.5281/zenodo.24805764

## Author contributions

Conceptualization: JACL, EA. Methodology: JACL, EA, LRFM, HCP, LLRR. Software: JACL, LRFM, HCP. Validation: JACL, LRFM, HCP. Formal analysis: JACL. Investigation: JACL, EA. Resources: EA, HCP. Data curation: JACL. Writing – original draft: JACL, EA. Writing – review & editing: JACL, EA, LRFM, HCP, LLRR. Visualization: JACL. Supervision: EA. Project administration: JACL, EA. All authors read and approved the final manuscript.

## Acknowledgements

J. Admin Córdoba de León would like to thank her lab colleagues for helpful discussions, feedback and support throughout this project. J. Admin Córdoba de León is a doctoral student of the Programa de Doctorado en Ciencias Biomédicas at Universidad Nacional Autónoma de México (UNAM) and has received a fellowship (833361) from Secretaría de Ciencias, Humanidades, Tecnología e Innovación (SECIHTI, formerly CONAHCYT).

We used DeepSeek (DeepSeek) and ChatGPT (OpenAI) to assist with language editing, structural reorganization, and clarity of argumentation in the manuscript and cover letter. Additionally, Claude and Claude Code (Anthropic) were used to assist in writing and refining scripts for data organization, formatting, statistical analysis, and visualization. Every AI-generated script and its resulting output was independently executed, reviewed, and verified for accuracy by the authors prior to inclusion. None of the tools were used to generate raw data or to draft scientific content de novo. All study design, data generation, intellectual content, and interpretations are the authors’ own. The first author directed every revision, reviewed all AI-assisted output, and made the final decisions on all text and analyses.

