## Supplementary material for "More Variability, Less Diversity: Resolving the Heterogeneity Paradox in Aggregative Multicellularity through Reduced Heritability": It contain supplementary methods, tables and figures.

### Supplementary Information

#### *Supplementary Methods S1: Cellular Potts Model formalism and simulation protocol*

We used the Cellular Potts Model (CPM), implemented in CompuCell3D v4.6.0 (Swat et al., 2012), for all simulations of multicellular aggregates. In CPM cells are defined as a set of pixels in an $i \times j$ lattice. Each cell has its own identifier $(\sigma)$ and belongs to a particular cell type $(\tau)$. In our model, each simulated aggregate consisted of 64 cells of two types, A and B, with 32 cells of each type. Cells were initially arranged in a checkerboard configuration within a 100 × 100-pixel lattice. In CompuCell3D, configuration of the lattice changes over time (i.e. cellular rearrangements) are simulated through stochastic index copy attempts between pixels, where a randomly selected pixel attempts to copy its index onto a randomly selected neighboring pixel. If the copy is accepted, the target pixel adopts the identity of the source pixel, effectively displacing the cell boundary. The probability of acceptance determined by the effective energy ($H$) of the system. Rearrangements that decreased the effective energy were accepted, whereas those that increased it could still be accepted with a probability determined by the Boltzmann acceptance function. The effective energy of the system was defined as

$$H = H_{contact} + H_{constraints}$$

where the contact energy was given by

$$H_{contact} = \sum_{i,j\ neighbors} J(\tau(\sigma(i)), \tau(\sigma(j)))\,[1 - \delta(\sigma(i), \sigma(j))]$$

Here, $J$ denotes the contact energy between cells of the corresponding types, $\sigma$ denotes cell identity, and $\tau$ denotes cell type. The Kronecker delta, $\delta(\sigma(i), \sigma(j))$, excludes contacts between pixels belonging to the same cell. Lower cell–cell contact energies correspond to stronger cell–cell adhesion relative to cell–medium interactions, whereas higher values correspond to weaker adhesion. Thus, differential cell adhesion was implemented through $H_{contact}$.

Importantly, the cell–medium contact energy was fixed at $J_{medium} = 200$ in all simulations, which was at least twice the maximum mean cell–cell contact energy considered in this work. This ensured that cell–medium contacts were less energetically favorable than cell–cell contacts, thereby maintaining the cells within the aggregate.

Cell size and shape were regulated through quadratic volume and surface-area constraints:

$$H_{constraints} = \sum_{\sigma} \lambda_v [v(\sigma) - v_{tg}(\sigma)]^2 + \sum_{\sigma} \lambda_s [s(\sigma) - s_{tg}(\sigma)]^2$$

where $v(\sigma)$ and $s(\sigma)$ are the actual volume and surface area of the cell $\sigma$, $v_{tg}(\sigma) = 50$ and $s_{tg}(\sigma) = 28$ are their respective target values, and $\lambda_v = 2$ and $\lambda_s = 2$ determine the strength of the corresponding constraints. Together, these constraints limited excessive cell deformation, maintaining cells approximately rounded throughout the simulations.

In this way, the effective energy ($H$) of the system describes cell behaviors and interactions and the Boltzmann-determined stochastic index copy attempts enable a cell to change shape and move during the simulation. To reduce trapping in local energy minima and allow exploration of alternative configurations, simulations were performed using six annealing cycles. The temperature was initially set to 10 for 500 Monte Carlo steps (MCS), increased to 70, and subsequently decreased to 10 over the following 4,500 MCS. Final cellular configurations were exported as VTK files containing cell identity, cell type, and spatial coordinates.

##### *Homogeneous and heterogeneous morphospaces*

To characterize pattern diversity we generated homogeneous and heterogeneous morphospaces describing the same three classes of cell–cell interactions: AA, AB, and BB. In the homogeneous scenario, all cells of a given type were assumed to share the same adhesion properties, corresponding to a single allele of a cell-type-specific adhesion protein. Hence, the contact energies were $J_{a1a1}$, $J_{a1b1}$ and $J_{b1b1}$, corresponding to contacts between cells of type A, between types A and B, and between cells of type B, respectively. Only positive contact energies were considered, as zero and negative values are not biologically interpretable. Each $J$ parameter independently took one of 11 values, $J \in \{1,10,20,\ldots,100\}$, resulting in $11^3=1,331$ parameter combinations. These 1,331 parameter combinations defined a morphospace of possible multicellular patterns.

In the heterogeneous morphospace, each cell type was represented by two allelic variants of the adhesion protein, $a1$ and $a2$ for type A and $b1$ and $b2$ for type B. This configuration resulted in ten distinct pairwise interaction energies among the four variants: three AA interactions ($J_{a1a1}$, $J_{a1a2}$ and $J_{a2a2}$), four AB interactions ($J_{a1b1}$, $J_{a1b2}$, $J_{a2b1}$ and $J_{a2b2}$), and three BB interactions ($J_{b1b1}$, $J_{b1b2}$, and $J_{b2b2}$). For each of the 1,331 parameter combinations, the ten heterogeneous interaction energies were independently sampled from Gamma distributions, with the mean of each distribution set to the homogeneous interaction energy of its corresponding class (AA, AB, or BB) and the standard deviation fixed at 20. Thus, each heterogeneous parameter combination had the same three mean interaction energies as its corresponding homogeneous combination, but distinct values for the ten individual cell–cell interactions. For each combination of $J$ values, ten independent replicates (CPM simulations) were performed in each condition. This procedure was repeated independently to generate ten homogeneous morphospaces and ten heterogeneous morphospaces, each containing 1,331 patterns.

#### *Supplementary Methods S2: Considerations on the Gamma distribution*

The Gamma distribution was chosen because it is continuous and restricted to positive values, as required by the contact-energy parameterization, while allowing the mean and variance to be specified independently. Moreover, Gamma distributions have also been used to describe protein abundance and stochastic variability associated with gene expression, providing a biologically motivated representation of molecular heterogeneity (Friedman et al., 2006; Ohno et al., 2014). The distributions were parameterized by shape $k = \frac{J^2}{400}$ and scale $\theta = \frac{400}{J}$, such that the resulting distributions had mean $J$ and standard deviation 20.

Notice that under this parameterization, at low mean values such as 1, a standard deviation of 20 places most sampled contact energies close to zero. In this regime, the relative magnitude of adhesion heterogeneity is therefore larger than at high mean values, where the same standard deviation represents a smaller fraction of the mean. This means that the strength of the heterogeneity manipulation is not constant across the morphospace, and comparisons across parameter combinations should be interpreted with this in mind.

#### *Supplementary Methods S3: Topological Characterization of Multicellular Patterns*

Topological Data Analysis (TDA) is a set of mathematical and computational tools used to investigate the geometric and topological structure of data sets. Its main objective is to identify structural features, such as connected components and cycles, and to analyze how these properties change across different scales. Unlike traditional statistical methods, which often describe data using measures such as means or variances, TDA makes it possible to characterize aspects of spatial organization and connectivity that may not be readily apparent through these measures. Therefore, it is particularly useful for studying complex systems in which the spatial distribution of their elements contains relevant information about the system’s behavior (Georgiou et al., 2026). Importantly, in the last decade, TDA has been successfully applied to the study of biological systems (Amézquita et al., 2020), including image analysis of multicellular patterns (Bhaskar et al., 2023; Singh et al., 2023).

In this work, TDA was used to characterize and compare the spatial organization of multicellular configurations obtained from computational simulations with varying levels of cell adhesiveness. To this end, each cell was represented by the coordinates of its centroid, allowing each configuration to be analyzed as a point cloud. A point cloud is a collection of points embedded in a geometric space, in which the distances between points provide information about their spatial distribution.

Simplicial complexes were constructed from these representations. These are mathematical structures composed of geometric elements known as simplices, which can have different dimensions: vertices correspond to 0-simplices, edges to 1-simplices, and triangles to 2-simplices. Combining these elements makes it possible to represent connectivity relationships between points and investigate the structures that emerge from their spatial distribution.

To analyze these relationships across different scales, the Vietoris–Rips complex was used. This type of simplicial complex is constructed based on the distances between points: two points are connected by an edge when their distance is less than or equal to a scale parameter . Similarly, a higher-dimensional simplex is included when all pairs of points forming it satisfy this same condition. By progressively increasing the value of , a filtration is obtained, that is, a nested sequence of simplicial complexes that makes it possible to investigate how the topological structure of the data changes across different scales.

The filtration is analyzed using persistent homology, a mathematical tool that identifies and tracks the evolution of topological features across different scales. In particular, homology dimensions zero and one ($H_0$ and $H_1$) were considered. Zero-dimensional homology describes connected components, that is, groups of points that are connected to one another. In contrast, one-dimensional homology identifies cycles associated with loops in the topological structure of the data. Tracking these features makes it possible to determine the scales at which they appear and disappear, and this information is represented using persistence diagrams.

Persistence diagrams summarize the topological features of a configuration as points whose coordinates represent the birth and death values of each homology class. To compare these diagrams, the Wasserstein distance was used. This measure quantifies their differences by establishing an optimal correspondence between topological features. Finally, the resulting distances were used to perform hierarchical clustering, a procedure that organizes configurations into groups according to their similarities. This approach made it possible to compare the topological organization of the different simulations.

##### *Representation of Multicellular Configurations*

The final multicellular configurations obtained from the simulations were represented as point clouds using the coordinates of the cell centroids. These coordinates were extracted from the VTK output files, so that each point in the cloud represented a cell and its position was determined by the spatial coordinates of its centroid.

Three different representations were constructed for each multicellular configuration. The first was a representation that included all 64 cells in the configuration, regardless of cell type. This representation made it possible to analyze the spatial organization of the entire configuration. The other two representations consisted of point clouds corresponding to each cell population: one containing exclusively type A cells ($a1$ and $a2$), and the other containing type B cells ($b1$ and $b2$). These representations allowed the spatial organization of each population to be analyzed separately.

##### *Construction of Vietoris–Rips Filtrations and Persistent Homology Computation*

A Vietoris–Rips filtration was constructed for each of the three representations using the coordinates of the cell centroids. In this construction, each centroid is initially considered a zero-dimensional simplex (0-simplex). The filtration was defined using a scale parameter ($\varepsilon$), which determines the maximum distance at which connections between points are established.

When the distance between two centroids is less than or equal to $\varepsilon$, a one-dimensional simplex (1-simplex), represented by an edge, is added. As $\varepsilon$ increases, new connections between points are introduced, and higher-dimensional simplices may be incorporated. For example, when three points are mutually connected, a two-dimensional simplex (2-simplex), geometrically represented by a triangle, is included. In this way, the filtration makes it possible to investigate changes in the topological organization of multicellular configurations across different spatial scales.

A maximum filtration value of 100 lattice units was established for all configurations. This value was selected to cover a broad range of spatial scales and track the evolution of the topological features of the configurations. Extending the filtration up to this value makes it possible to explore their behavior at larger scales while maintaining the same analysis range across all simulations and representations. This ensures that topological comparisons are performed under consistent conditions.

Persistent homology classes were computed in dimensions zero and one ($H_0$ and $H_1$) for each Vietoris–Rips filtration. The $H_0$ homology group was used to characterize the evolution of connected components in each point cloud, describing how initially separate cells or groups of cells become connected as $\varepsilon$ increases. In contrast, $H_1$ homology was used to identify the appearance and disappearance of cycles associated with spaces enclosed by the spatial distribution of cells. These cycles correspond to topological features that persist over an interval of the filtration, rather than simply to any collection of edges forming a circuit.

For each homology class, birth and death values were recorded, corresponding to the scales at which the topological feature appears and ceases to exist, respectively. The difference between these values is known as persistence and quantifies how long a topological feature remains present throughout the filtration.

These values were represented using persistence diagrams, in which each point corresponds to a homology class and its coordinates indicate its birth and death values. An independent persistence diagram was generated for each homology dimension ($H_0$ and $H_1$) and for each of the three representations of the multicellular configurations. Thus, the diagrams summarize the topological features of each configuration across different spatial scales.

##### *Comparison of Persistence Diagrams*

The persistence diagrams obtained from the different simulations were compared using the Wasserstein distance. This measure belongs to a family of distances used to compare distributions and, in the context of TDA, quantifies the differences between two persistence diagrams by establishing an optimal correspondence between their points. To perform this comparison, features in one diagram are matched with features in the other, while also allowing points to be matched to the diagonal, which represents features with zero persistence.

The Wasserstein distance accounts for both the differences in the positions of matched features and the cost associated with features that do not have an equivalent correspondence. Therefore, small distance values indicate greater similarity between diagrams, whereas larger values reflect greater differences in their topological features.

Wasserstein distances were computed pairwise and independently for each homology dimension. Thus, for each representation of the multicellular configurations, a distance matrix was constructed for $H_0$ and another for $H_1$. Each entry in these matrices represents the distance between the persistence diagrams corresponding to two simulations. For the representation with the complete aggregate, these matrices describe topological differences considering all cells. In contrast, the matrices corresponding to the type A and type B representations make it possible to analyze differences in the spatial organization of each cell population separately.

##### *Hierarchical Clustering and Linkage Methods*

The resulting distance matrices were used to perform hierarchical clustering, an unsupervised classification method that organizes elements into groups according to their similarities or differences. This procedure begins by considering each simulation as an independent cluster and progressively merges the most similar clusters until a hierarchical structure is obtained. The result can be represented by a dendrogram, in which the merges between clusters illustrate their relationships and the distances at which these groupings occur.

During this procedure, a criterion must be established to calculate the distance between two clusters. This criterion is known as a linkage method. Linkage methods determine how the separation between clusters is measured and therefore influence the final clustering structure. Four methods were evaluated in this work:

- Single linkage: defines the distance between two clusters as the minimum distance between any pair of elements, with one element belonging to each cluster.
- Complete linkage: defines the distance between two clusters as the maximum distance between any pair of elements, with one element belonging to each cluster.
- Average linkage: calculates the distance between two clusters as the average of the distances between all pairs of elements belonging to different clusters.
- Ward linkage: merges clusters in such a way that the increase in within-cluster variance is minimized at each stage of the clustering process.

Comparing these methods made it possible to evaluate how the linkage criterion influences the organization of the simulations. Among the methods evaluated, average linkage produced clusters with a clearer and more interpretable structure and was therefore selected as the primary method for analyzing similarities between multicellular configurations.

##### *Visualization of Clustering Results*

The hierarchical clustering results were represented using clustermaps and dendrograms. Clustermaps simultaneously display the distance matrices through a color-coded representation, in which each value reflects the distance between two simulations. They also incorporate dendrograms showing how the elements are hierarchically organized according to the selected linkage criterion.

Dendrograms, in turn, make it possible to examine the relationships between multicellular configurations and the distances at which clusters are merged. Together, these visualizations facilitate the identification of simulations with similar topological features and allow comparisons of the results obtained for the different homology dimensions and cellular representations.

These analyses were performed independently for homology dimensions zero and one ($H_0$ and $H_1$), as well as for each of the three representations of the multicellular configurations: the complete aggregate, the 32 A cells, or the 32 B cells.

##### *Computational Tools*

Persistent homology computations and the construction of persistence diagrams were performed using GUDHI, version 3.8.0. Clustermaps and dendrograms were generated using Seaborn, version 0.12.2.

#### *Supplementary Methods S4: Quantification of pattern diversity*

##### *Statistical comparison of distance distributions*

For each combination of cell subset (complete aggregate, A cells, B cells) and topological dimension ($H_0$, $H_1$), we compared the distributions of pairwise Wasserstein distances between heterogeneous and homogeneous morphospaces. Each of the 20 morphospaces (10 heterogeneous, 10 homogeneous) yielded one distance distribution per subset and dimension, consisting of all 885,115 pairwise distances among its 1,331 patterns. Because distances within a morphospace are not independent (each pattern contributes to 1,330 distances) and the large number of distances makes Kolmogorov–Smirnov p-values uninformative, we used the Kolmogorov-Smirnov statistic D (the maximum absolute difference between two empirical cumulative distribution functions) as a measure of dissimilarity between distributions, and assessed significance with permutation tests that treat morphospaces, not individual distances, as the units of analysis.

First, we computed D for every pair of morphospaces within each subset–dimension group, yielding 100 heterogeneous–homogeneous comparisons and 45 heterogeneous–heterogeneous and 45 homogeneous–homogeneous comparisons; the latter two served as a reference for variability between replicate morphospaces of the same type. To test whether heterogeneous and homogeneous distributions differed beyond this replicate variability, we used as test statistic the mean between-type D minus the mean within-type D, and obtained its null distribution by exact enumeration of all 184,756 ways of splitting the 20 morphospaces into two groups of 10. Second, as a complementary summary, we pooled the distances of the 10 heterogeneous and the 10 homogeneous morphospaces and computed a single pooled D between the two conditions. Its significance was assessed by the same exact permutation of morphospace labels (92,378 unique splits, since a split and its complement yield the same D), evaluating pooled empirical cumulative distribution functions on a common grid of 10,000 quantiles of the data (approximation error $< 10^{-4}$ relative to the exact D). In both tests, the p-value is the proportion of splits with a statistic at least as large as the observed one; the minimum attainable p-value is $1.1 \times 10^{-5}$. Analyses were performed in Python using SciPy (ks_2samp) v 1.17.1, NumPy v 2.4.6 and DuckDB v 2.0.0.

##### *Statistical comparison of number of clusters along dendrograms*

We compared the clustering structure obtained from complete homogeneous and heterogeneous morphospaces. Each morphospace replicate contained the same 1,331 parameter combinations. For each replicate pair, one complete homogeneous morphospace and one complete heterogeneous morphospace were combined to generate a joint distance matrix and dendrogram containing 2,662 patterns. All pairwise combinations of the 10 homogeneous and 10 heterogeneous morphospace replicates were considered, resulting in 100 combined dendrograms. At each bifurcation of the combined dendrogram, we recorded whether the resulting clusters contained exclusively homogeneous patterns, exclusively heterogeneous patterns, or patterns from both morphospaces. The frequencies of homogeneous and heterogeneous clusters were then compared along the dendrogram.

In addition, homogeneous and heterogeneous dendrograms were displayed with their 1,331 leaves positioned at the same vertical coordinates, preserving the correspondence among parameter combinations. The number of clusters present at each linkage distance was then recorded for each dendrogram, allowing the progression of pattern clustering to be compared between the two morphospaces. As a robustness analysis, dendrogram heights were additionally normalized to the interval [0,1], and cluster numbers were compared at equivalent normalized linkage distances.

Statistical differences in the number of clusters between morphospaces were assessed using Mann–Whitney U tests along the progression of the dendrograms. Particular attention was given to the biologically defined linkage-distance cutoff reported by Glazier and Graner (1993), corresponding approximately to four clusters and therefore to four of the five canonical patterns described in their study: engulfment, complete sorting, partial sorting and checkerboard. Linkage distances showing the strongest statistical differences were also examined. All analyses were performed in Python (Matplotlib v3.10.9, Numpy v2.4.6, Pandas v3.0.3, SciPy v1.17.1, Seaborn v0.13.2).

#### *Supplementary Methods S5: Quantification of pattern heritability*

We quantified topological differences directly from pairwise comparisons of simulated patterns. For this analysis, the morphospace was reduced to five values for each interaction parameter, $J \in \{1, 25, 50, 75, 100\}$, yielding $5^3=125$ parameter combinations. For each parameter combination, 100 independent homogeneous simulations and 100 independent heterogeneous simulations were generated. In the heterogeneous condition, all replicates shared the same three mean interaction energies as the corresponding homogeneous condition, while the ten individual interaction energies were independently sampled from the corresponding Gamma distributions. Pairwise

Wasserstein distances were calculated within each morphospace and between homogeneous and heterogeneous patterns. The resulting distance distributions were compared using one-tailed Mann–Whitney U tests. Differences in the variability of the topological descriptors $H_0$ and $H_1$ were assessed using the Conover squared-ranks test. All analyses except the Conover squared-ranks were performed in Python (Matplotlib v3.10.9, Numpy v2.4.6, Pandas v3.0.3, SciPy v1.17.1, Seaborn v0.13.2). The Conover squared-ranks test was performed in R v4.5.3 (ANSM5 1.1.1, data.table v1.18.6.1).

To examine pattern reproducibility across generations, we considered a simplified scenario where the same contact energy values are maintained across generations. The total number of cells of each type (A and B) was kept constant across generations. For heterogeneous aggregates, each parental aggregate contained exactly 16 cells carrying each of the two alleles within each cell type ($a1$, $a2$, $b1$, and $b2$). Nevertheless, since individuals are newly assembled through cell aggregation in each generation, the relative proportions of cells carrying each allele may vary between aggregates, as each F1 cell was independently assigned one of the two alleles corresponding to its cell type, with equal probability.

We considered the same 125 combinations of mean contact energy values used in the previous analyses. For each combination, the corresponding Gamma distributions could generate different sets of individual contact energy values, each representing an independent sample from the specified distributions. To account for this sampling variability, we performed ten independent sampling repetitions for heterogeneous aggregates for each combination. Thus, each combination of mean contact energy values resulted in ten independent sets, each containing 100 parental and

100 F1 aggregates. In contrast, homogeneous aggregates, in which contact energy values were fixed, were not subjected to resampling.

We compared the pairwise topological distances between parental and F1 patterns using one-tailed Mann–Whitney U tests. Finally, to test whether offspring topological variability, relative to parental variability, is greater in heterogeneous than in homogeneous morphospaces, we compared variance ratios between the two morphospace types. In order to do so, for each simulated individual, cell type (A, B, or the complete aggregate) and homology dimension ($H_0$, $H_1$), we computed a Betti curve from the Vietoris–Rips persistence diagram of the cell centroids. The curve gives $\beta\,(r)$ the number of features with birth $\leq r <$ death, on a radius grid with a step of 0.5. For each combination of adhesion values, cell type and dimension, the grid ran from 0 to the largest finite death radius observed. The same grid was used for both morphospace types and both generations, so that curves could be compared radius by radius. For each adhesion combination, cell type, dimension and radius, we defined

$$\theta = log\,(\frac{{\sigma^2}_{F1,heterogeneous}}{{\sigma^2}_{P,heterogeneous}}) - log(\frac{{\sigma^2}_{F1,homogeneous}}{{\sigma^2}_{P,homogeneous}})$$

where $\sigma^2$ is the variance of $\beta\,(r)$ among the 100 individuals of the parental (P) or first filial generation (F1). We tested $H_0: \theta \leq 0$ against $H_1: \theta > 0$ (one-sided). Each heterogeneous replicate (n = 100 per generation) was tested separately against the same homogeneous morphospace (n = 100 per generation). We estimated $\hat{\theta}$ from the sample variances (denominator n − 1).

Parental and offspring individuals were simulated independently, so the four samples were treated as independent. We resampled each sample with replacement within its own group (B = 10,000; fixed random seed). We used a studentized (bootstrap-t) procedure, which does not assume normality. The standard error of $\hat{\theta}$ was the delta-method approximation $SE^2 = \sum \quad Var(log\ s^2)$, summed over the four samples, with $Var(log\ s^2) \approx \frac{(\frac{m_4}{{m_2}^2} - \frac{n-3}{n-1})}{n}$, where $m_2$ and $m_4$ are the second and fourth sample central moments. The one-sided p-value was the proportion of bootstrap statistics $t* = \frac{\theta* - \hat{\theta}}{SE*}$ at least as large as the observed $t = \frac{\hat{\theta}}{SE}$ (with the +1 correction). By construction, this is equivalent to the one-sided 95% bootstrap-t confidence bound for $\theta$ lying above 0. In simulations under $H_0$, the empirical type I error was 5.5% at $\alpha = 0.05$.

At many radii $\beta\ (r)$ is fixed by construction: at small radii $\beta_0$ equals the number of cells, at large radii $\beta_0 = 1$, and $\beta_1 = 0$ before cycles appear or after they all die. Comparisons in which any of the four variances was zero were excluded, as were comparisons in which more than 5% of bootstrap replicates had a zero variance. All analyses were performed in Python (NumPy v2.4.6 , pandas v3.0.3, SciPy v1.17.1, Seaborn v0.13.2, PyArrow v25.0.0 and Matplotlib v3.10.9).

#### *Supplementary Results S6: Kolmogorov-Smirnov tests for differences in distance distributions*

*Table 1. Pairwise Kolmogorov-Smirnov distances between morphospaces: within vs between conditions*

For each cell configuration and homology dimension, the two-sample Kolmogorov–Smirnov statistic D was computed between the distance distributions of every pair of morphospaces (10 heterogeneous, 10 homogeneous; each distribution comprises 885,115 pairwise Wasserstein distances). Values are mean pairwise D (min–max) across morphospace pairs: hetero–hetero and homo–homo, 45 pairs each; hetero–homo, 100 pairs. The ranges reported in the main text correspond to the minimum and maximum of the mean pairwise D values in the within-condition (hetero–hetero, homo–homo) and between-condition (hetero–homo) columns. "Between − within" is the mean between-condition D minus the mean within-condition D. Significance was assessed by an exact permutation test over morphospaces: the statistic was recomputed for all 184,756 possible splits of the 20 morphospaces into two groups of 10, and p is the proportion of splits with a statistic at least as large as the observed one. Because the observed split is included among the permutations, the smallest attainable p is $1.1 \times 10^{-5}$; this value indicates that the observed heterogeneous/homogeneous grouping was the most separating of all possible groupings.

| Configuration | Dimension | Mean pairwise D, Hetero–hetero | Mean pairwise D, Homo–homo | Mean pairwise D, Hetero–homo | Between − within | p (permutation) |
| --- | --- | --- | --- | --- | --- | --- |
| Complete aggr. | H0 | 0.018 (0.003–0.036) | 0.008 (0.002–0.019) | 0.041 (0.029–0.054) | 0.028 | $1.1 \times 10^{-5}$ |
| Complete aggr. | H1 | 0.008 (0.003–0.019) | 0.008 (0.002–0.020) | 0.162 (0.146–0.178) | 0.154 | $1.1 \times 10^{-5}$ |
| Only A cells | H0 | 0.010 (0.004–0.017) | 0.007 (0.003–0.012) | 0.056 (0.048–0.067) | 0.048 | $1.1 \times 10^{-5}$ |

| | | | | | | |
|---|---|---|---|---|---|---|
| Only A cells | H1 | 0.013 (0.004–0.025) | 0.010 (0.003–0.020) | 0.072 (0.053–0.095) | 0.060 | $1.1 \times 10^{-5}$ |
| Only B cells | H0 | 0.007 (0.003–0.014) | 0.006 (0.002–0.011) | 0.055 (0.047–0.068) | 0.048 | $1.1 \times 10^{-5}$ |
| Only B cells | H1 | 0.013 (0.004–0.026) | 0.010 (0.003–0.016) | 0.070 (0.049–0.088) | 0.058 | $1.1 \times 10^{-5}$ |

*Table 2. Kolmogorov-Smirnov test between pooled distance distributions*

For each cell configuration and homology dimension, the distances of the 10 heterogeneous and the 10 homogeneous morphospaces were pooled, and the Kolmogorov–Smirnov statistic D was computed between the two pooled distributions. A null distribution of D was obtained by permuting condition labels across morphospaces (all 92,378 unique splits of the 20 morphospaces into two groups of 10; a split and its complement yield the same D). The null median and 95th percentile are shown for reference. p is the proportion of splits with D at least as large as the observed value; the smallest attainable p is $1.1 \times 10^{-5}$, indicating that the observed grouping produced the largest D among all possible groupings. Permuting morphospaces rather than individual distances accounts for the non-independence of distances within a morphospace (each pattern contributes to 1,330 distances). The range reported in the main text (pooled D = 0.040–0.162) corresponds to the minimum (Complete aggregate, $H_0$) and maximum (Complete aggr., H1) values in the "Pooled D" column.

| Configuration | Dimension | Pooled D (observed) | Null D, median | Null D, 95th pct. | p (permutation) |
| --- | --- | --- | --- | --- | --- |
| Complete aggr. | H0 | 0.040 | 0.008 | 0.018 | $1.1 \times 10^{-5}$ |
| Complete aggr. | H1 | 0.162 | 0.032 | 0.067 | $1.1 \times 10^{-5}$ |
| Only A cells | H0 | 0.052 | 0.011 | 0.023 | $1.1 \times 10^{-5}$ |
| Only A cells | H1 | 0.071 | 0.013 | 0.032 | $1.1 \times 10^{-5}$ |
| Only B cells | H0 | 0.054 | 0.011 | 0.023 | $1.1 \times 10^{-5}$ |
| Only B cells | H1 | 0.070 | 0.013 | 0.031 | $1.1 \times 10^{-5}$ |

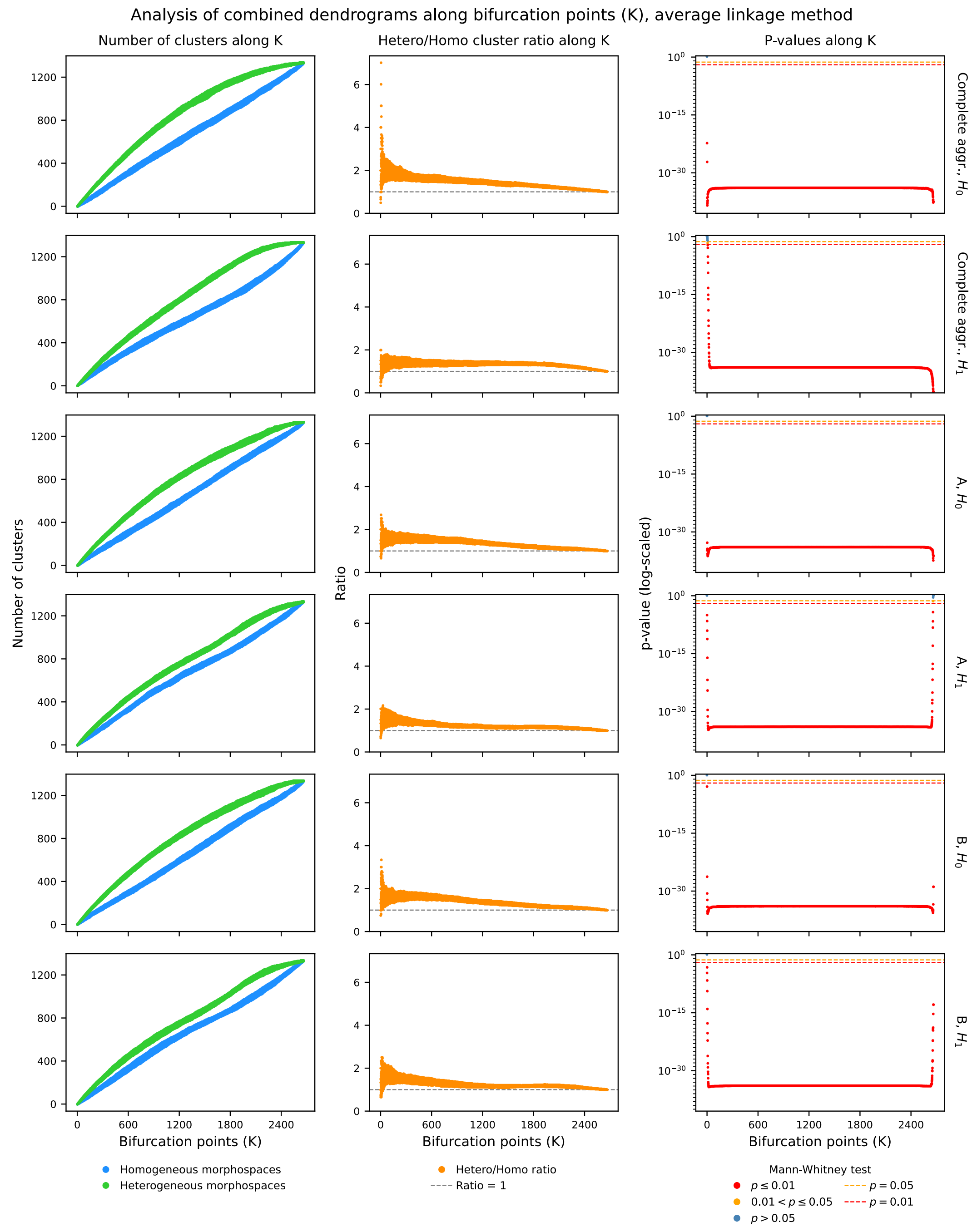


*Supplementary Figure S7.1: Combined-K, average linkage method*

Comparison of multicellular pattern diversity between homogeneous and heterogeneous morphospaces using TDA, the average linkage method for hierarchical clustering and the combined approach. Results are shown for all cell configurations (complete aggregate, the 32 A cells or the 32 B cells), and all homology dimensions ($H_0$ and $H_1$). Each row corresponds to a unique combination of cell configuration and homology dimension (e.g. Complete aggregate, $H_0$). The leftmost column shows the number of clusters at each bifurcation point (K) along the combined dendrograms, from root to leaves, for homogeneous (blue) and heterogeneous (green) morphospaces. The middle column shows the ratio of the number of clusters in heterogeneous to homogeneous morphospaces at each bifurcation point. The dashed line marks a ratio of 1. The rightmost column displays the p-values of the Mann Whitney test at each bifurcation point.

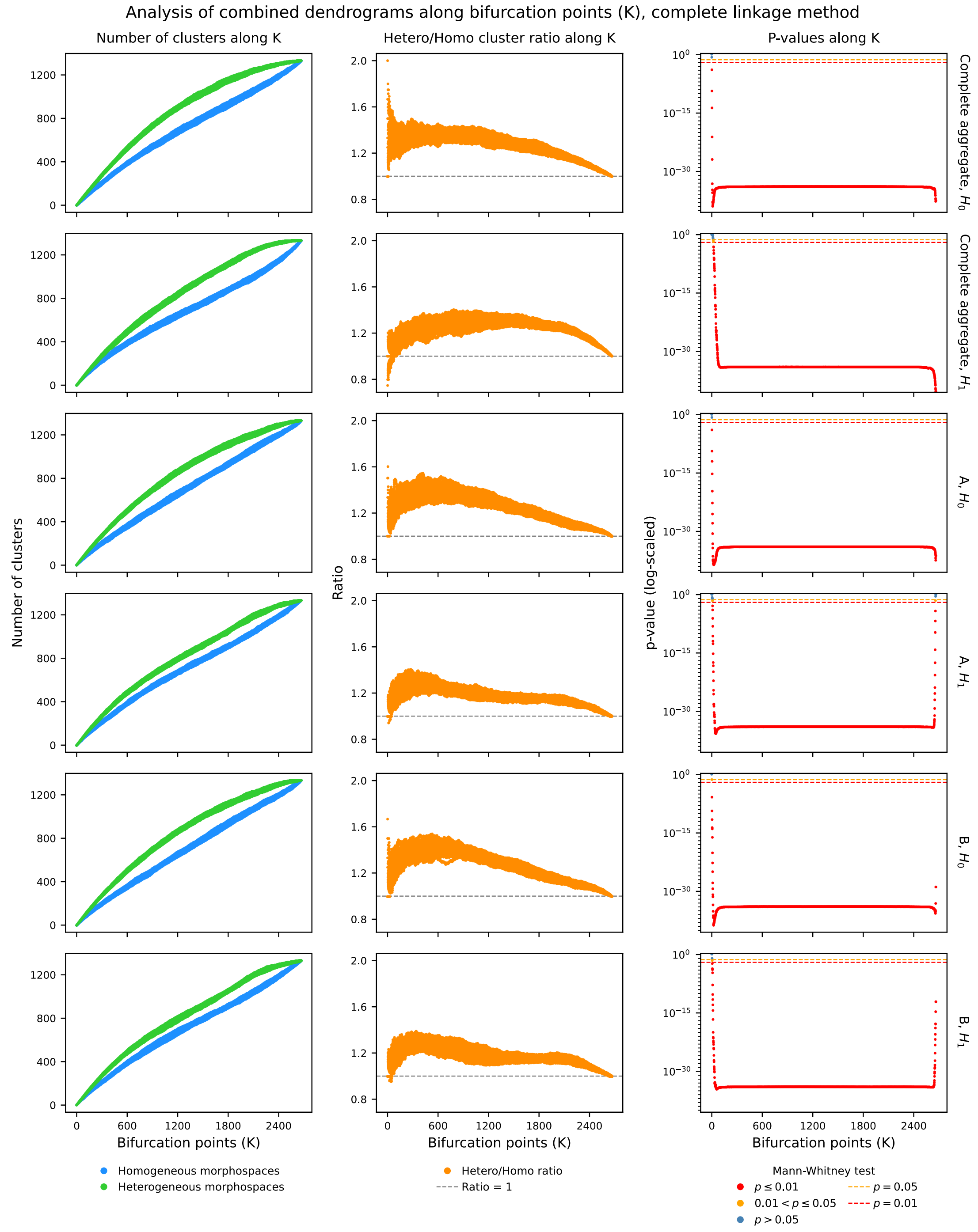


*<u>Supplementary Figure S7.2: Combined-K, complete linkage method</u>*

Comparison of multicellular pattern diversity between homogeneous and heterogeneous morphospaces using TDA, the complete linkage method for hierarchical clustering and the combined approach. Results are shown for all cell configurations (complete aggregate, the 32 A cells or the 32 B cells), and all homology dimensions ($H_0$ and $H_1$). Each row corresponds to a unique combination of cell configuration and homology dimension (e.g. Complete aggregate, $H_0$). The leftmost column shows the number of clusters at each bifurcation point (K) along the combined dendrograms, from root to leaves, for homogeneous (blue) and heterogeneous (green) morphospaces. The middle column shows the ratio of the number of clusters in heterogeneous to homogeneous morphospaces at each bifurcation point. The dashed line marks a ratio of 1. The rightmost column displays the p-values of the Mann Whitney test at each bifurcation point.

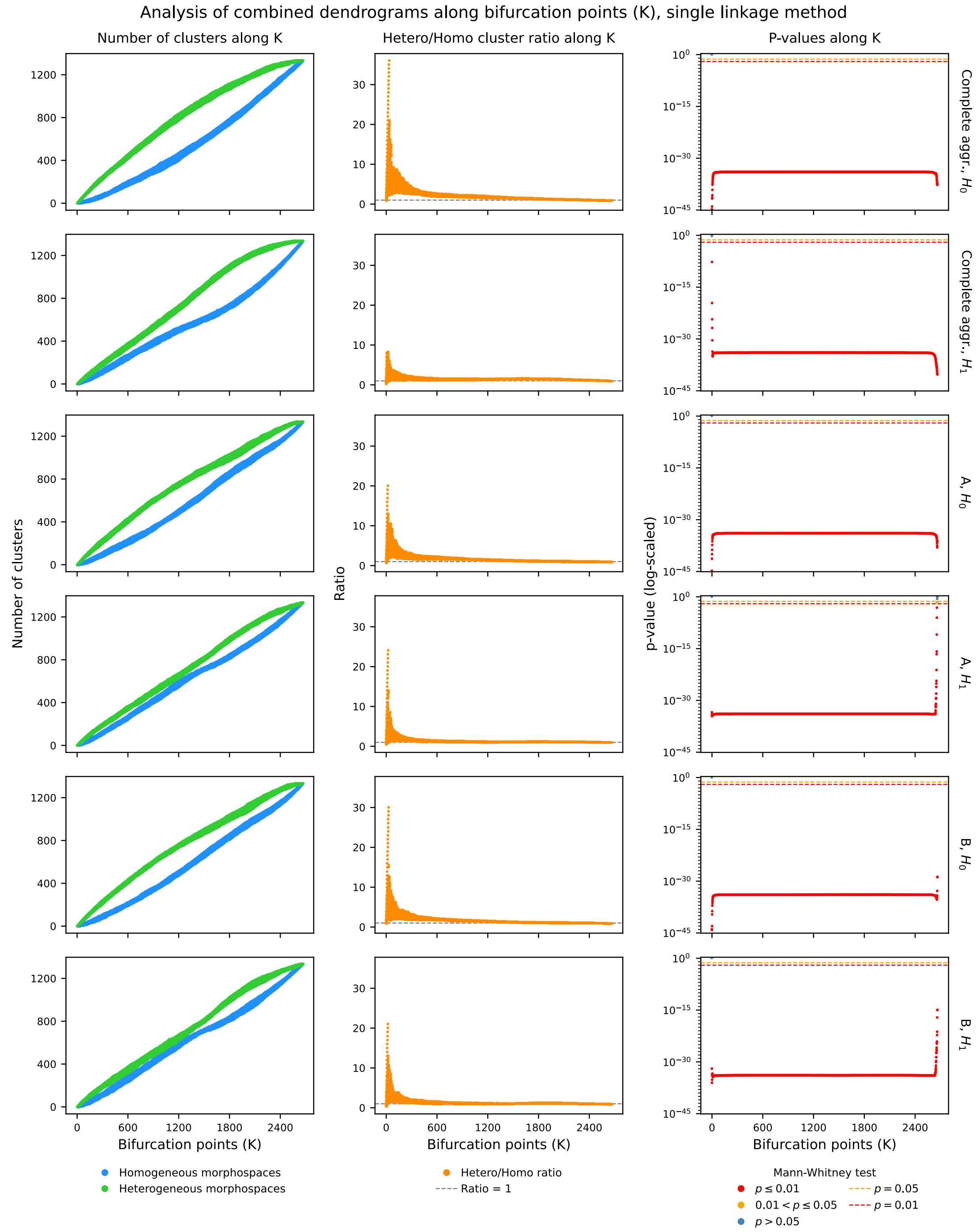


*Supplementary Figure S7.3: Combined-K, single linkage method*

Comparison of multicellular pattern diversity between homogeneous and heterogeneous morphospaces using TDA, the single linkage method for hierarchical clustering and the combined approach. Results are shown for all cell configurations (complete aggregate, the 32 A cells or the

32 B cells), and all homology dimensions ($H_0$ and $H_1$). Each row corresponds to a unique combination of cell configuration and homology dimension (e.g. Complete aggregate, $H_0$). The leftmost column shows the number of clusters at each bifurcation point (K) along the combined dendrograms, from root to leaves, for homogeneous (blue) and heterogeneous (green) morphospaces. The middle column shows the ratio of the number of clusters in heterogeneous to homogeneous morphospaces at each bifurcation point. The dashed line marks a ratio of 1. The rightmost column displays the p-values of the Mann Whitney test at each bifurcation point.

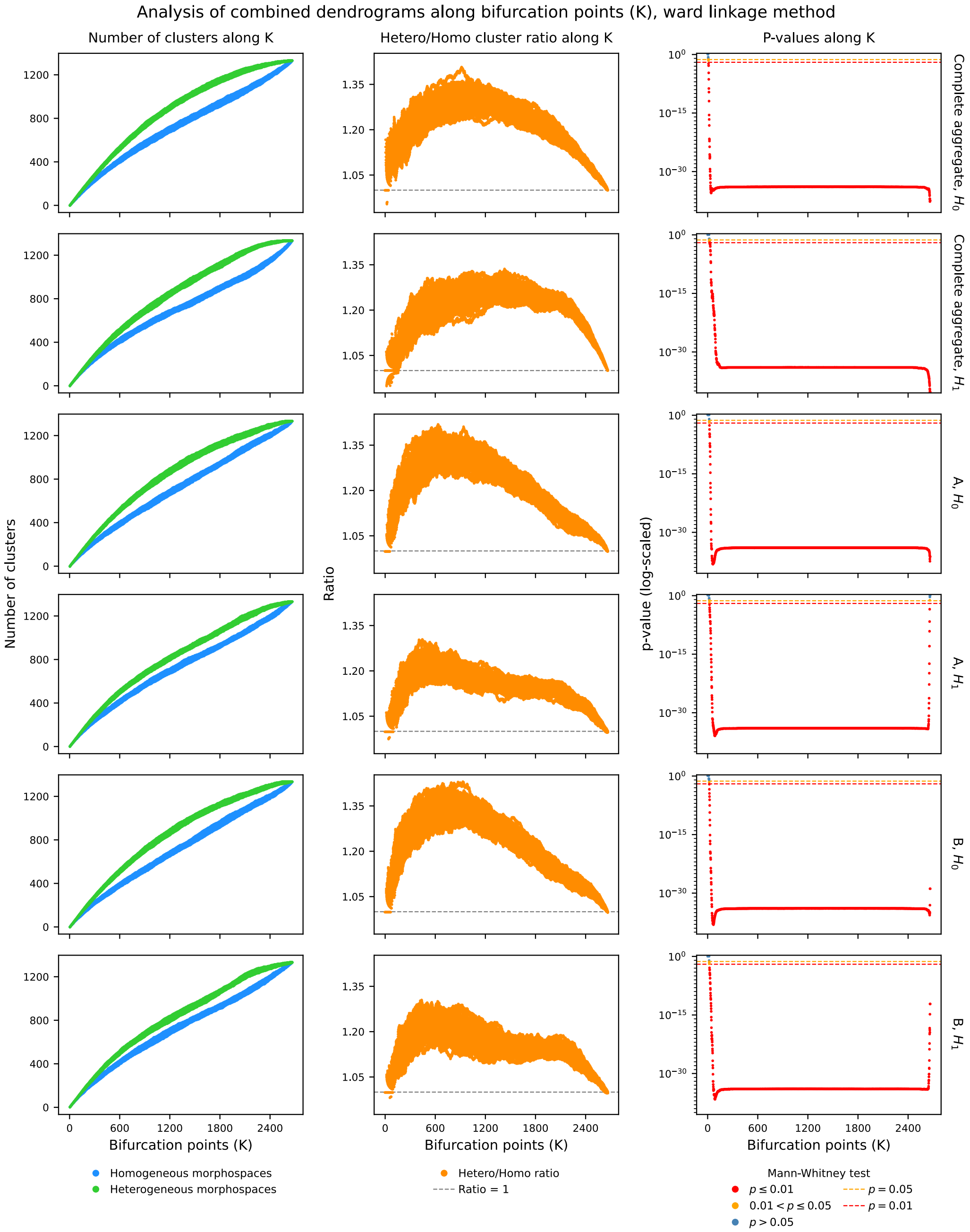


*<u>Supplementary Figure S7.4: Combined-K, ward linkage method</u>*

Comparison of multicellular pattern diversity between homogeneous and heterogeneous morphospaces using TDA, the ward linkage method for hierarchical clustering and the combined approach. Results are shown for all cell configurations (complete aggregate, the 32 A cells or the 32 B cells), and all homology dimensions ($H_0$ and $H_1$). Each row corresponds to a unique combination of cell configuration and homology dimension (e.g. Complete aggregate, $H_0$). The leftmost column shows the number of clusters at each bifurcation point (K) along the combined dendrograms, from root to leaves, for homogeneous (blue) and heterogeneous (green) morphospaces. The middle column shows the ratio of the number of clusters in heterogeneous to homogeneous morphospaces at each bifurcation point. The dashed line marks a ratio of 1. The rightmost column displays the p-values of the Mann Whitney test at each bifurcation point.

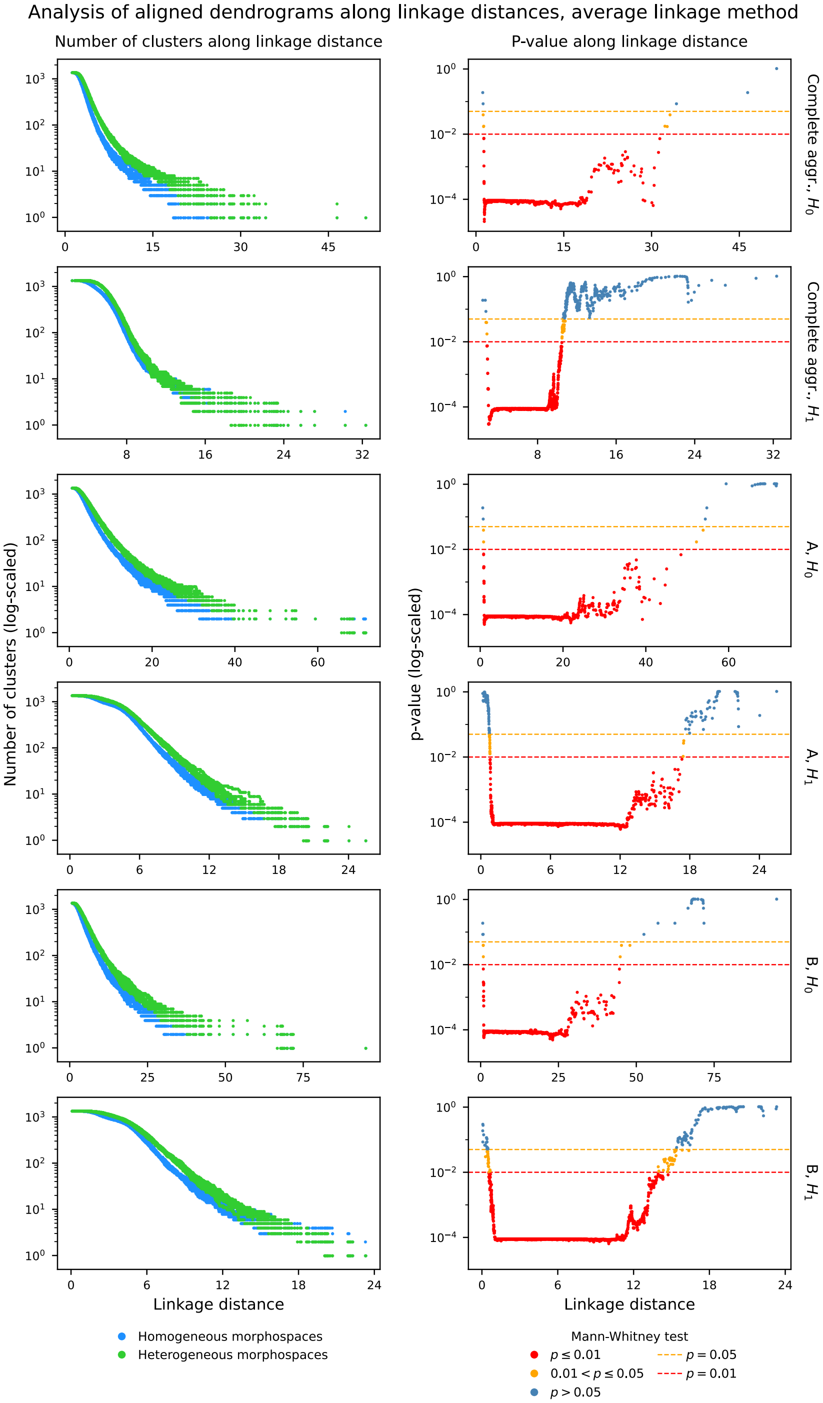


*Supplementary Figure S7.5: Aligned-LinkageDistance, average linkage method*

Comparison of multicellular pattern diversity between homogeneous and heterogeneous morphospaces using TDA, the average linkage method for hierarchical clustering and the aligned approach with linkage distances. Results are shown for all cell configurations (complete aggregate, the 32 A cells or the 32 B cells), and all homology dimensions ($H_0$ and $H_1$). Each row corresponds to a unique combination of cell configuration and homology dimension (e.g. Complete aggregate, $H_0$). The left column shows the number of clusters at each linkage distance along the aligned dendrograms, from leaves to roots, for homogeneous (blue) and heterogeneous (green) morphospaces. The right column displays the p-values of the Mann Whitney test at each distance.

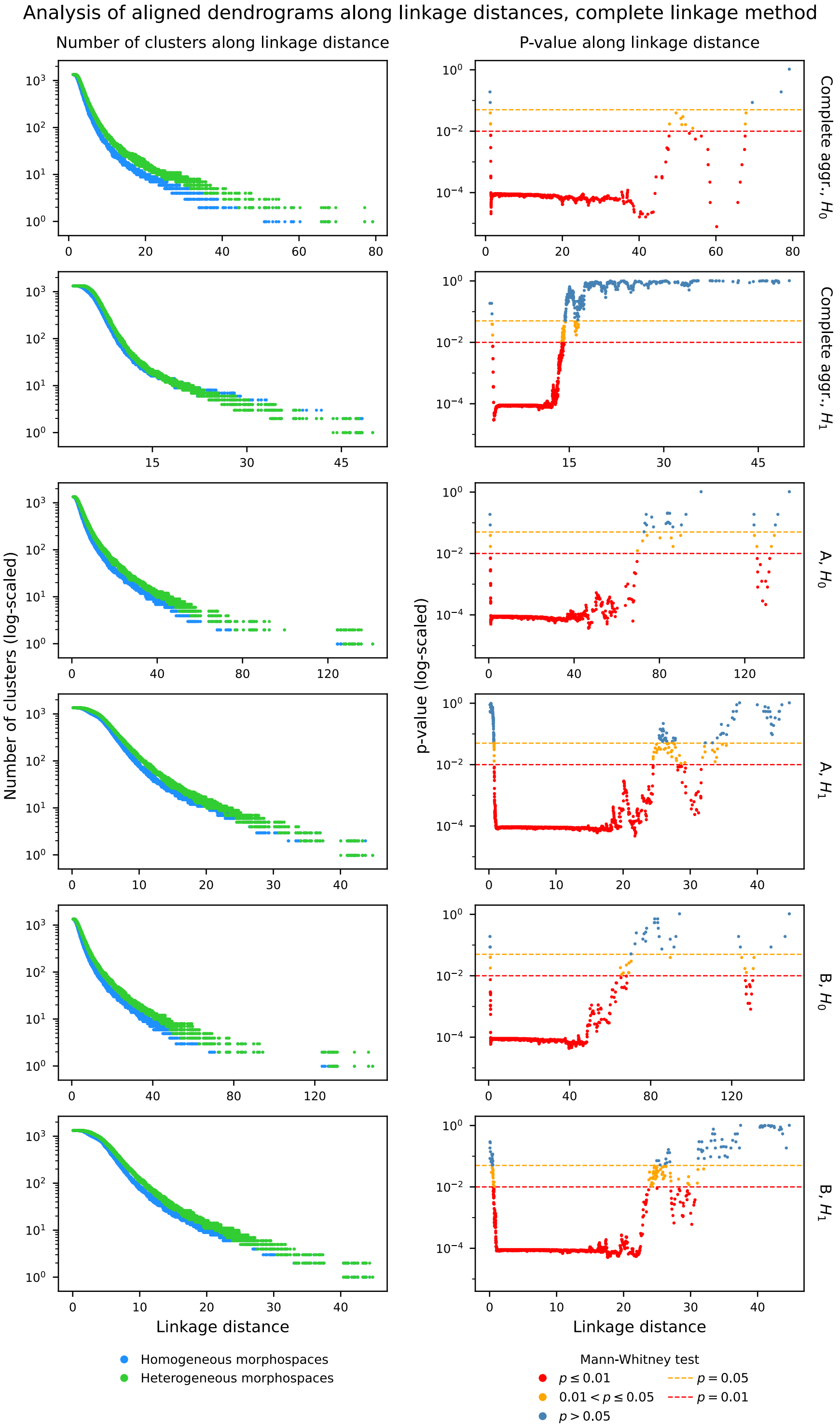


*<u>Supplementary Figure S7.6: Aligned-LinkageDistance, complete linkage method</u>*

Comparison of multicellular pattern diversity between homogeneous and heterogeneous morphospaces using TDA, the complete linkage method for hierarchical clustering and the aligned approach with linkage distances. Results are shown for all cell configurations (complete aggregate, the 32 A cells or the 32 B cells), and all homology dimensions ($H_0$ and $H_1$). Each row corresponds to a unique combination of cell configuration and homology dimension (e.g. Complete aggregate, $H_0$). The left column shows the number of clusters at each linkage distance along the aligned dendrograms, from leaves to roots, for homogeneous (blue) and heterogeneous (green) morphospaces. The right column displays the p-values of the Mann Whitney test at each distance.

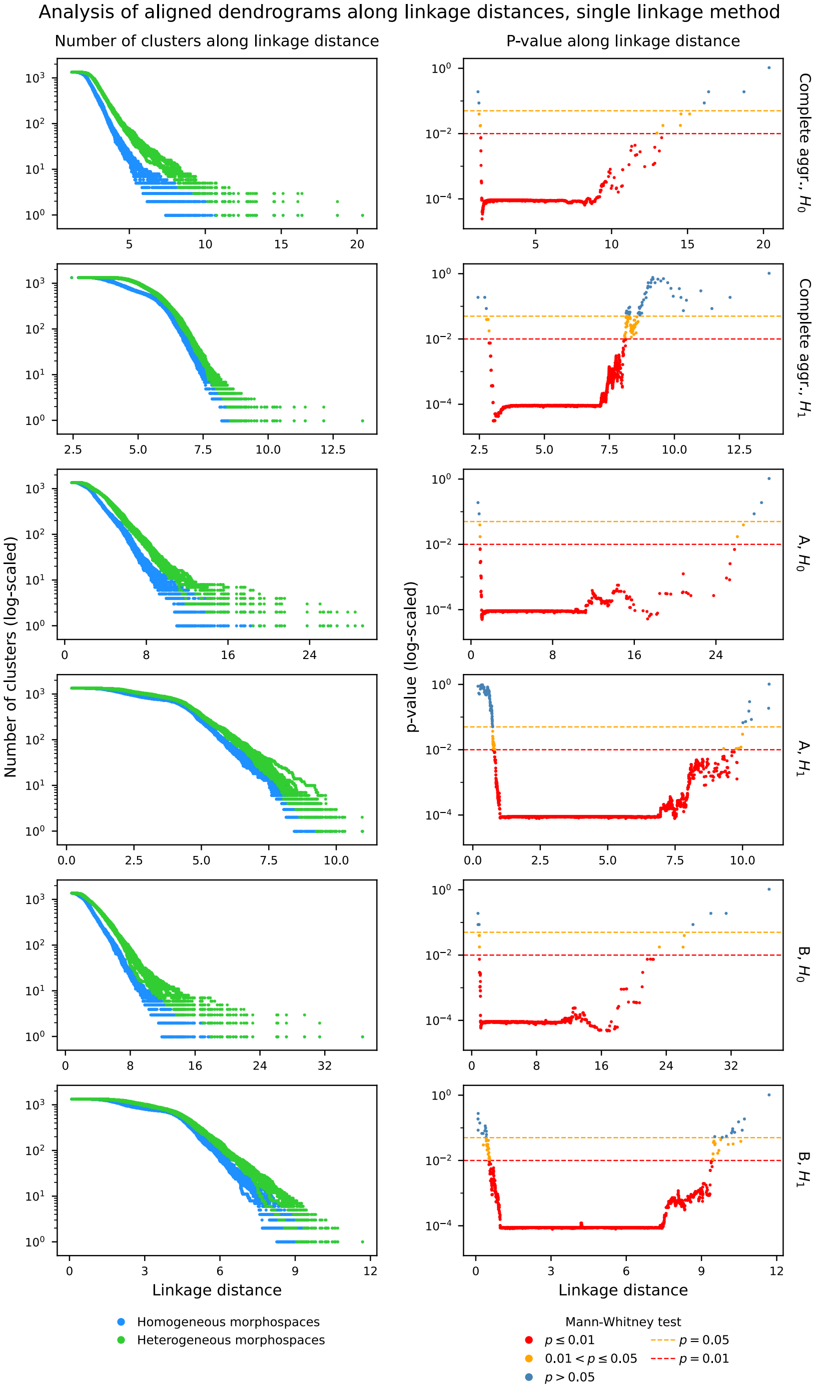


*Supplementary Figure S7.7: Aligned-LinkageDistance, single linkage method*

Comparison of multicellular pattern diversity between homogeneous and heterogeneous morphospaces using TDA, the single linkage method for hierarchical clustering and the aligned approach with linkage distances. Results are shown for all cell configurations (complete aggregate, the 32 A cells or the 32 B cells), and all homology dimensions ($H_0$ and $H_1$). Each row corresponds to a unique combination of cell configuration and homology dimension (e.g. Complete aggregate, $H_0$). The left column shows the number of clusters at each linkage distance along the aligned dendrograms, from leaves to roots, for homogeneous (blue) and heterogeneous (green) morphospaces. The right column displays the p-values of the Mann Whitney test at each distance.

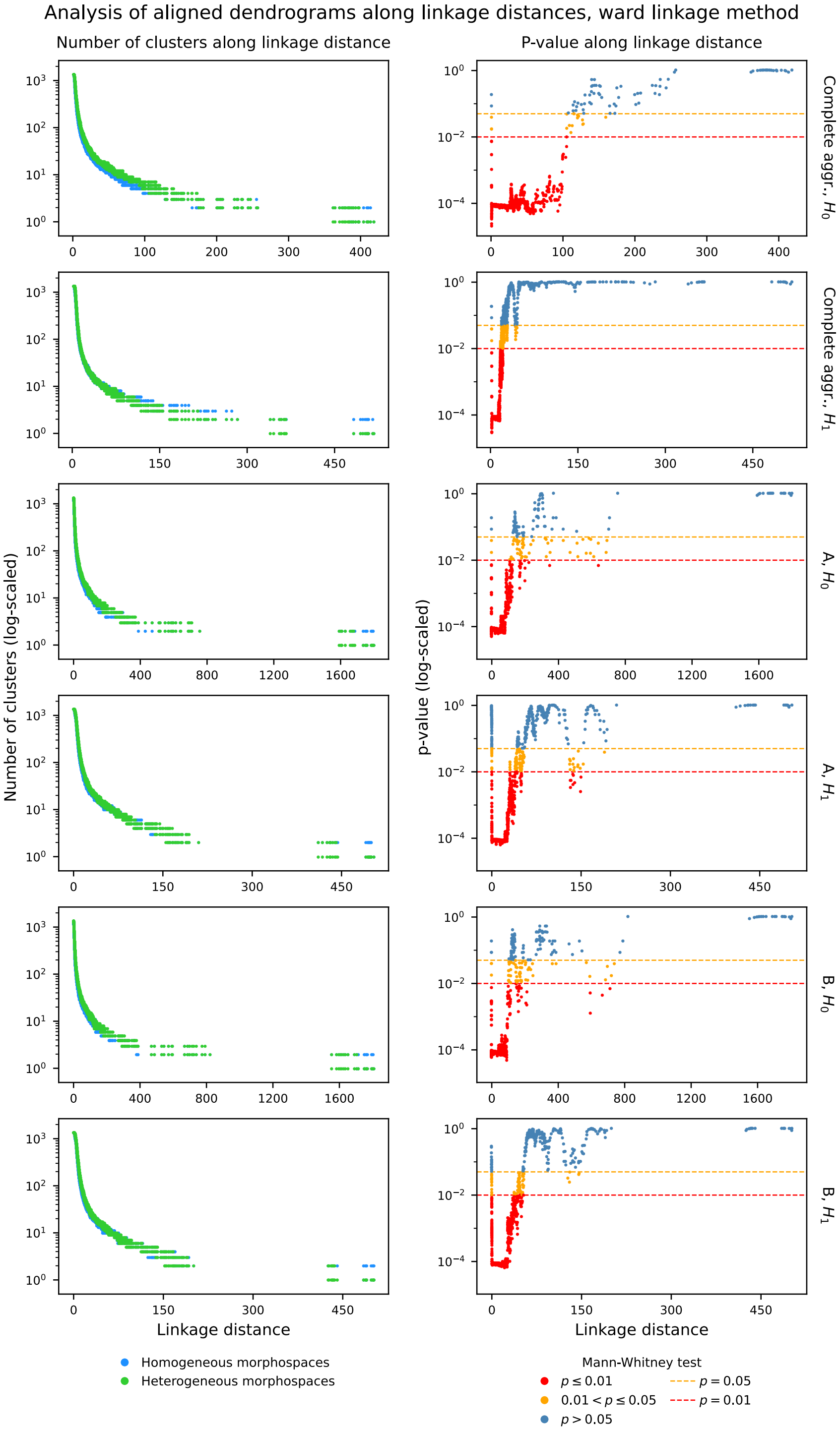


*Supplementary Figure S7.8: Aligned-LinkageDistance, ward linkage method*

Comparison of multicellular pattern diversity between homogeneous and heterogeneous morphospaces using TDA, the ward linkage method for hierarchical clustering and the aligned approach with linkage distances. Results are shown for all cell configurations (complete aggregate, the 32 A cells or the 32 B cells), and all homology dimensions ($H_0$ and $H_1$). Each row corresponds to a unique combination of cell configuration and homology dimension (e.g. Complete aggregate, $H_0$). The left column shows the number of clusters at each linkage distance along the aligned dendrograms, from leaves to roots, for homogeneous (blue) and heterogeneous (green) morphospaces. The right column displays the p-values of the Mann Whitney test at each distance.

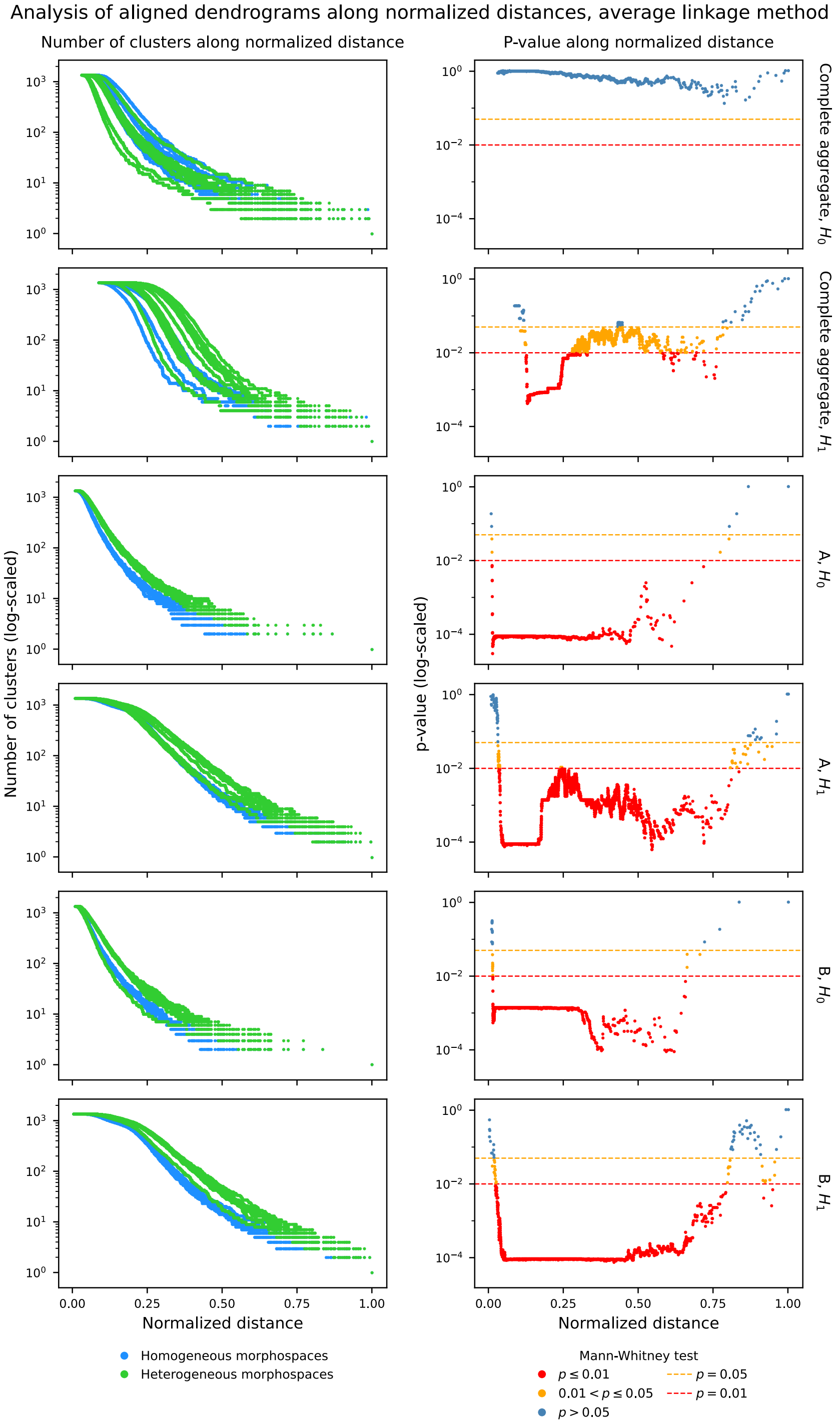


*Supplementary Figure S7.9: Aligned-NormalizedDistance, average linkage method*

Comparison of multicellular pattern diversity between homogeneous and heterogeneous morphospaces using TDA, the average linkage method for hierarchical clustering and the aligned

approach with normalized linkage distances. Results are shown for all cell configurations (complete aggregate, the 32 A cells or the 32 B cells), and all homology dimensions ($H_0$ and $H_1$). Each row corresponds to a unique combination of cell configuration and homology dimension (e.g. Complete aggregate, $H_0$). The left column shows the number of clusters at each normalized distance along the dendrograms, from leaves to roots, for homogeneous (blue) and heterogeneous (green) morphospaces. The right column displays the p-values of the Mann Whitney test at each distance.

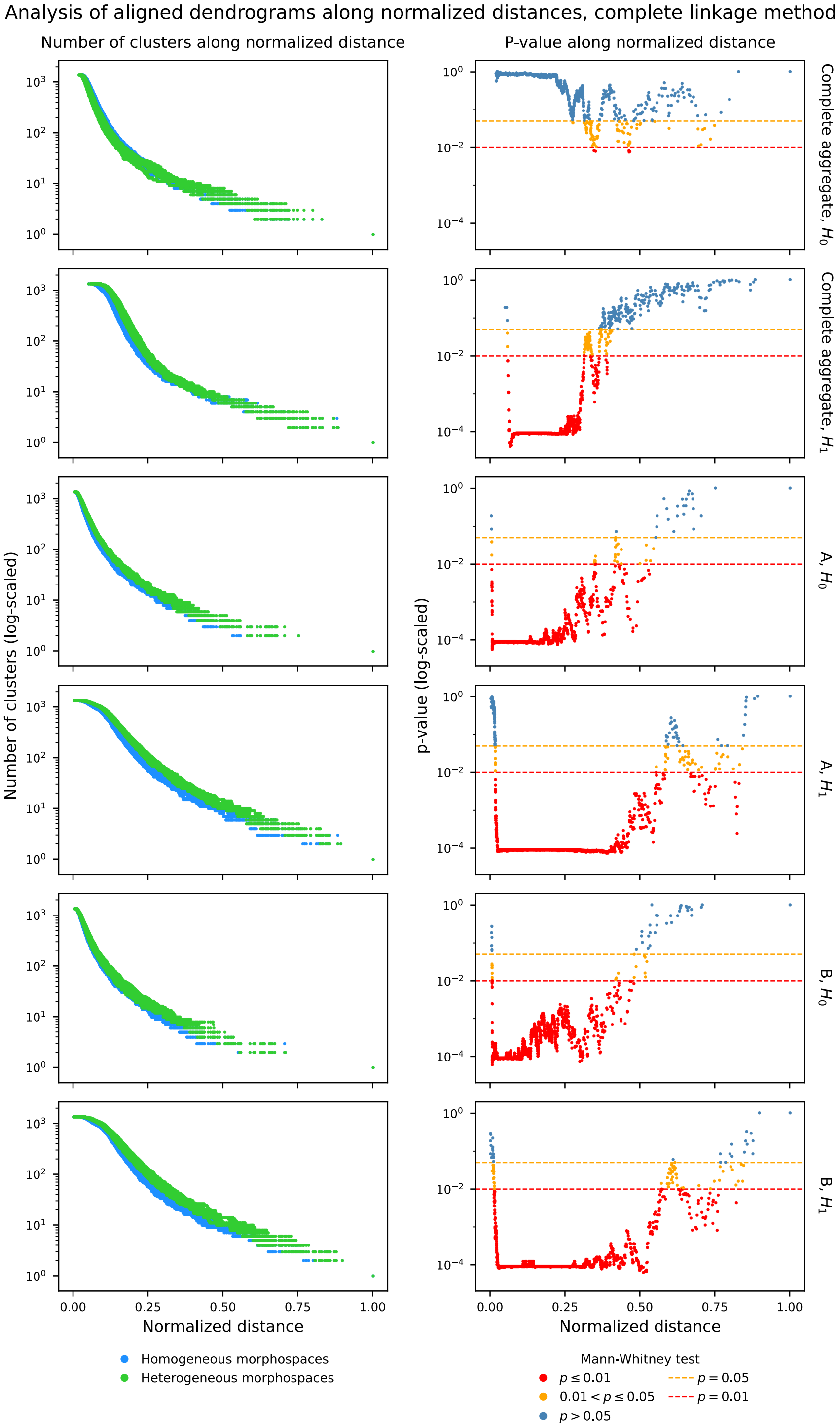


*Supplementary Figure S7.10: Aligned-NormalizedDistance, complete linkage method*

Comparison of multicellular pattern diversity between homogeneous and heterogeneous morphospaces using TDA, the complete linkage method for hierarchical clustering and the aligned

approach with normalized linkage distances. Results are shown for all cell configurations (complete aggregate, the 32 A cells or the 32 B cells), and all homology dimensions ($H_0$ and $H_1$). Each row corresponds to a unique combination of cell configuration and homology dimension (e.g. Complete aggregate, $H_0$). The left column shows the number of clusters at each normalized distance along the dendrograms, from leaves to roots, for homogeneous (blue) and heterogeneous (green) morphospaces. The right column displays the p-values of the Mann Whitney test at each distance.

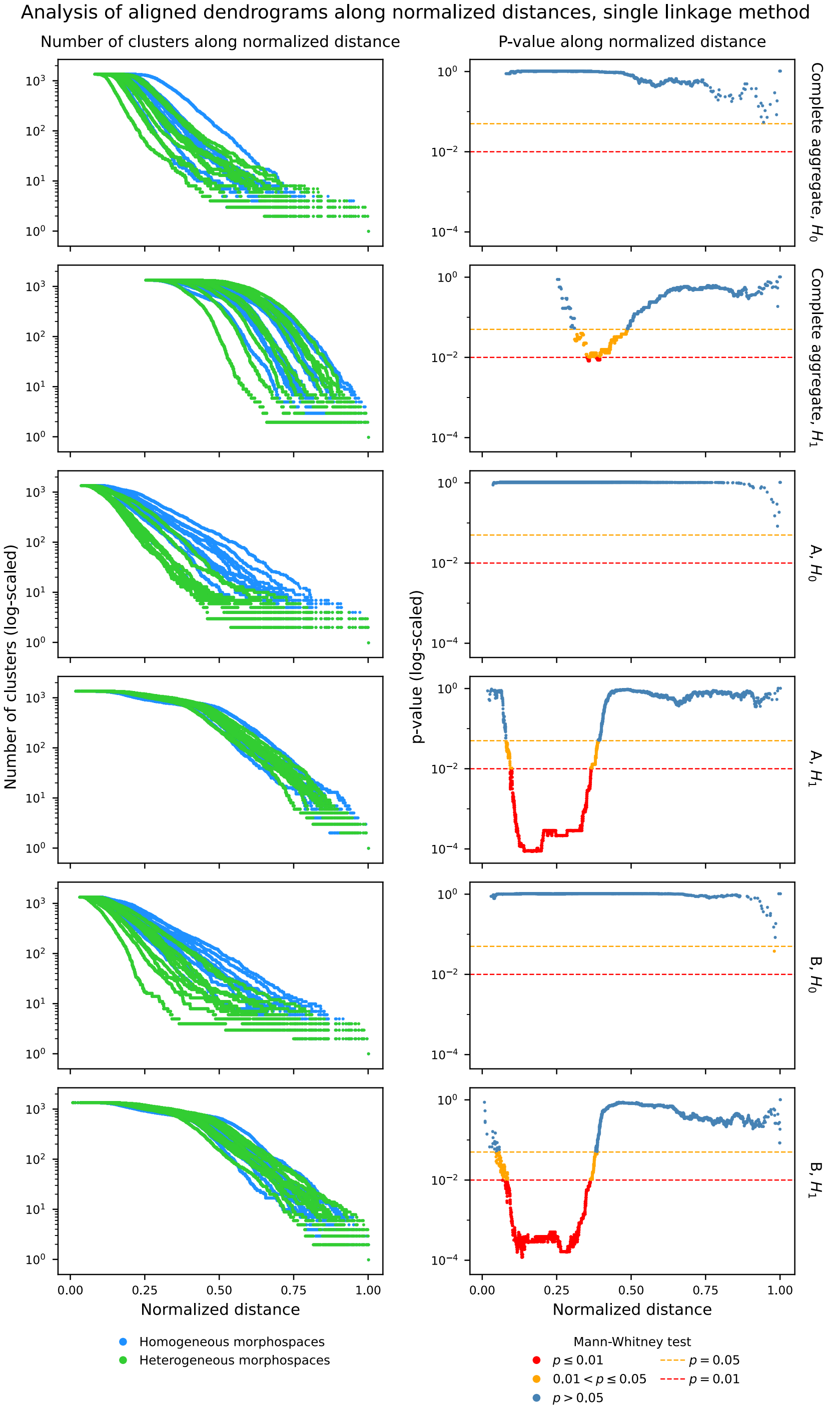


*Supplementary Figure S7.11: Aligned-NormalizedDistance, single linkage method*

Comparison of multicellular pattern diversity between homogeneous and heterogeneous morphospaces using TDA, the single linkage method for hierarchical clustering and the aligned approach with normalized linkage distances. Results are shown for all cell configurations (complete aggregate, the 32 A cells or the 32 B cells), and all homology dimensions ($H_0$ and $H_1$). Each row corresponds to a unique combination of cell configuration and homology dimension (e.g. Complete aggregate, $H_0$). The left column shows the number of clusters at each normalized distance along the dendrograms, from leaves to roots, for homogeneous (blue) and heterogeneous (green) morphospaces. The right column displays the p-values of the Mann Whitney test at each distance.

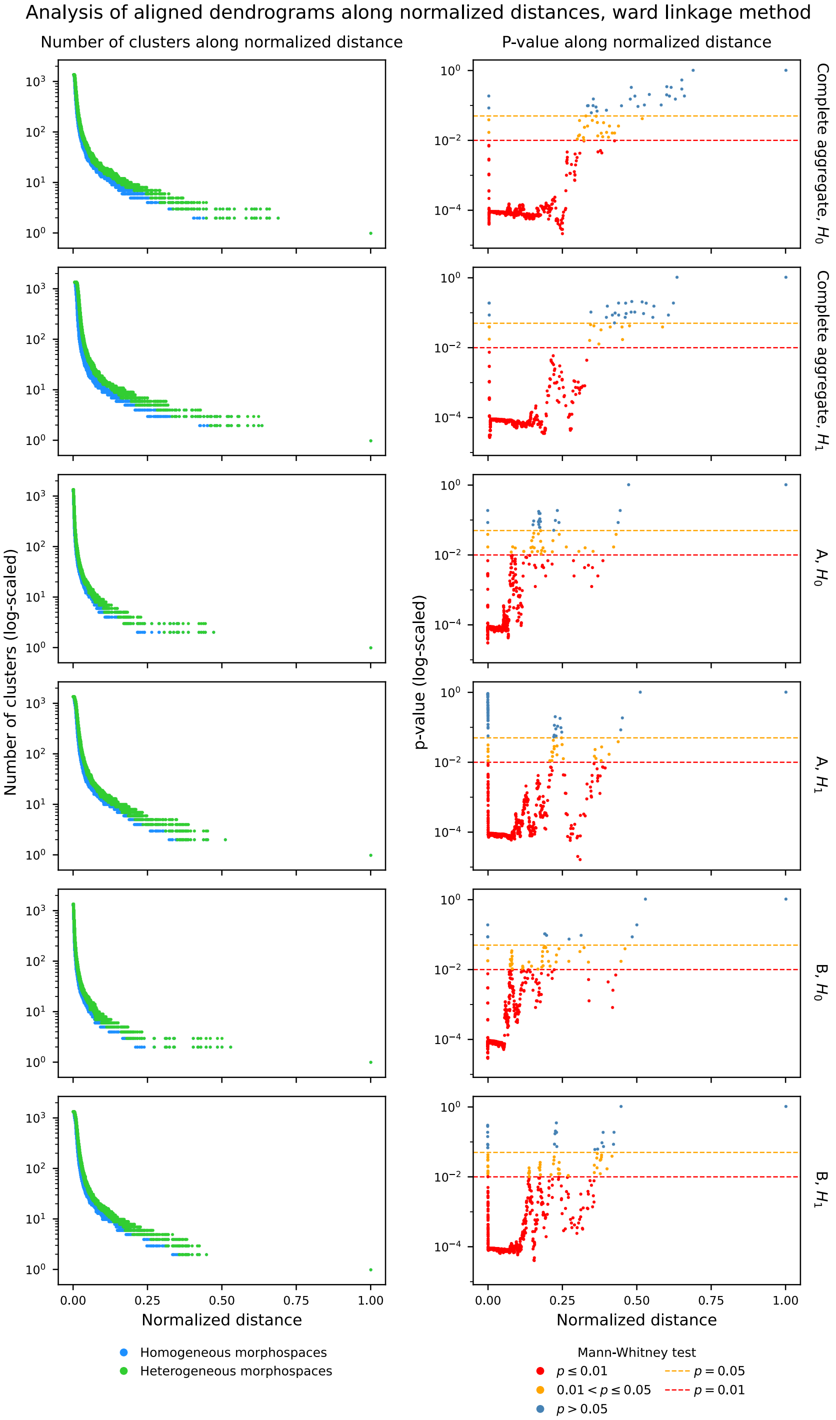


*Supplementary Figure S7.12: Aligned-NormalizedDistance, ward linkage method*

Comparison of multicellular pattern diversity between homogeneous and heterogeneous morphospaces using TDA, the ward linkage method for hierarchical clustering and the aligned

approach with normalized linkage distances. Results are shown for all cell configurations (complete aggregate, the 32 A cells or the 32 B cells), and all homology dimensions ($H_0$ and $H_1$). Each row corresponds to a unique combination of cell configuration and homology dimension (e.g. Complete aggregate, $H_0$). The left column shows the number of clusters at each normalized distance along the dendrograms, from leaves to roots, for homogeneous (blue) and heterogeneous (green) morphospaces. The right column displays the p-values of the Mann Whitney test at each distance.

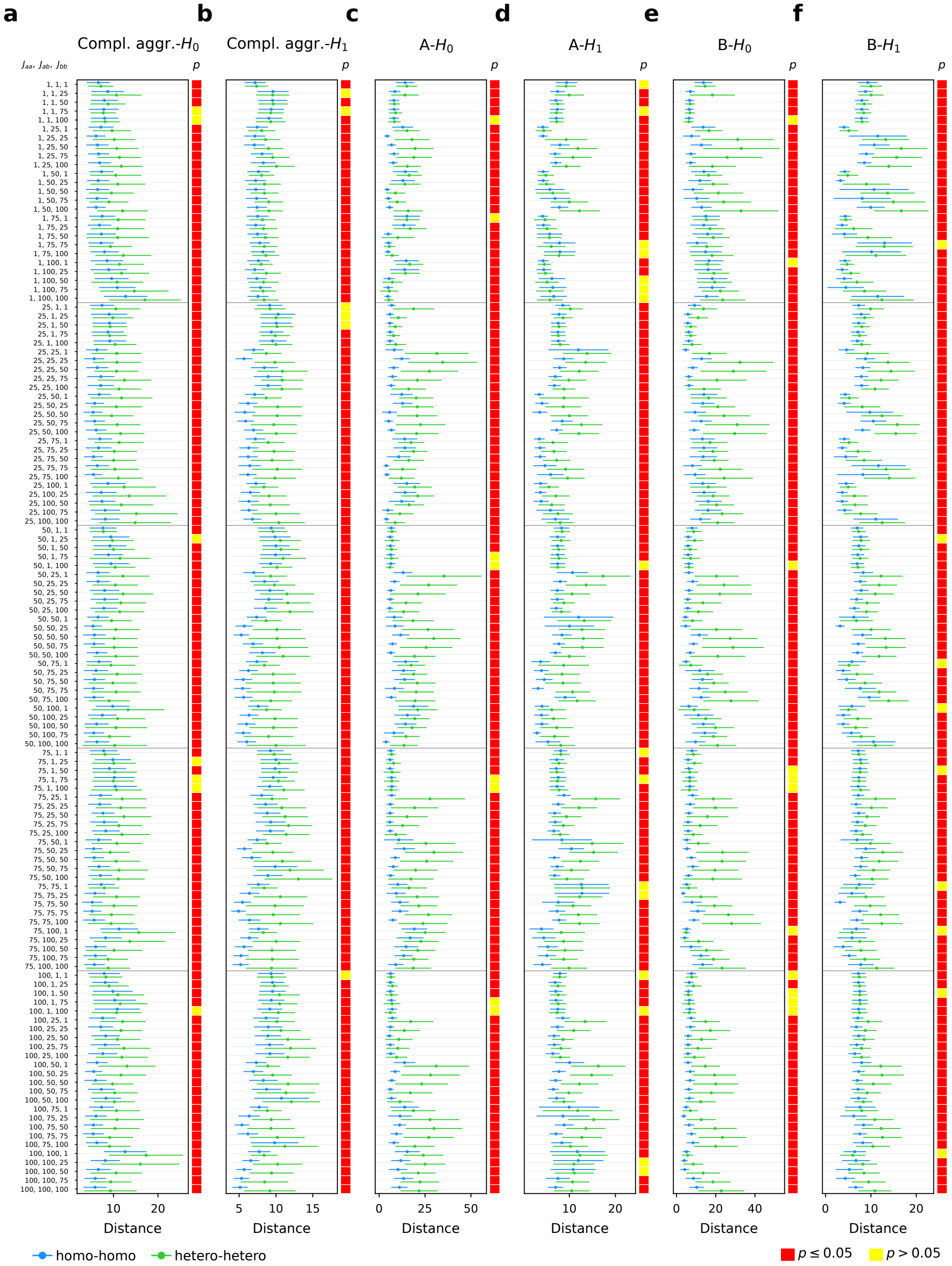


*Supplementary Figure S8: Pairwise Wasserstein Distances between homo-homo and hetero-hetero pairs at same mean adhesion values*

Mean ± SD of pairwise topological distances among homogeneous patterns (blue) and among heterogeneous patterns (green). The colored squares to the right of each panel indicate the p-value of the Mann–Whitney U test: red indicates $p \leq 0.05$, meaning that distances among heterogeneous patterns are significantly larger than among homogeneous patterns; yellow indicates $p > 0.05$. Each panel shows a unique combination of cell configuration (complete aggregate, the 32 A cells or the 32 B cells), and homology dimensions ($H_0$ and $H_1$; e.g. Complete aggregate, $H_0$).

### Number of $H_0$ along radii, Complete aggregate (page 1/3)

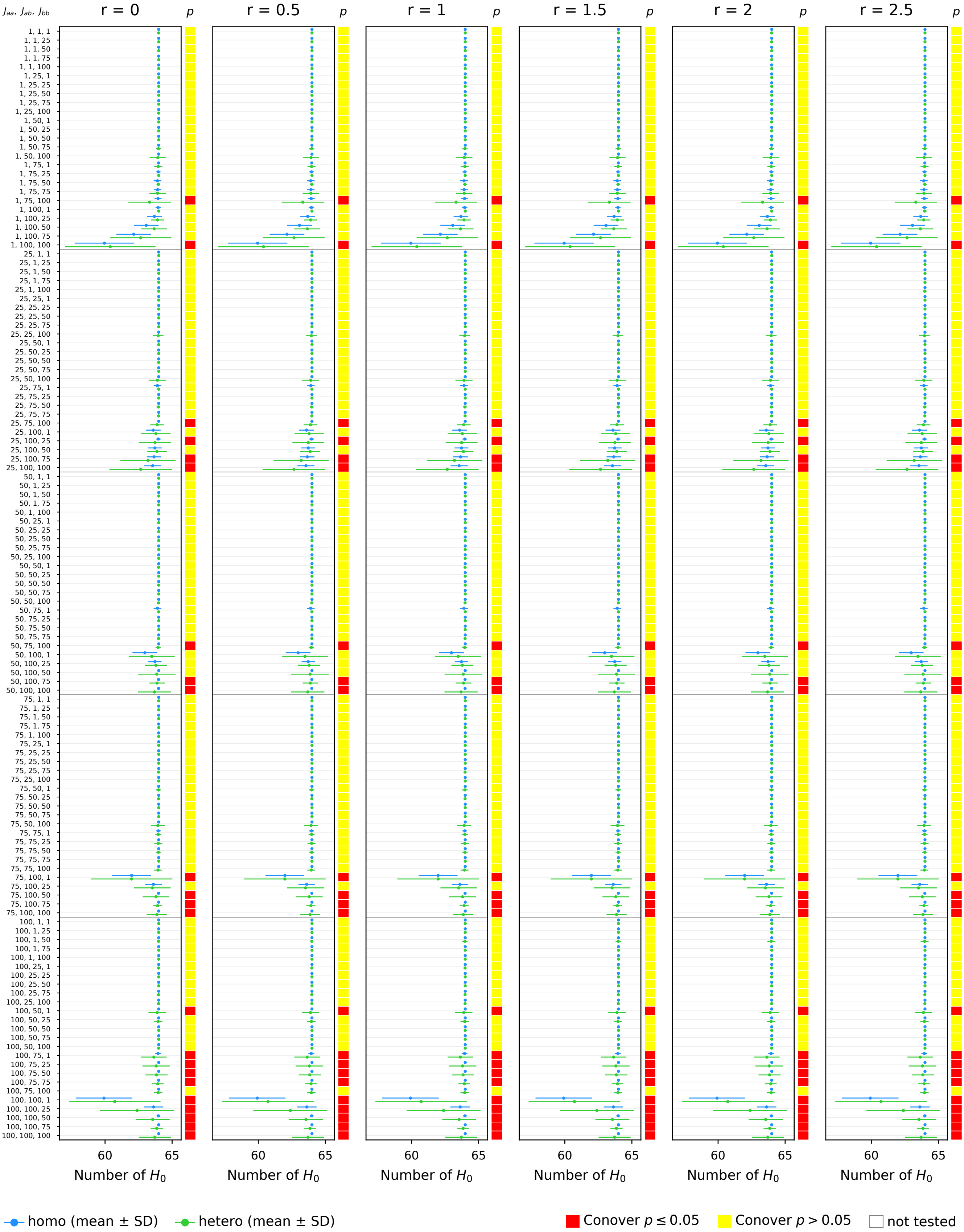

Number of $H_0$ along radii, Complete aggregate (page 2/3)

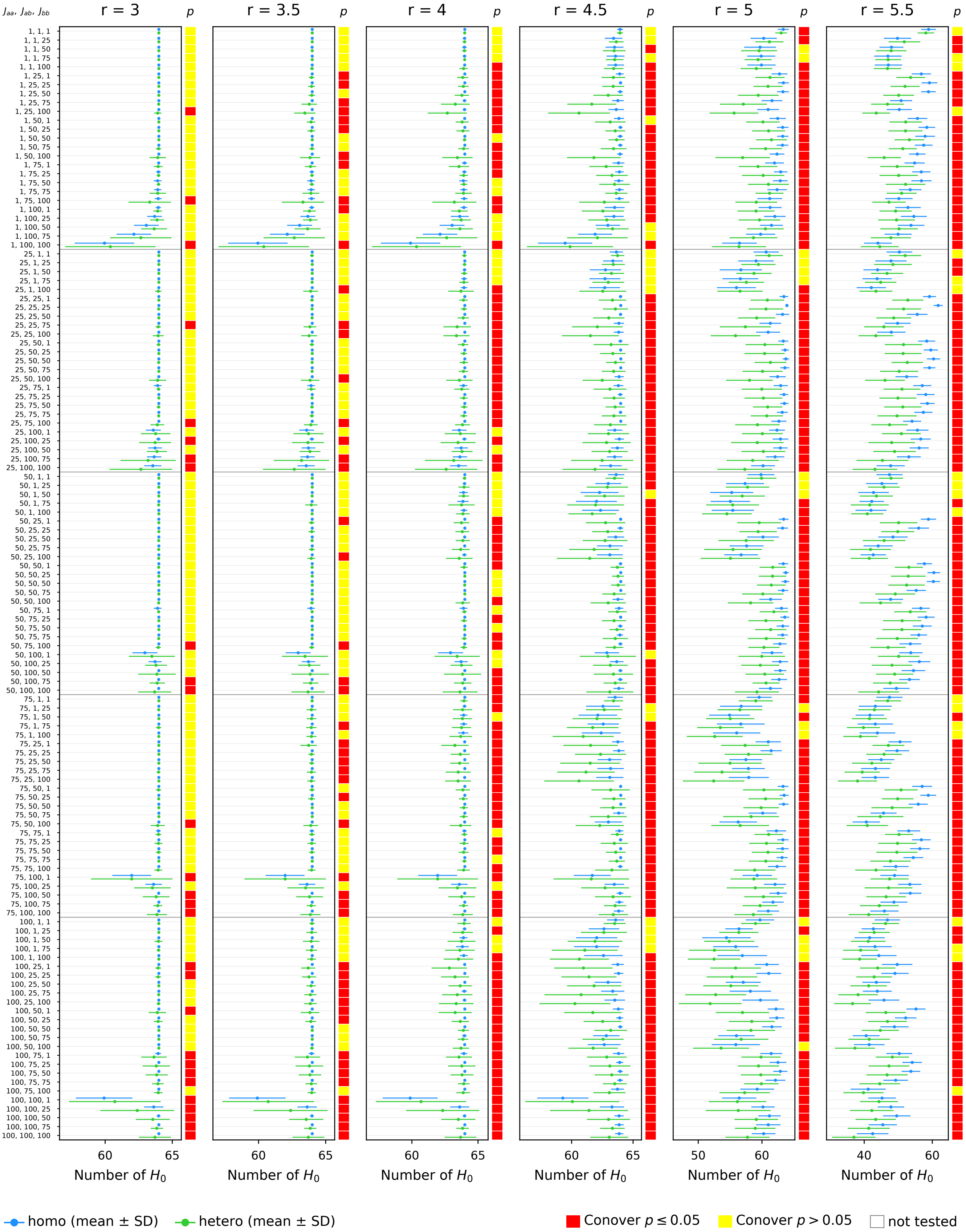

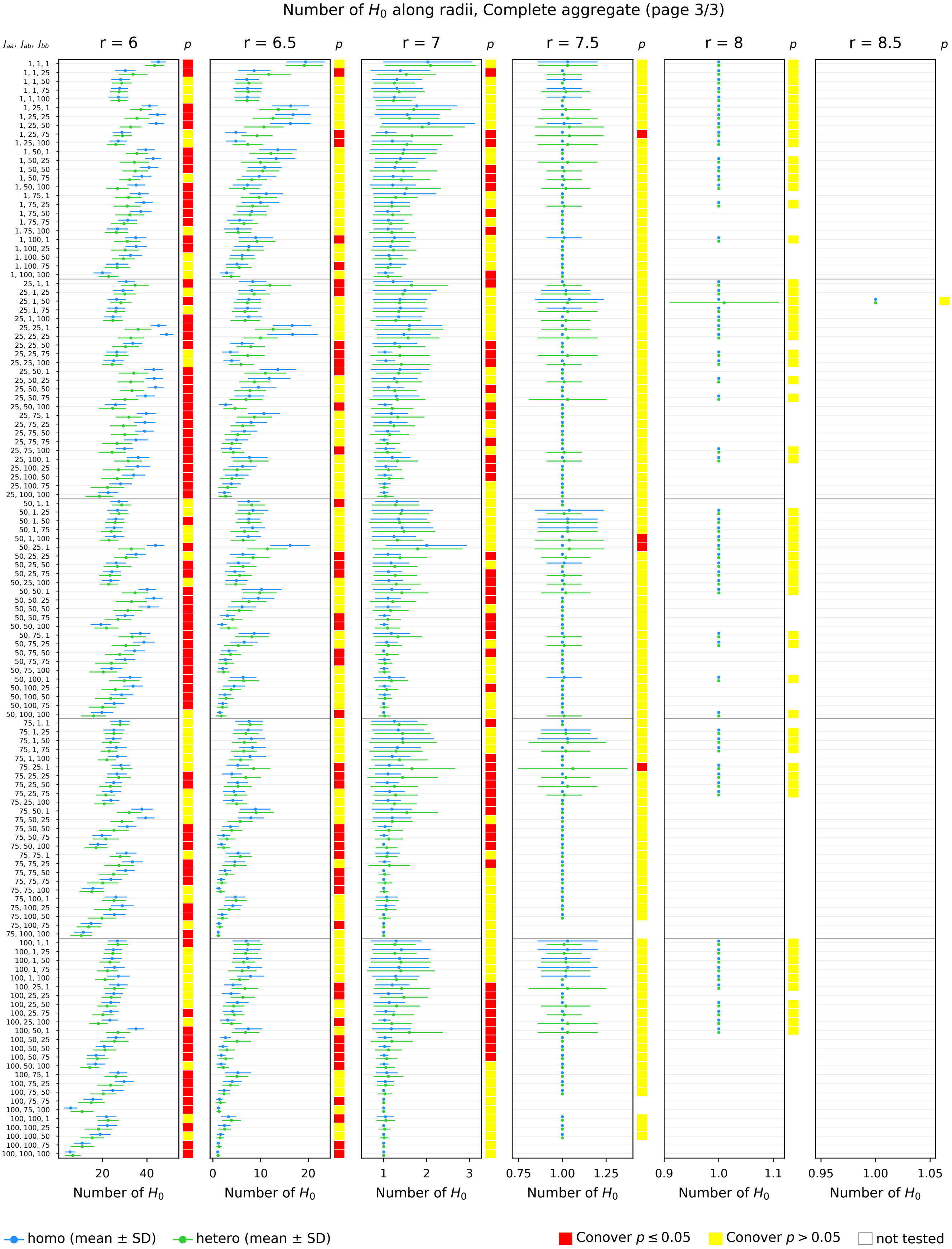

Number of $H_0$ along radii, Complete aggregate (page 3/3)
$J_{aa}$, $J_{ab}$, $J_{bb}$
r = 6
$p$
r = 6.5
$p$
r = 7
$p$
r = 7.5
$p$
r = 8
$p$
r = 8.5
$p$
1, 1, 1
1, 1, 25
1, 1, 50
1, 1, 75
1, 1, 100
1, 25, 1
1, 25, 25
1, 25, 50
1, 25, 75
1, 25, 100
1, 50, 1
1, 50, 25
1, 50, 50
1, 50, 75
1, 50, 100
1, 75, 1
1, 75, 25
1, 75, 50
1, 75, 75
1, 75, 100
1, 100, 1
1, 100, 25
1, 100, 50
1, 100, 75
1, 100, 100
25, 1, 1
25, 1, 25
25, 1, 50
25, 1, 75
25, 1, 100
25, 25, 1
25, 25, 25
25, 25, 50
25, 25, 75
25, 25, 100
25, 50, 1
25, 50, 25
25, 50, 50
25, 50, 75
25, 50, 100
25, 75, 1
25, 75, 25
25, 75, 50
25, 75, 75
25, 75, 100
25, 100, 1
25, 100, 25
25, 100, 50
25, 100, 75
25, 100, 100
50, 1, 1
50, 1, 25
50, 1, 50
50, 1, 75
50, 1, 100
50, 25, 1
50, 25, 25
50, 25, 50
50, 25, 75
50, 25, 100
50, 50, 1
50, 50, 25
50, 50, 50
50, 50, 75
50, 50, 100
50, 75, 1
50, 75, 25
50, 75, 50
50, 75, 75
50, 75, 100
50, 100, 1
50, 100, 25
50, 100, 50
50, 100, 75
50, 100, 100
75, 1, 1
75, 1, 25
75, 1, 50
75, 1, 75
75, 1, 100
75, 25, 1
75, 25, 25
75, 25, 50
75, 25, 75
75, 25, 100
75, 50, 1
75, 50, 25
75, 50, 50
75, 50, 75
75, 50, 100
75, 75, 1
75, 75, 25
75, 75, 50
75, 75, 75
75, 75, 100
75, 100, 1
75, 100, 25
75, 100, 50
75, 100, 75
75, 100, 100
100, 1, 1
100, 1, 25
100, 1, 50
100, 1, 75
100, 1, 100
100, 25, 1
100, 25, 25
100, 25, 50
100, 25, 75
100, 25, 100
100, 50, 1
100, 50, 25
100, 50, 50
100, 50, 75
100, 50, 100
100, 75, 1
100, 75, 25
100, 75, 50
100, 75, 75
100, 75, 100
100, 100, 1
100, 100, 25
100, 100, 50
100, 100, 75
100, 100, 100
20 40
Number of $H_0$
0 10 20
Number of $H_0$
1 2 3
Number of $H_0$
0.75 1.00 1.25
Number of $H_0$
0.9 1.0 1.1
Number of $H_0$
0.95 1.00 1.05
Number of $H_0$
homo (mean ± SD)
hetero (mean ± SD)
Conover $p \leq 0.05$
Conover $p > 0.05$
not tested

##### *Supplementary Figure S9.1: Dispersion in the number of H0 at all radii at same mean adhesion values for complete aggregates*

Mean ± SD of the number of $H_0$ features in homogeneous (blue) and heterogeneous (green) aggregates at all filtration radii. Each plot corresponds to a single radius. The colored squares to the right of each plot indicate the p-value of the Conover test: red indicates $p \leq 0.05$, meaning that the dispersion in the number of $H_0$ features is larger on heterogeneous than on homogeneous aggregates; yellow indicates $p > 0.05$. Results in all plots are shown for the complete aggregate. Each row represents one of the 125 contact energy combinations, labelled by its contact energies $(J_{aa}, J_{ab}, J_{bb})$.

### Number of $H_1$ along radii, Complete aggregate (page 1/5)

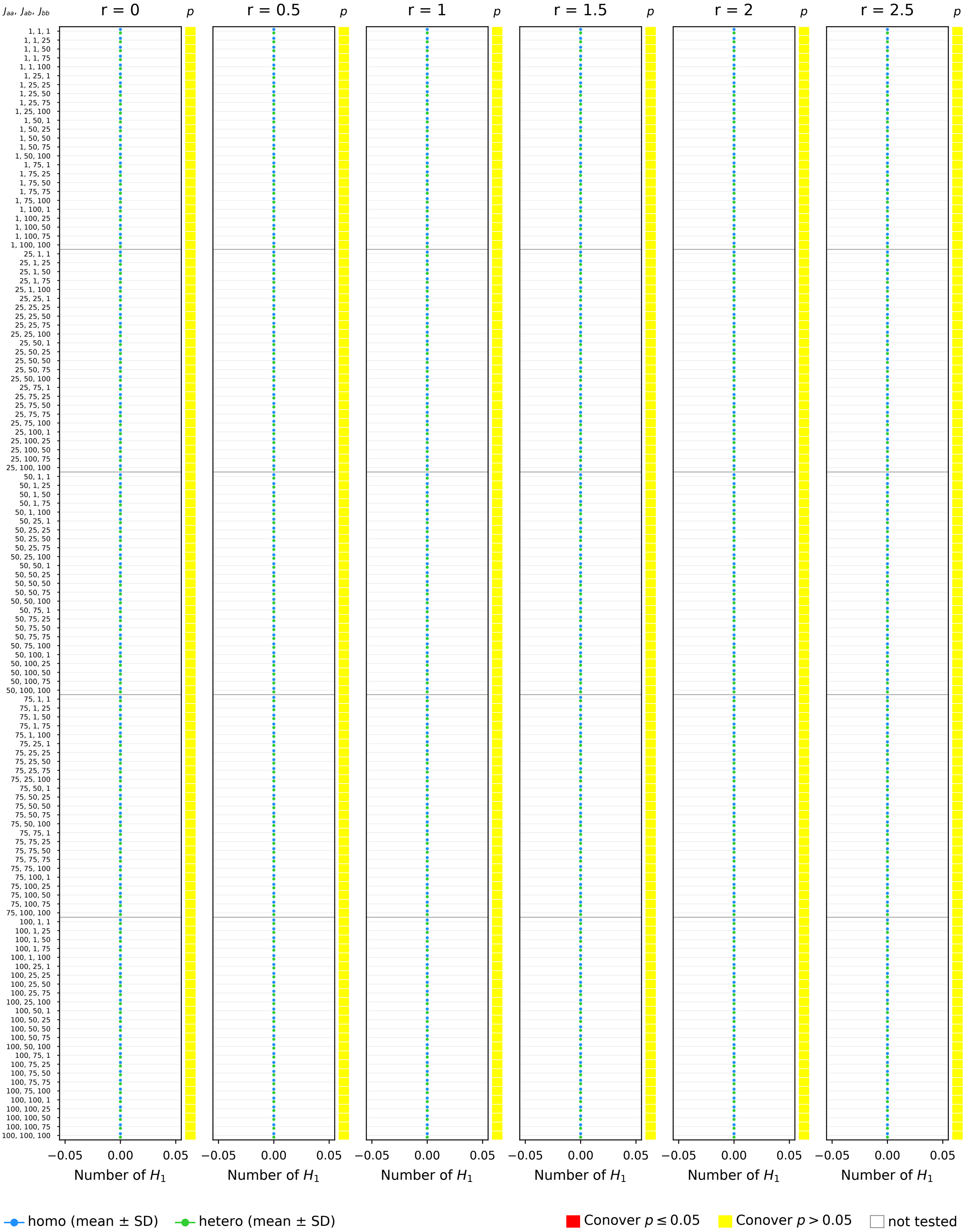

### Number of $H_1$ along radii, Complete aggregate (page 2/5)

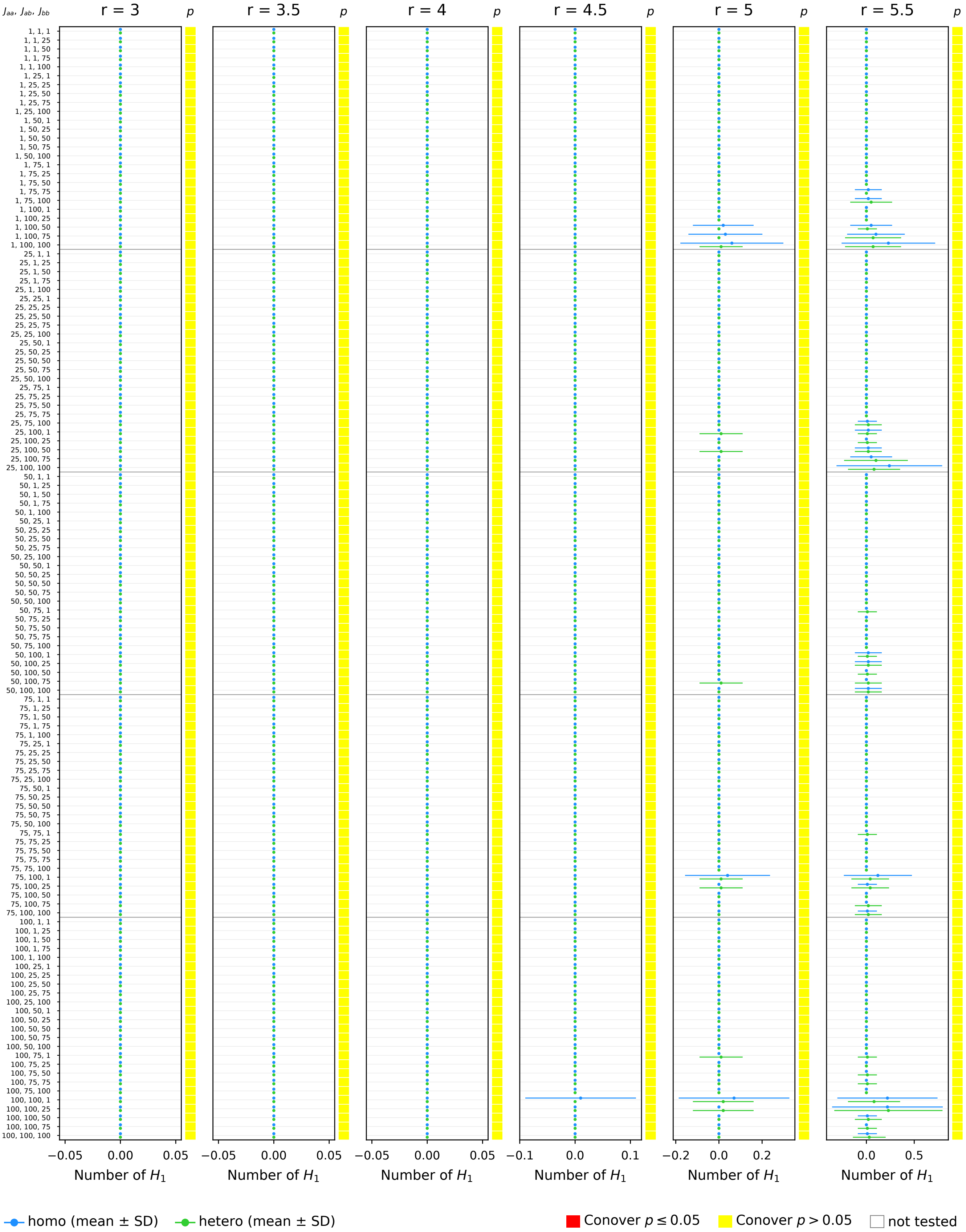

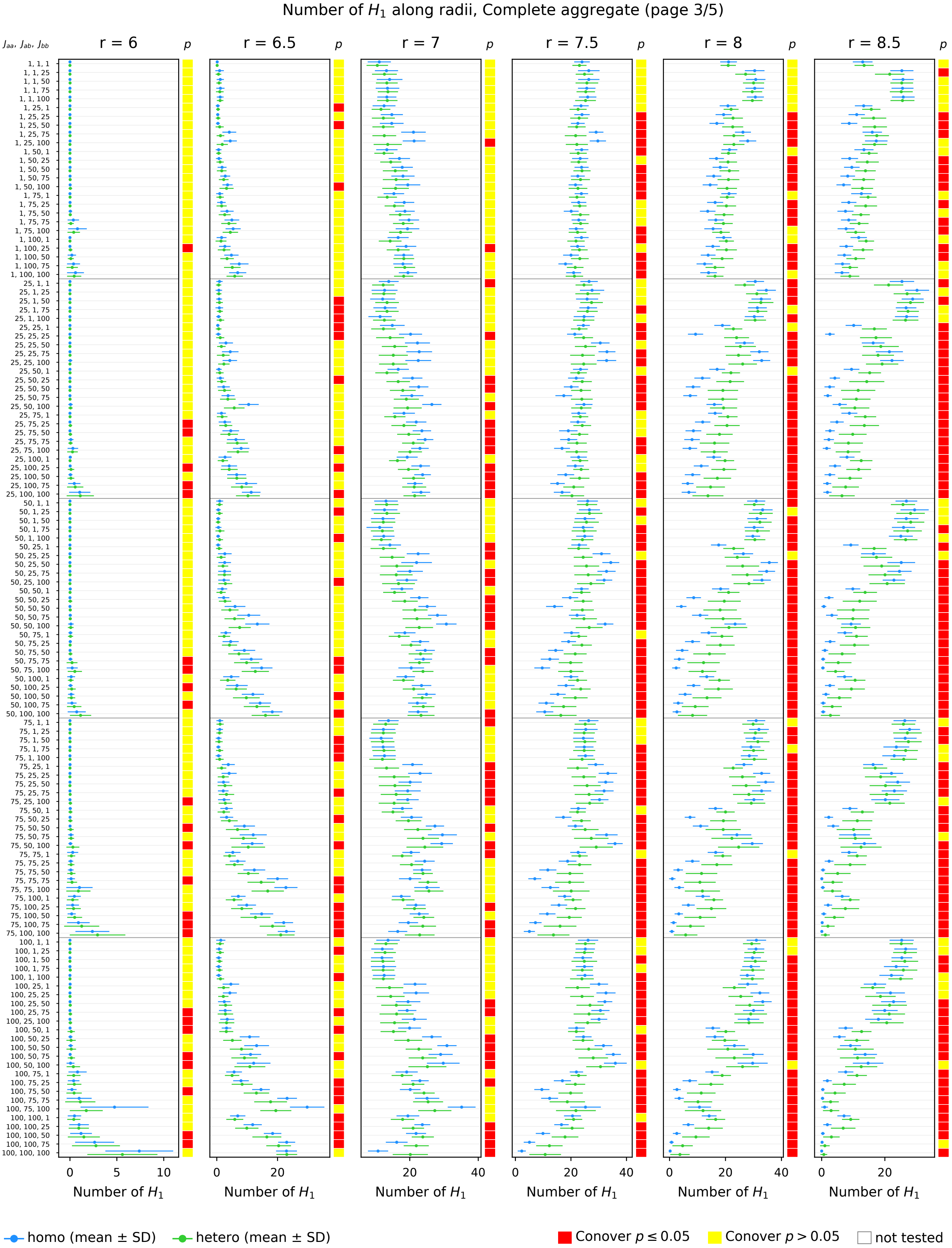

Number of $H_1$ along radii, Complete aggregate (page 3/5)
$J_{aa}$, $J_{ab}$, $J_{bb}$
r = 6
$p$
r = 6.5
$p$
r = 7
$p$
r = 7.5
$p$
r = 8
$p$
r = 8.5
$p$
1, 1, 1
1, 1, 25
1, 1, 50
1, 1, 75
1, 1, 100
1, 25, 1
1, 25, 25
1, 25, 50
1, 25, 75
1, 25, 100
1, 50, 1
1, 50, 25
1, 50, 50
1, 50, 75
1, 50, 100
1, 75, 1
1, 75, 25
1, 75, 50
1, 75, 75
1, 75, 100
1, 100, 1
1, 100, 25
1, 100, 50
1, 100, 75
1, 100, 100
25, 1, 1
25, 1, 25
25, 1, 50
25, 1, 75
25, 1, 100
25, 25, 1
25, 25, 25
25, 25, 50
25, 25, 75
25, 25, 100
25, 50, 1
25, 50, 25
25, 50, 50
25, 50, 75
25, 50, 100
25, 75, 1
25, 75, 25
25, 75, 50
25, 75, 75
25, 75, 100
25, 100, 1
25, 100, 25
25, 100, 50
25, 100, 75
25, 100, 100
50, 1, 1
50, 1, 25
50, 1, 50
50, 1, 75
50, 1, 100
50, 25, 1
50, 25, 25
50, 25, 50
50, 25, 75
50, 25, 100
50, 50, 1
50, 50, 25
50, 50, 50
50, 50, 75
50, 50, 100
50, 75, 1
50, 75, 25
50, 75, 50
50, 75, 75
50, 75, 100
50, 100, 1
50, 100, 25
50, 100, 50
50, 100, 75
50, 100, 100
75, 1, 1
75, 1, 25
75, 1, 50
75, 1, 75
75, 1, 100
75, 25, 1
75, 25, 25
75, 25, 50
75, 25, 75
75, 25, 100
75, 50, 1
75, 50, 25
75, 50, 50
75, 50, 75
75, 50, 100
75, 75, 1
75, 75, 25
75, 75, 50
75, 75, 75
75, 75, 100
75, 100, 1
75, 100, 25
75, 100, 50
75, 100, 75
75, 100, 100
100, 1, 1
100, 1, 25
100, 1, 50
100, 1, 75
100, 1, 100
100, 25, 1
100, 25, 25
100, 25, 50
100, 25, 75
100, 25, 100
100, 50, 1
100, 50, 25
100, 50, 50
100, 50, 75
100, 50, 100
100, 75, 1
100, 75, 25
100, 75, 50
100, 75, 75
100, 75, 100
100, 100, 1
100, 100, 25
100, 100, 50
100, 100, 75
100, 100, 100
0 5 10
Number of $H_1$
0 20
Number of $H_1$
20 40
Number of $H_1$
0 20 40
Number of $H_1$
0 20 40
Number of $H_1$
0 20
Number of $H_1$
homo (mean ± SD)
hetero (mean ± SD)
Conover $p \leq 0.05$
Conover $p > 0.05$
not tested

Number of $H_1$ along radii, Complete aggregate (page 4/5)

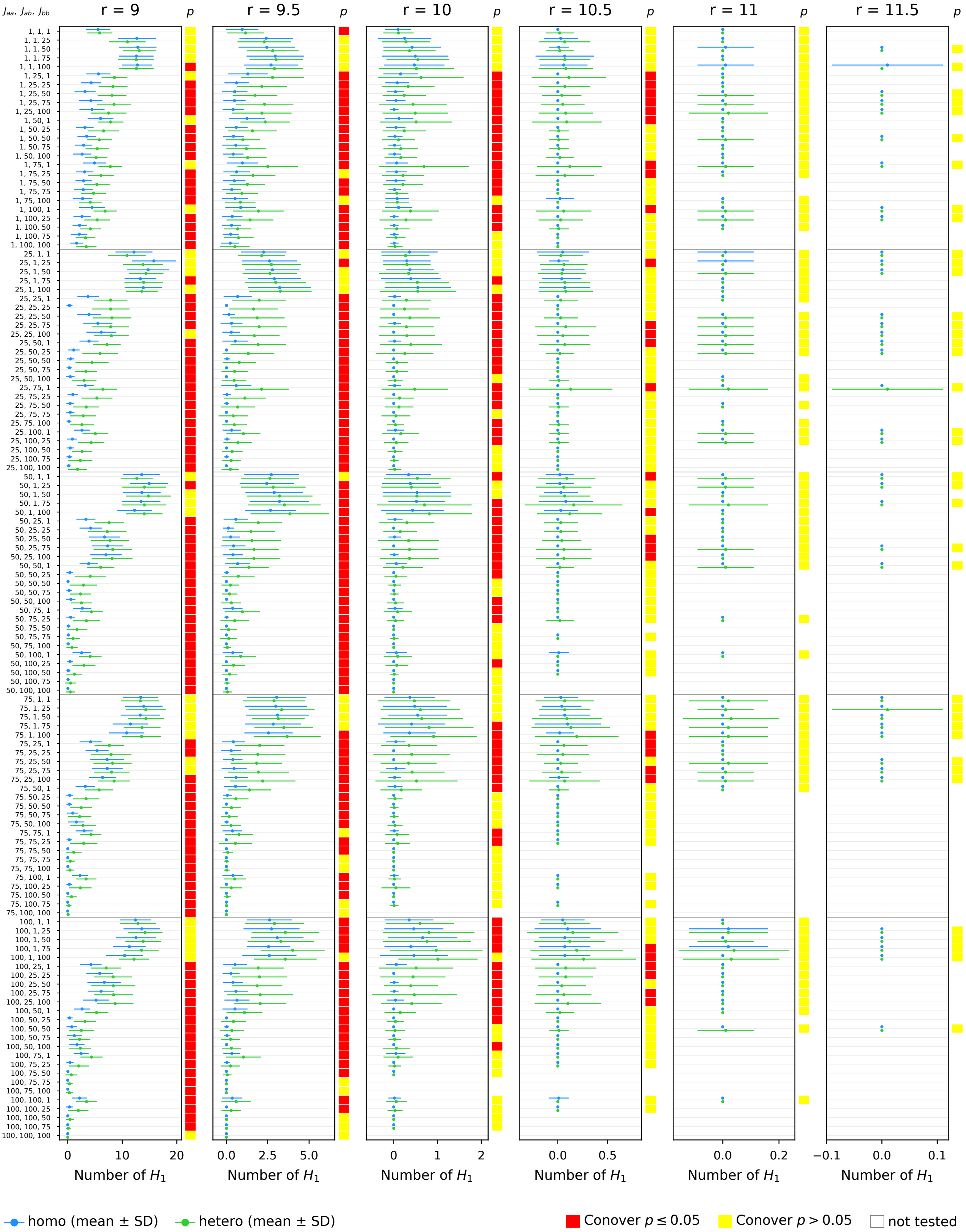

### Number of $H_1$ along radii, Complete aggregate (page 5/5)

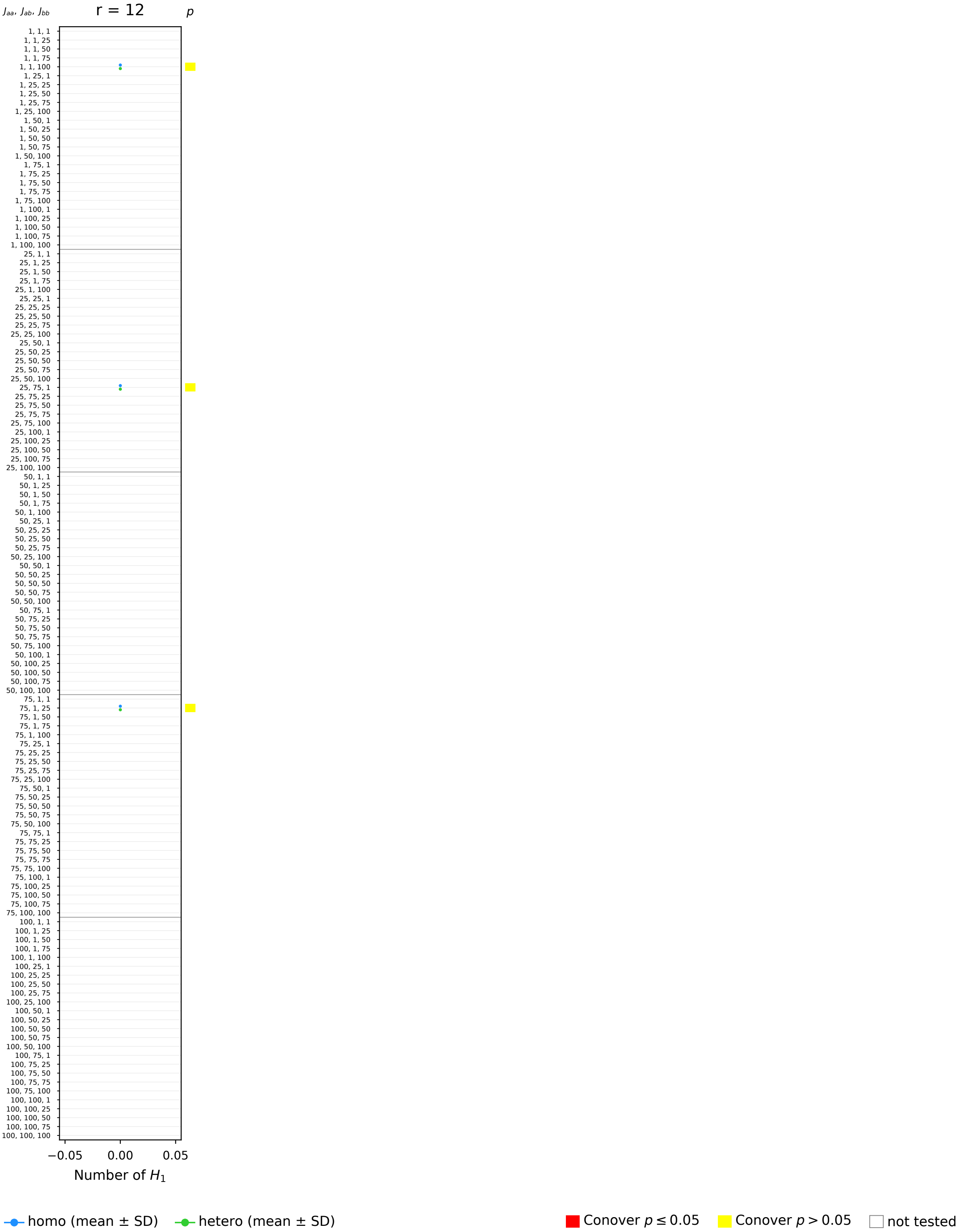

#### *Supplementary Figure S9.2: Dispersion in the number of H1 at all radii at same mean adhesion values for complete aggregates*

Mean ± SD of the number of $H_1$ features in homogeneous (blue) and heterogeneous (green) aggregates at all filtration radii. Each plot corresponds to a single radius. The colored squares to the right of each plot indicate the p-value of the Conover test: red indicates $p \leq 0.05$, meaning that the dispersion in the number of $H_1$ features is larger on heterogeneous than on homogeneous aggregates; yellow indicates $p > 0.05$. Results in all plots are shown for the complete aggregate. Each row represents one of the 125 contact energy combinations, labelled by its contact energies $(J_{aa}, J_{ab}, J_{bb})$.

### Number of $H_0$ along radii, cell type A (page 1/12)

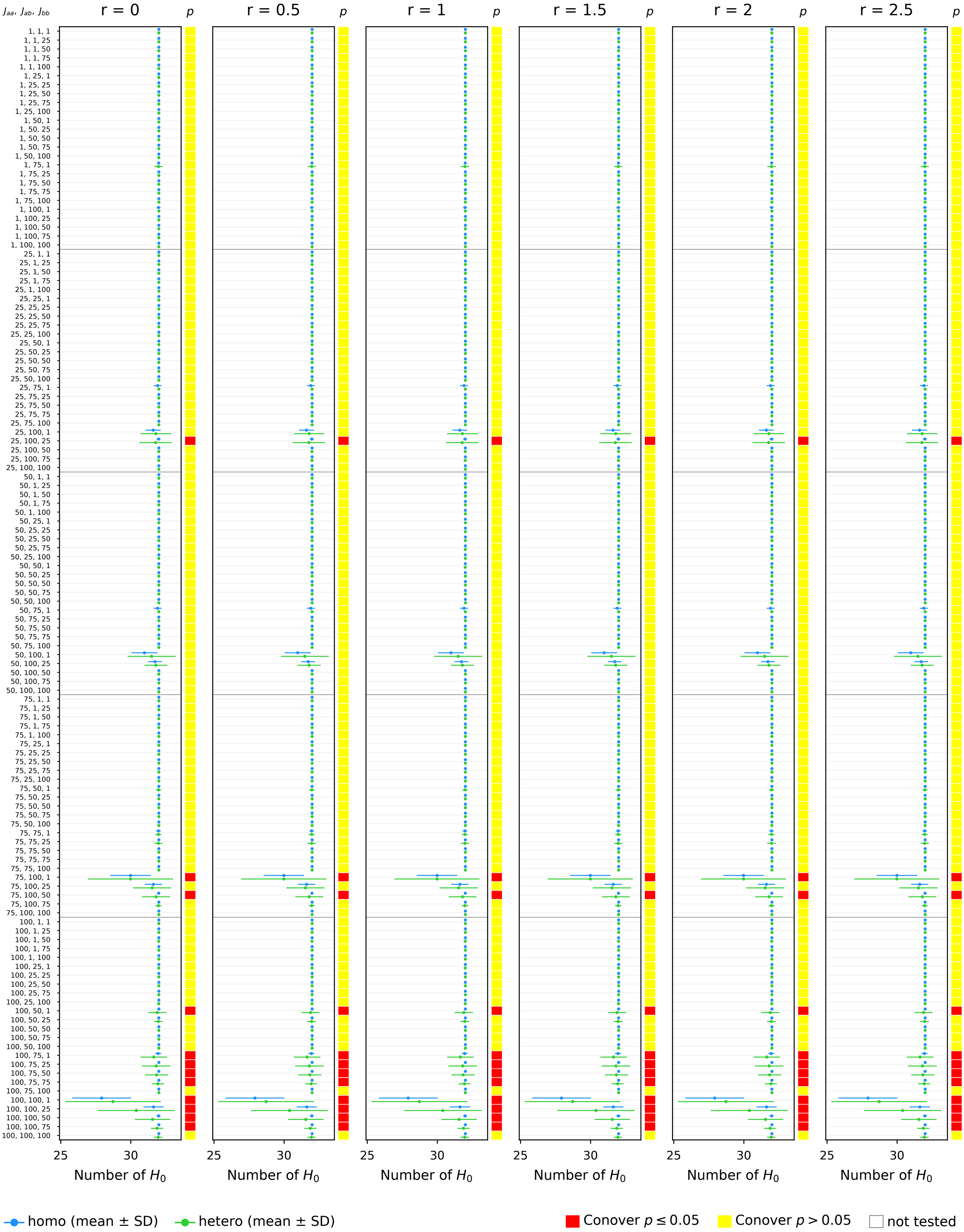

### Number of $H_0$ along radii, cell type A (page 2/12)

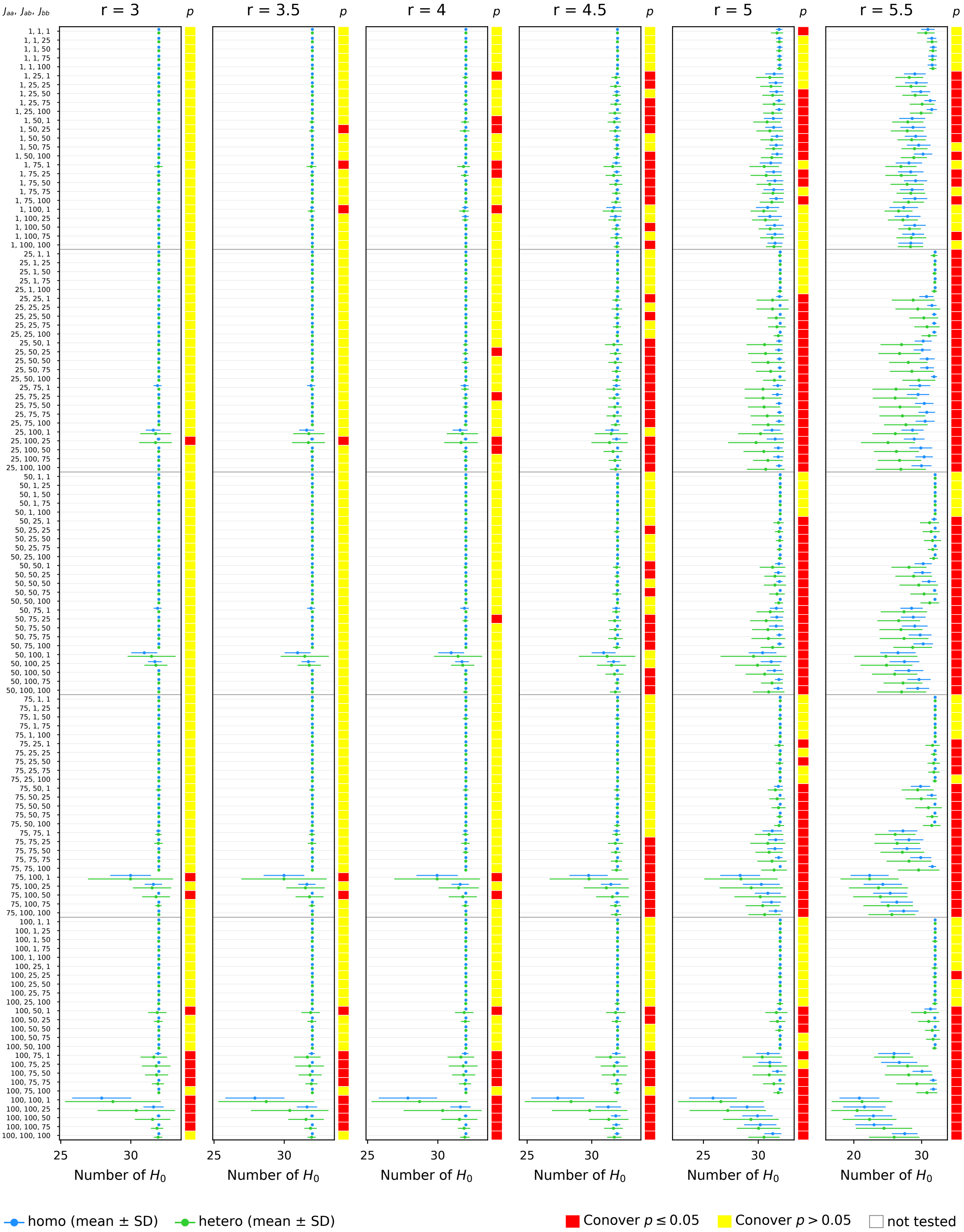

Number of $H_0$ along radii, cell type A (page 3/12)

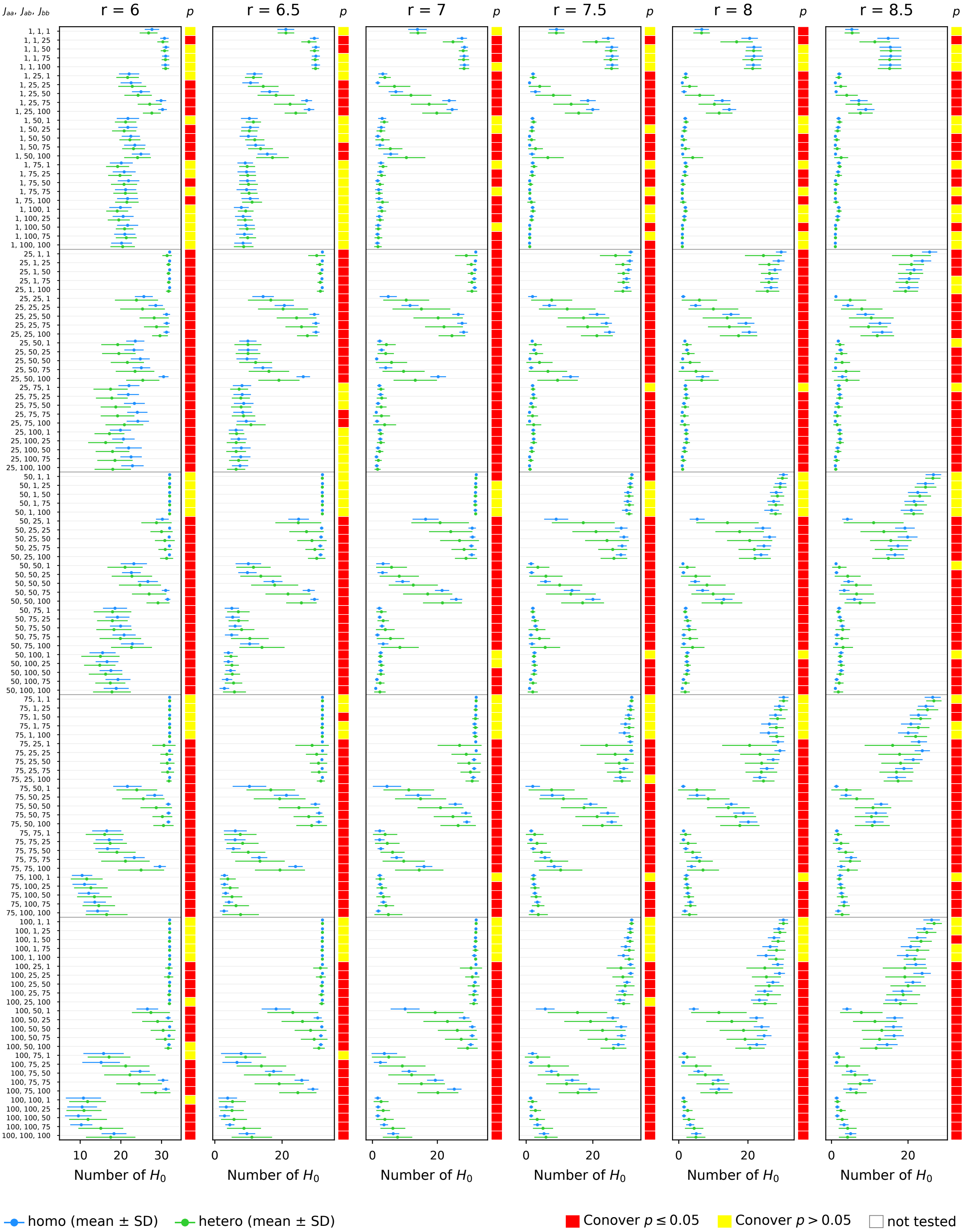

### Number of $H_0$ along radii, cell type A (page 4/12)

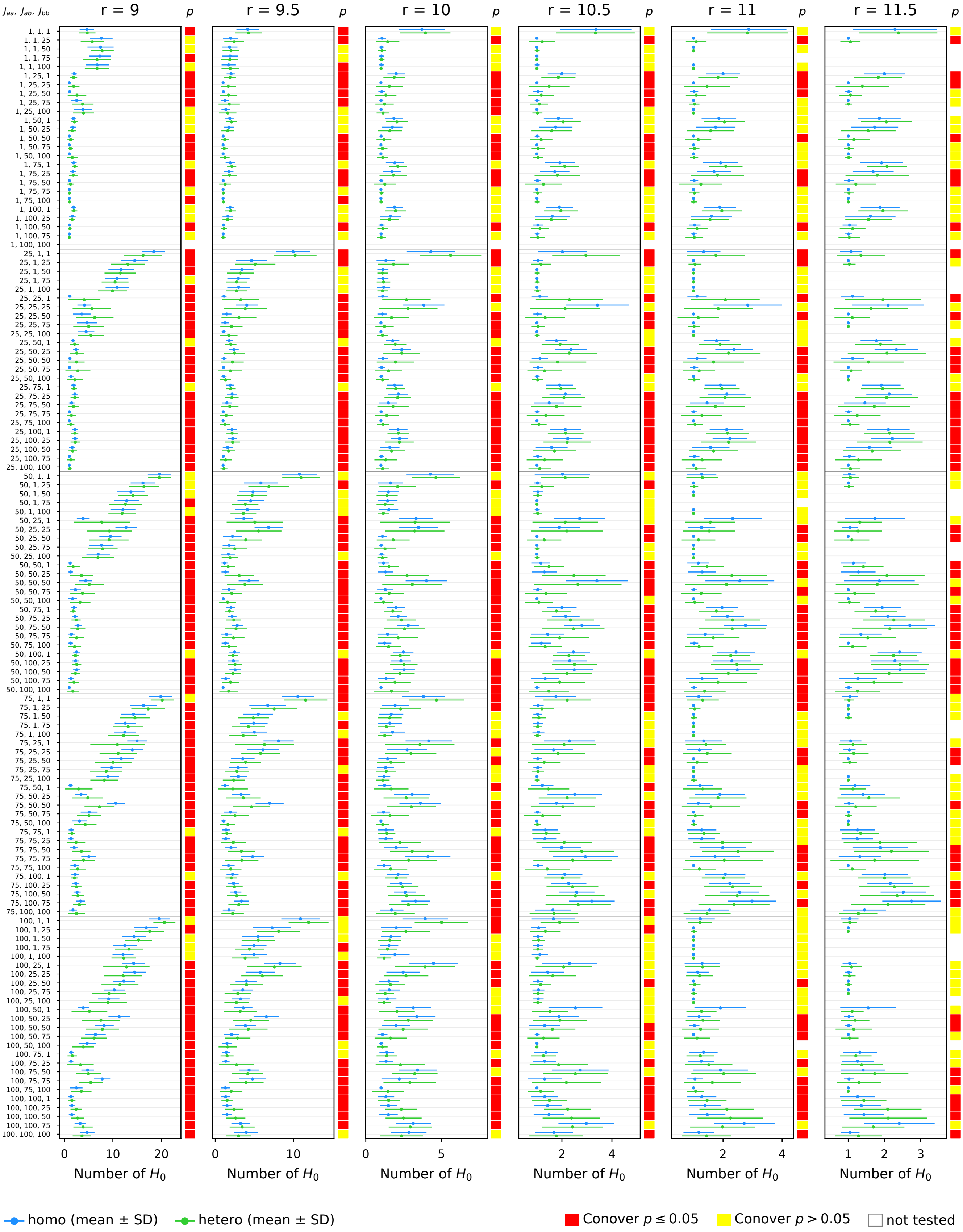

### Number of $H_0$ along radii, cell type A (page 5/12)

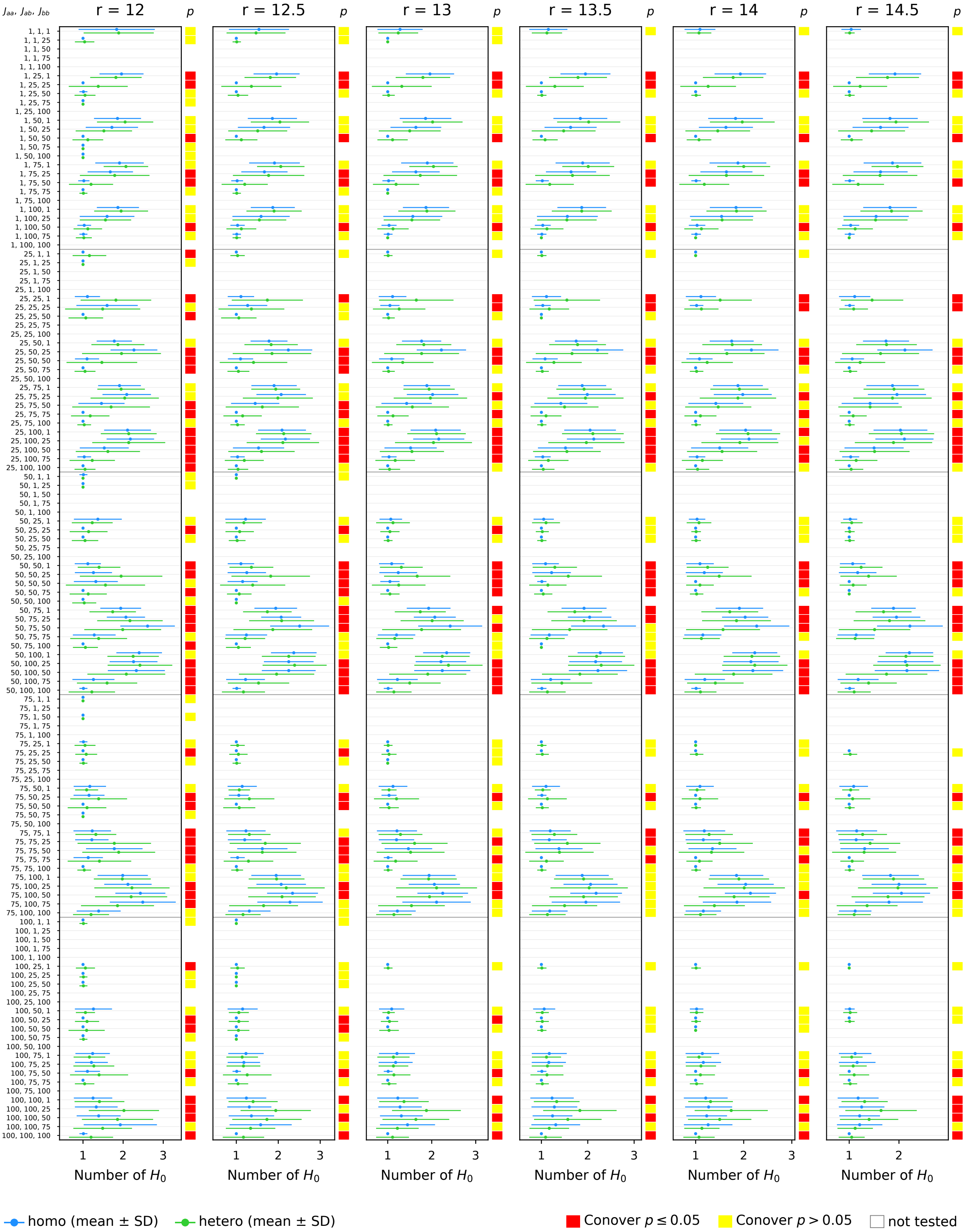

Number of $H_0$ along radii, cell type A (page 6/12)

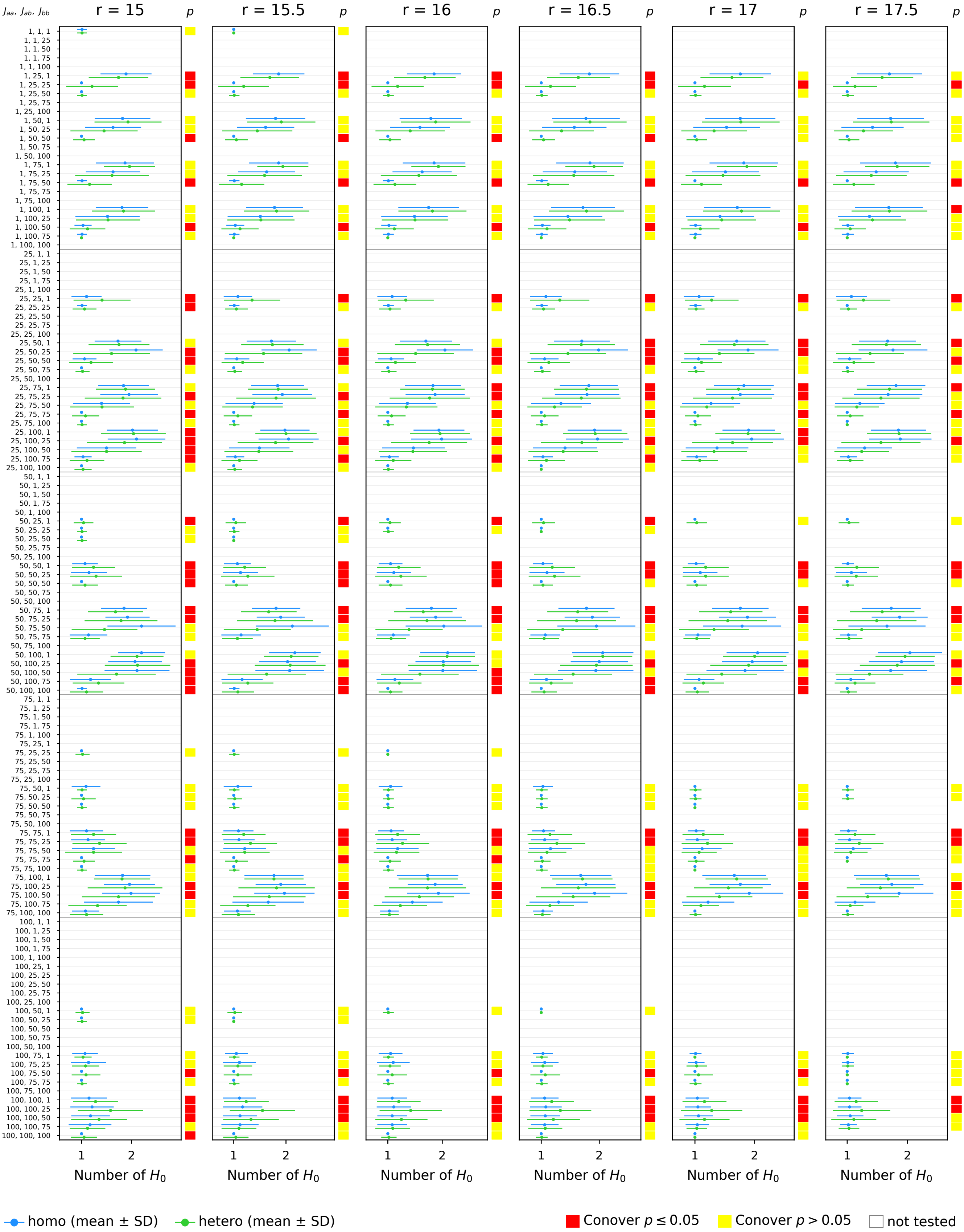

### Number of $H_0$ along radii, cell type A (page 7/12)

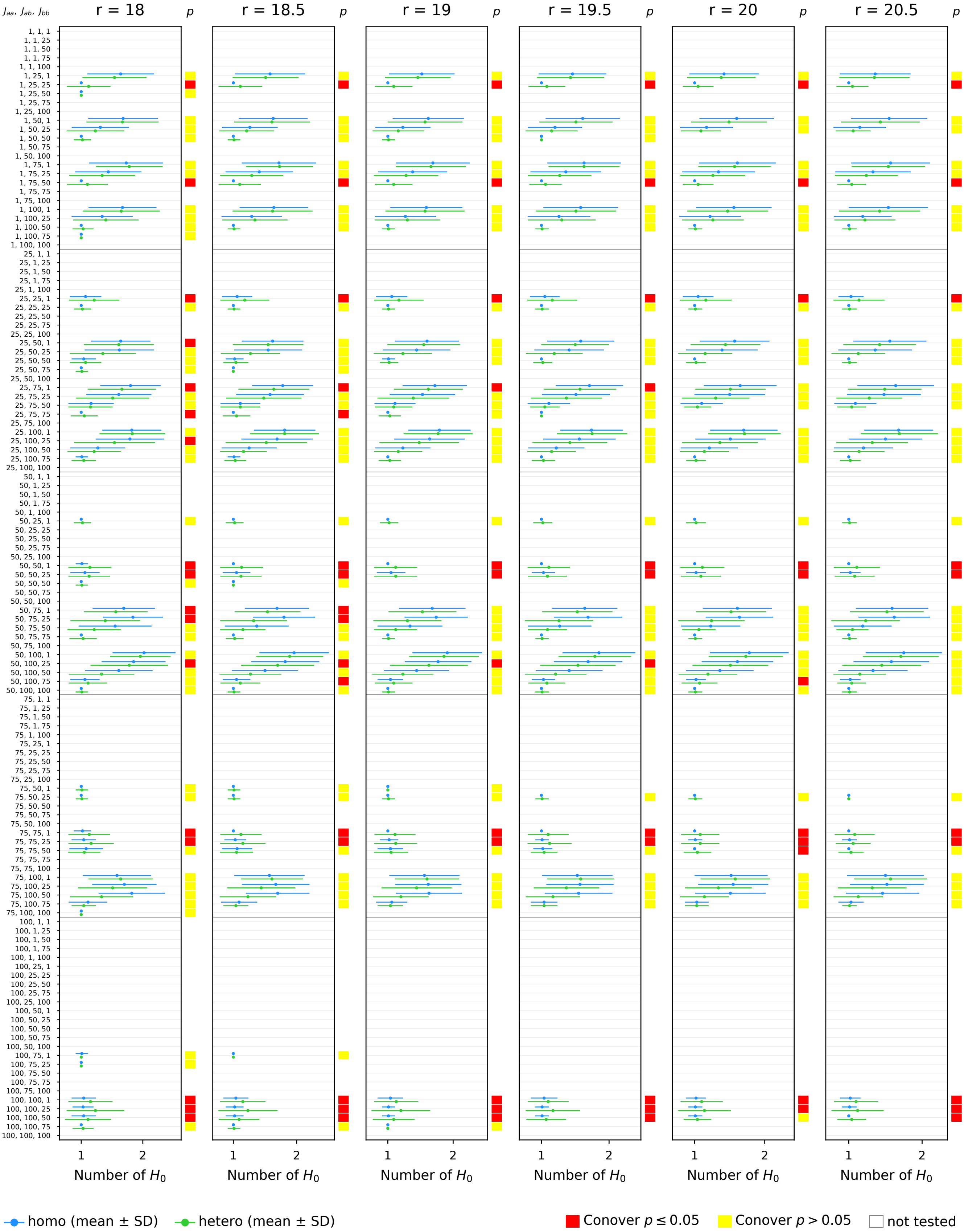

### Number of $H_0$ along radii, cell type A (page 8/12)

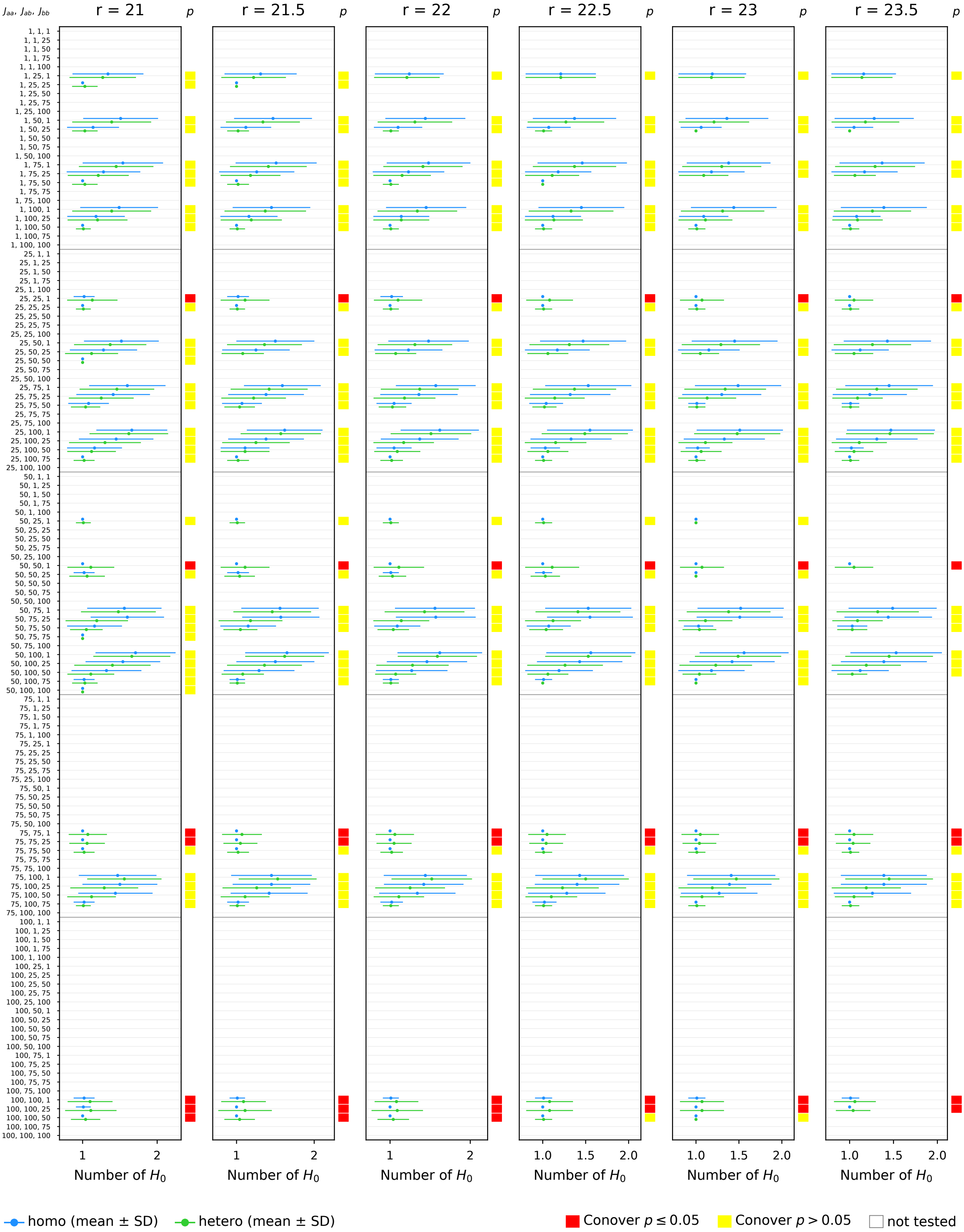

### Number of $H_0$ along radii, cell type A (page 9/12)

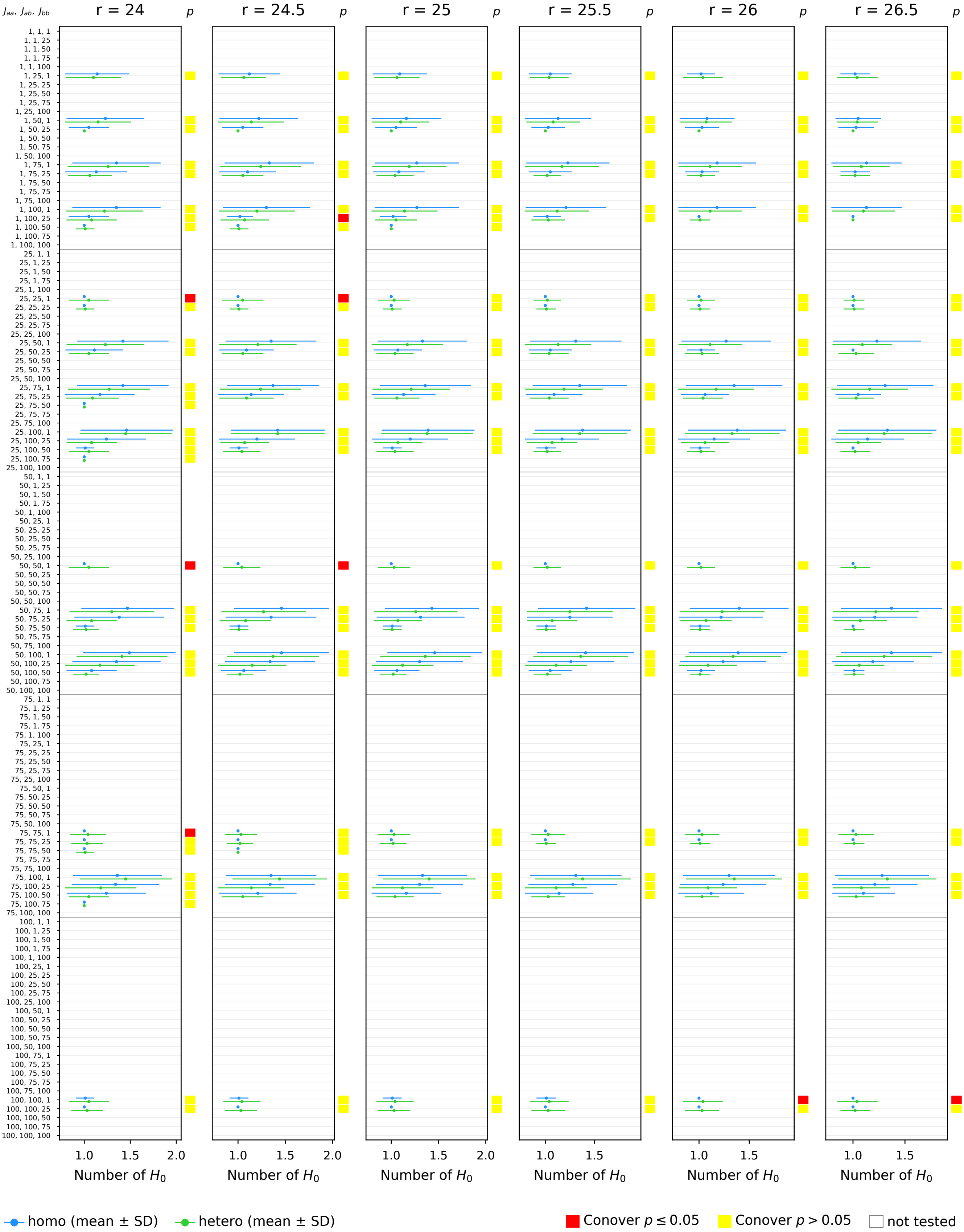

### Number of $H_0$ along radii, cell type A (page 10/12)

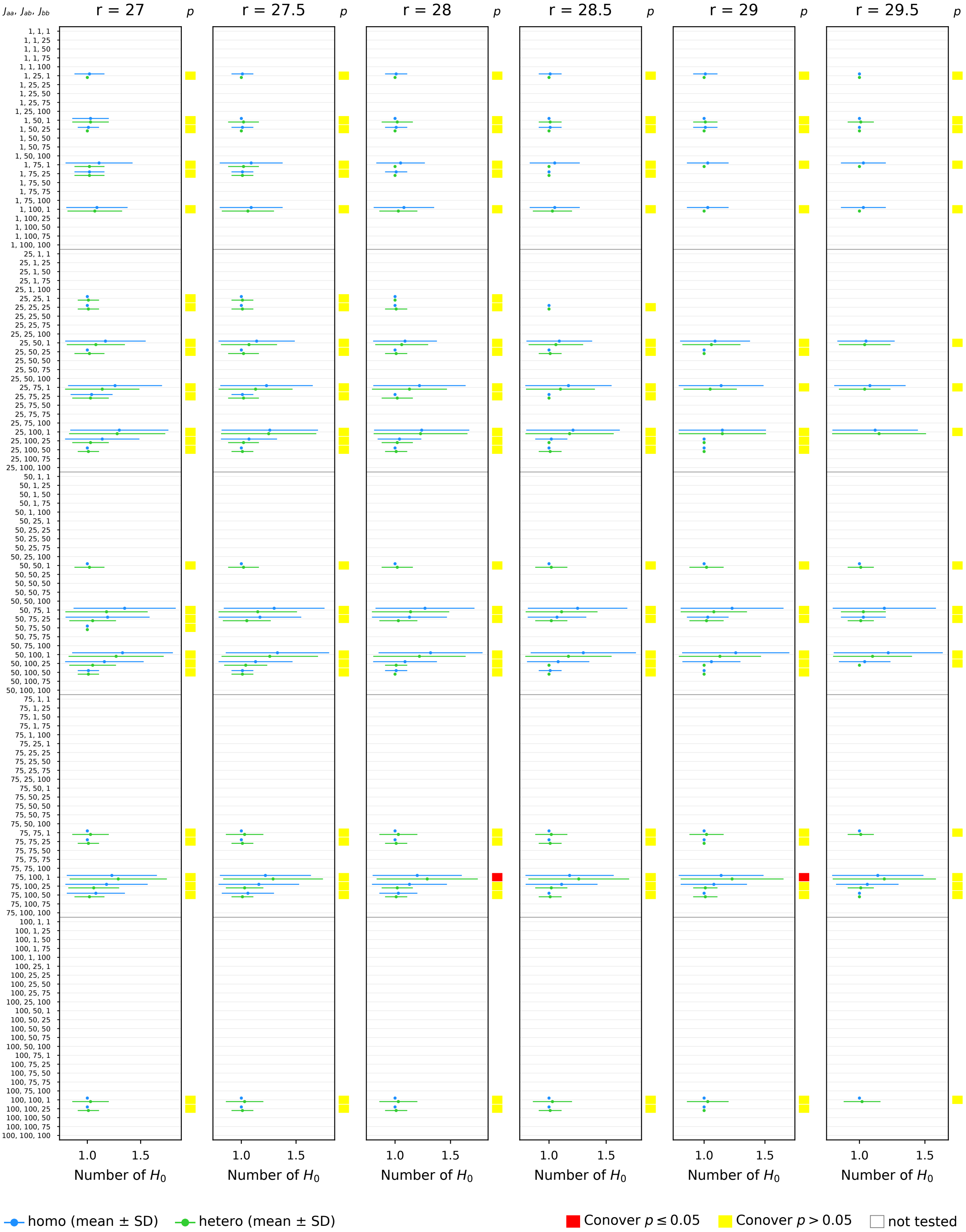

### Number of $H_0$ along radii, cell type A (page 11/12)

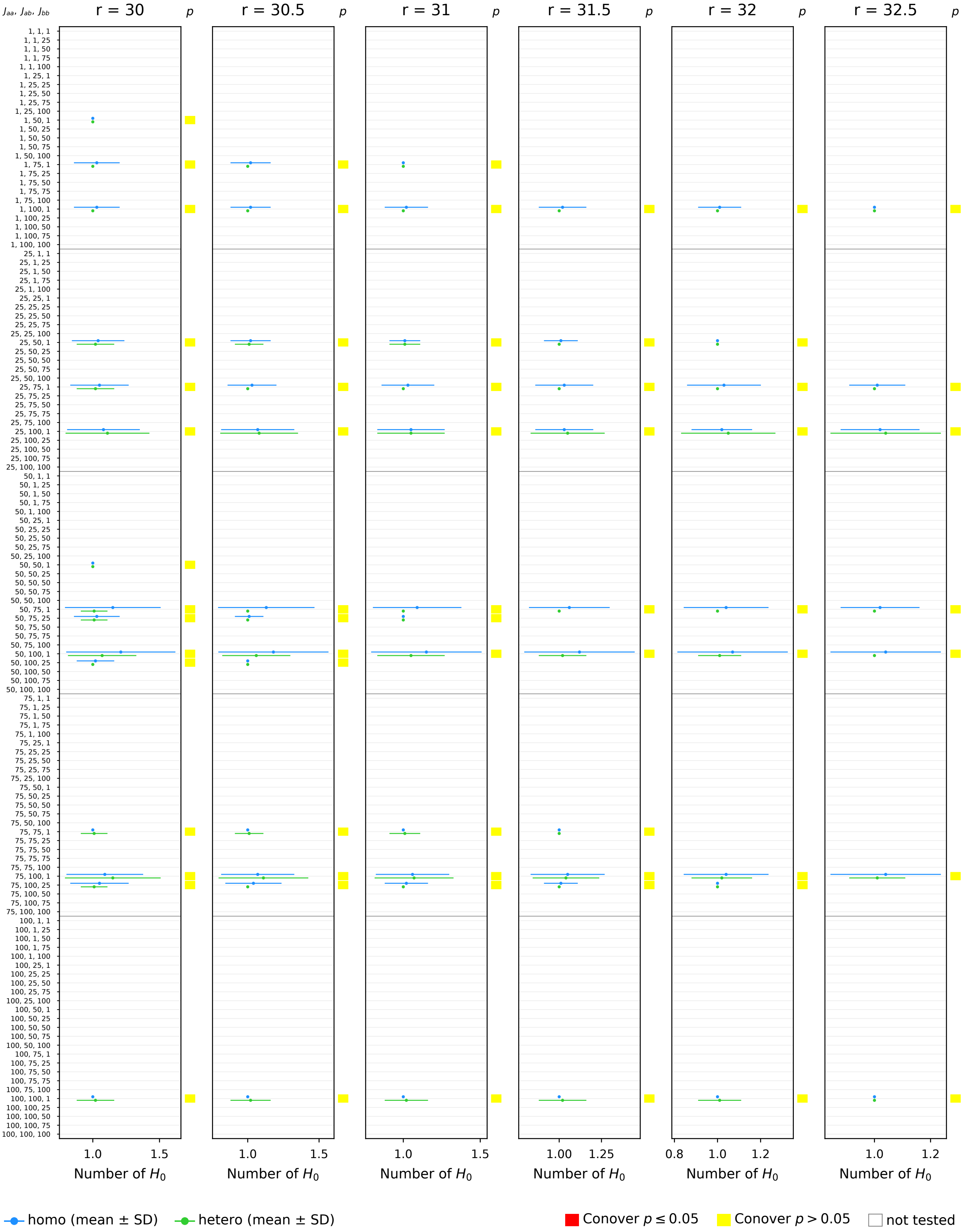

Number of $H_0$ along radii, cell type A (page 12/12)

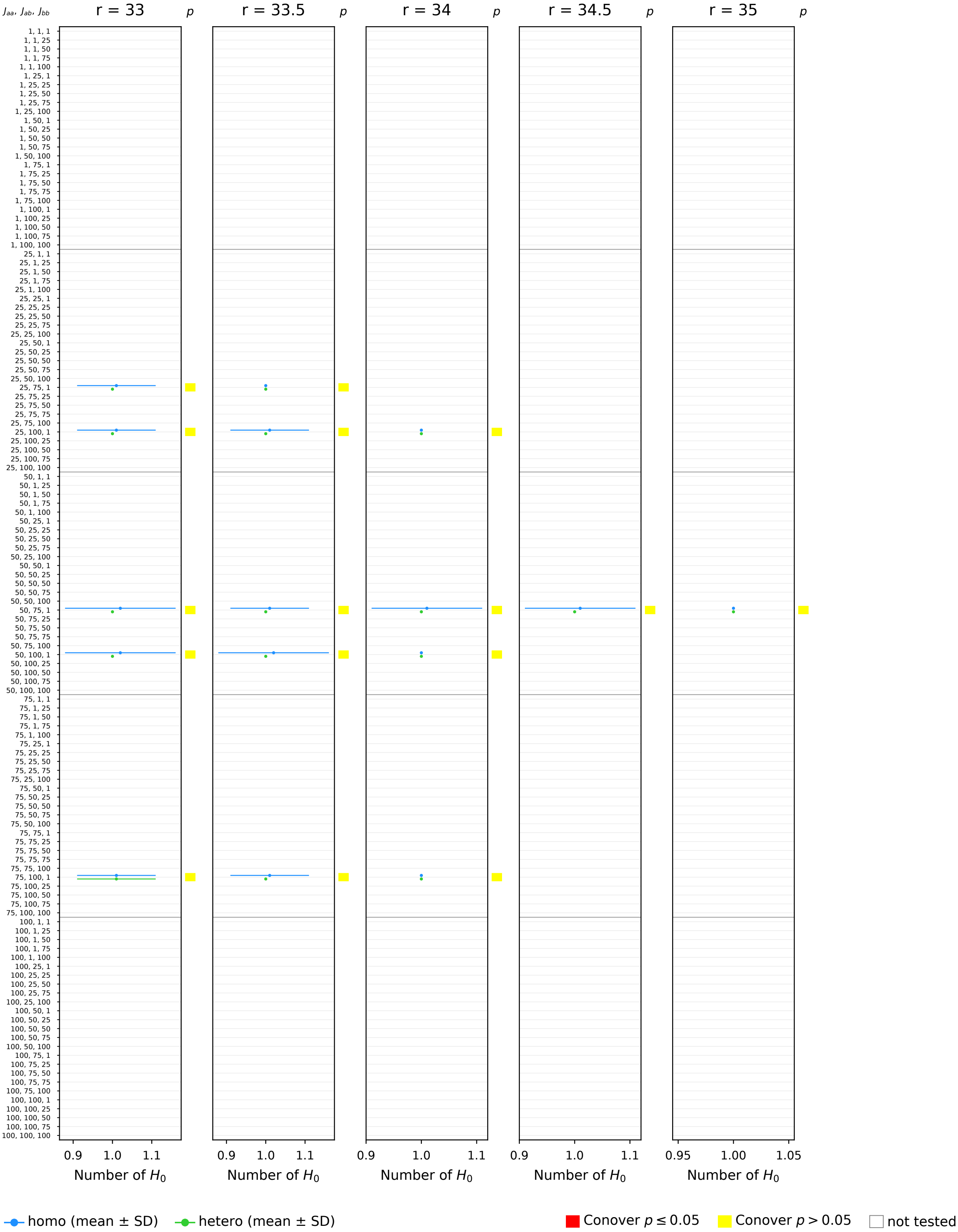

#### *Supplementary Figure S9.3: Dispersion in the number of H0 at all radii at same mean adhesion values for the A-cell aggregates*

Mean ± SD of the number of $H_0$ features in homogeneous (blue) and heterogeneous (green) aggregates at all filtration radii. Each plot corresponds to a single radius. The colored squares to the right of each plot indicate the p-value of the Conover test: red indicates $p \leq 0.05$, meaning that the dispersion in the number of $H_0$ features is larger on heterogeneous than on homogeneous aggregates; yellow indicates $p > 0.05$. Results in all plots are shown for the A-cell aggregate. Each row represents one of the 125 contact energy combinations, labelled by its contact energies $(J_{aa}, J_{ab}, J_{bb})$.

### Number of $H_1$ along radii, cell type A (page 1/15)

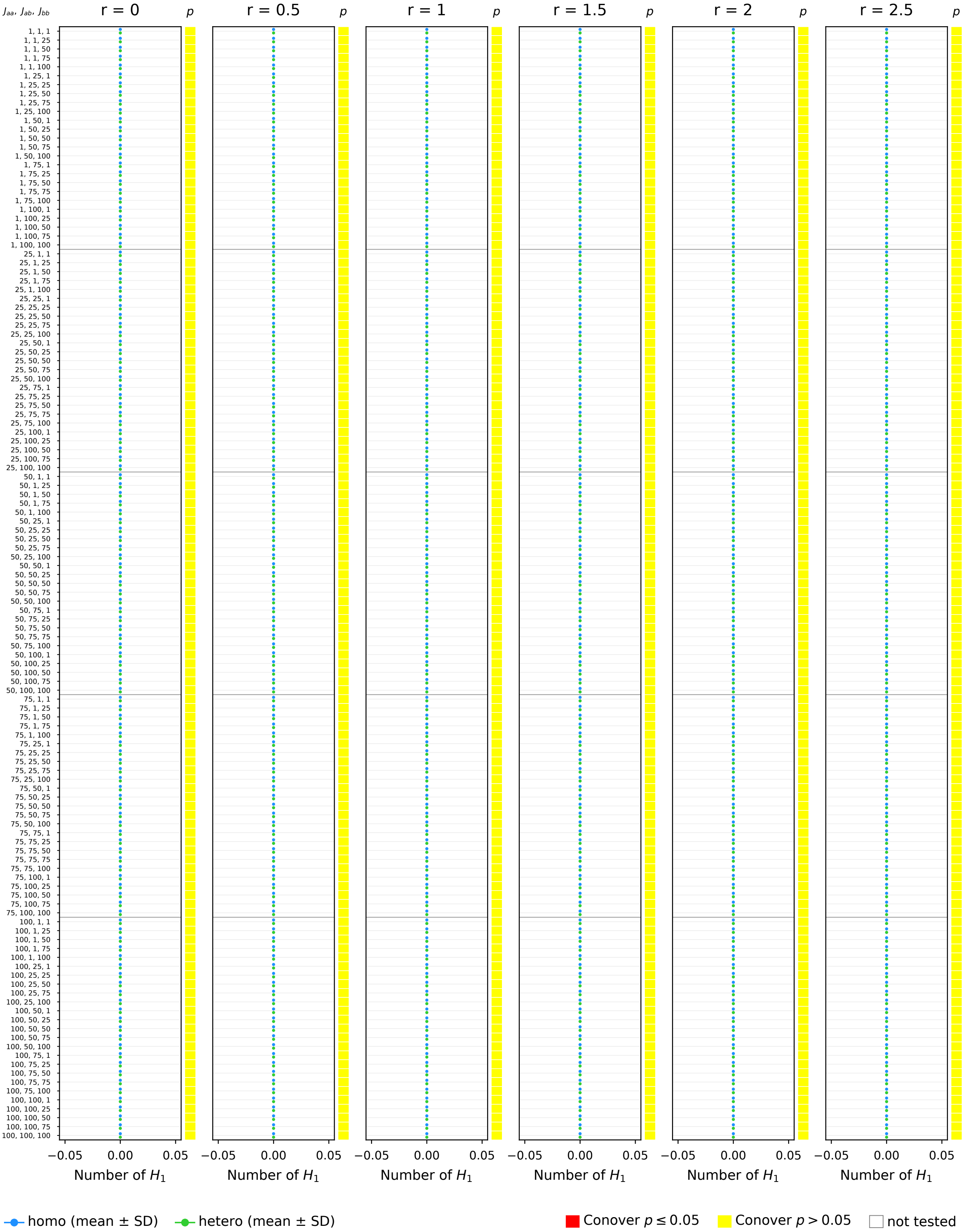

### Number of $H_1$ along radii, cell type A (page 2/15)

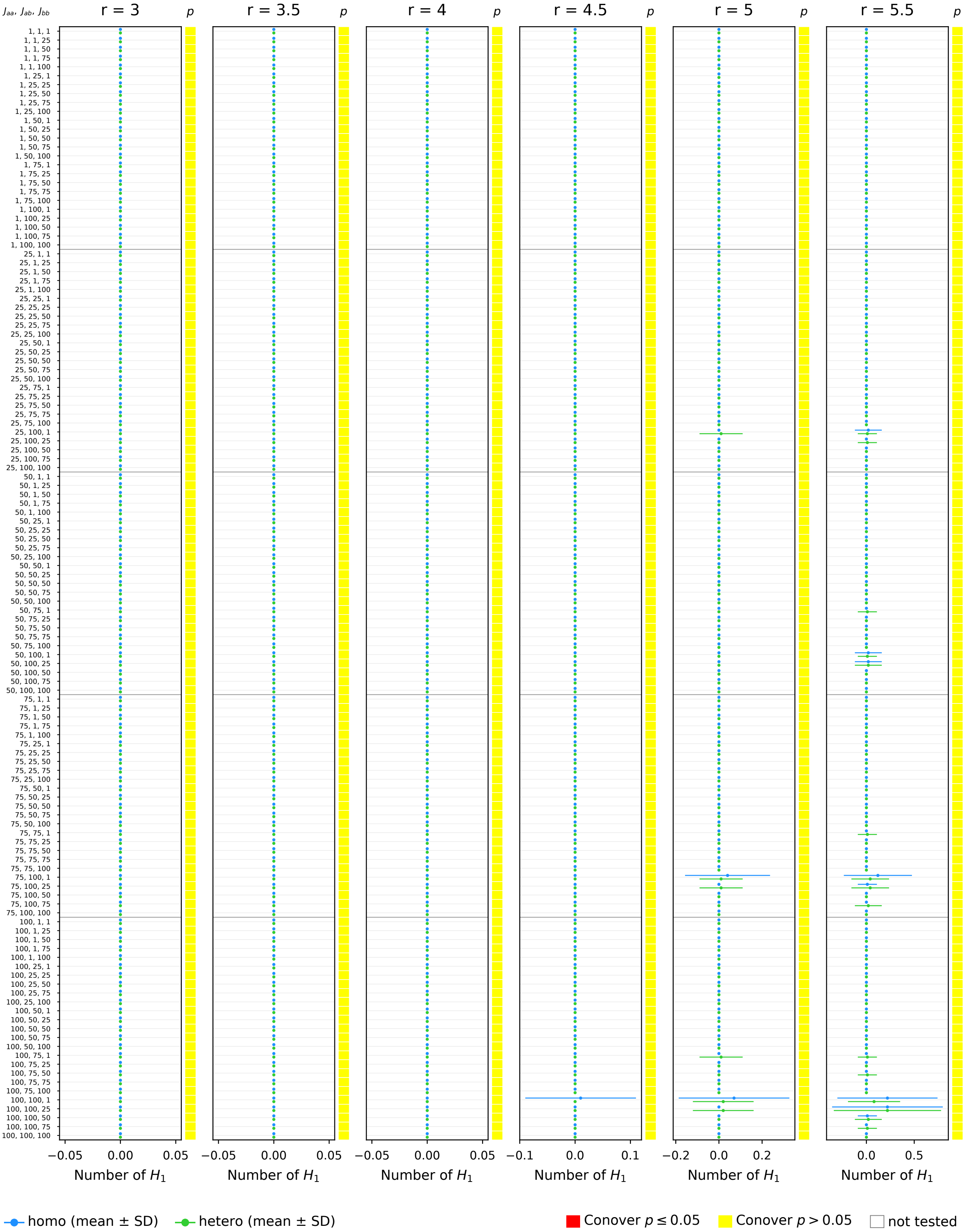

### Number of $H_1$ along radii, cell type A (page 3/15)

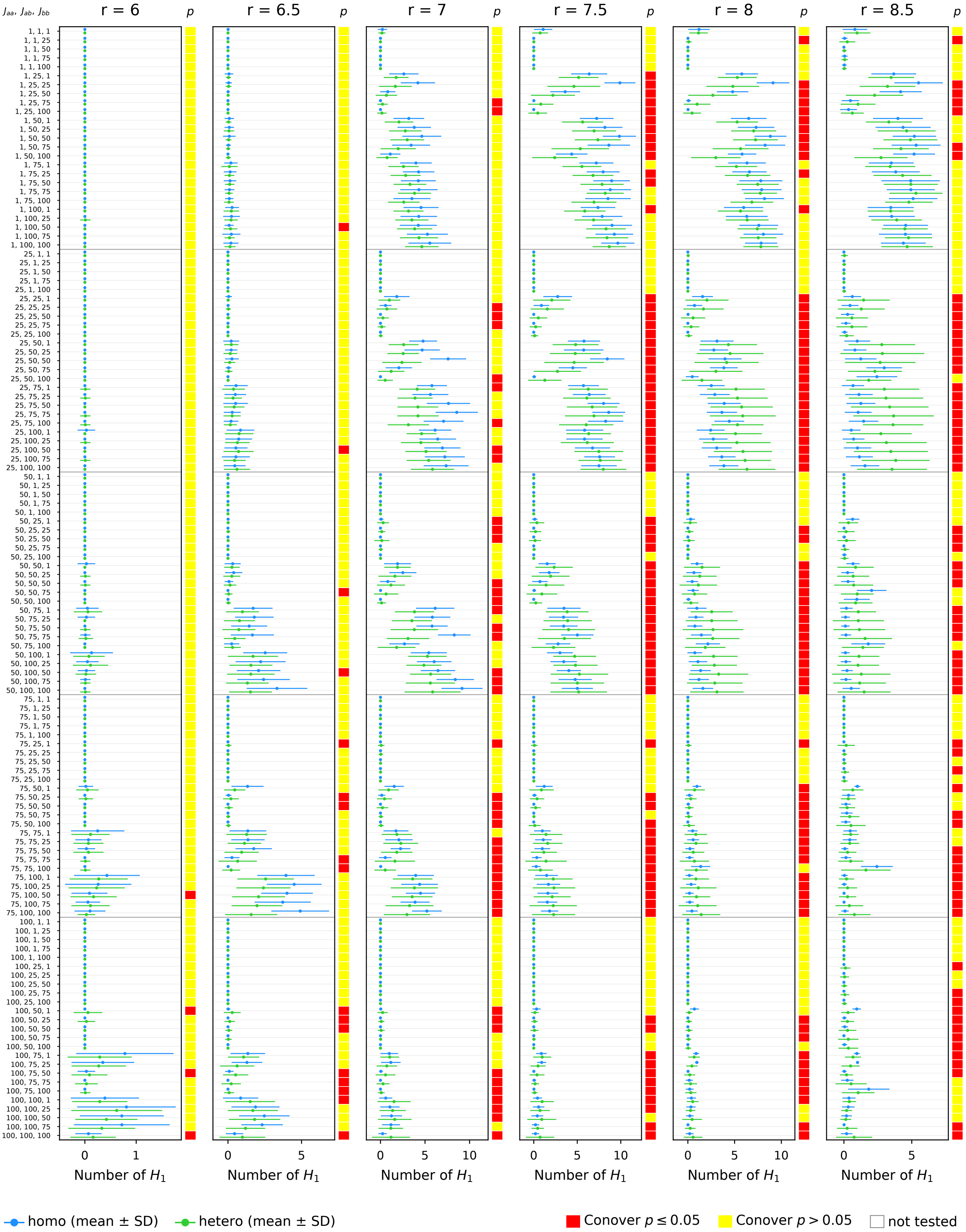

Number of $H_1$ along radii, cell type A (page 4/15)

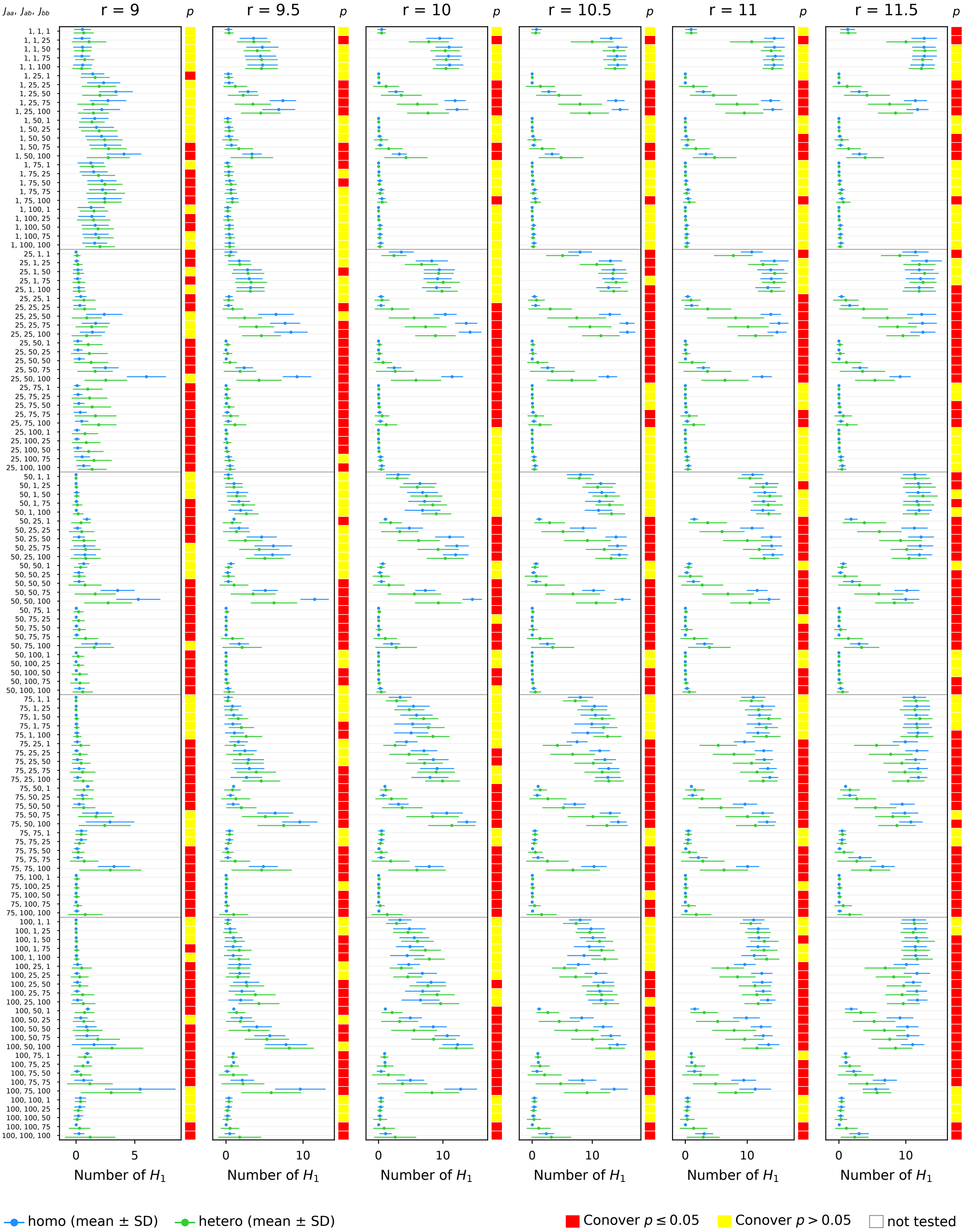

### Number of $H_1$ along radii, cell type A (page 5/15)

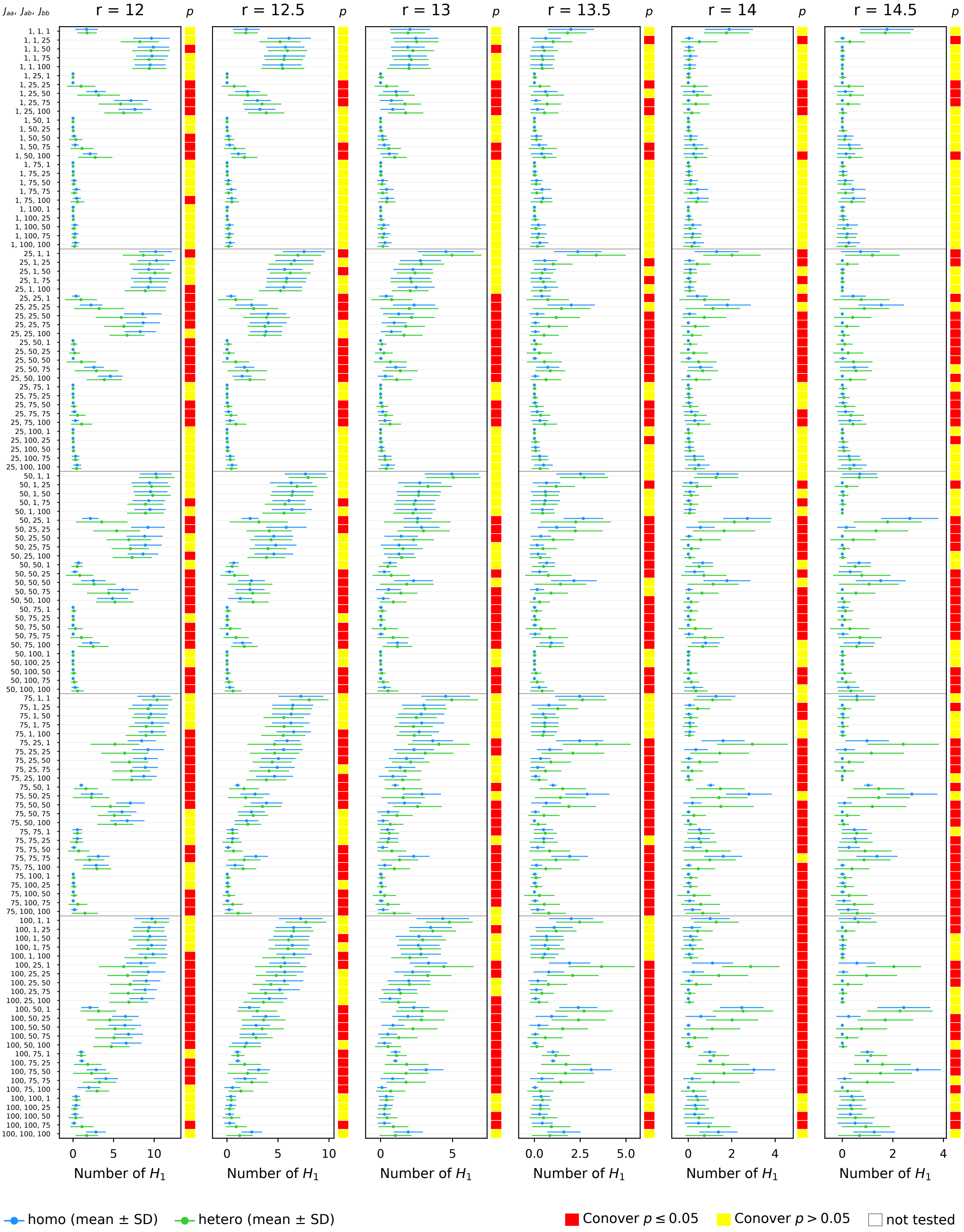

### Number of $H_1$ along radii, cell type A (page 6/15)

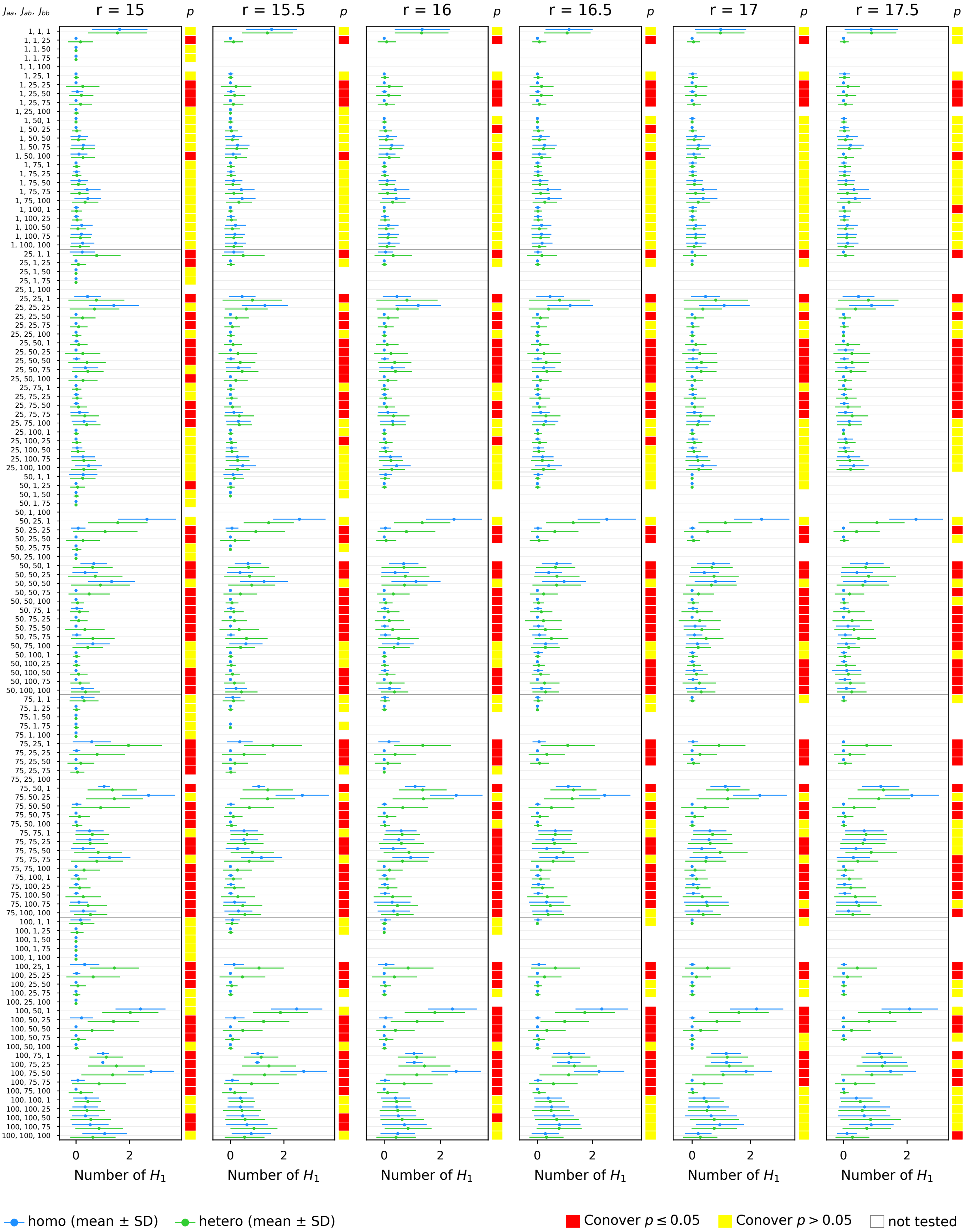

### Number of $H_1$ along radii, cell type A (page 7/15)

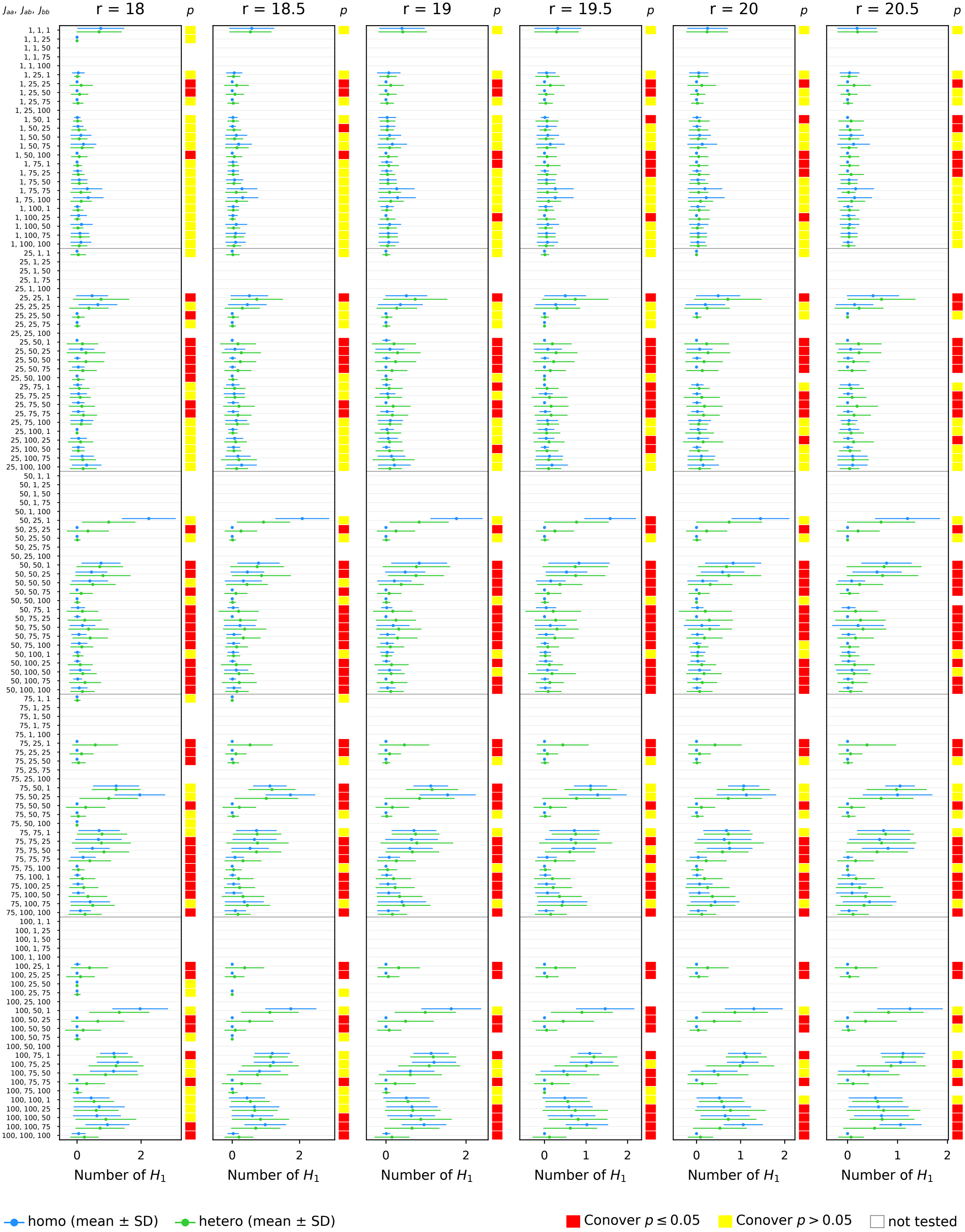

Number of $H_1$ along radii, cell type A (page 8/15)

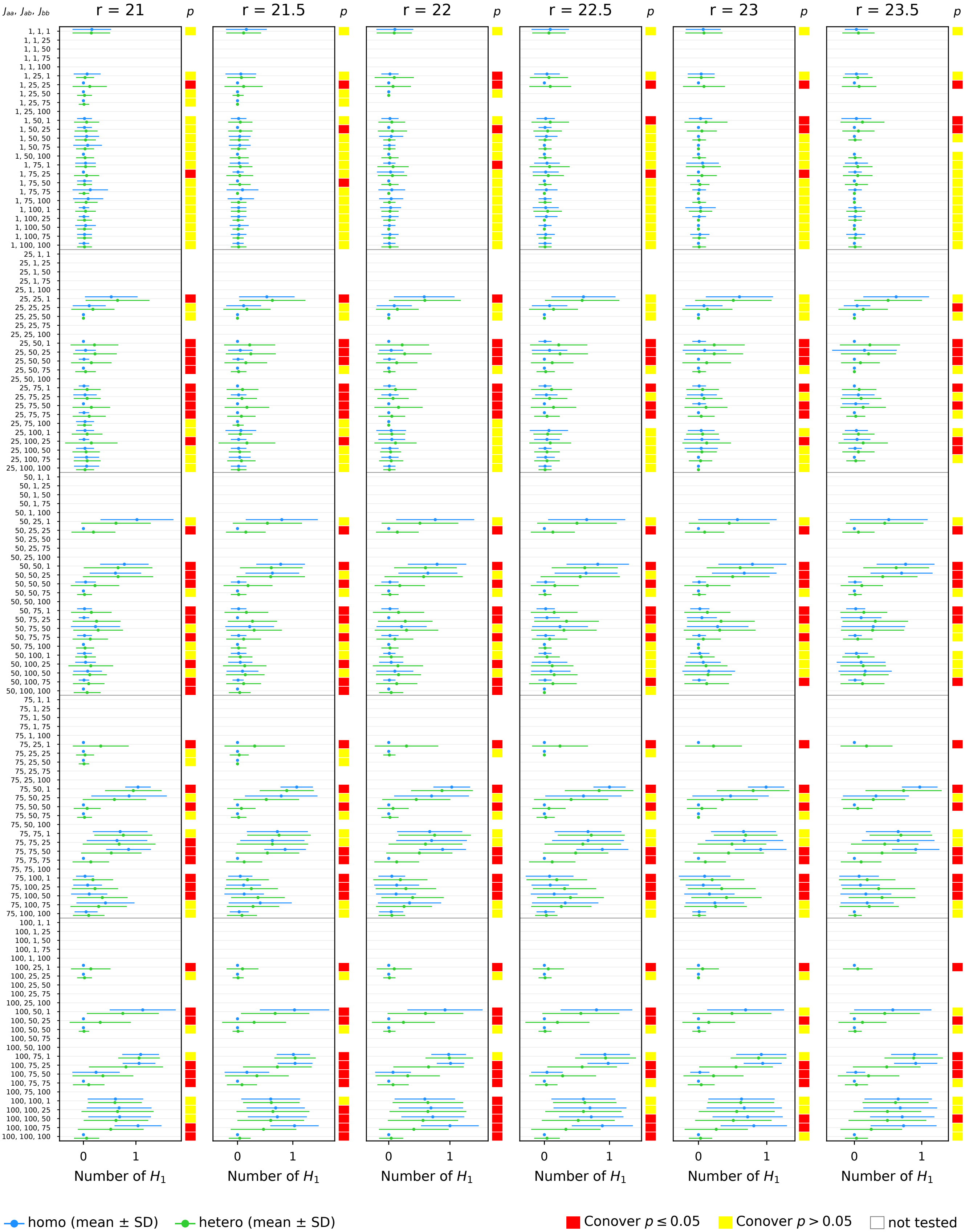

### Number of $H_1$ along radii, cell type A (page 9/15)

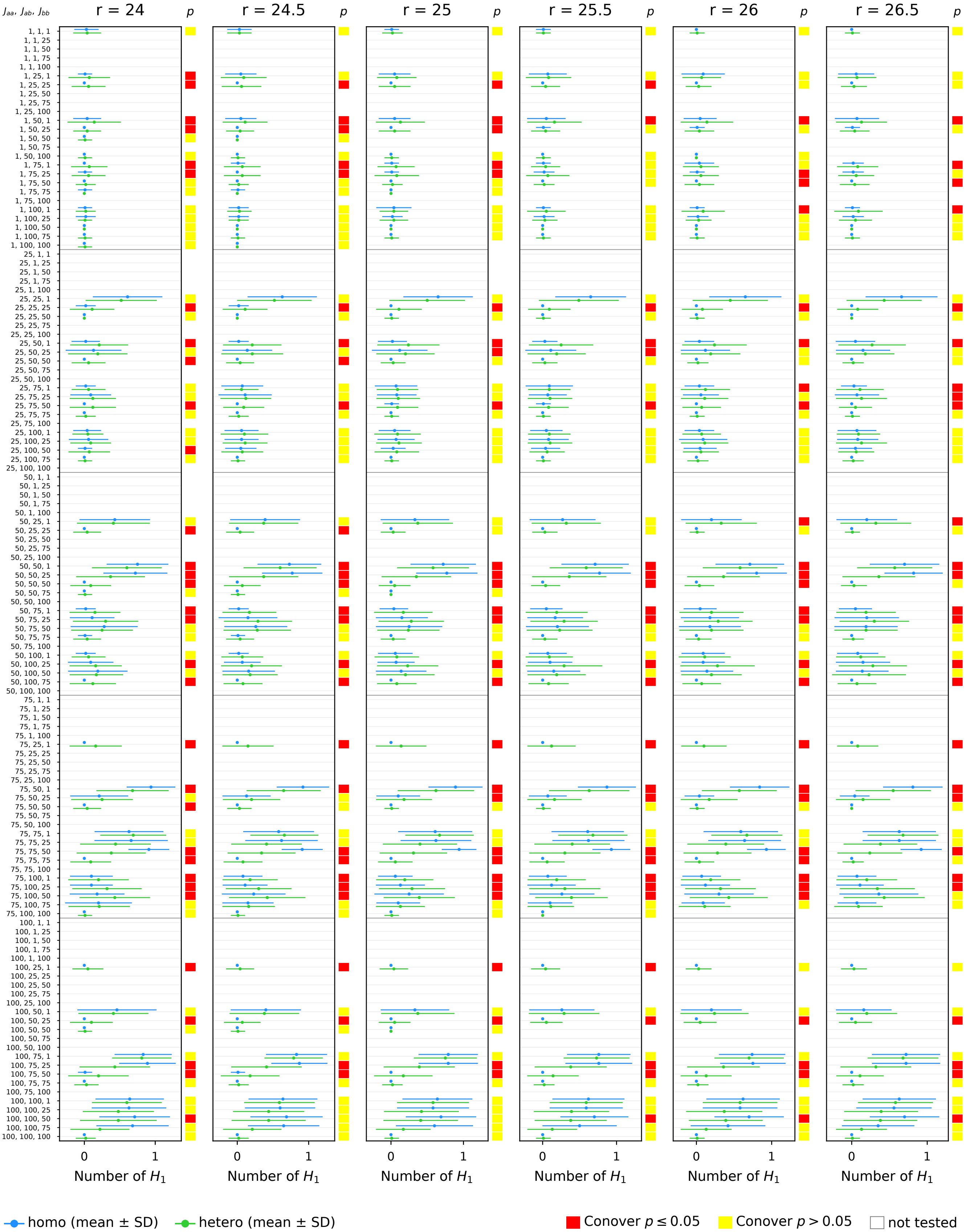

### Number of $H_1$ along radii, cell type A (page 10/15)

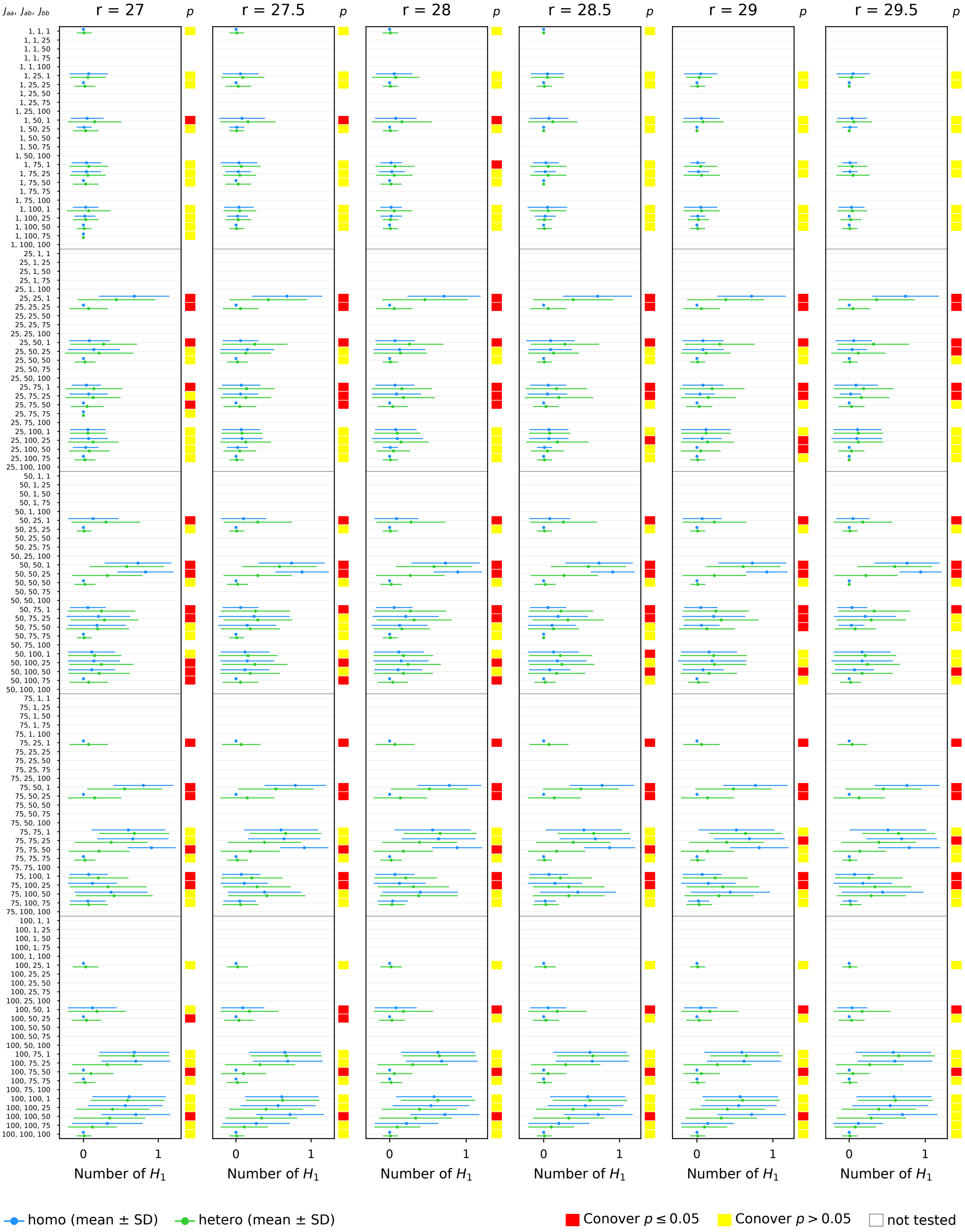

### Number of $H_1$ along radii, cell type A (page 11/15)

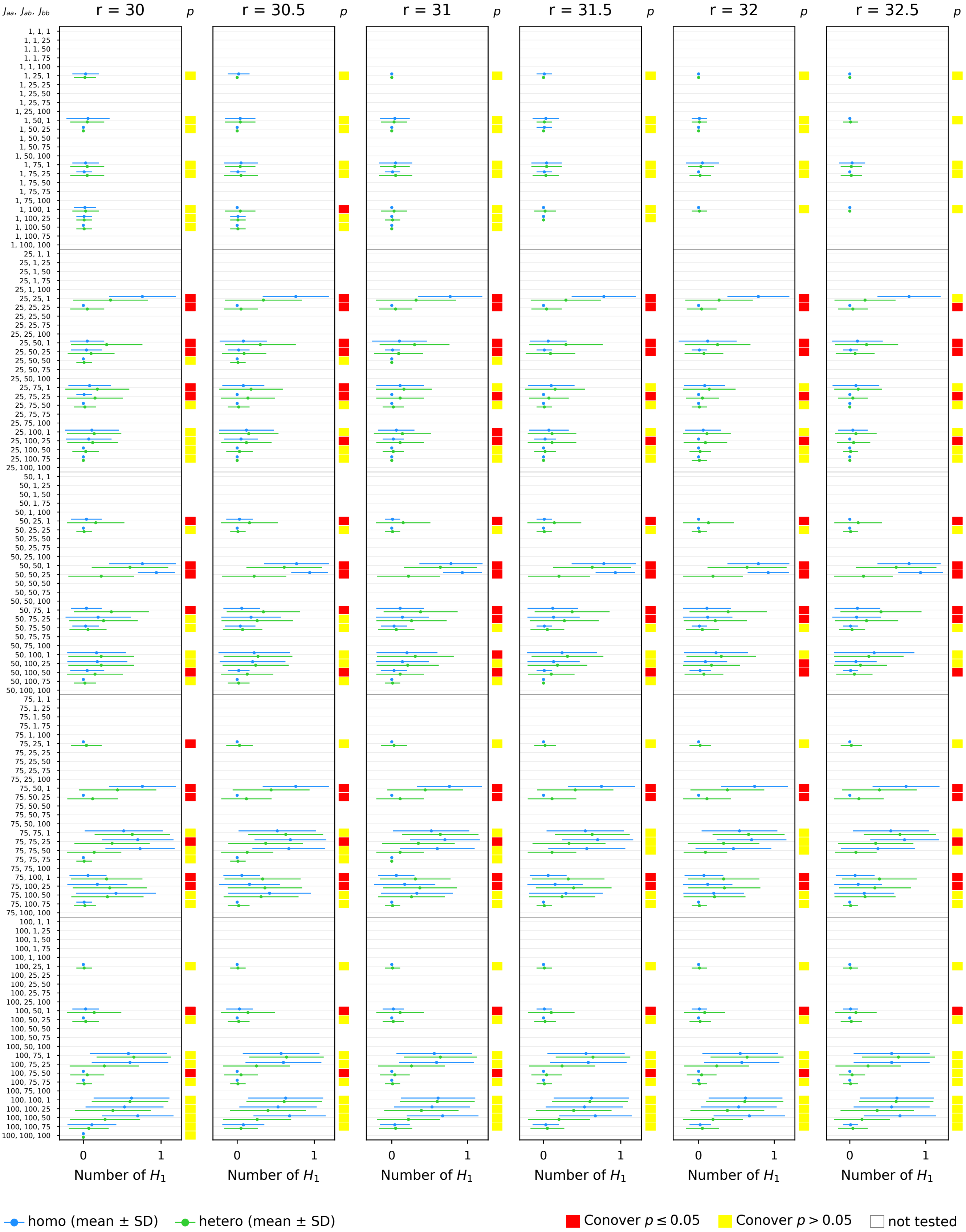

### Number of $H_1$ along radii, cell type A (page 12/15)

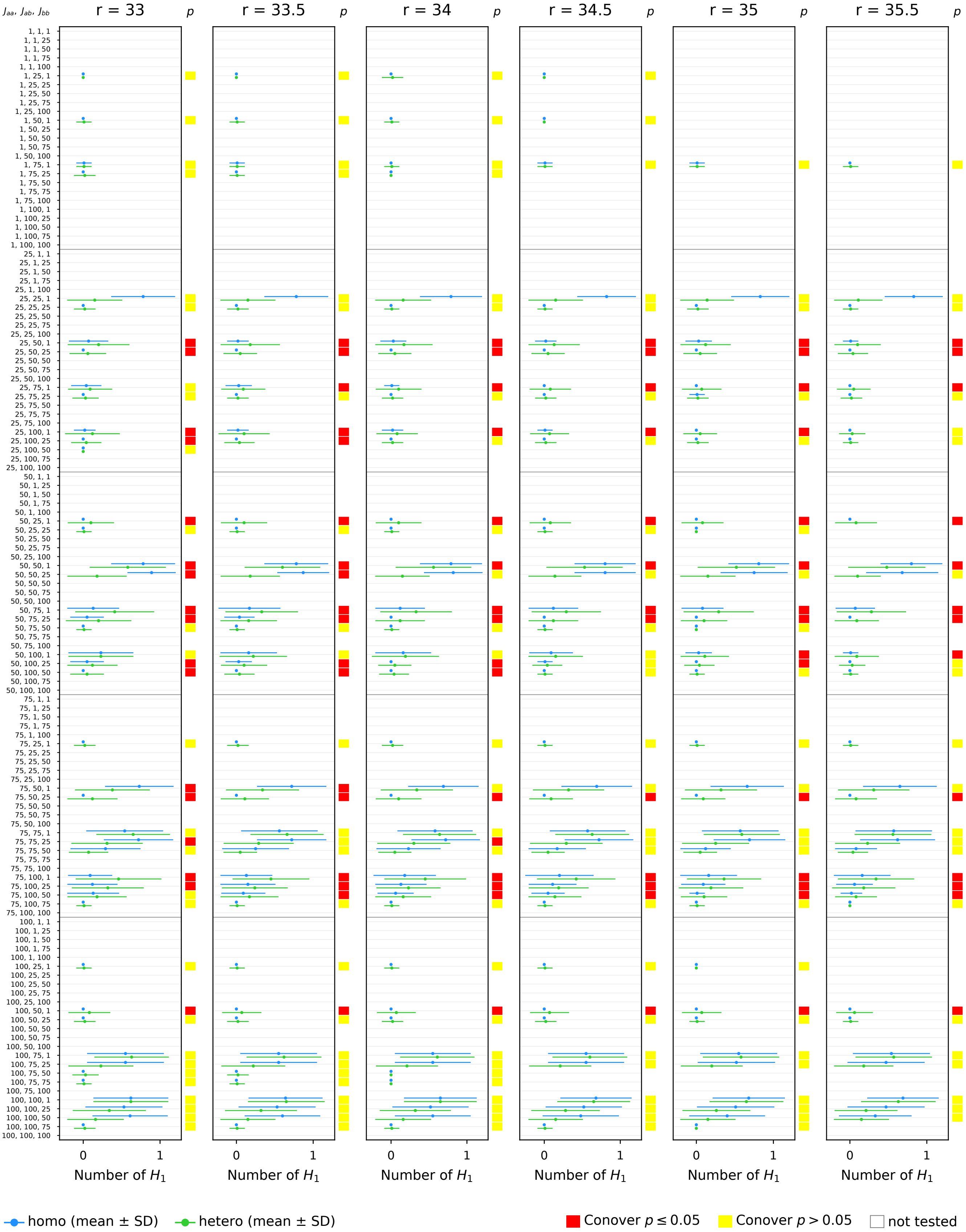

Number of $H_1$ along radii, cell type A (page 13/15)

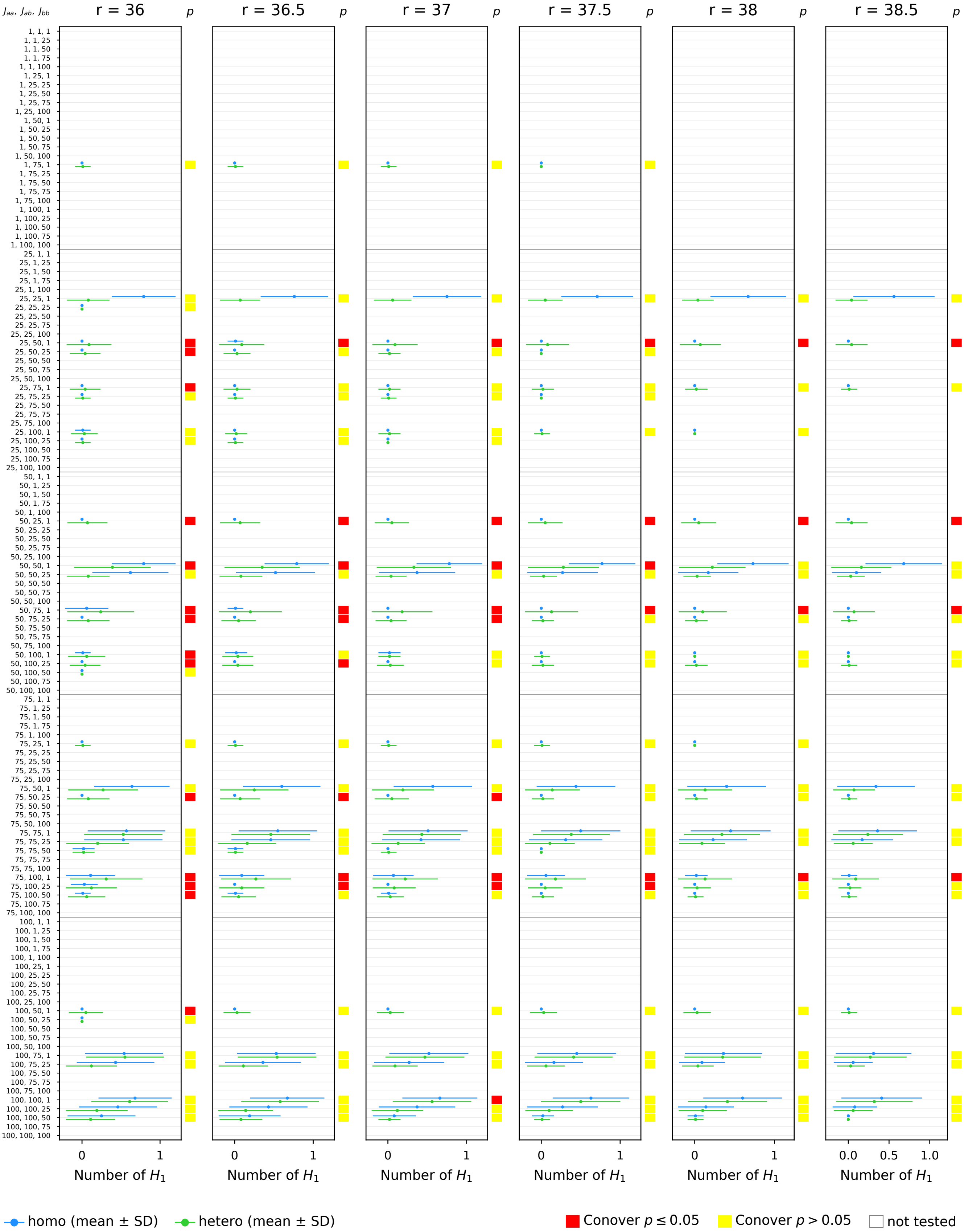

### Number of $H_1$ along radii, cell type A (page 14/15)

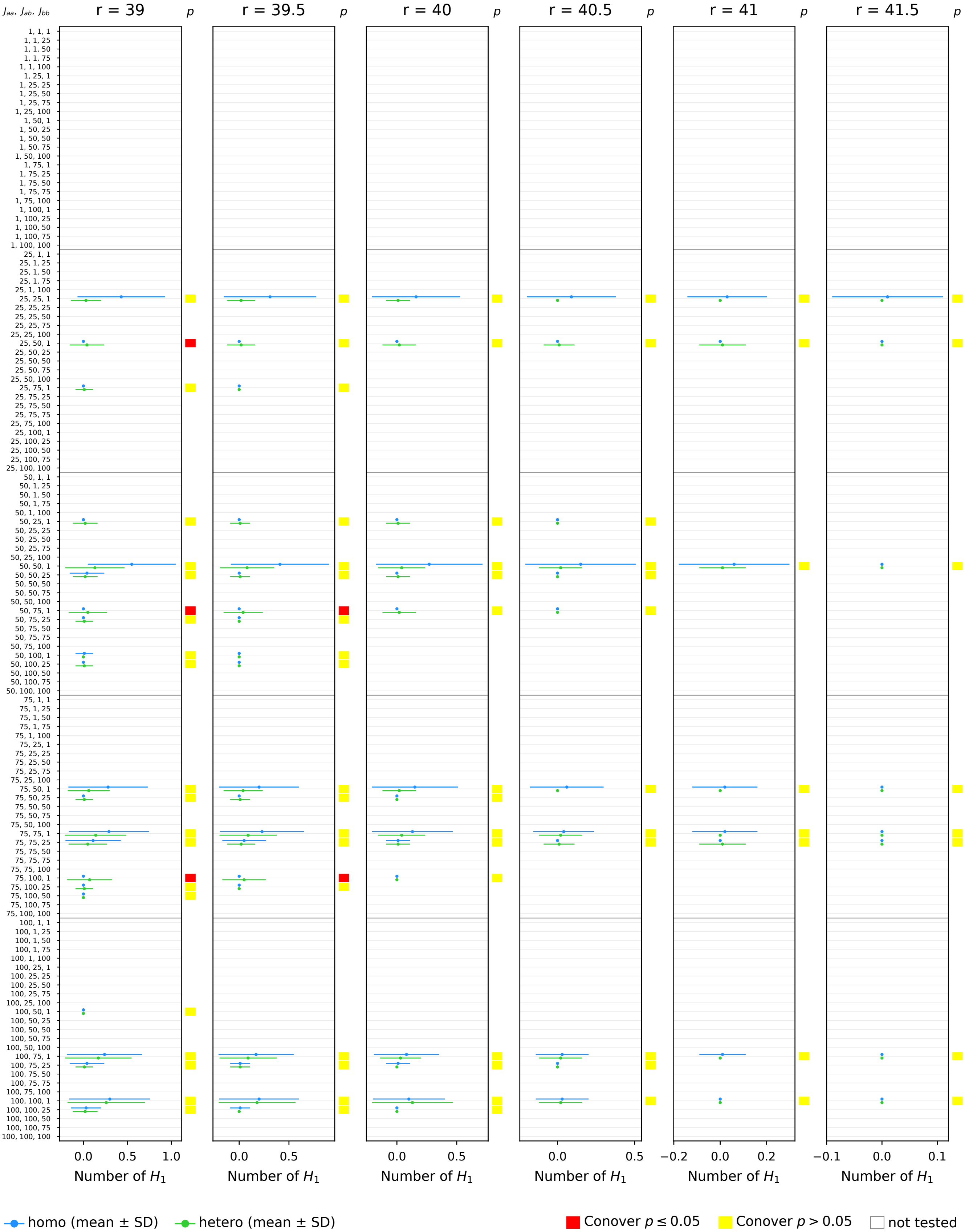

### Number of $H_1$ along radii, cell type A (page 15/15)

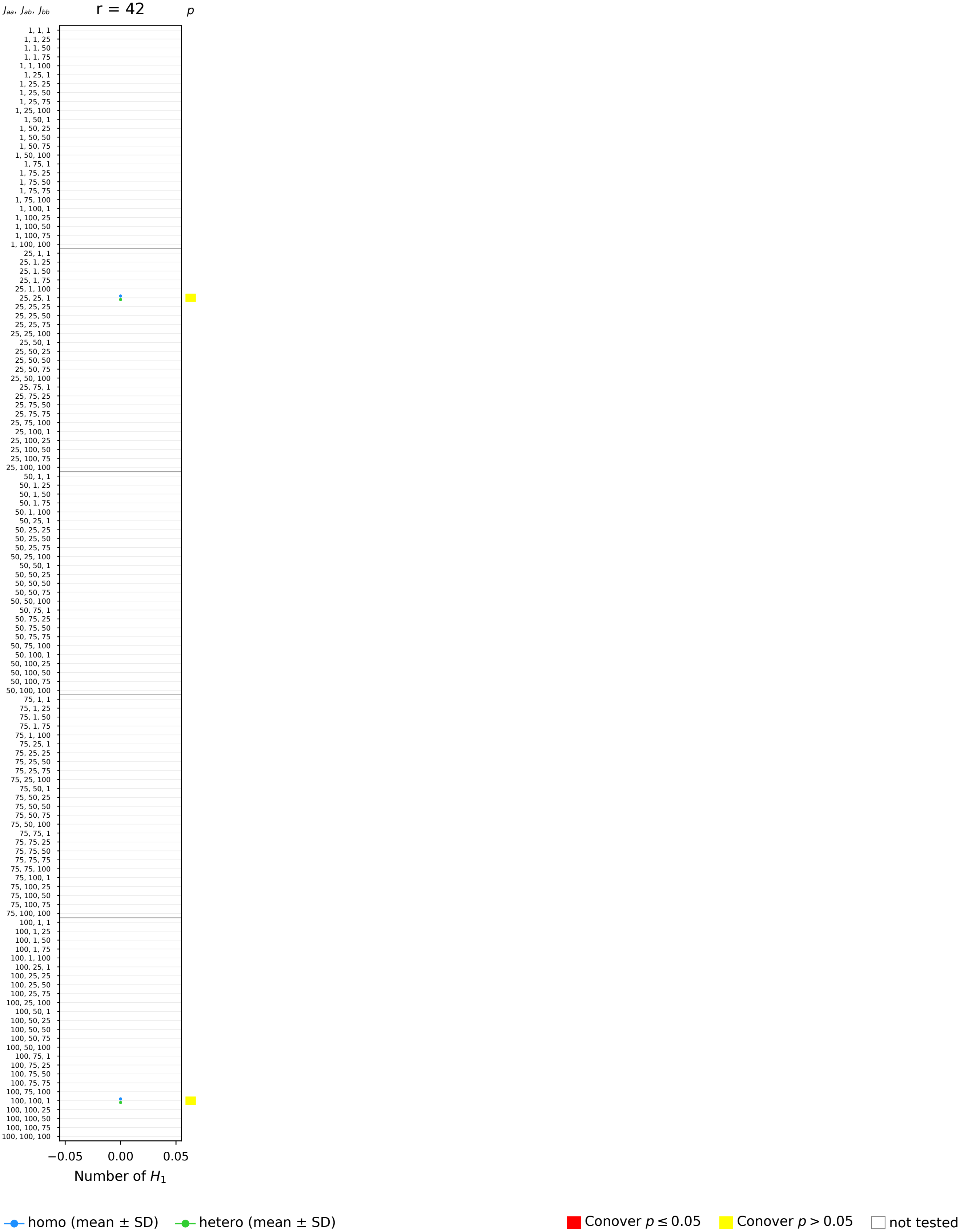

*Supplementary Figure S9.4: Dispersion in the number of H1 at all radii at same mean adhesion values for the A-cell aggregates*

Mean ± SD of the number of $H_1$ features in homogeneous (blue) and heterogeneous (green) aggregates at all filtration radii. Each plot corresponds to a single radius. The colored squares to the right of each plot indicate the p-value of the Conover test: red indicates $p \leq 0.05$, meaning that the dispersion in the number of $H_1$ features is larger on heterogeneous than on homogeneous aggregates; yellow indicates $p > 0.05$. Results in all plots are shown for the A-cell aggregate. Each row represents one of the 125 contact energy combinations, labelled by its contact energies $(J_{aa}, J_{ab}, J_{bb})$.

### Number of $H_0$ along radii, cell type B (page 1/12)

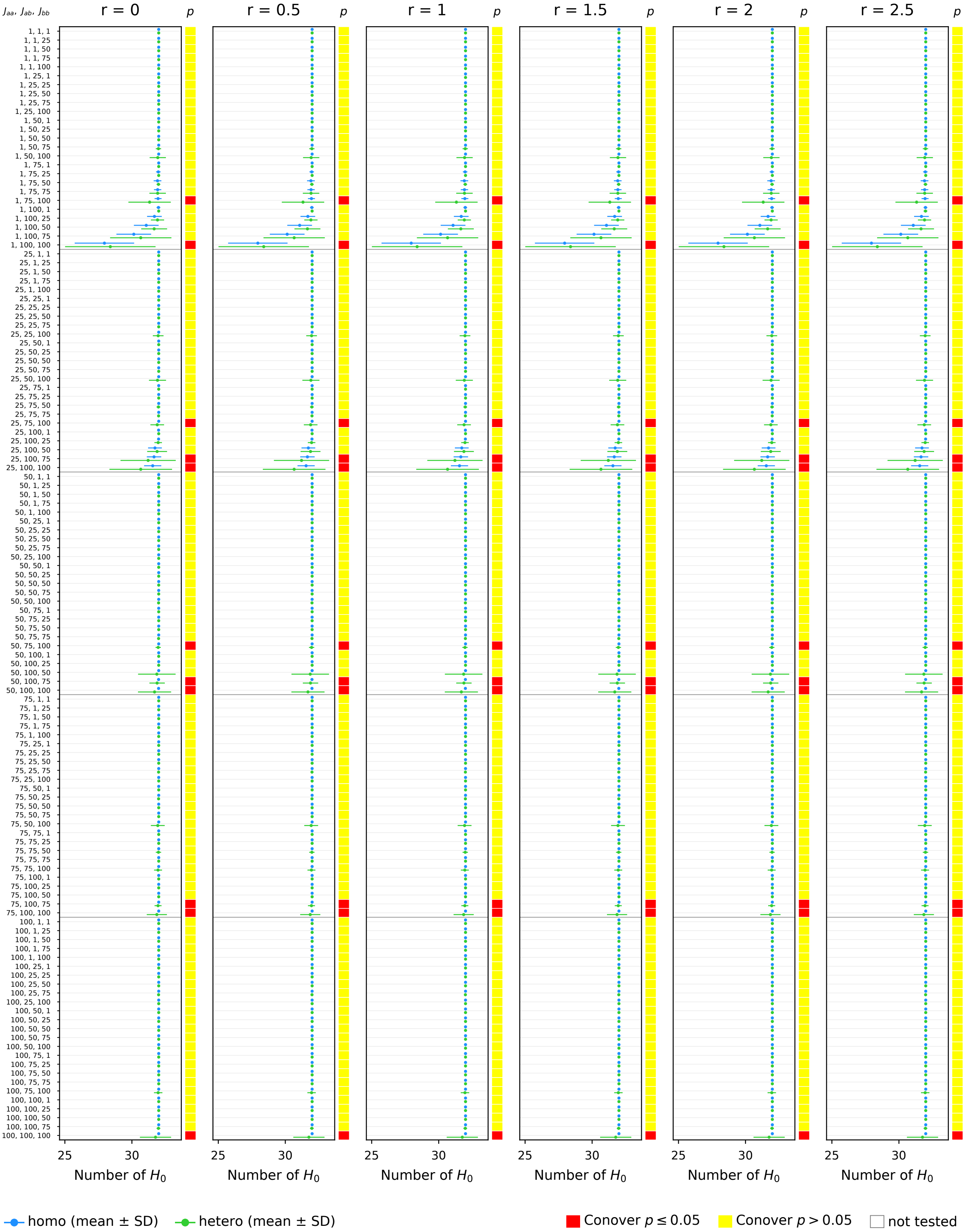

### Number of $H_0$ along radii, cell type B (page 2/12)

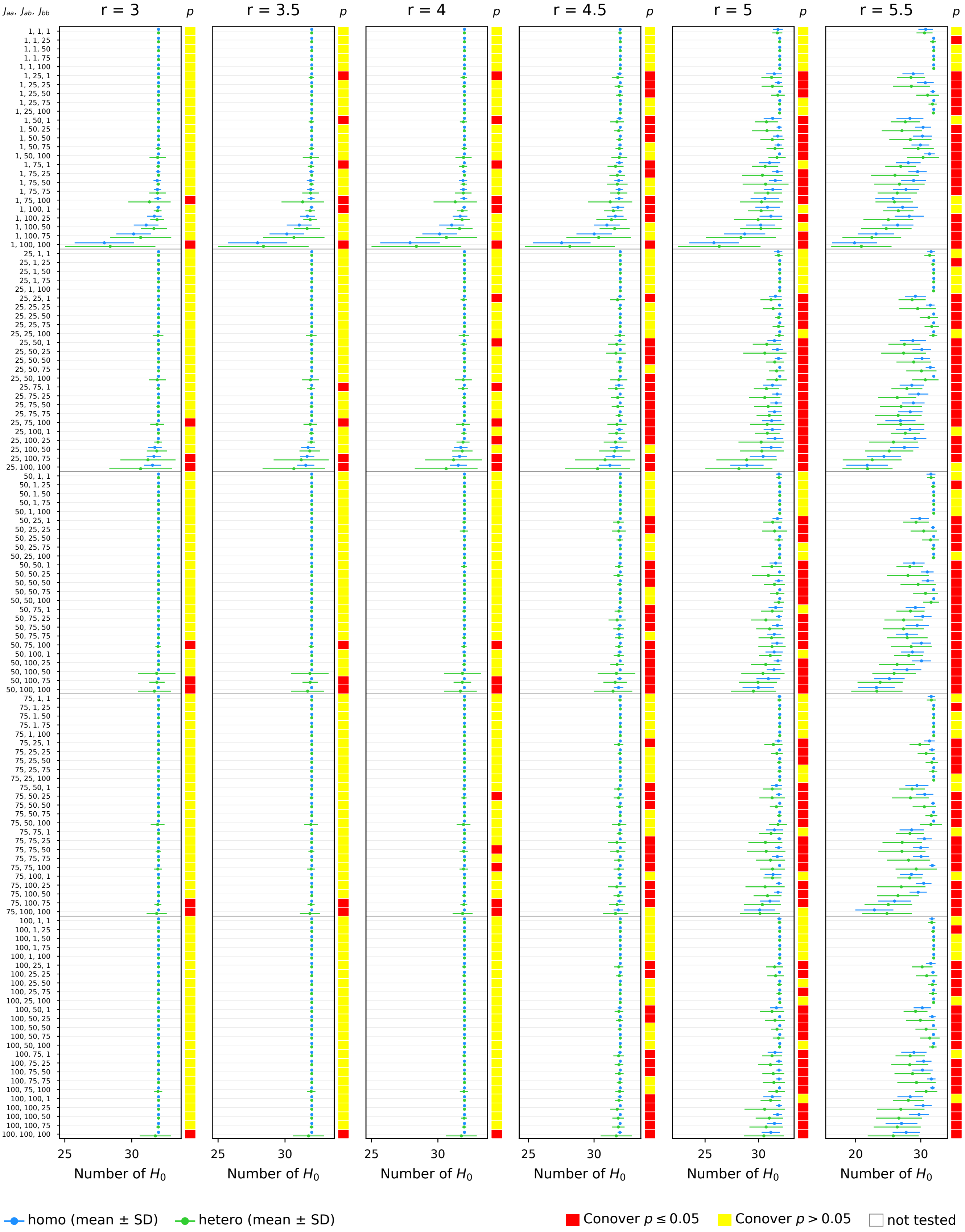

Number of $H_0$ along radii, cell type B (page 3/12)

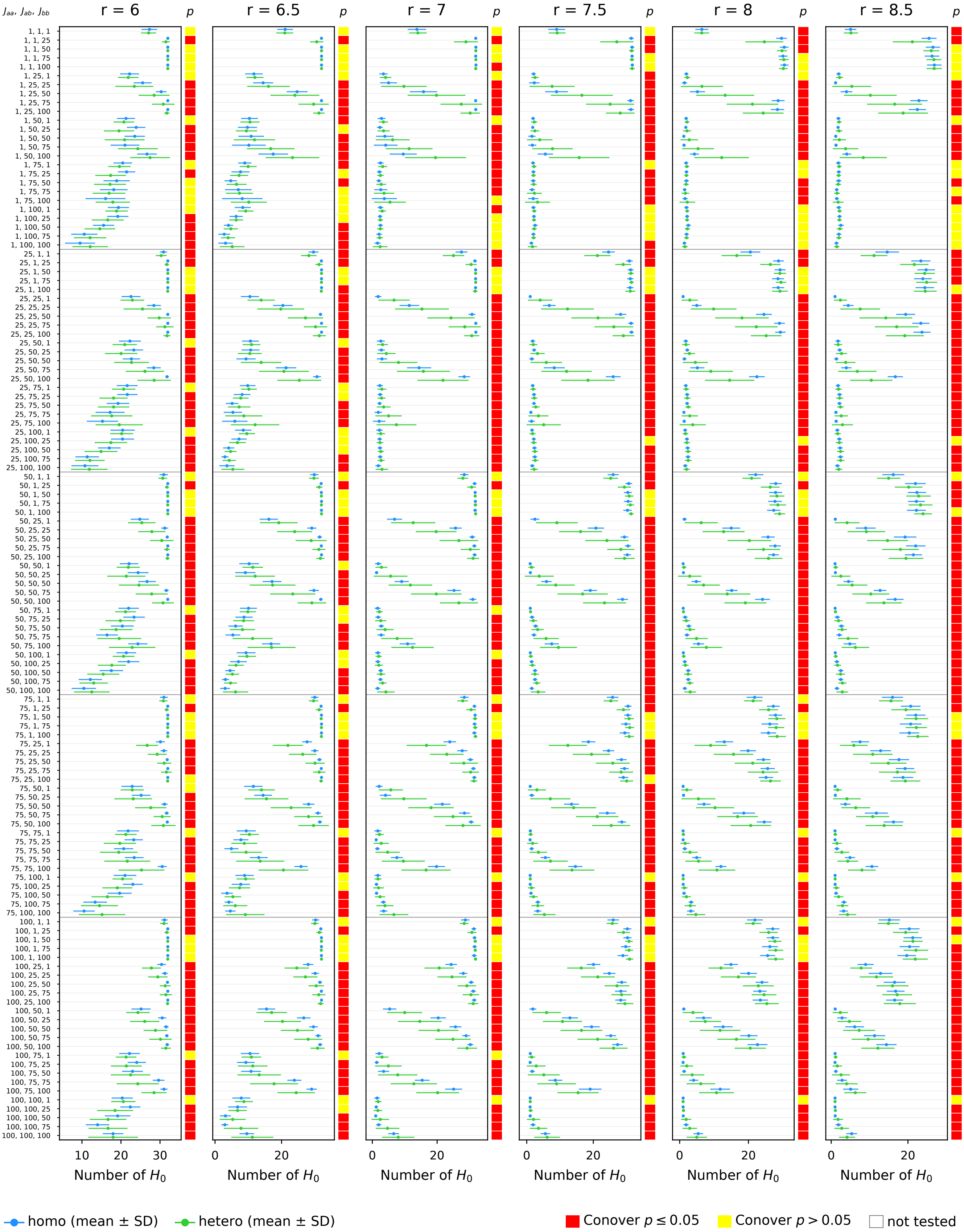

### Number of $H_0$ along radii, cell type B (page 4/12)

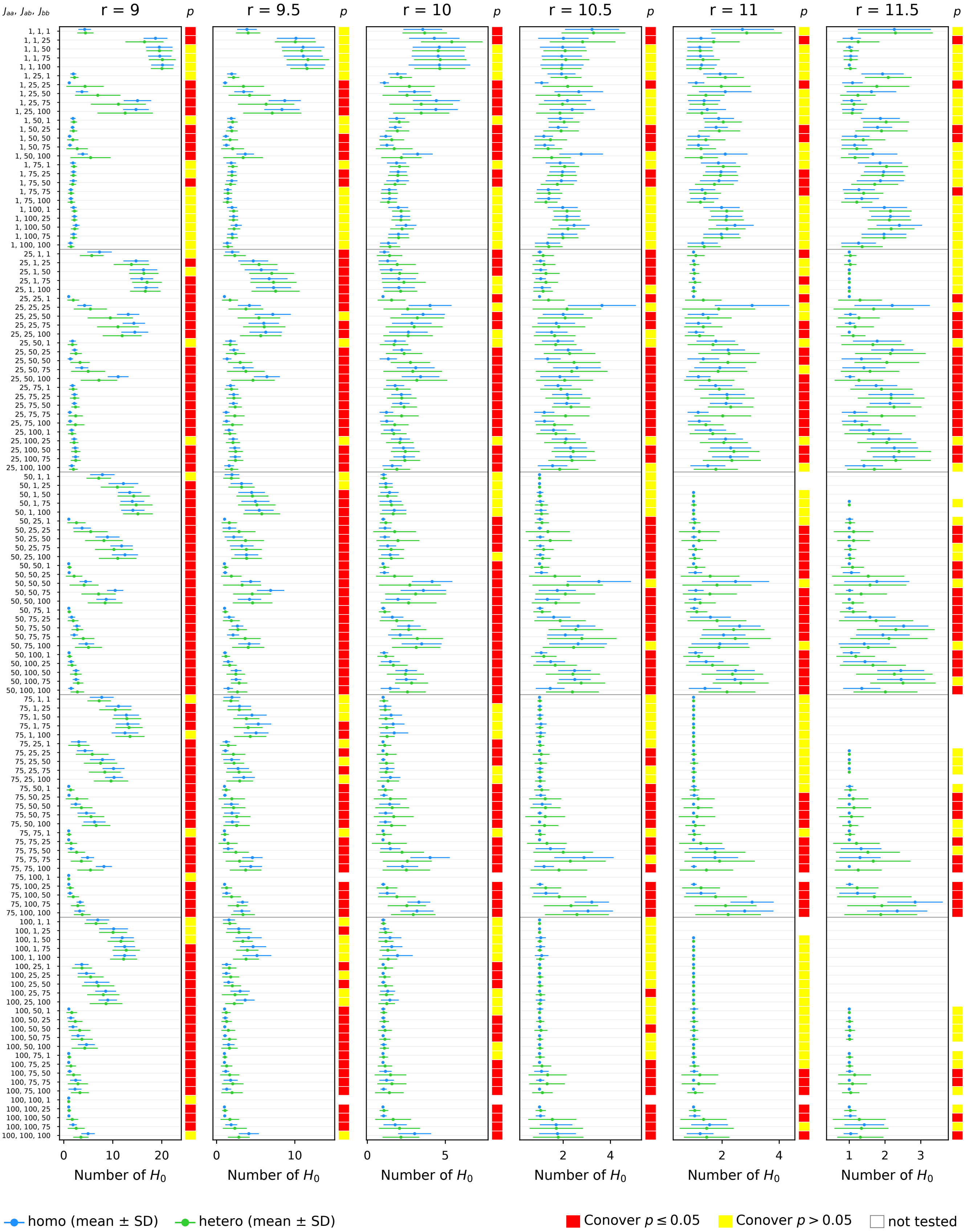

### Number of $H_0$ along radii, cell type B (page 5/12)

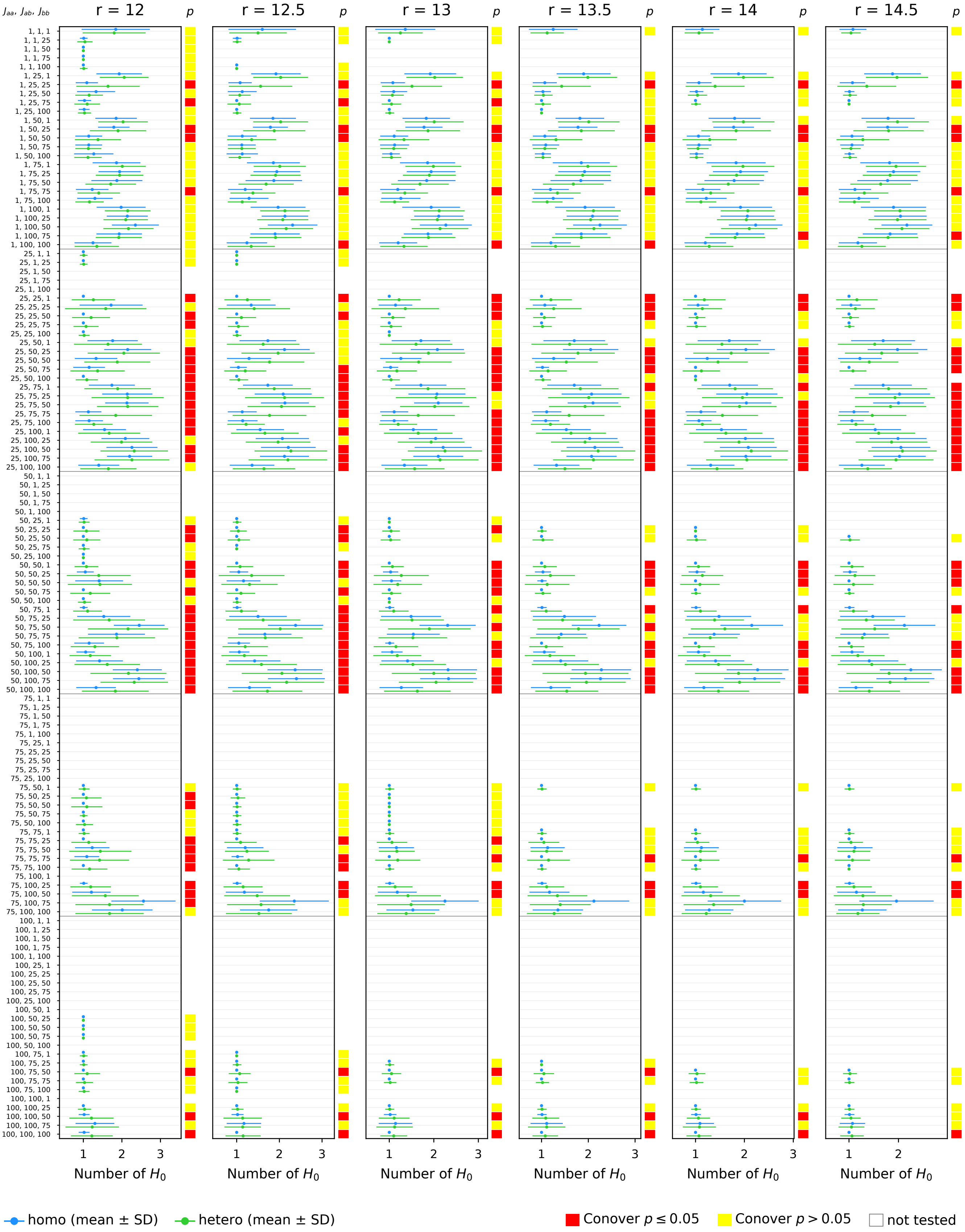

### Number of $H_0$ along radii, cell type B (page 6/12)

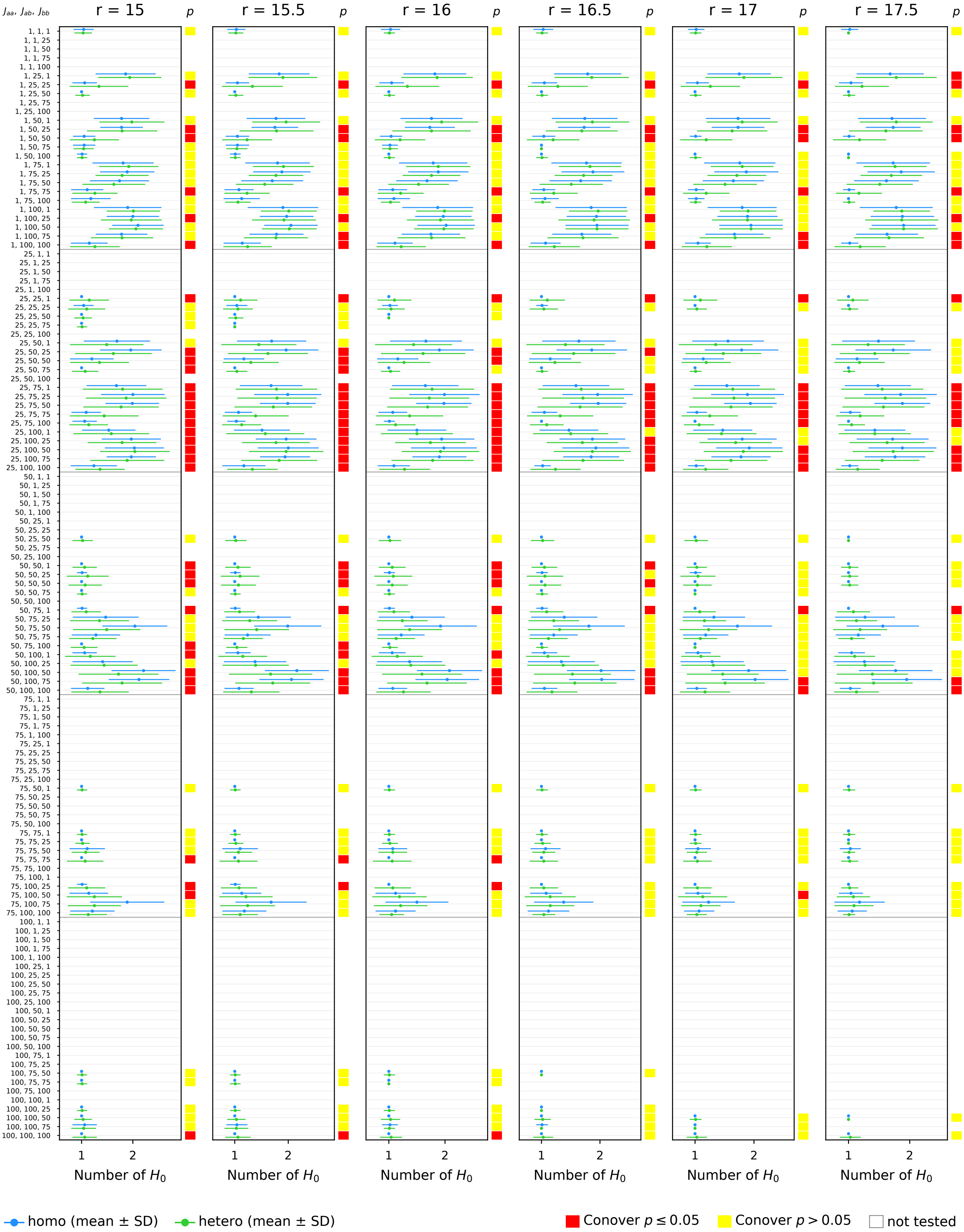

### Number of $H_0$ along radii, cell type B (page 7/12)

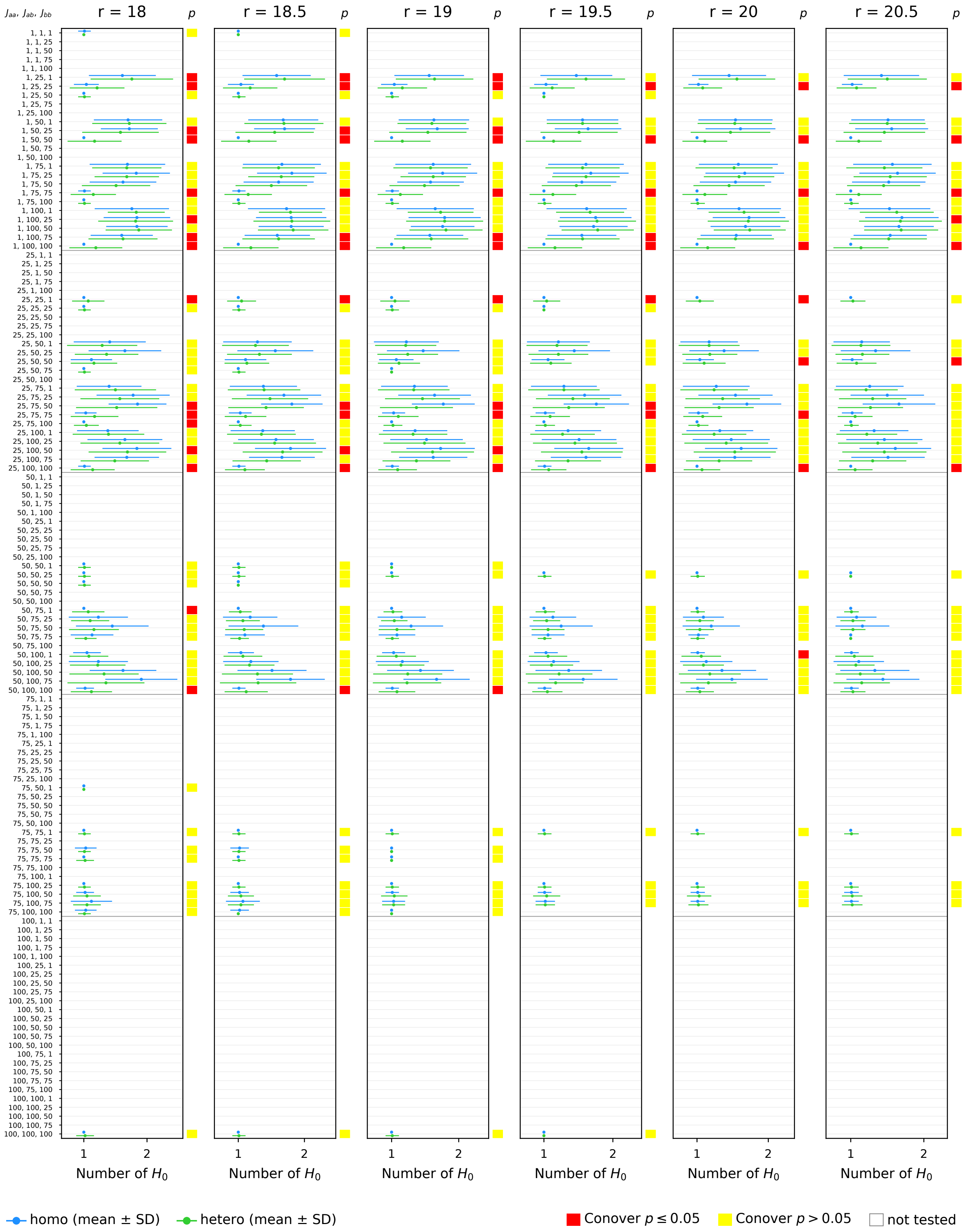

### Number of $H_0$ along radii, cell type B (page 8/12)

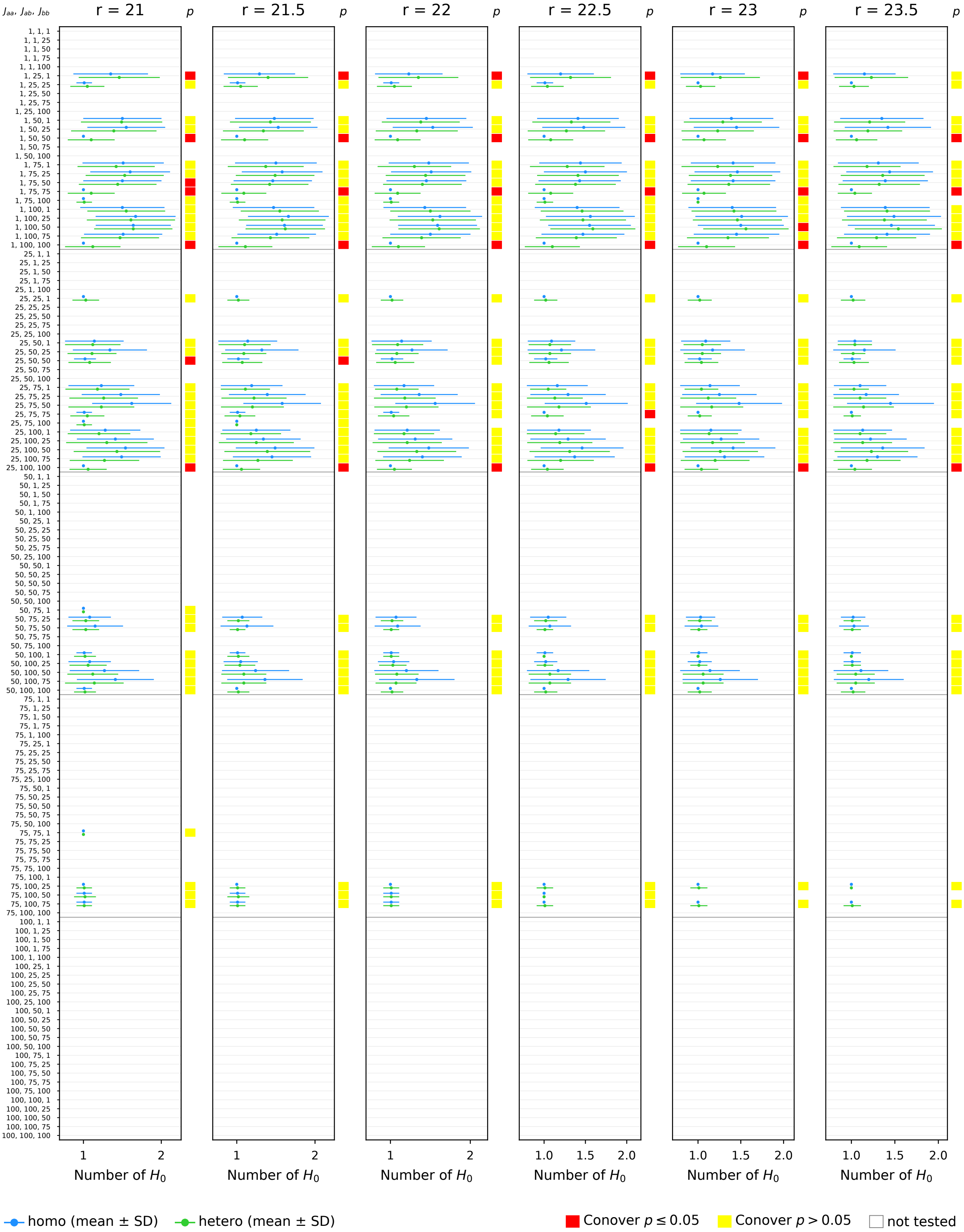

### Number of $H_0$ along radii, cell type B (page 9/12)

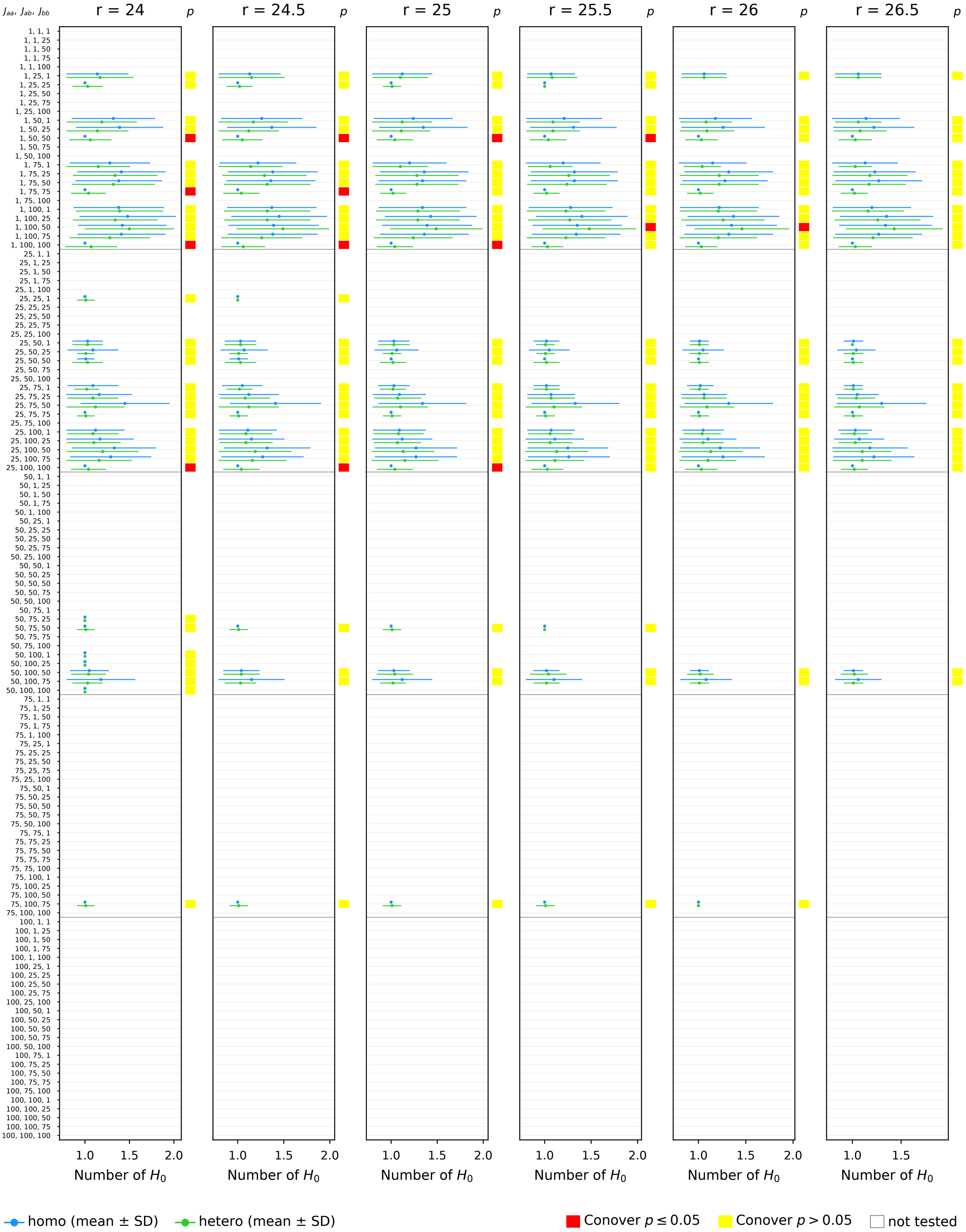

### Number of $H_0$ along radii, cell type B (page 10/12)

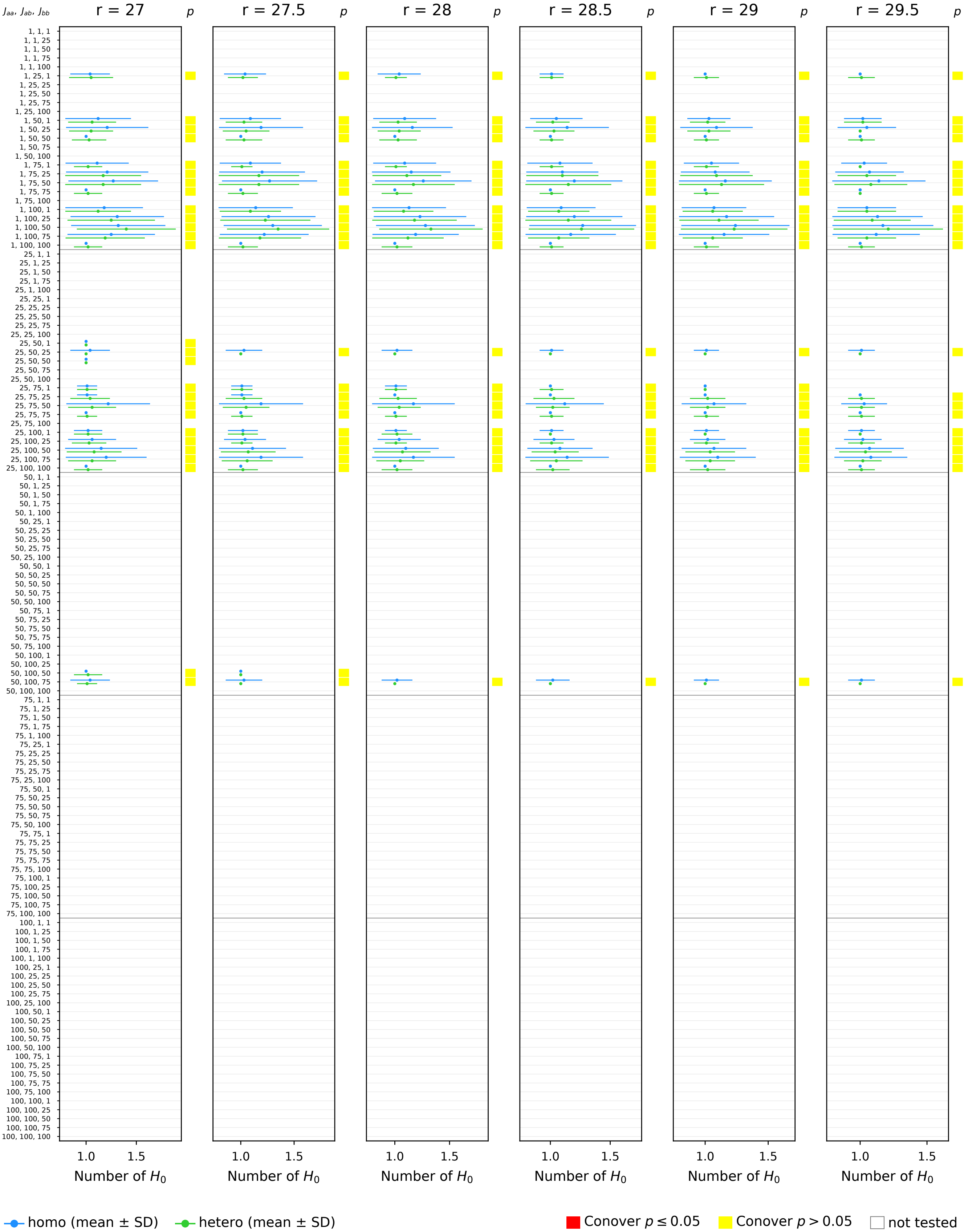

### Number of $H_0$ along radii, cell type B (page 11/12)

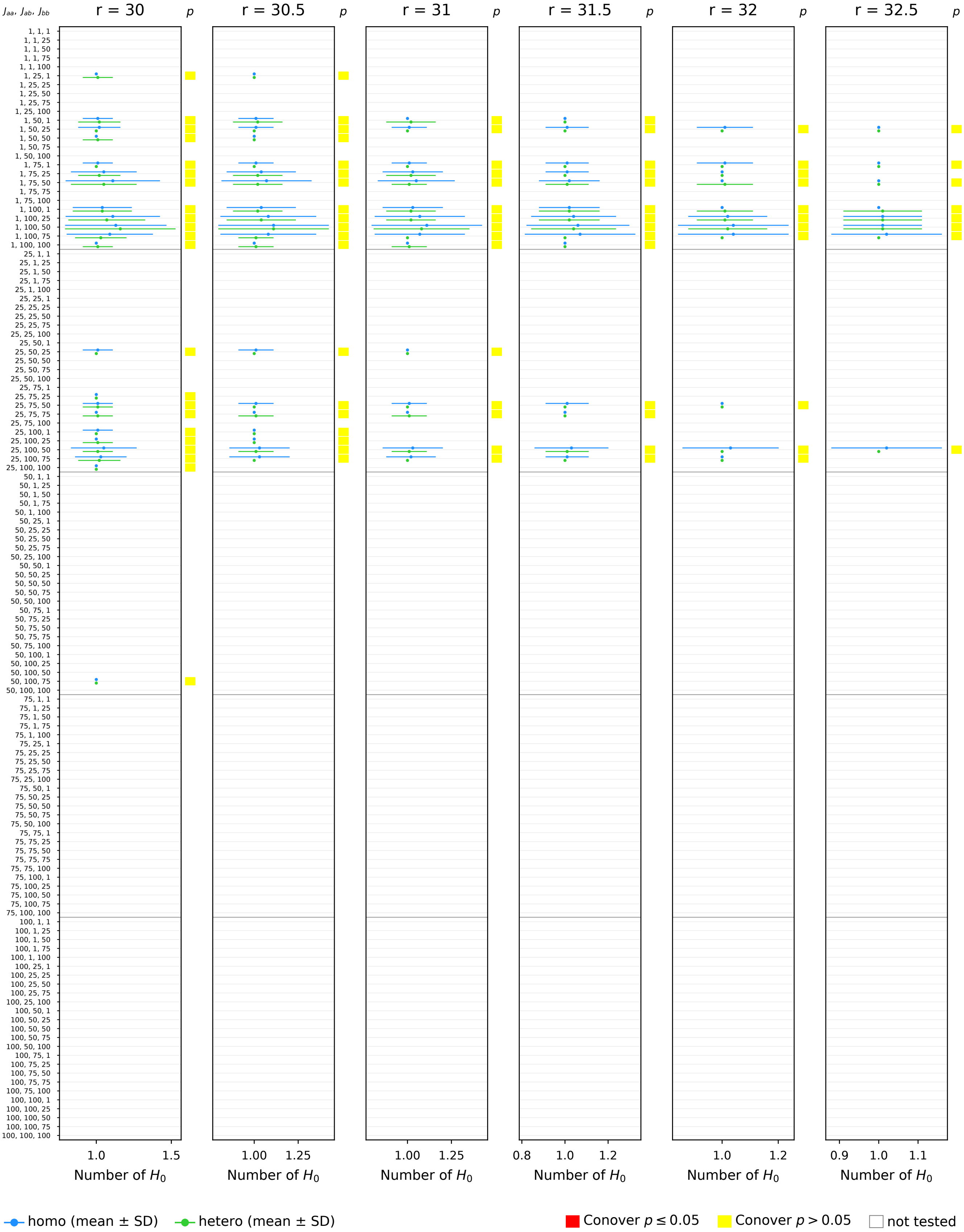

### Number of $H_0$ along radii, cell type B (page 12/12)

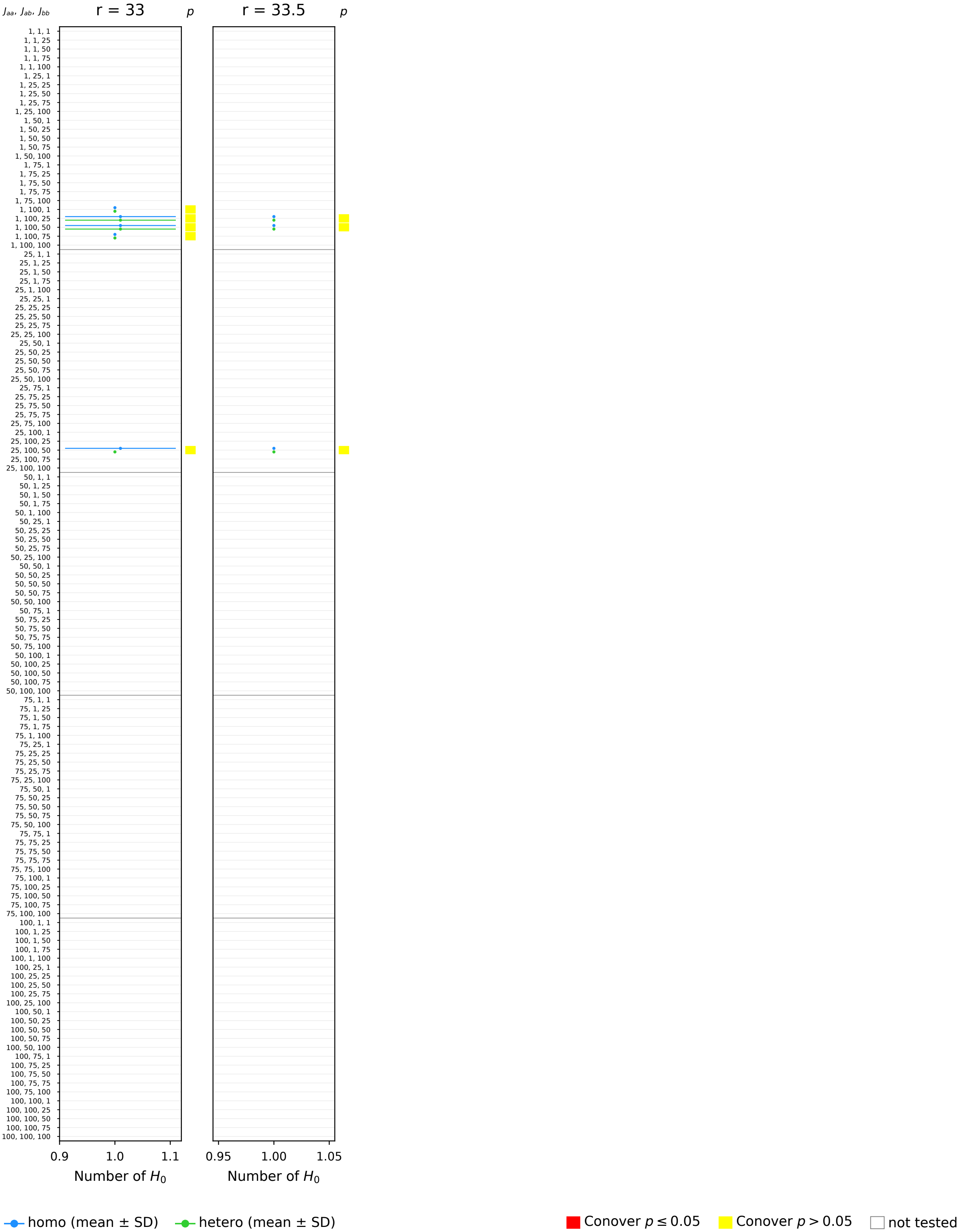

*<u>Supplementary Figure S9.5: Dispersion in the number of H0 at all radii at same mean adhesion values for the B-cell aggregates</u>*

Mean ± SD of the number of $H_0$ features in homogeneous (blue) and heterogeneous (green) aggregates at all filtration radii. Each plot corresponds to a single radius. The colored squares to the right of each plot indicate the p-value of the Conover test: red indicates $p \leq 0.05$, meaning that the dispersion in the number of $H_0$ features is larger on heterogeneous than on homogeneous aggregates; yellow indicates $p > 0.05$. Results in all plots are shown for the B-cell aggregate. Each row represents one of the 125 contact energy combinations, labelled by its contact energies $(J_{aa}, J_{ab}, J_{bb})$.

### Number of $H_1$ along radii, cell type B (page 1/15)

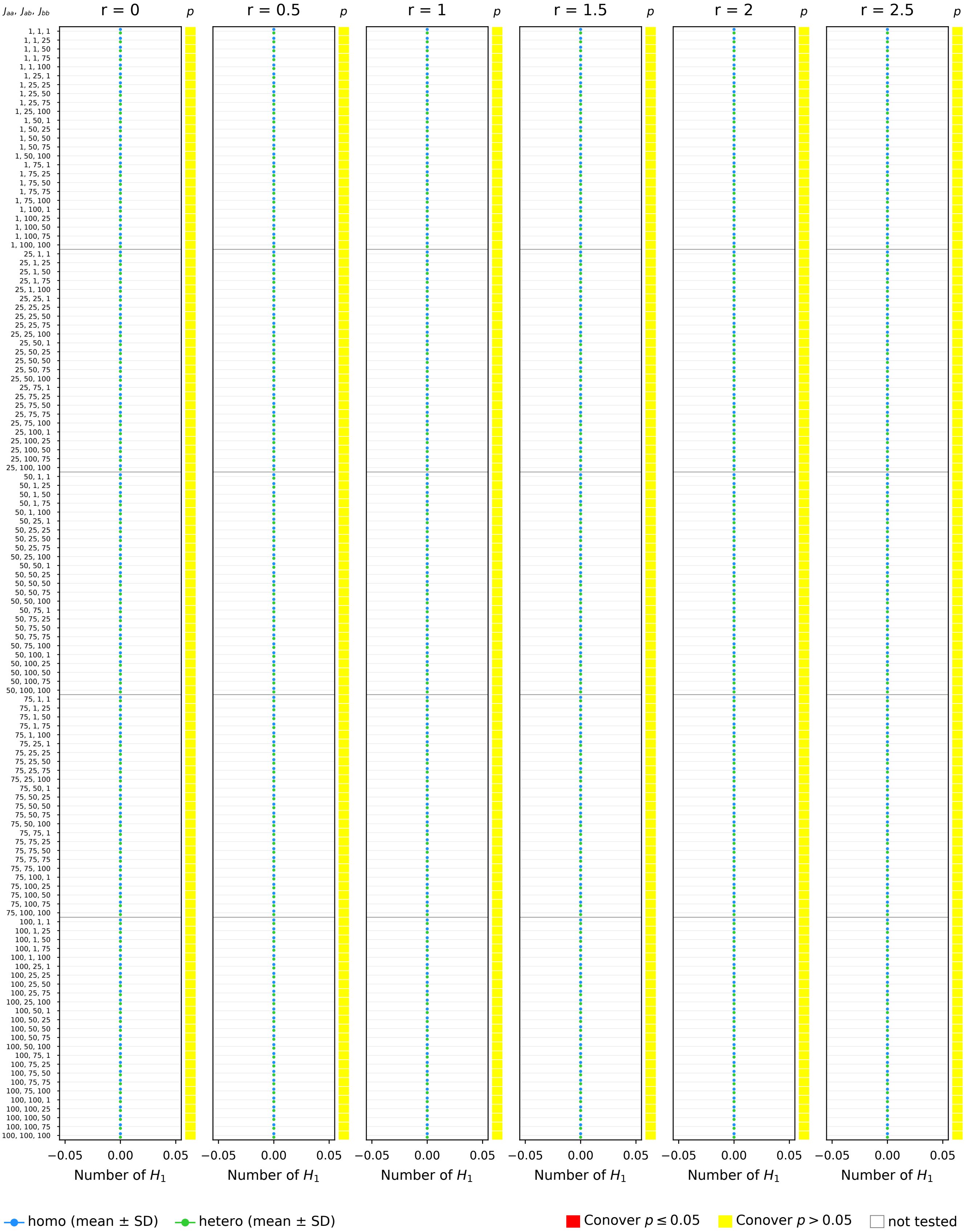

### Number of $H_1$ along radii, cell type B (page 2/15)

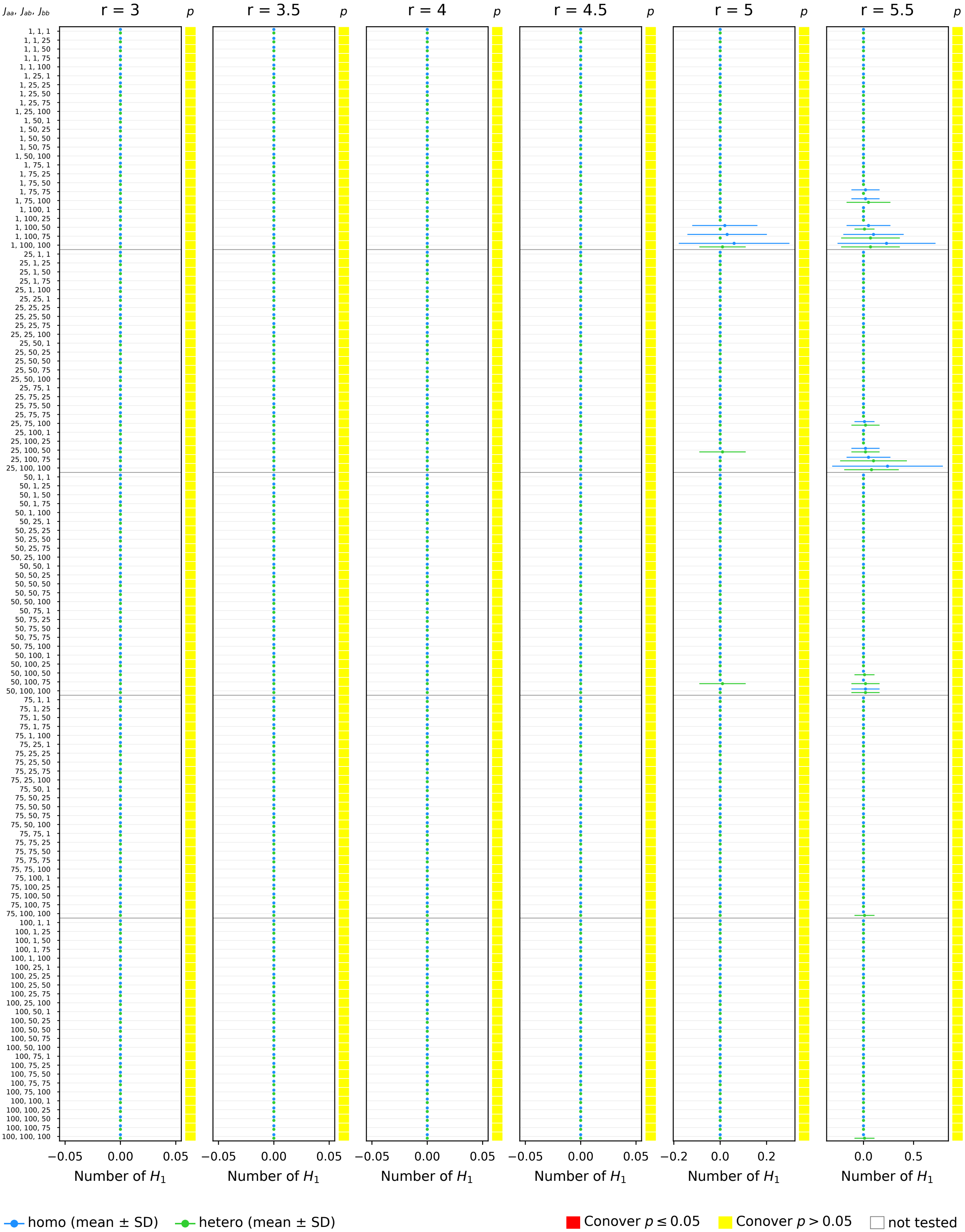

### Number of $H_1$ along radii, cell type B (page 3/15)

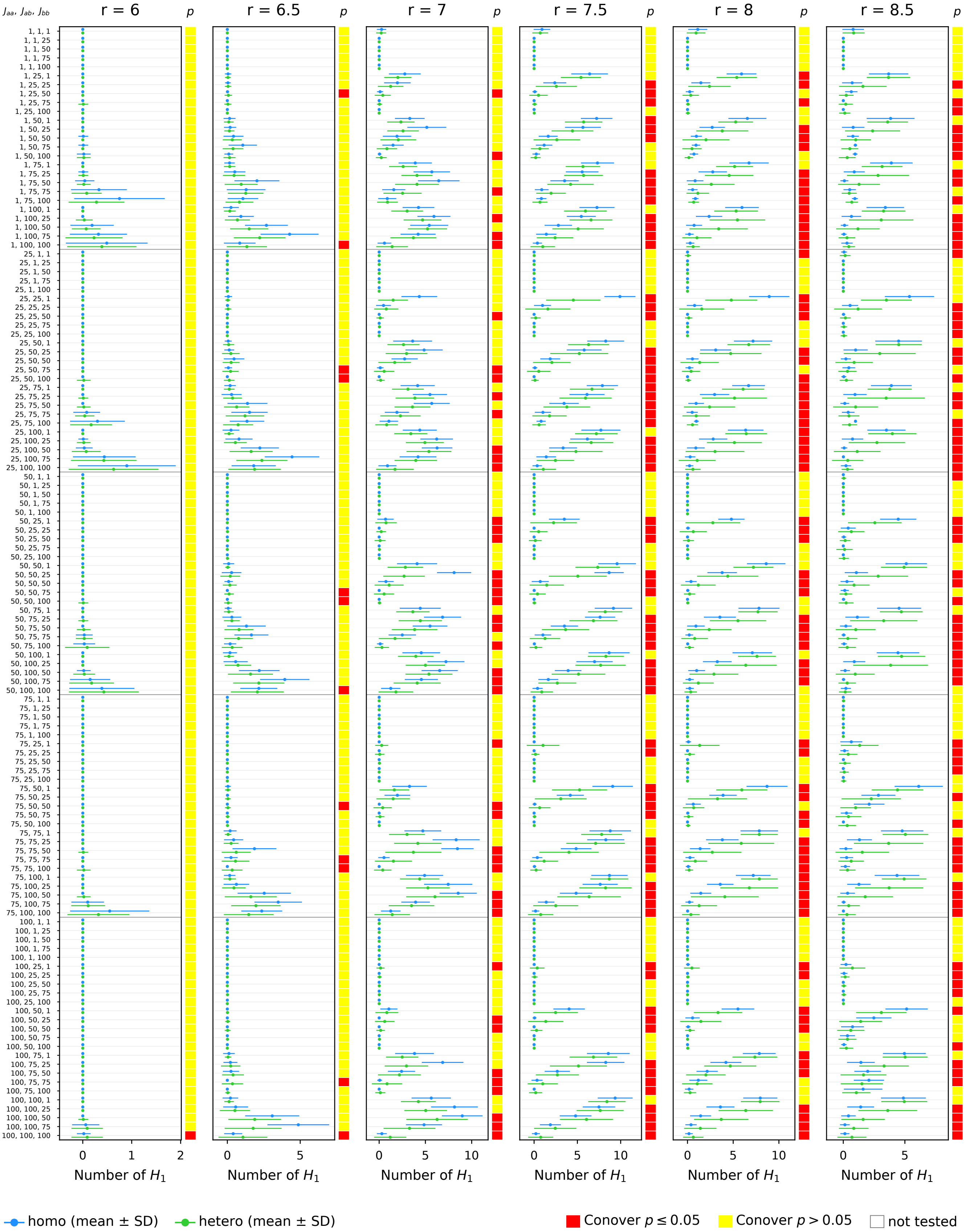

Number of $H_1$ along radii, cell type B (page 4/15)

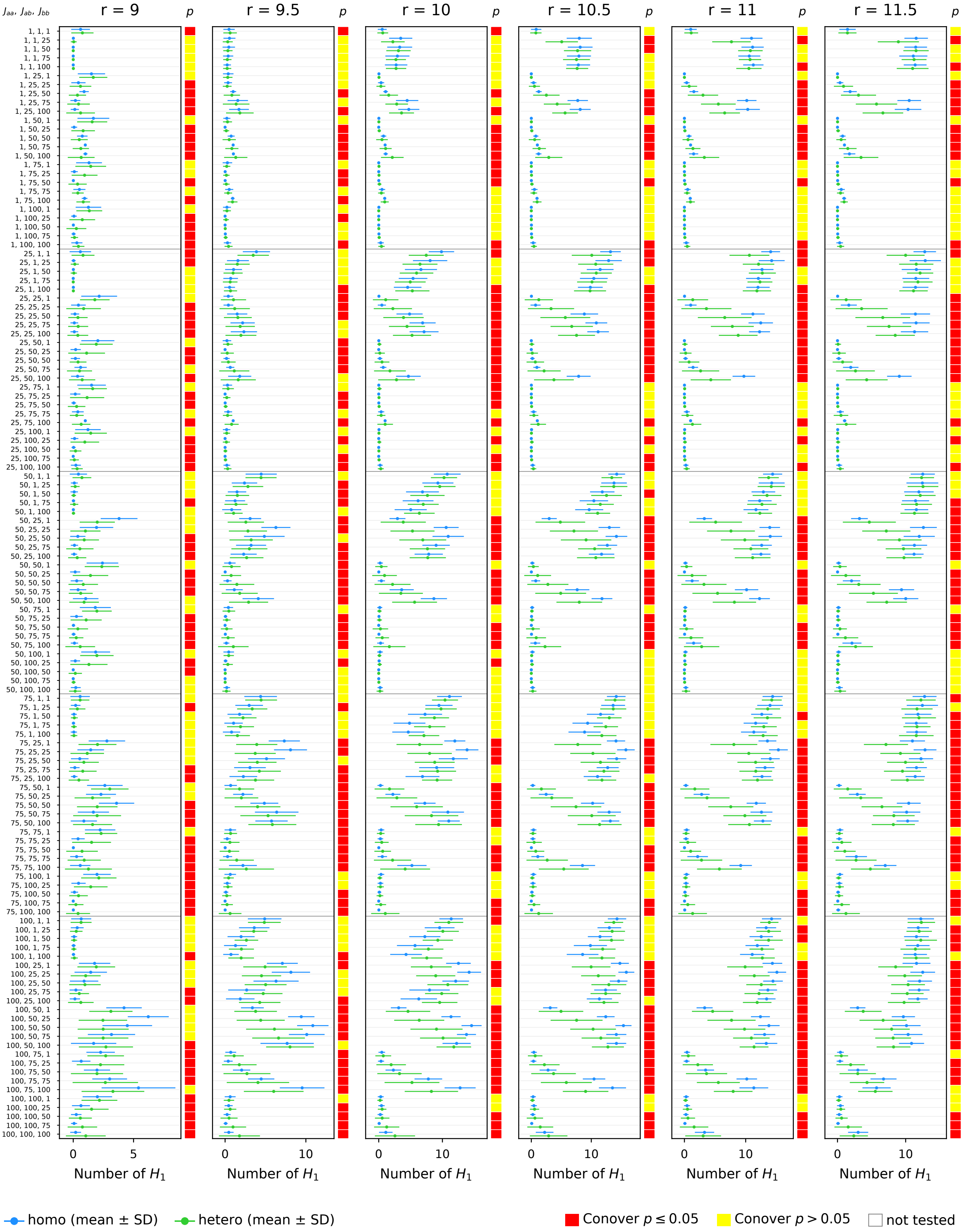

Number of $H_1$ along radii, cell type B (page 5/15)

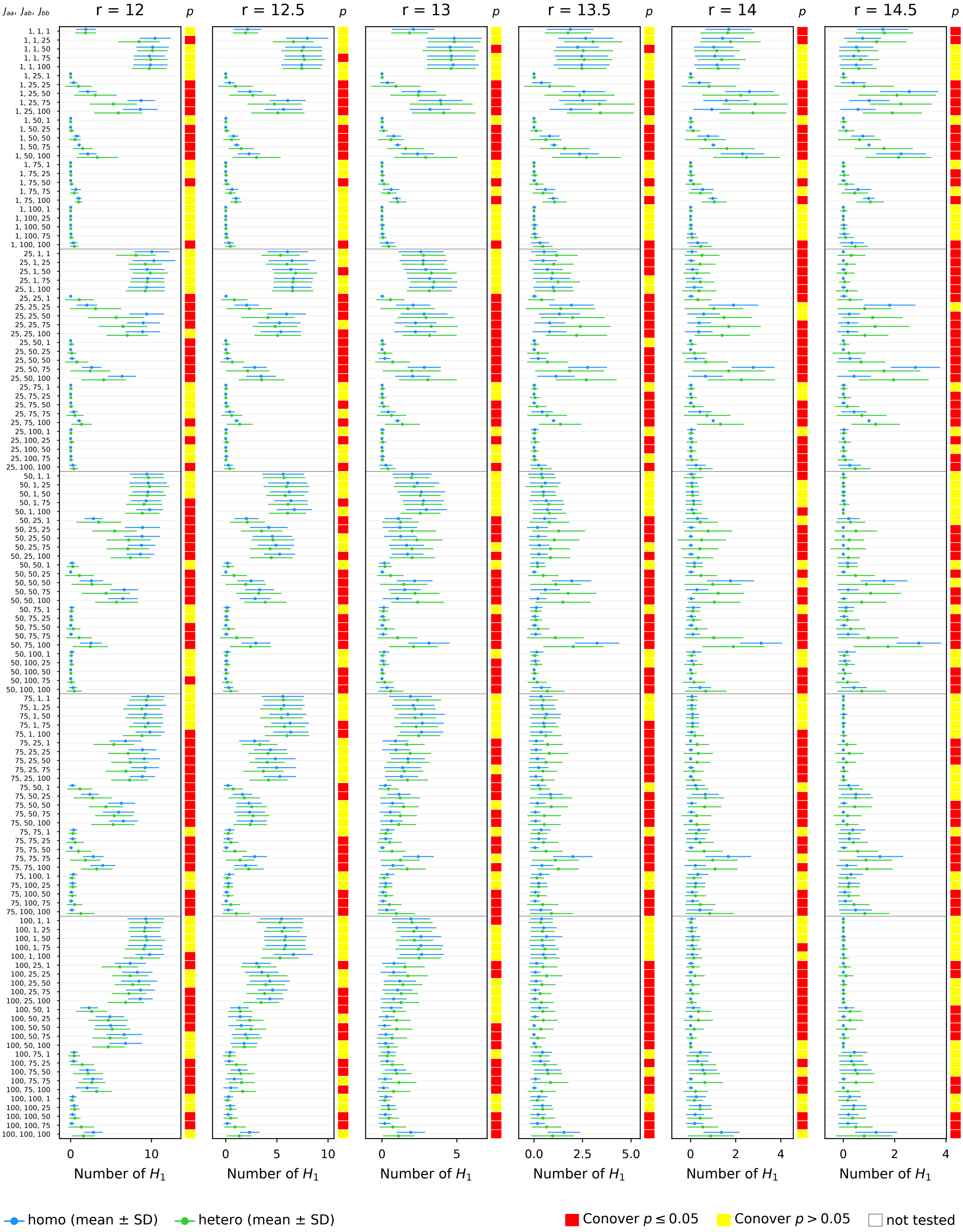

Number of $H_1$ along radii, cell type B (page 6/15)

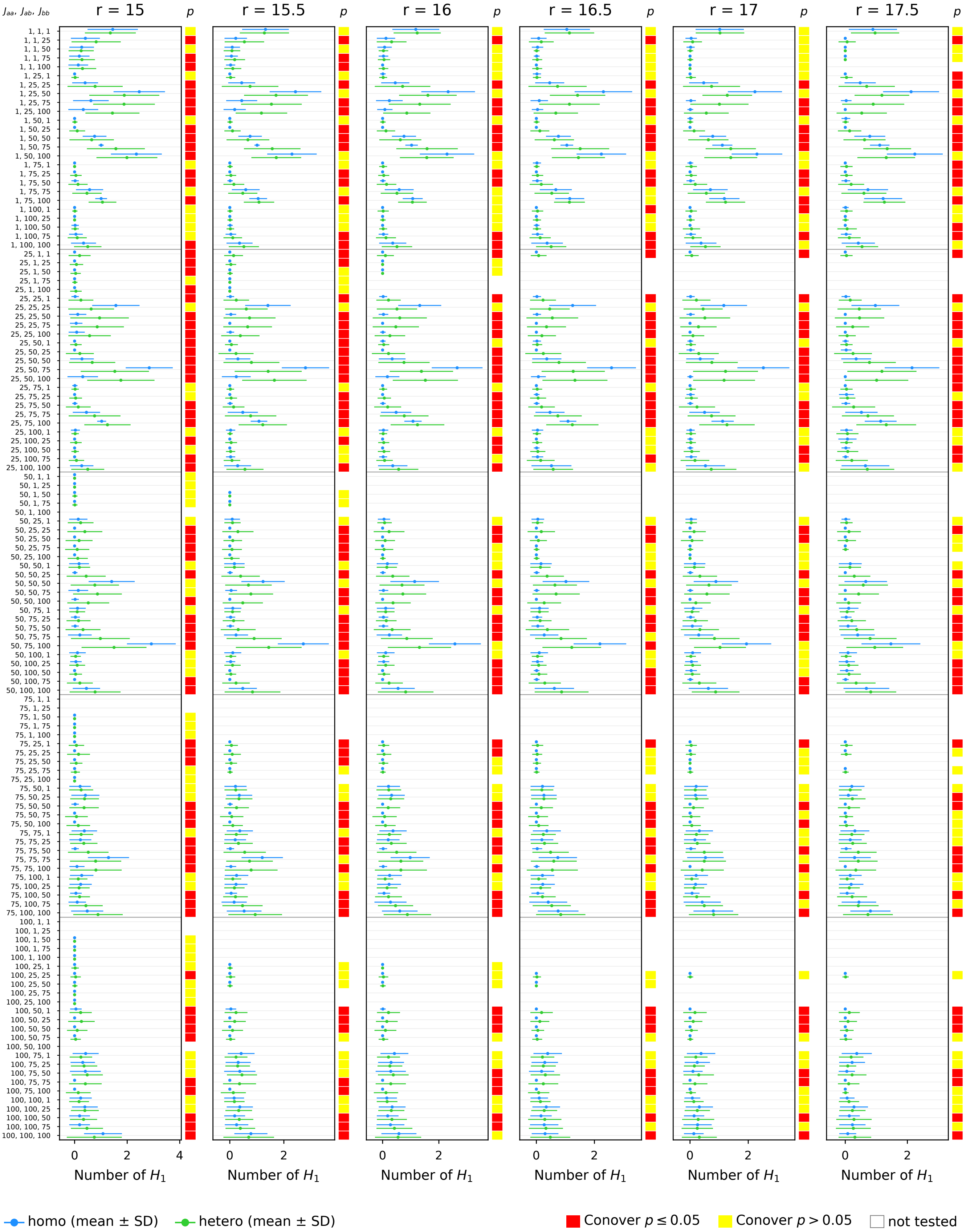

### Number of $H_1$ along radii, cell type B (page 7/15)

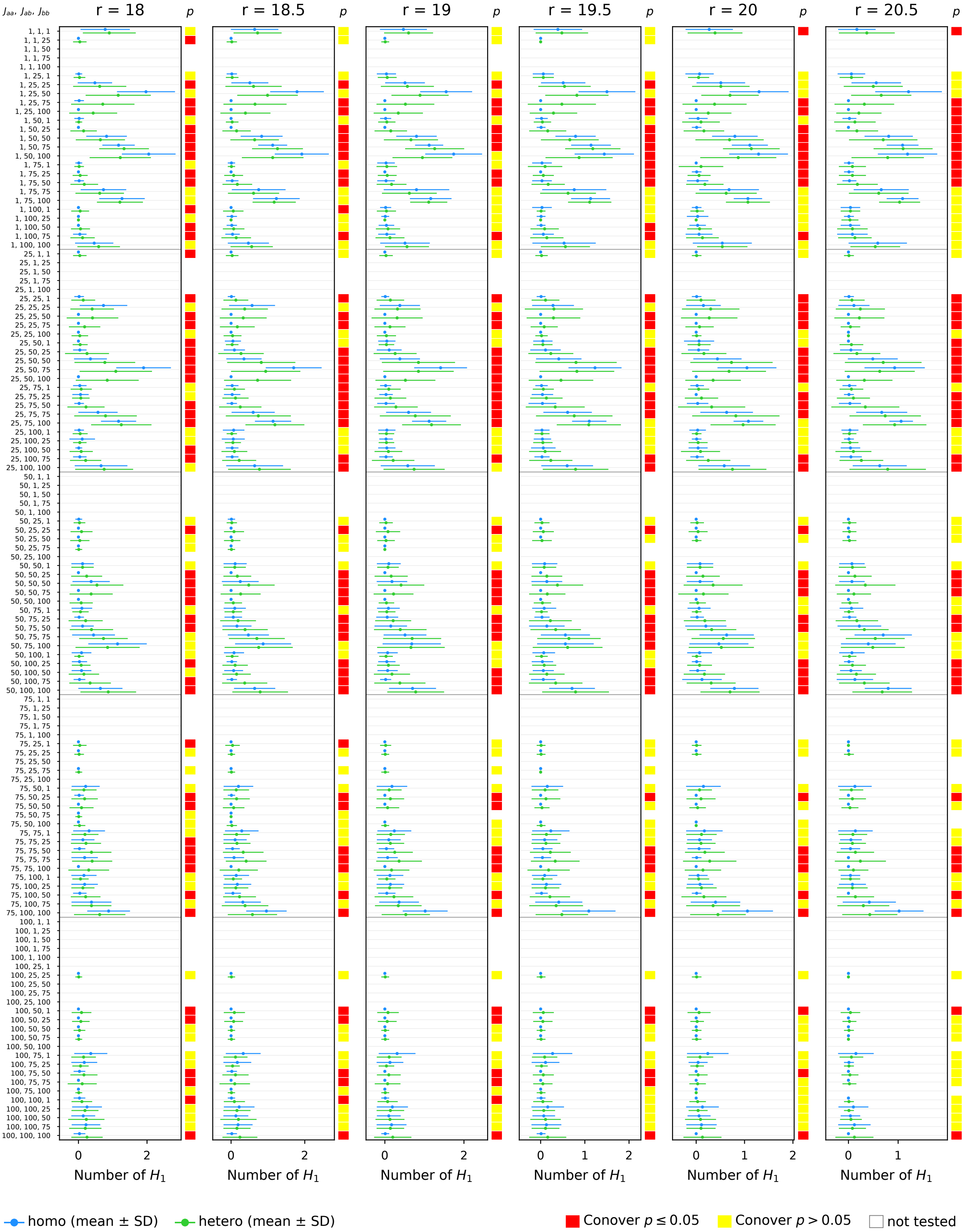

Number of $H_1$ along radii, cell type B (page 8/15)

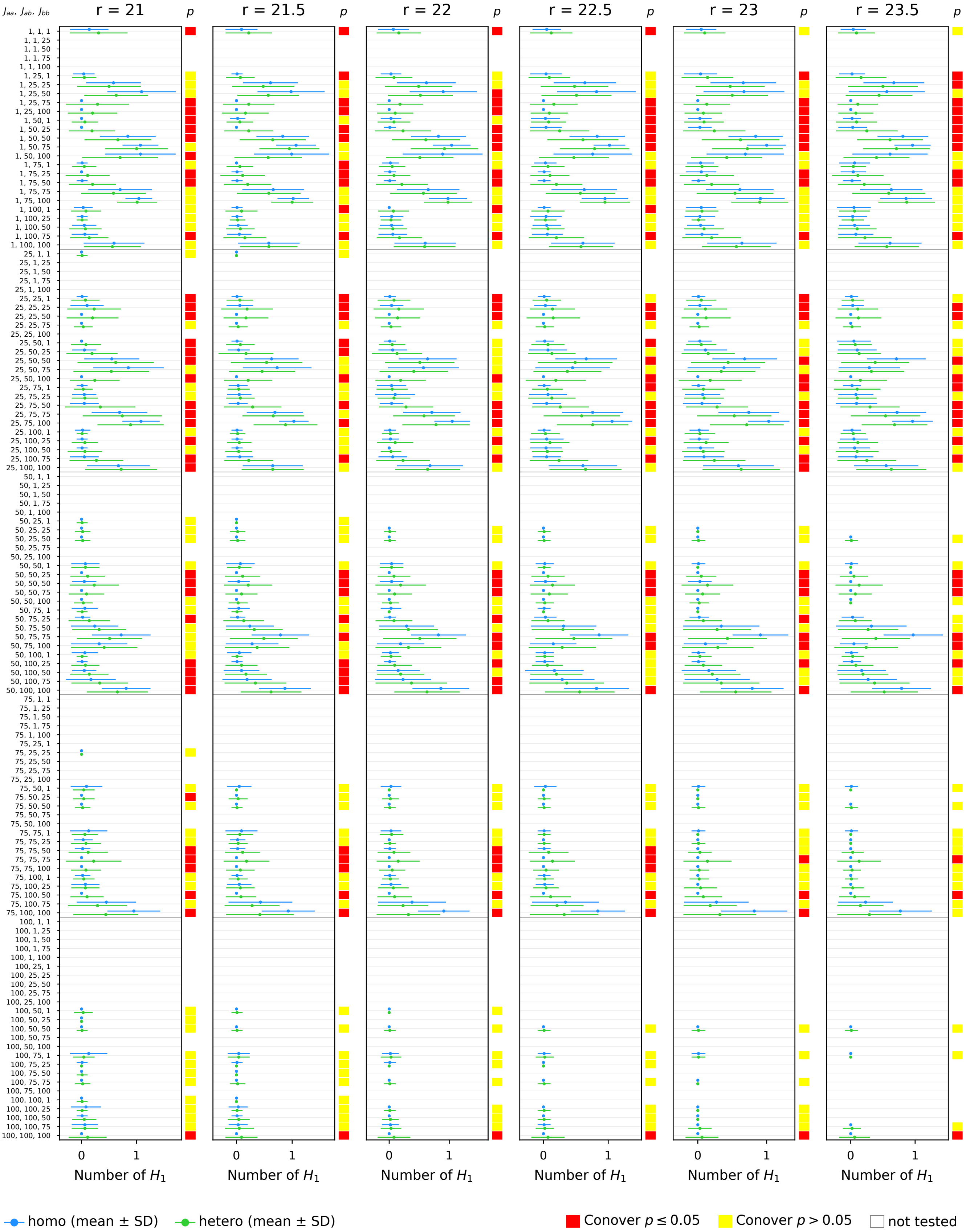

### Number of $H_1$ along radii, cell type B (page 9/15)

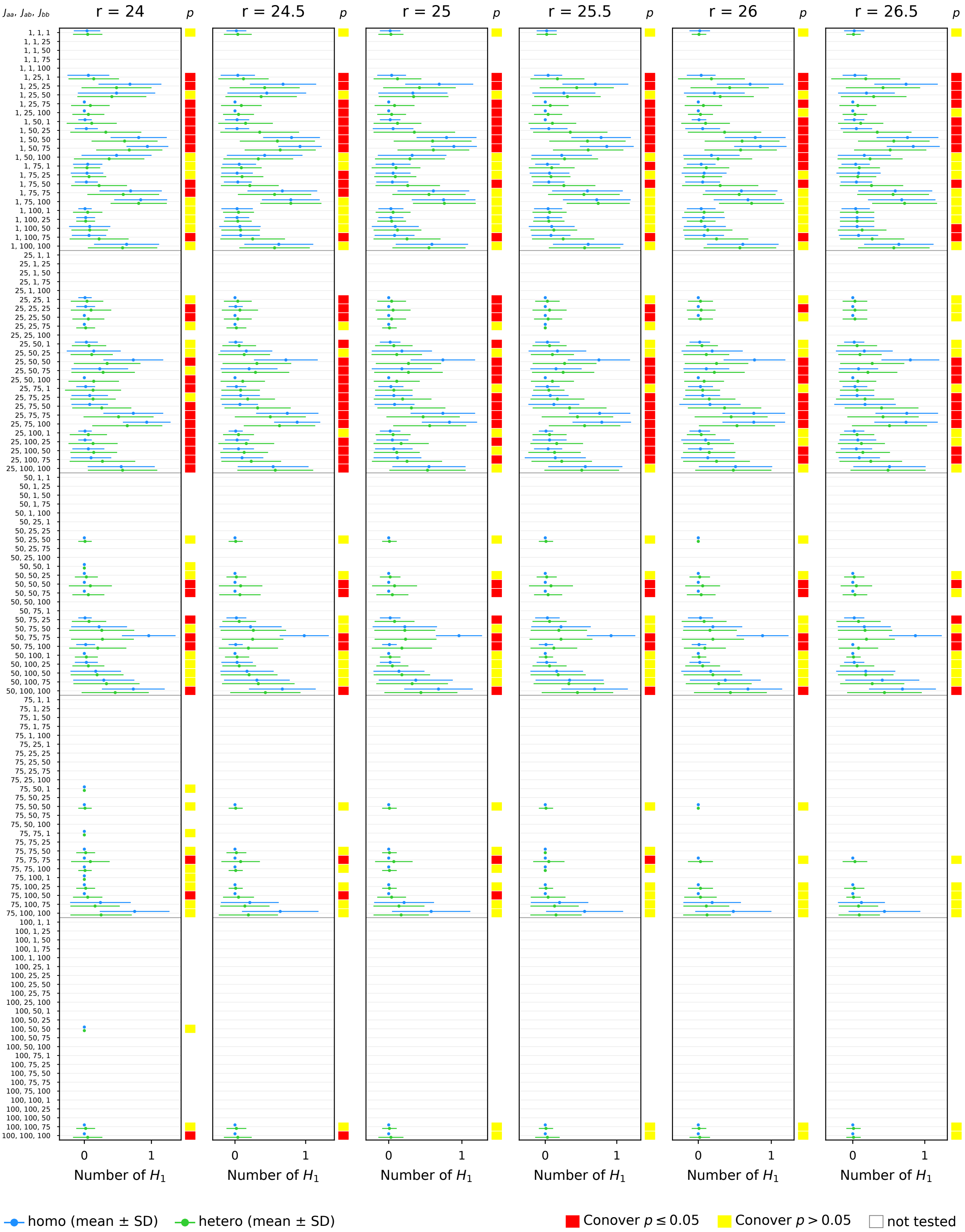

### Number of $H_1$ along radii, cell type B (page 10/15)

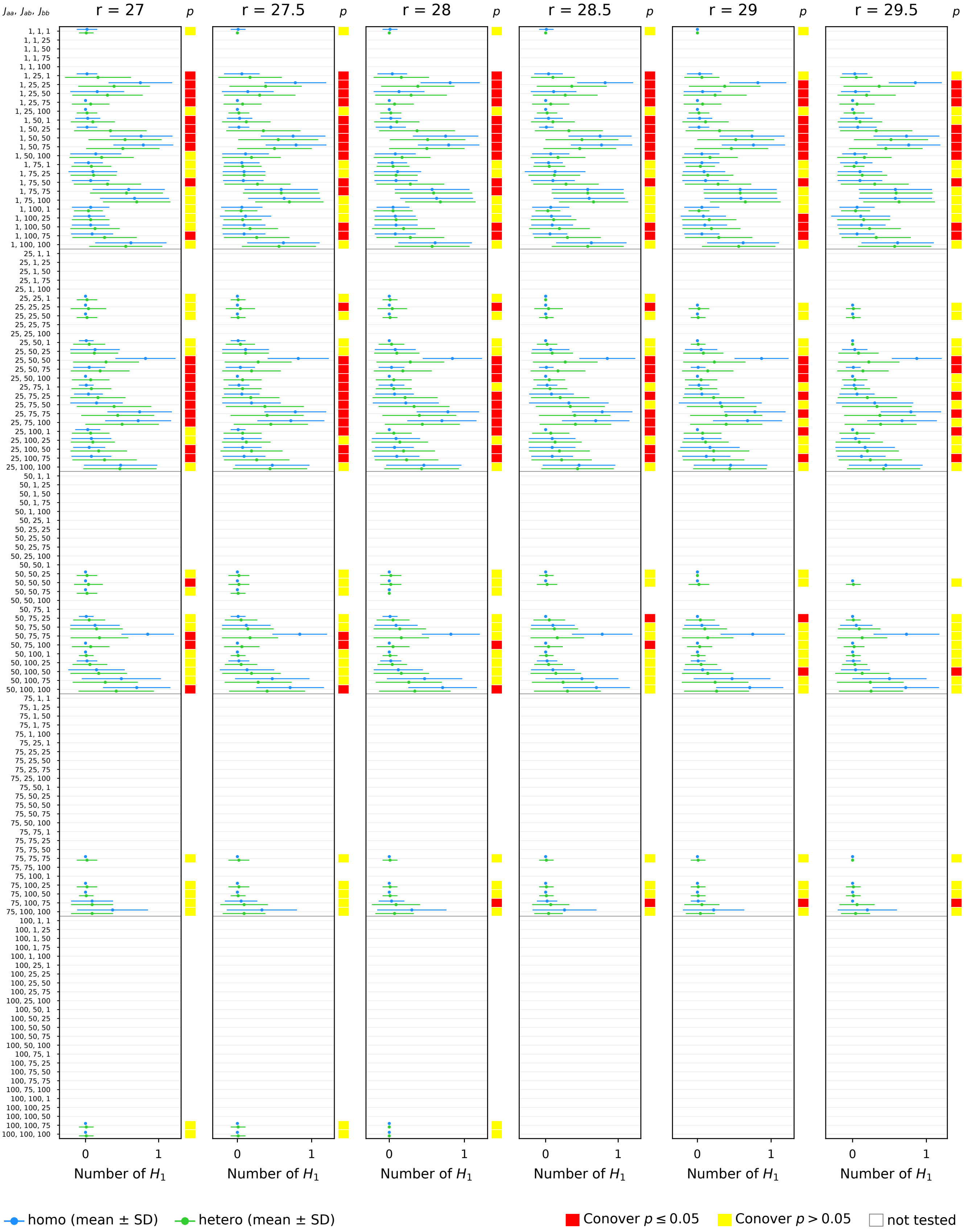

### Number of $H_1$ along radii, cell type B (page 11/15)

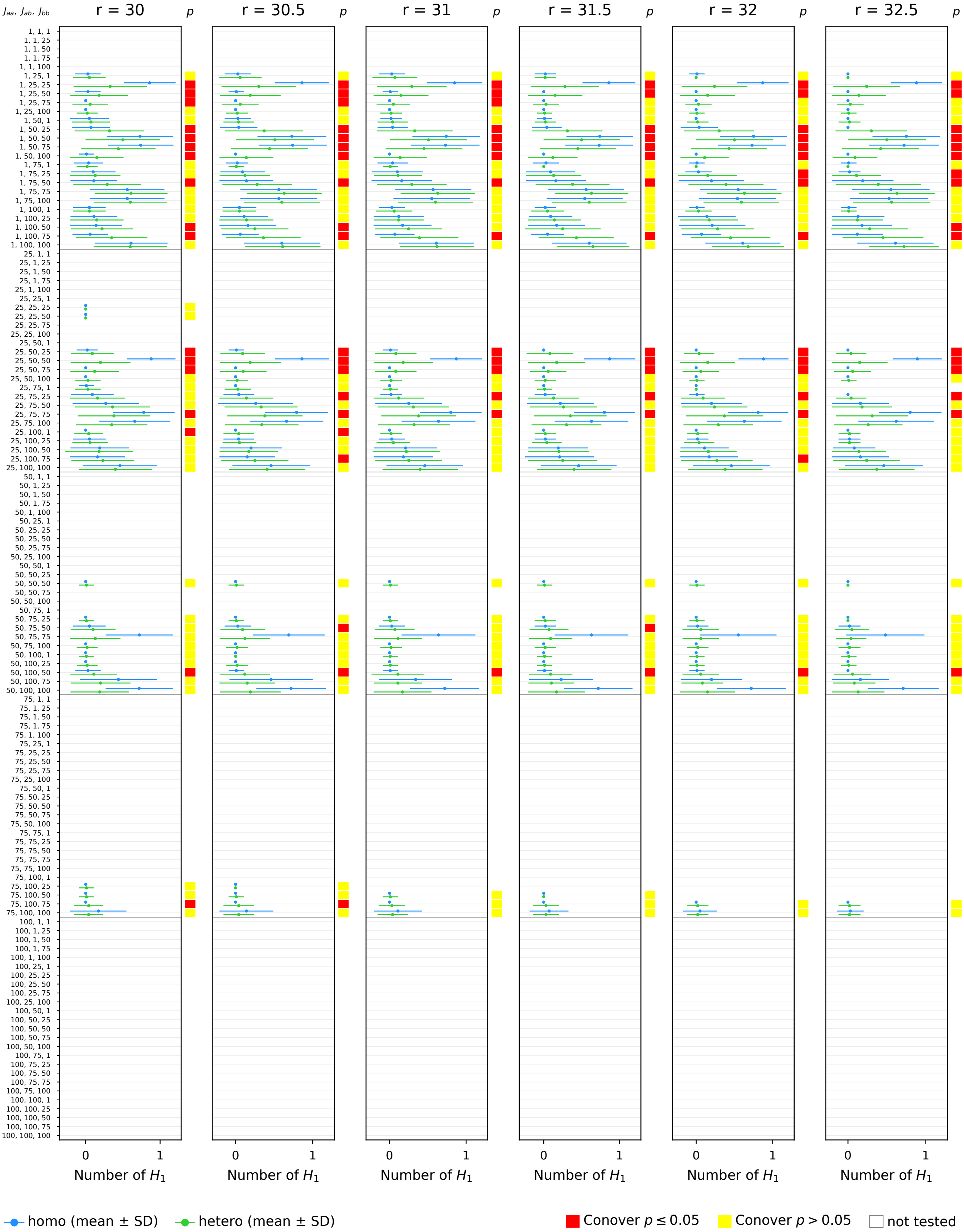

### Number of $H_1$ along radii, cell type B (page 12/15)

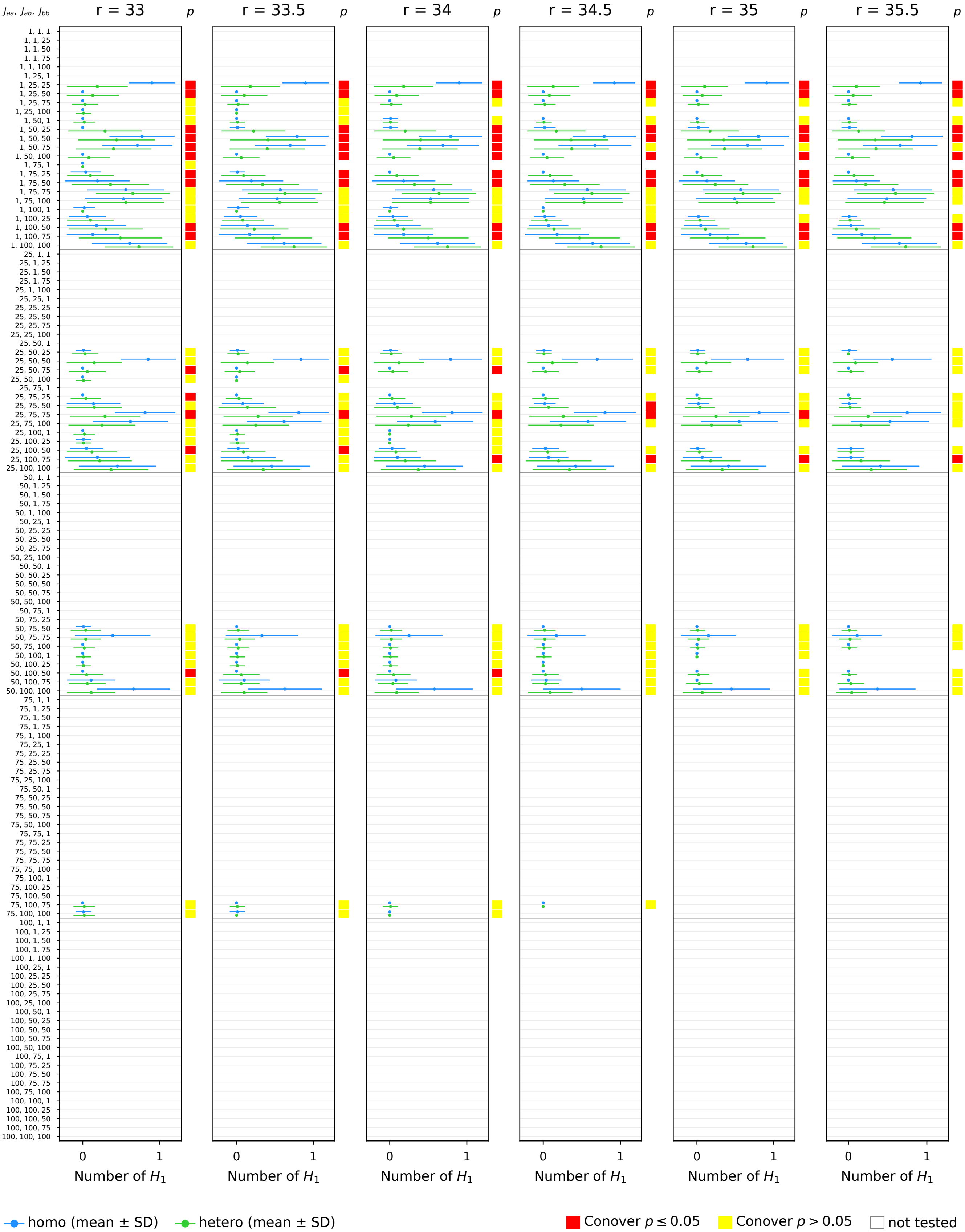

### Number of $H_1$ along radii, cell type B (page 13/15)

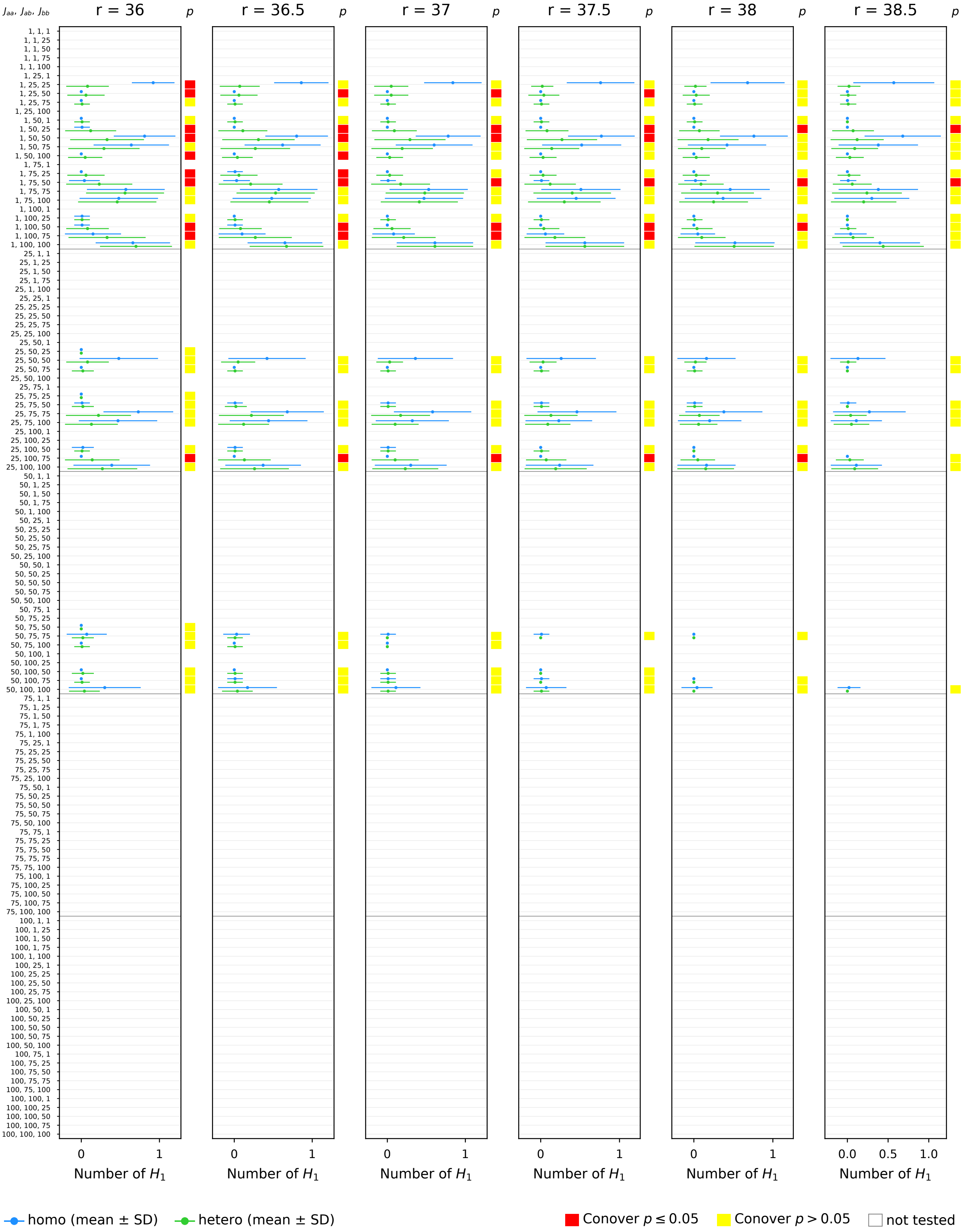

### Number of $H_1$ along radii, cell type B (page 14/15)

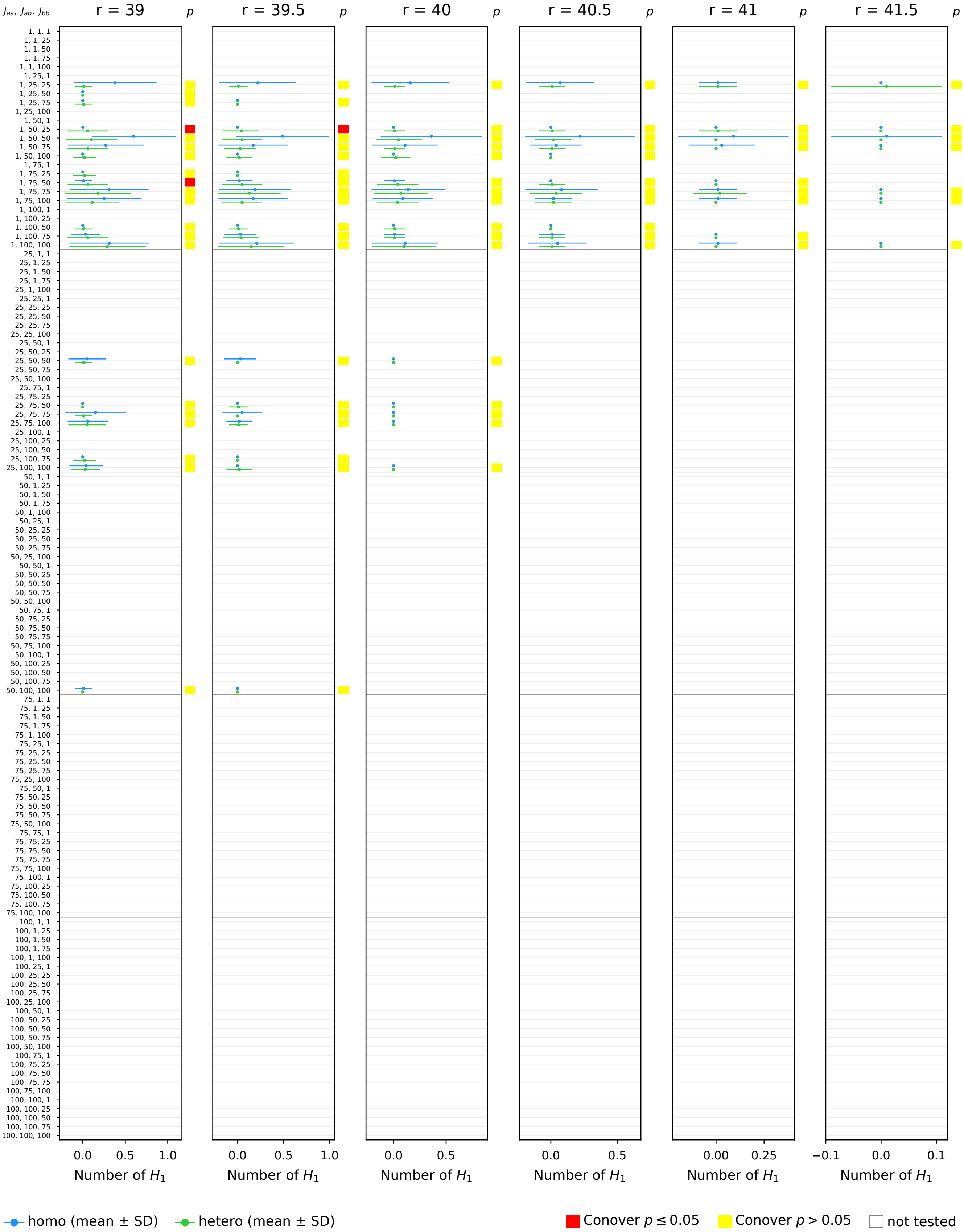

### Number of $H_1$ along radii, cell type B (page 15/15)

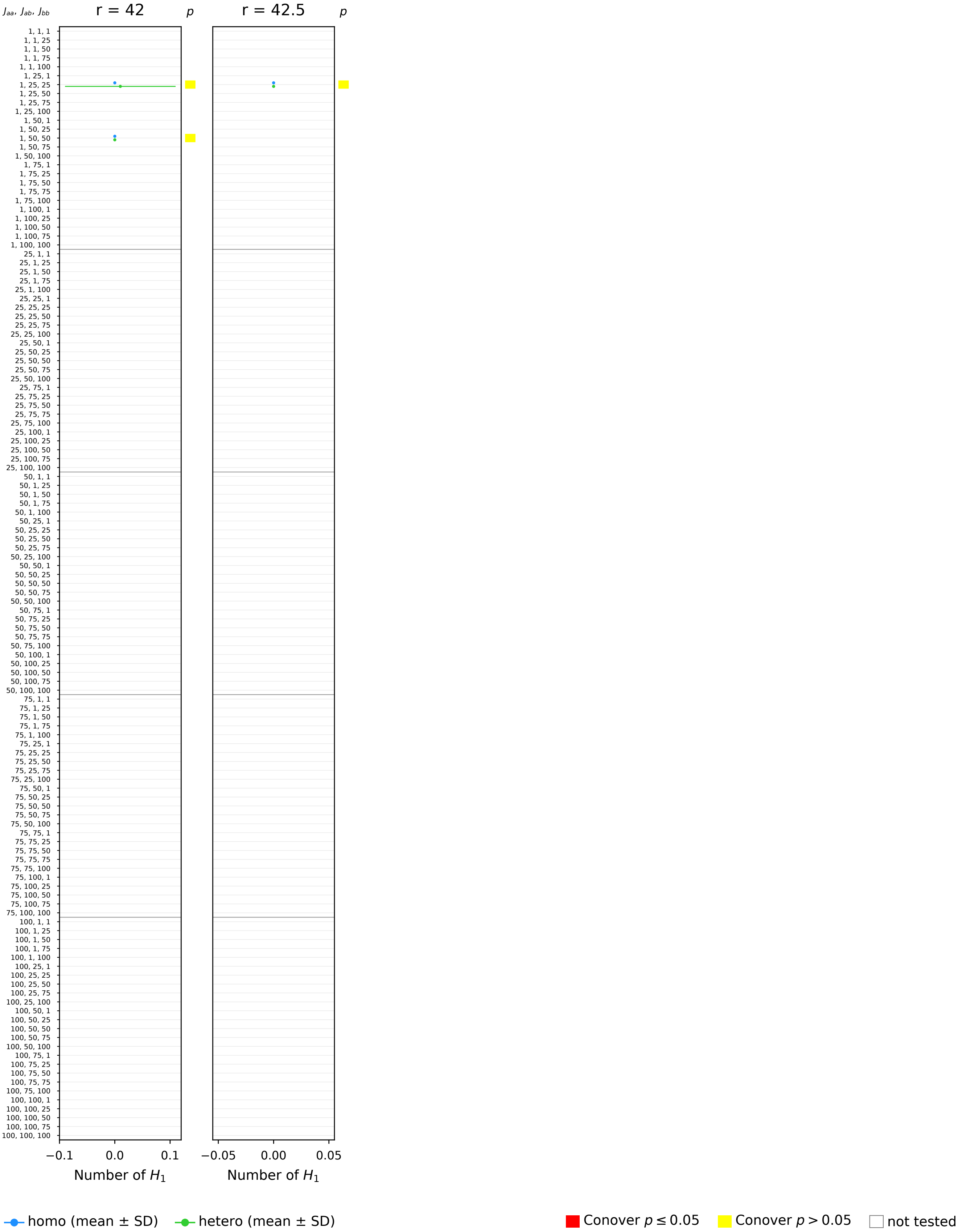

*Supplementary Figure S9.6: Dispersion in the number of H1 at all radii at same mean adhesion values for the B-cell aggregates*

Mean ± SD of the number of $H_1$ features in homogeneous (blue) and heterogeneous (green) aggregates at all filtration radii. Each plot corresponds to a single radius. The colored squares to the right of each plot indicate the p-value of the Conover test: red indicates $p \leq 0.05$, meaning that the dispersion in the number of $H_1$ features is larger on heterogeneous than on homogeneous aggregates; yellow indicates $p > 0.05$. Results in all plots are shown for the B-cell aggregate. Each row represents one of the 125 contact energy combinations, labelled by its contact energies $(J_{aa}, J_{ab}, J_{bb})$.

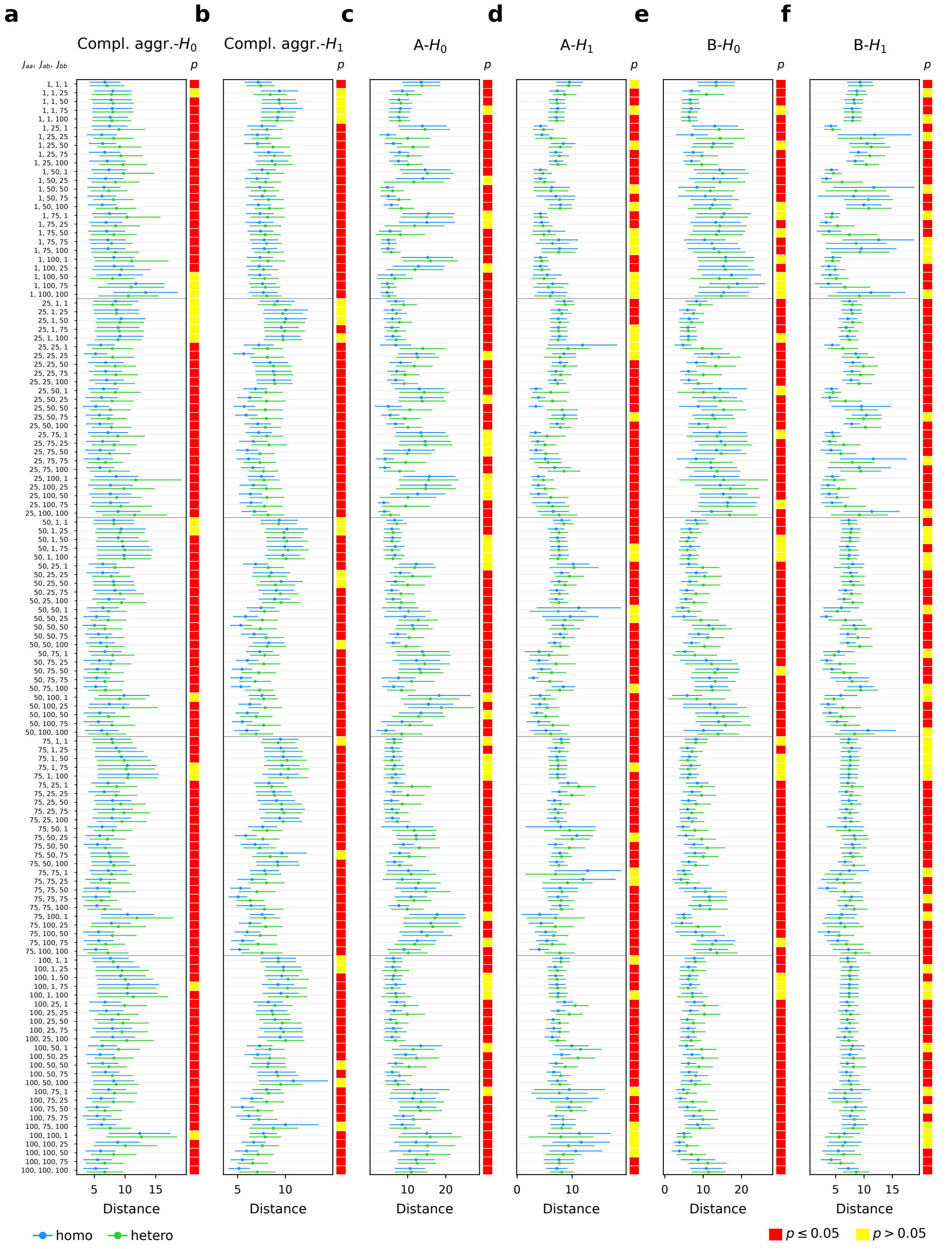



*Supplementary Figure S10: Parental to F1 pairwise Wasserstein Distances*

Mean ± SD of pairwise topological distances between parental and F1 patterns in homogeneous (blue) and heterogeneous (green) aggregates. The colored squares to the right of each panel indicate the p-value of the Mann–Whitney U test: red indicates $p \leq 0.05$, meaning that distances between parental and F1 patterns are significantly larger in heterogeneous than in homogeneous aggregates; yellow indicates $p > 0.05$. Each panel shows a unique combination of cell configuration (complete aggregate, the 32 A cells or the 32 B cells), and homology dimensions ($H_0$ and $H_1$; e.g. Complete aggregate, $H_0$).

### Differences in variance ratio ($F_1$/Parent) between hetero and homo, Complete aggregate, $H_0$ (page 1/3)

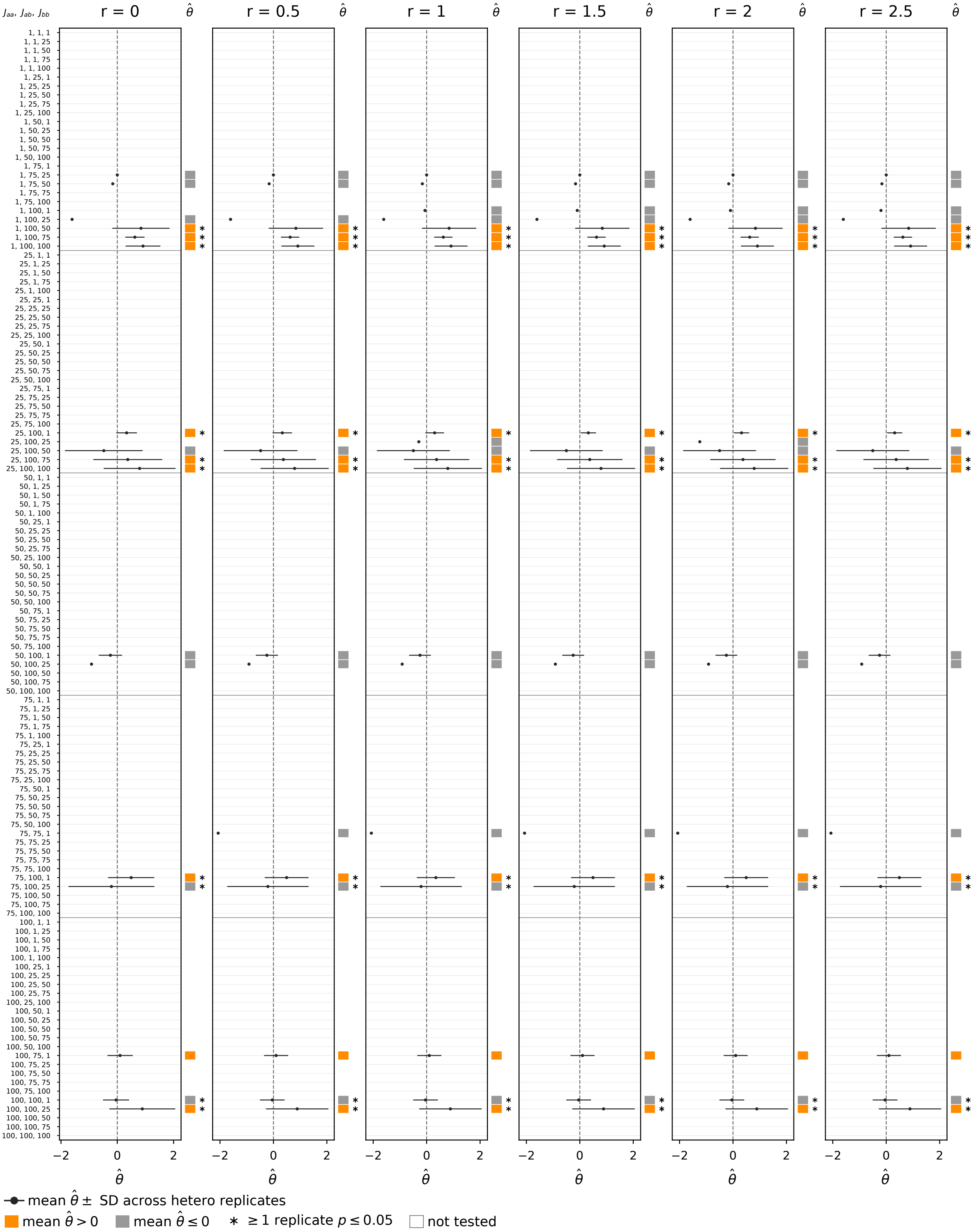

Differences in variance ratio ($F_1$/Parent) between hetero and homo, Complete aggregate, $H_0$ (page 2/3)

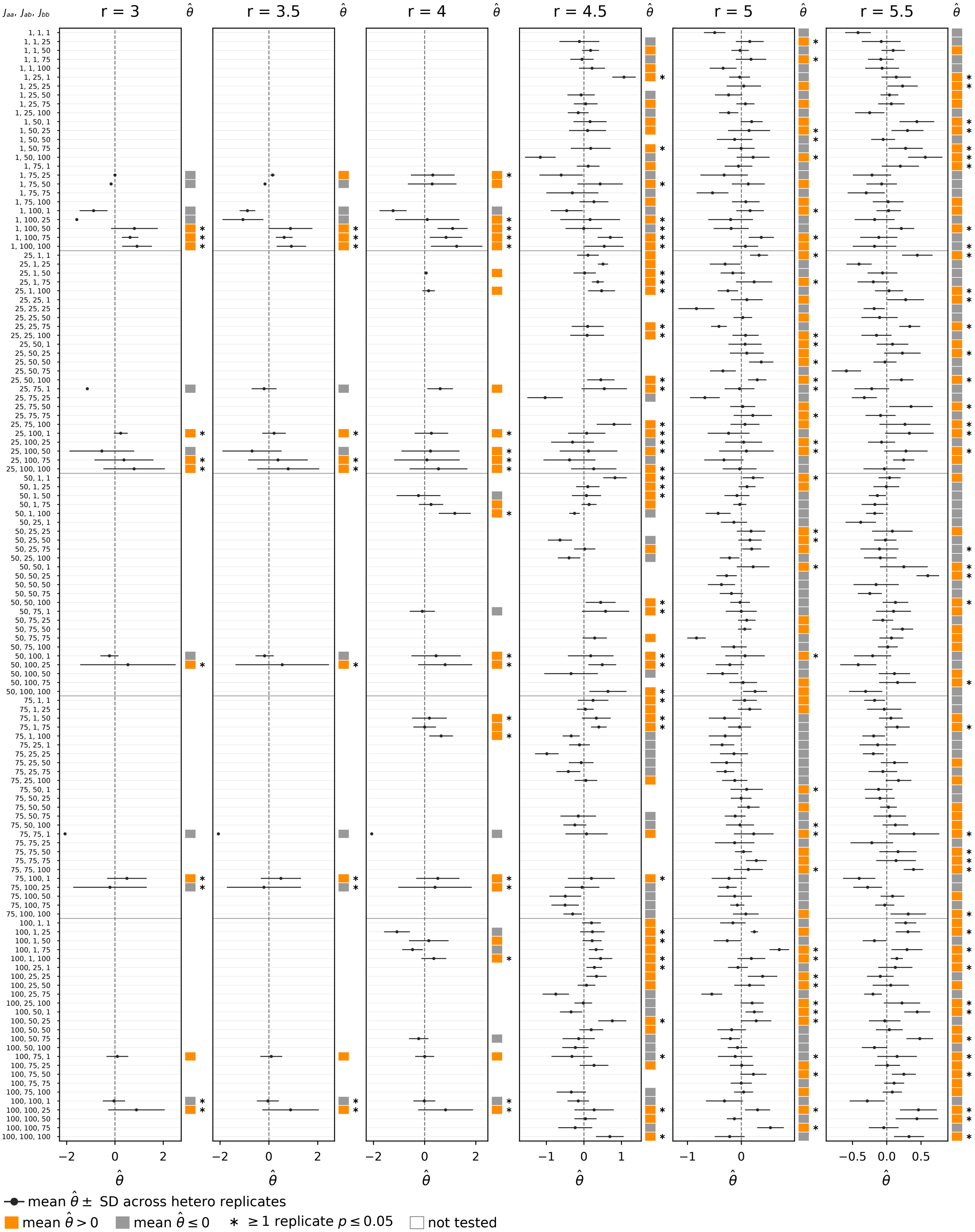

Differences in variance ratio ($F_1$/Parent) between hetero and homo, Complete aggregate, $H_0$ (page 3/3)

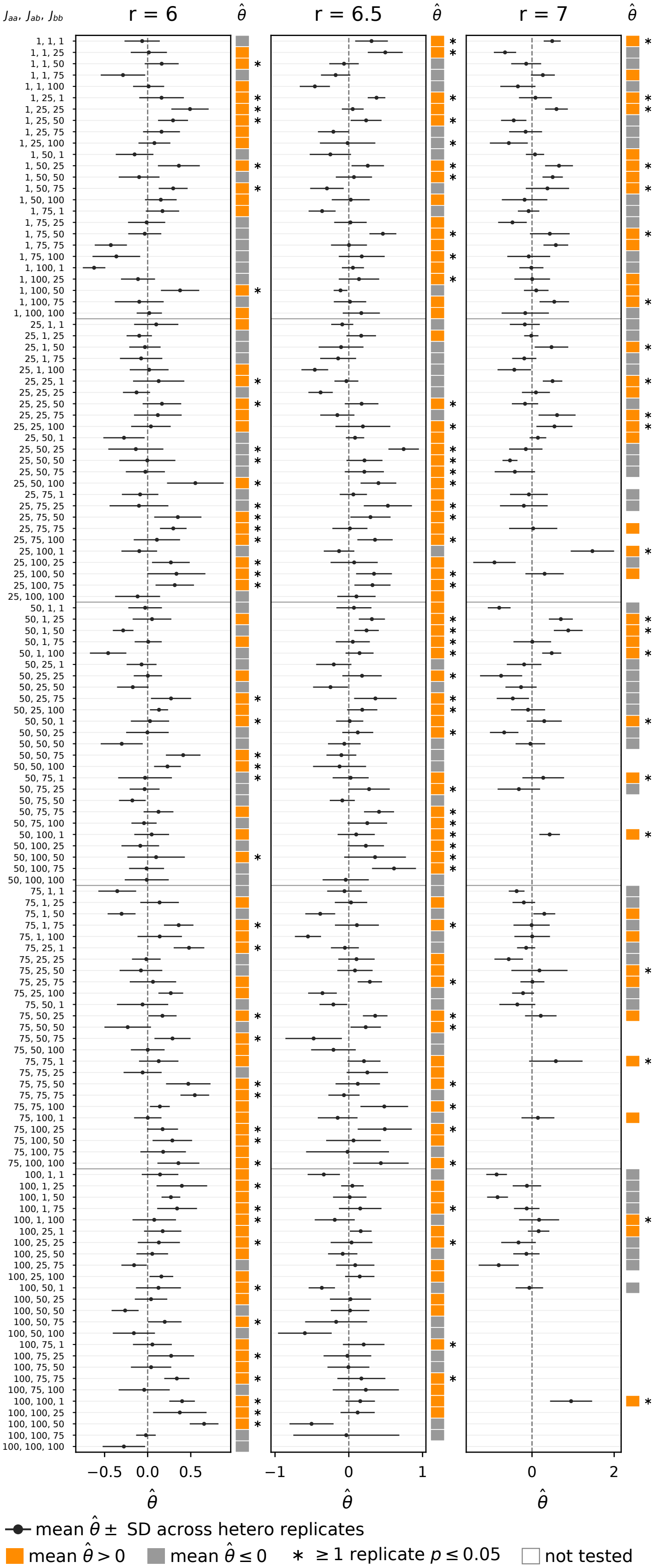

#### *Supplementary Figure S11.1: Differences in parental to F1 variance ratio of the number of H0 between homogeneous and heterogeneous complete aggregates at all radii*

Mean ± SD of differences between heterogeneous and homogeneous conditions in the F1-to-parental variance ratio of the number of $H_0$ features at all radii. Results are shown for the complete aggregate. Each plot corresponds to a single radius. The difference is measured using the test statistic $\hat{\theta}$ (see Methods), which represents the difference in the log-ratios of F1-to-parental variances between heterogeneous and homogeneous conditions. Values of $\hat{\theta} > 0$ indicate that variance increases more from parents to F1 in heterogeneous than in homogeneous aggregates. Mean ± SD are computed across the ten heterogeneous replicates. The dashed line marks $\hat{\theta} = 0$. Orange boxes on the right of the panel show the cases where mean $\hat{\theta} > 0$. White boxes mark groups that were not tested because the number of features was constant or nearly so. Asterisks mark the cases in which at least one test of the ten replicates was statistically significant ($p \leq 0.05$). Each row is one of the 125 contact energy combinations, labelled by its contact energies ($J_{aa}, J_{ab}, J_{bb}$).

### Differences in variance ratio ($F_1$/Parent) between hetero and homo, Complete aggregate, $H_1$ (page 1/2)

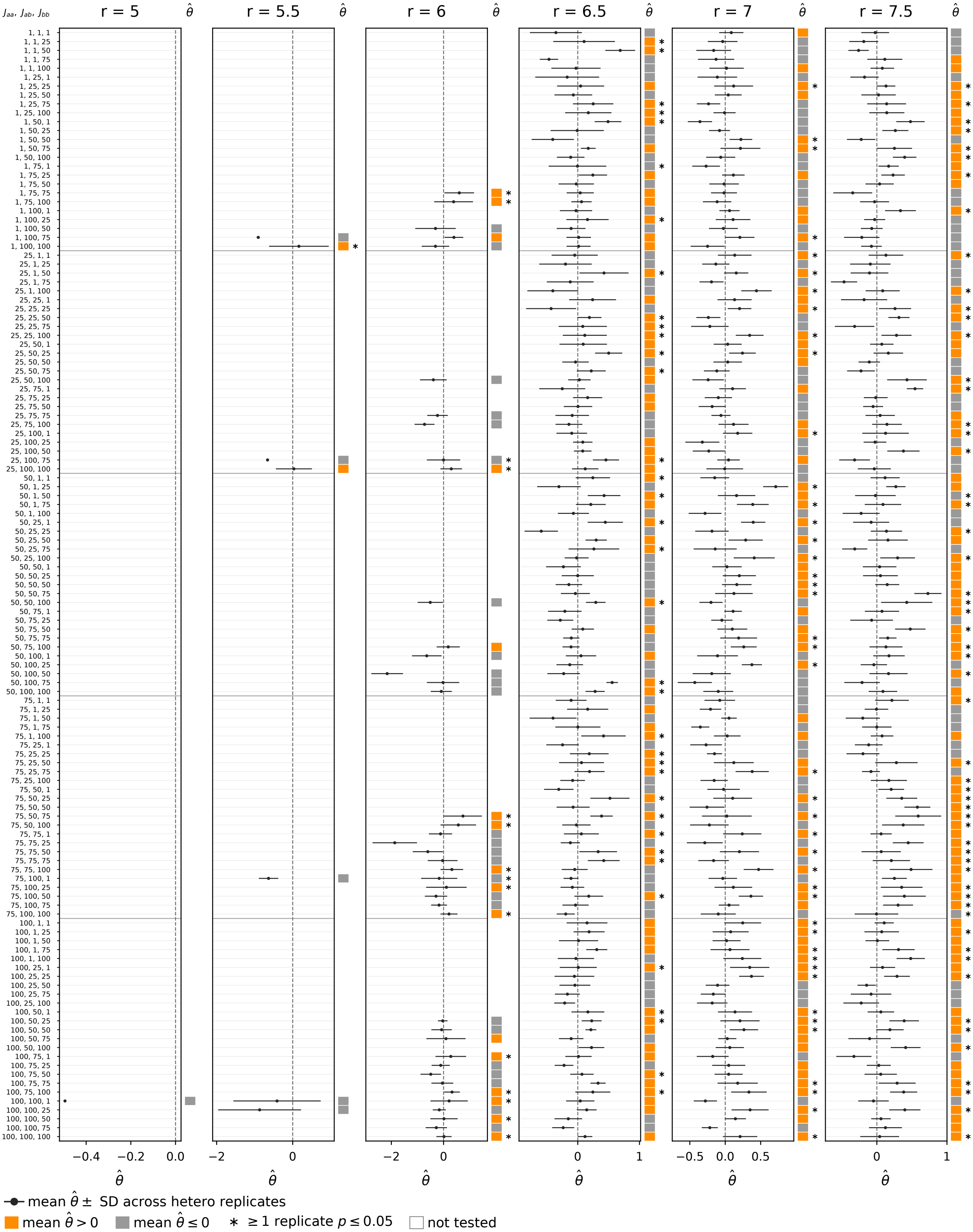

Differences in variance ratio ($F_1$/Parent) between hetero and homo, Complete aggregate, $H_1$ (page 2/2)

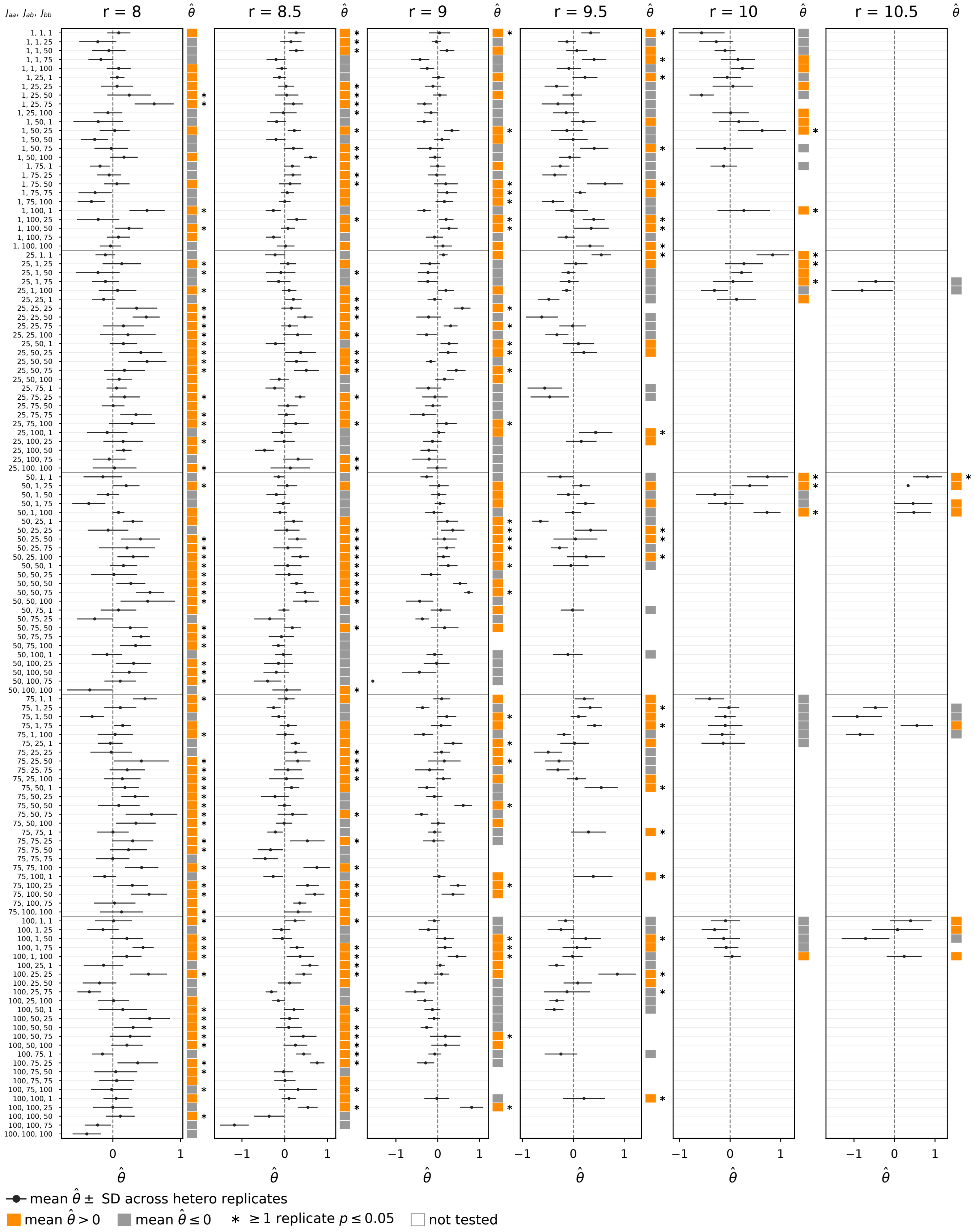

<u>*Supplementary Figure S11.2: Differences in parental to F1 variance ratio of the number of H1 between homogeneous and heterogeneous complete aggregates at all radii*</u>

Mean ± SD of differences between heterogeneous and homogeneous conditions in the F1-to-parental variance ratio of the number of $H_1$ features at all radii. Results are shown for the complete aggregate. Each plot corresponds to a single radius. The difference is measured using the test statistic $\hat{\theta}$ (see Methods), which represents the difference in the log-ratios of F1-to-parental variances between heterogeneous and homogeneous conditions. Values of $\hat{\theta} > 0$ indicate that variance increases more from parents to F1 in heterogeneous than in homogeneous aggregates. Mean ± SD are computed across the ten heterogeneous replicates. The dashed line marks $\hat{\theta} = 0$. Orange boxes on the right of the panel show the cases where mean $\hat{\theta} > 0$. White boxes mark groups that were not tested because the number of features was constant or nearly so. Asterisks mark the cases in which at least one test of the ten replicates was statistically significant ($p \leq 0.05$). Each row is one of the 125 contact energy combinations, labelled by its contact energies $(J_{aa}, J_{ab}, J_{bb})$.

### Differences in variance ratio ($F_1$/Parent) between hetero and homo, cell type A, $H_0$ (page 1/11)

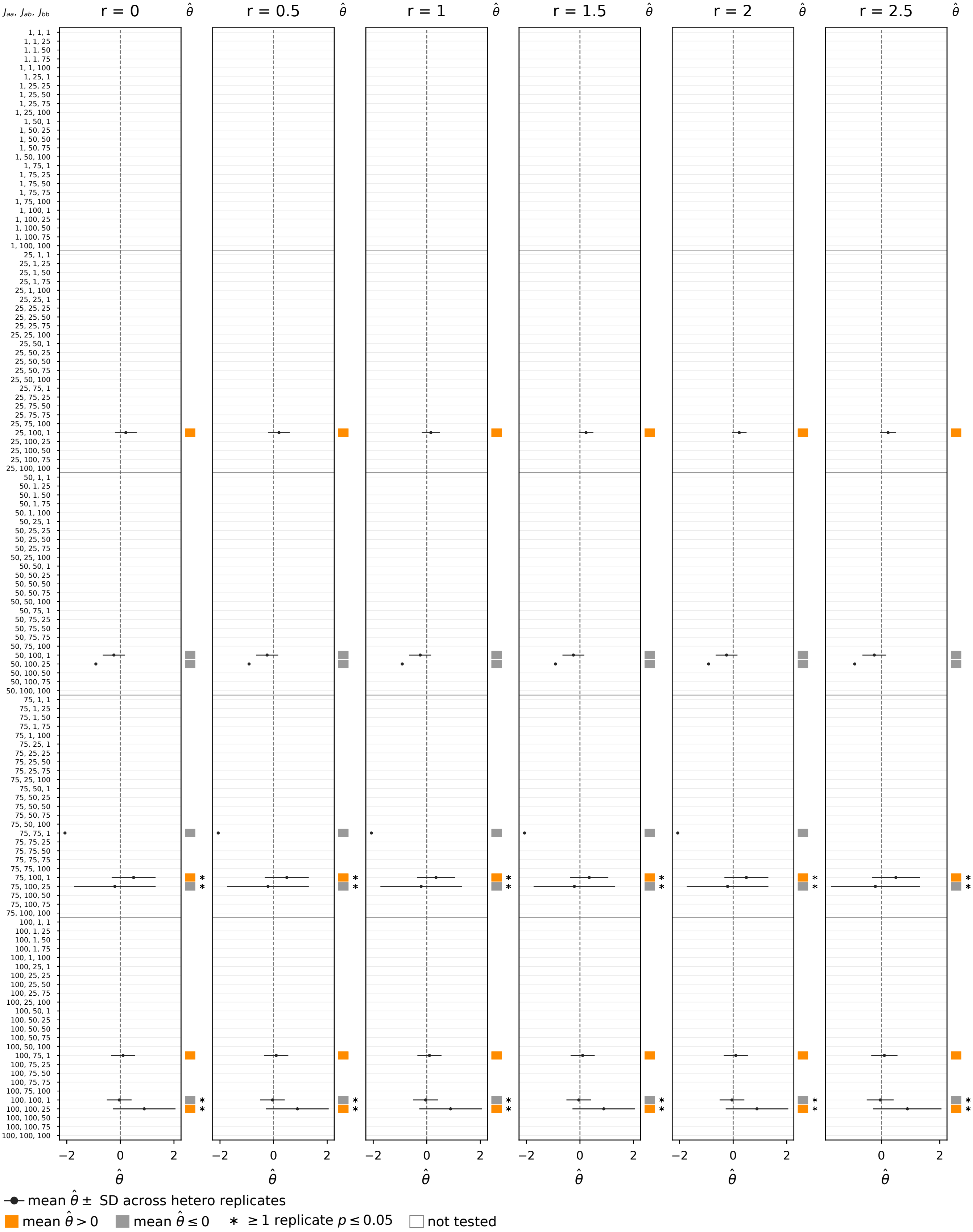

### Differences in variance ratio ($F_1$/Parent) between hetero and homo, cell type A, $H_0$ (page 2/11)

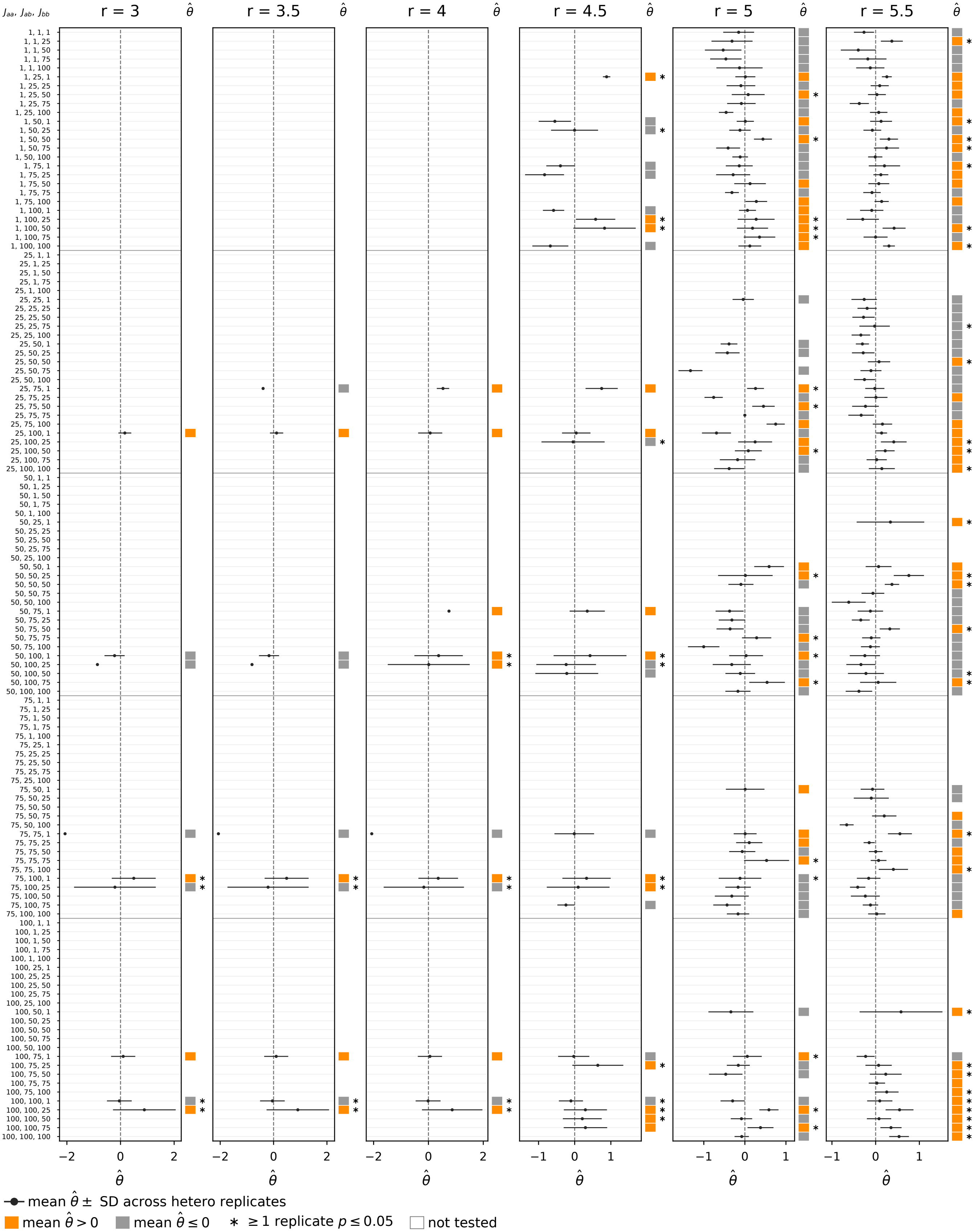

### Differences in variance ratio ($F_1$/Parent) between hetero and homo, cell type A, $H_0$ (page 3/11)

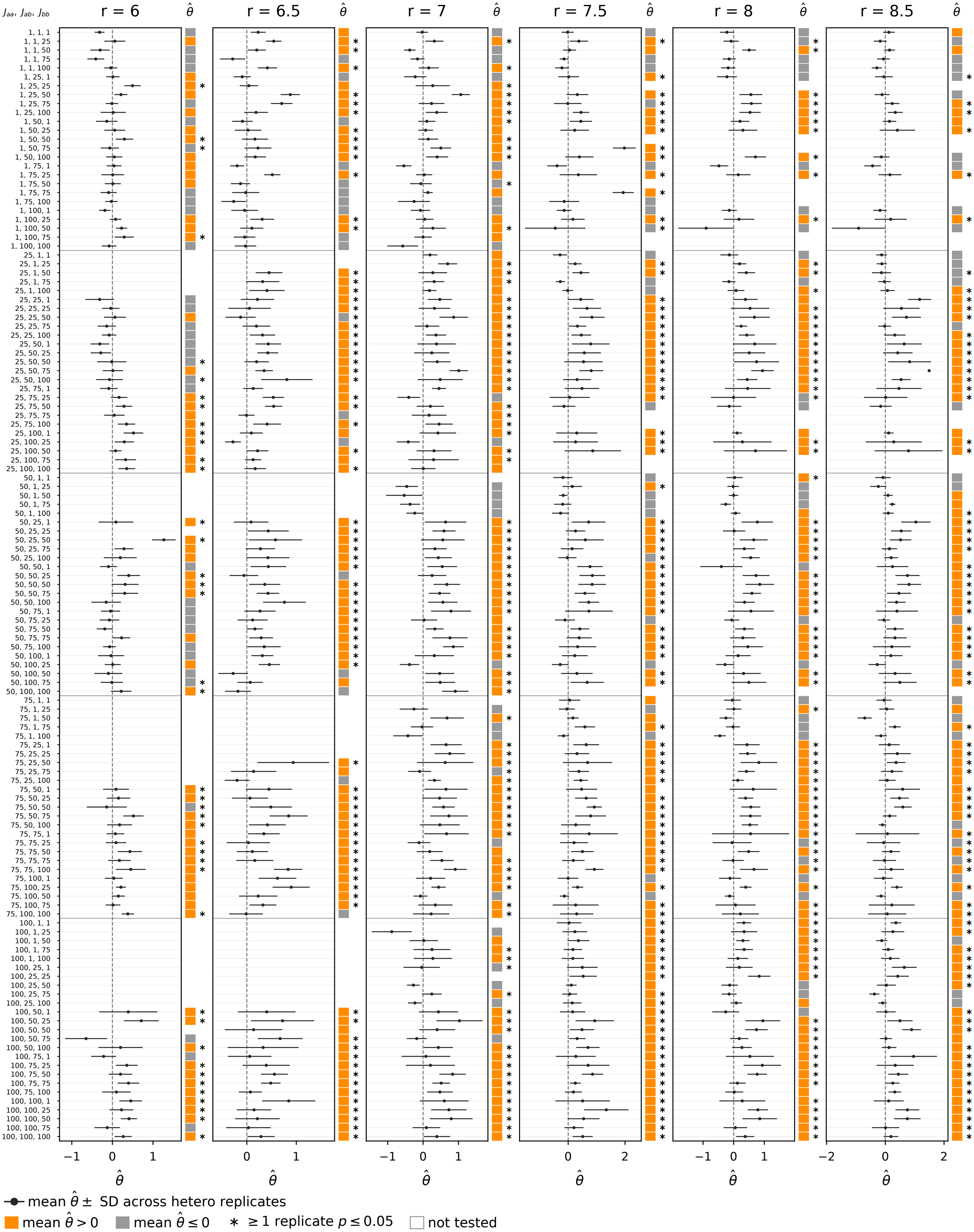

Differences in variance ratio ($F_1$/Parent) between hetero and homo, cell type A, $H_0$ (page 4/11)

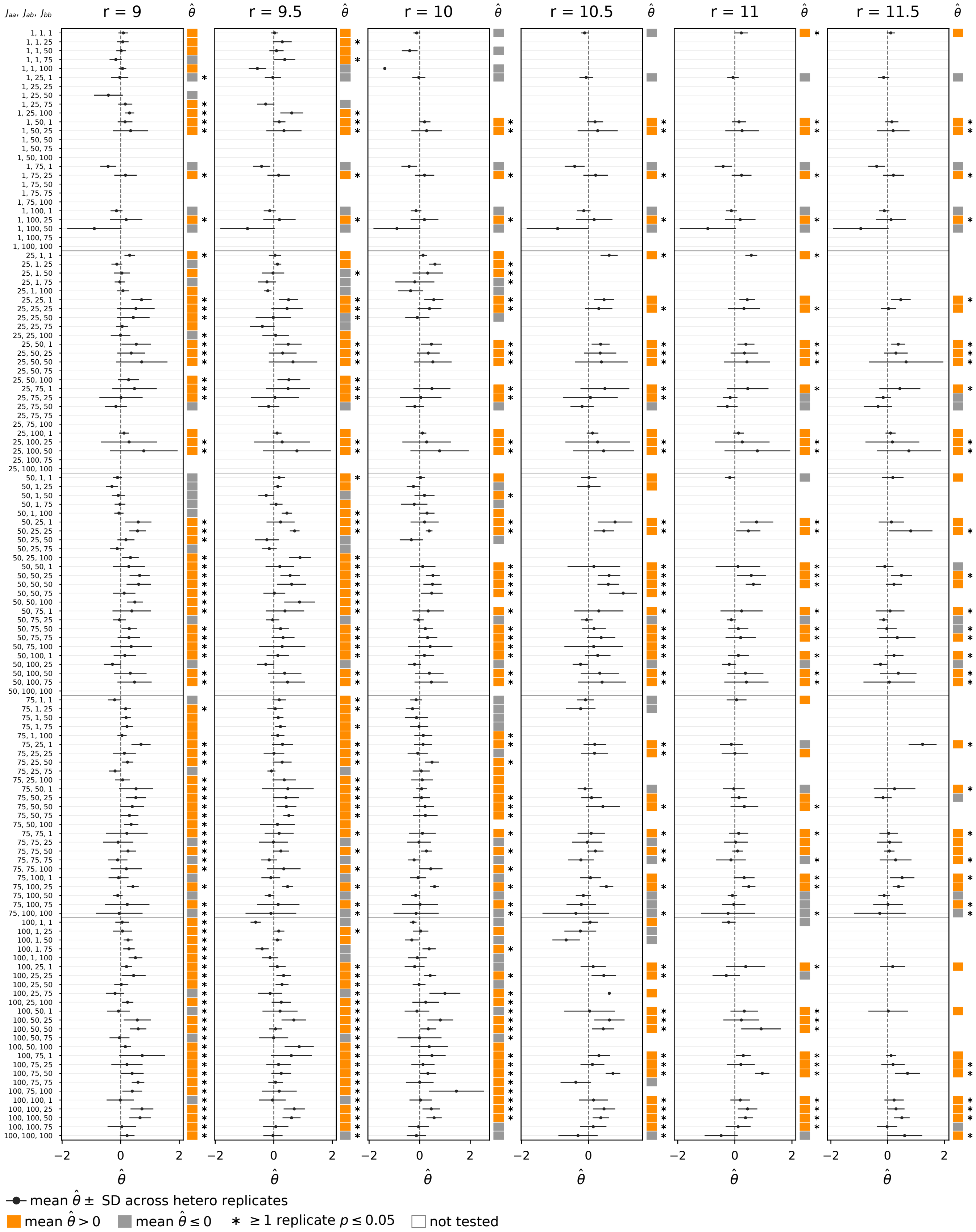

### Differences in variance ratio ($F_1$/Parent) between hetero and homo, cell type A, $H_0$ (page 5/11)

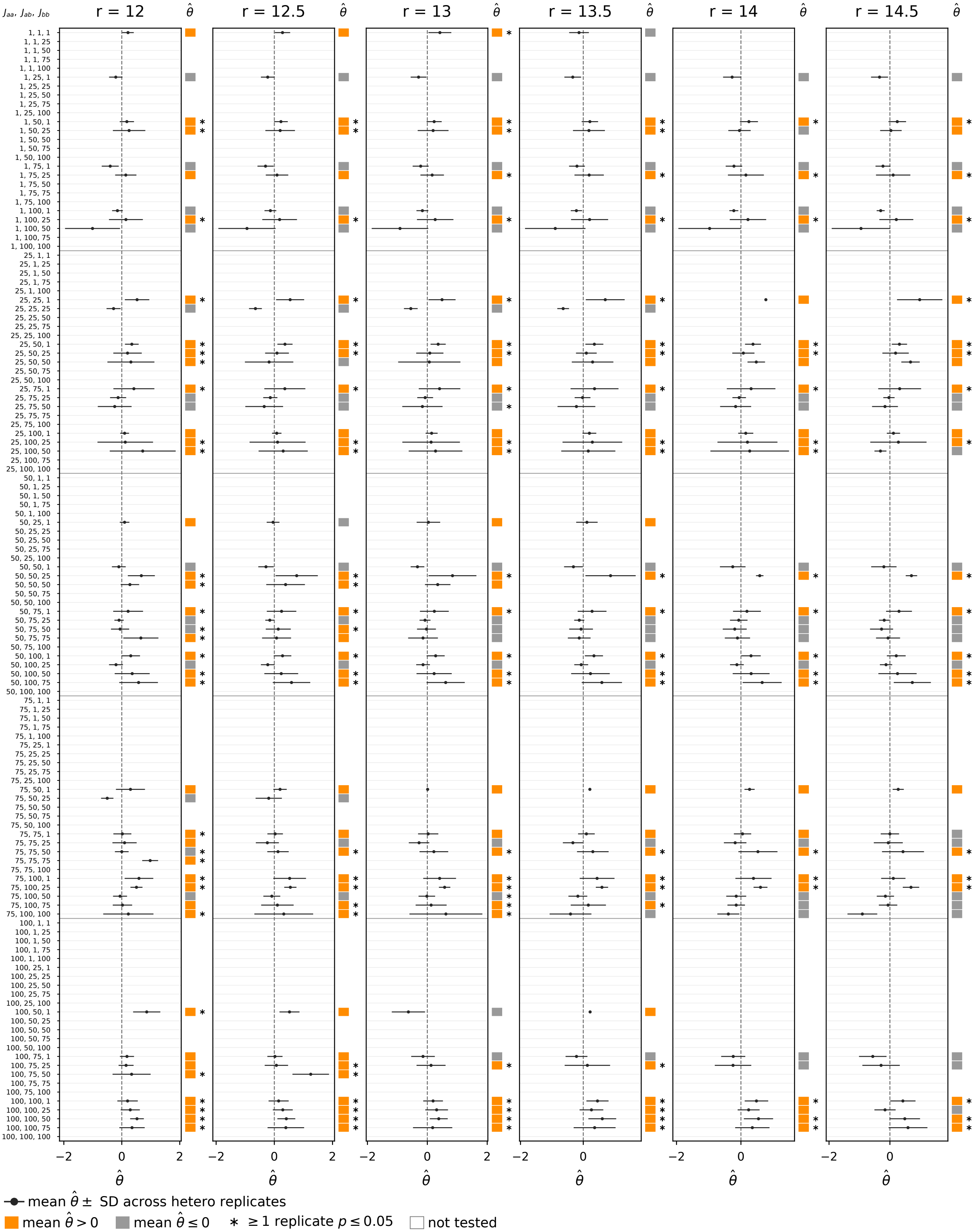

Differences in variance ratio ($F_1$/Parent) between hetero and homo, cell type A, $H_0$ (page 6/11)

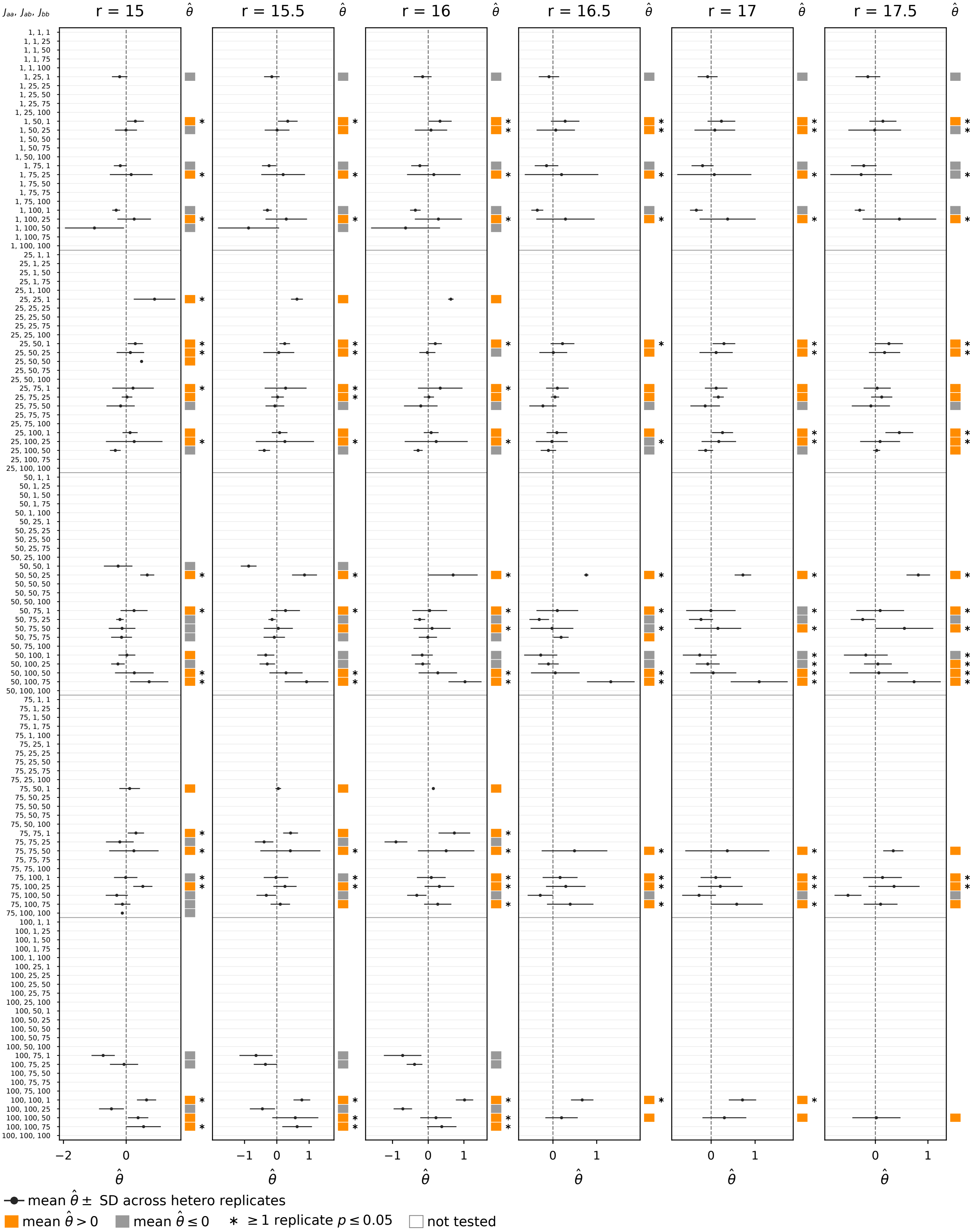

### Differences in variance ratio ($F_1$/Parent) between hetero and homo, cell type A, $H_0$ (page 7/11)

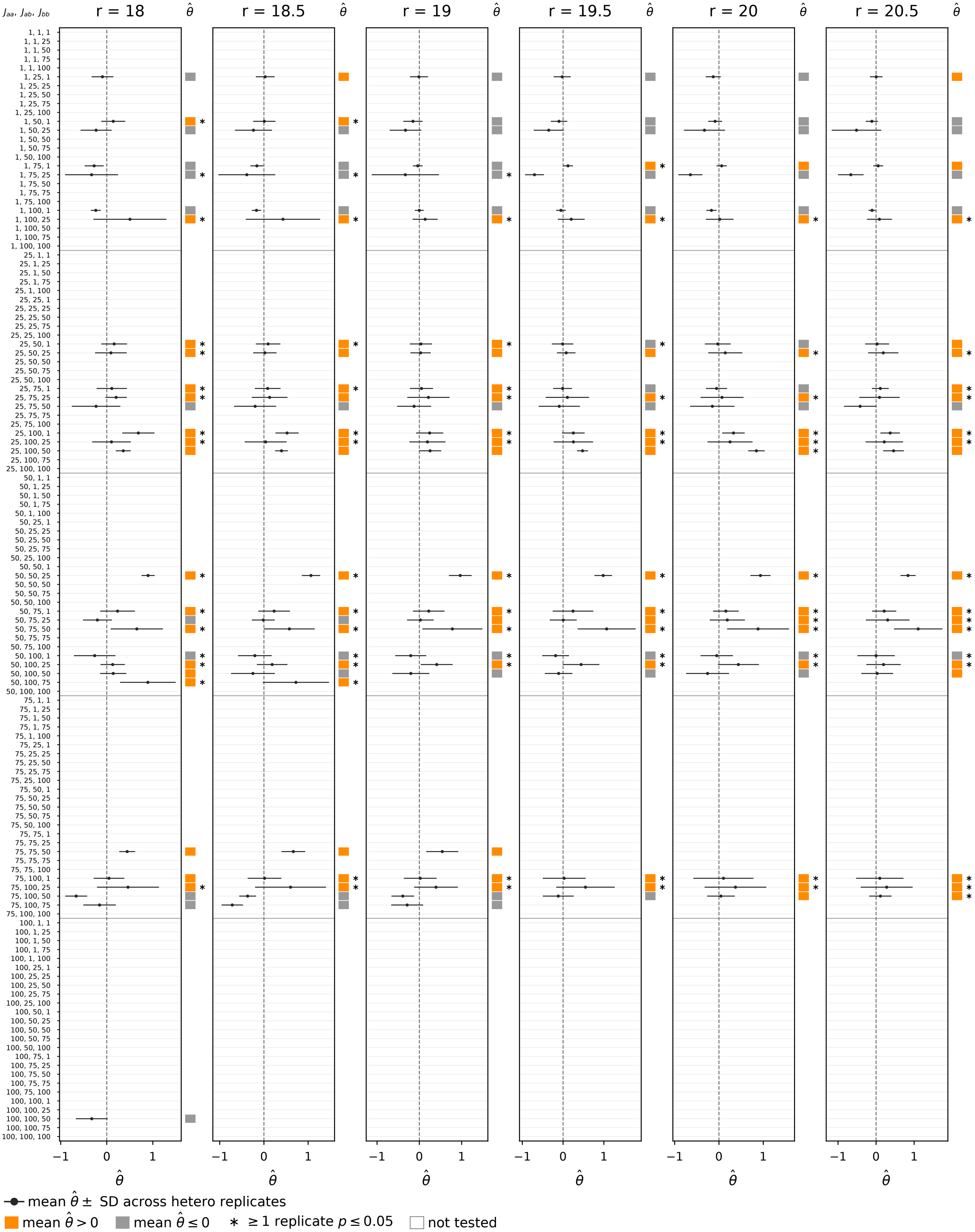

### Differences in variance ratio ($F_1$/Parent) between hetero and homo, cell type A, $H_0$ (page 8/11)

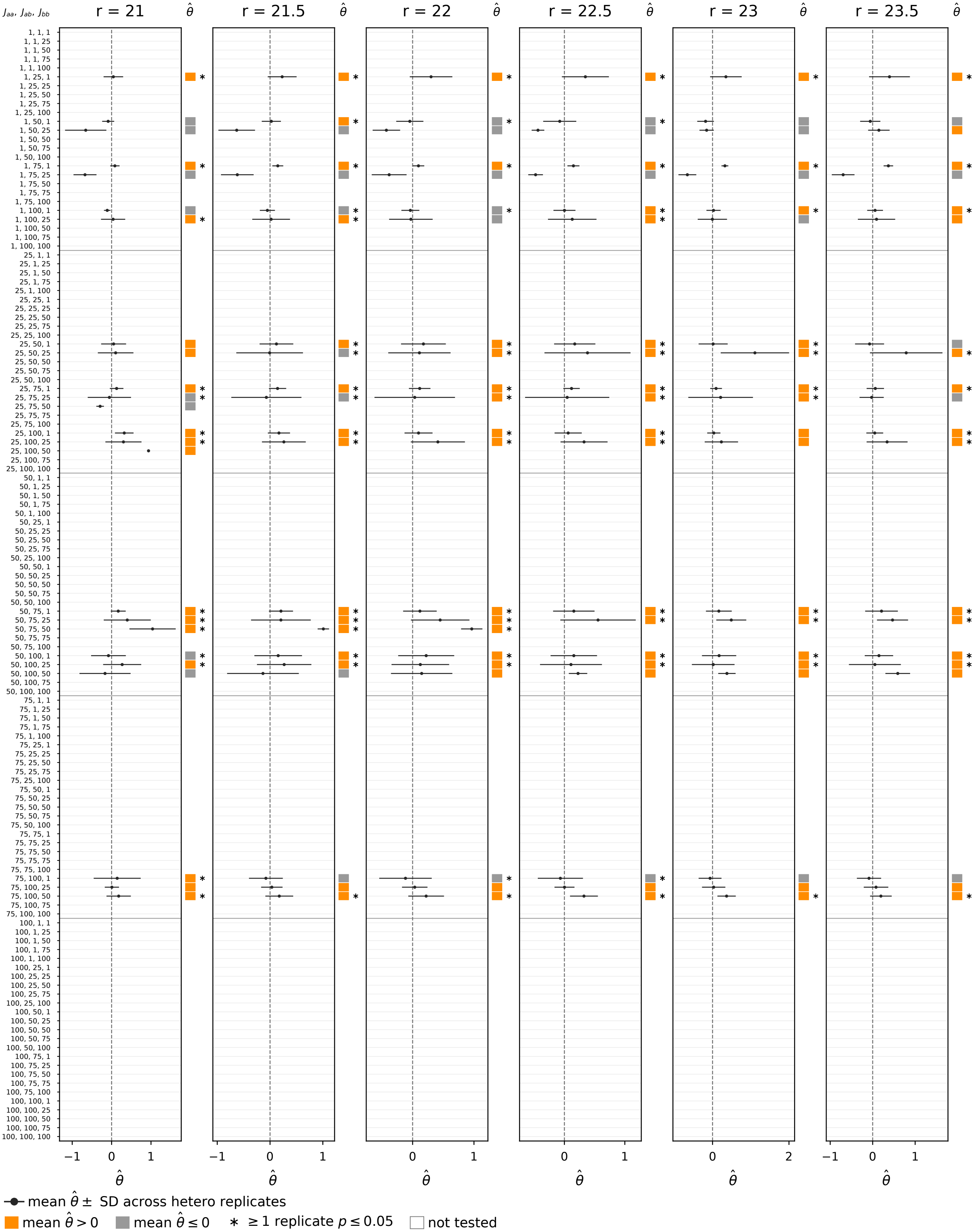

Differences in variance ratio ($F_1$/Parent) between hetero and homo, cell type A, $H_0$ (page 9/11)

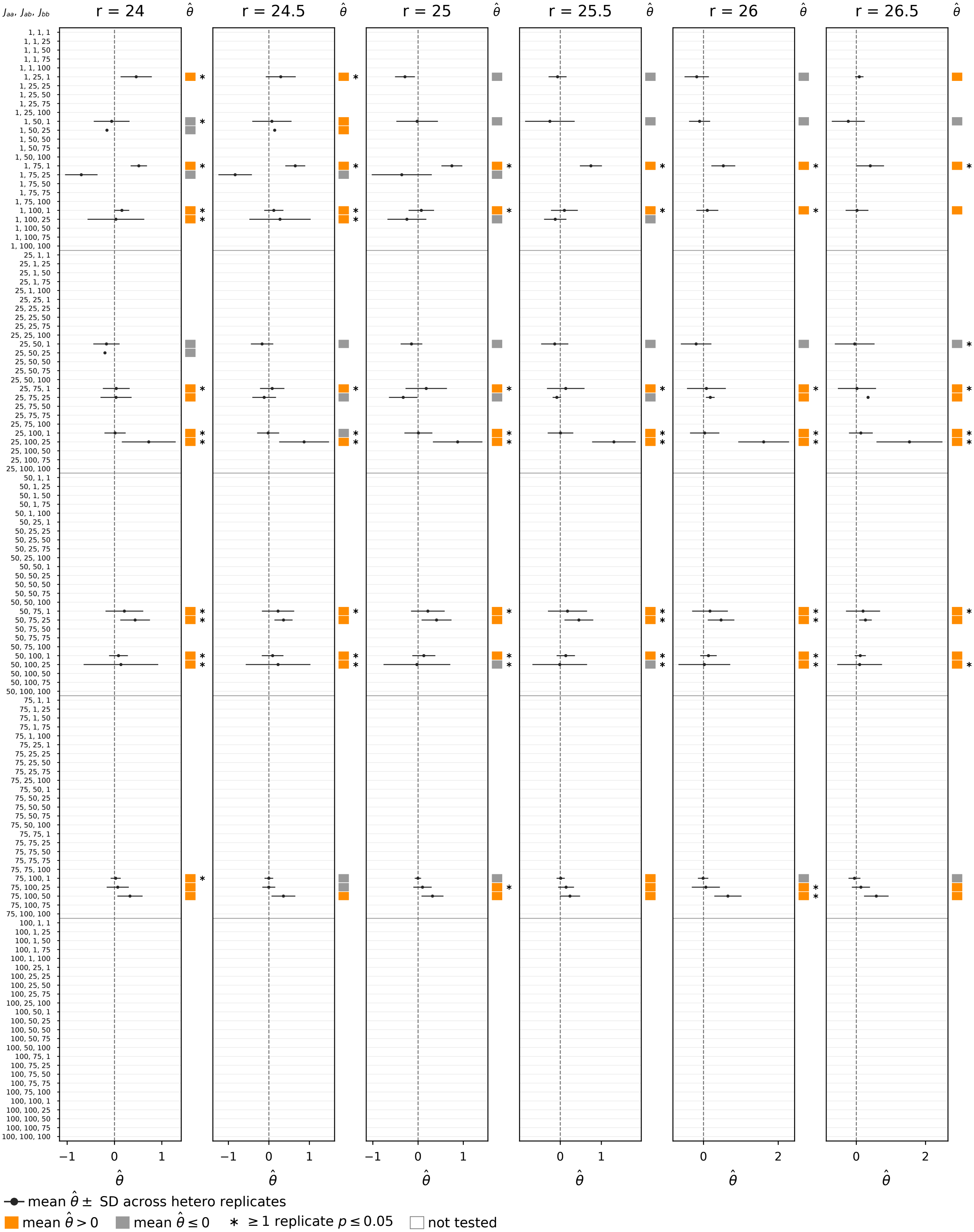

### Differences in variance ratio ($F_1$/Parent) between hetero and homo, cell type A, $H_0$ (page 10/11)

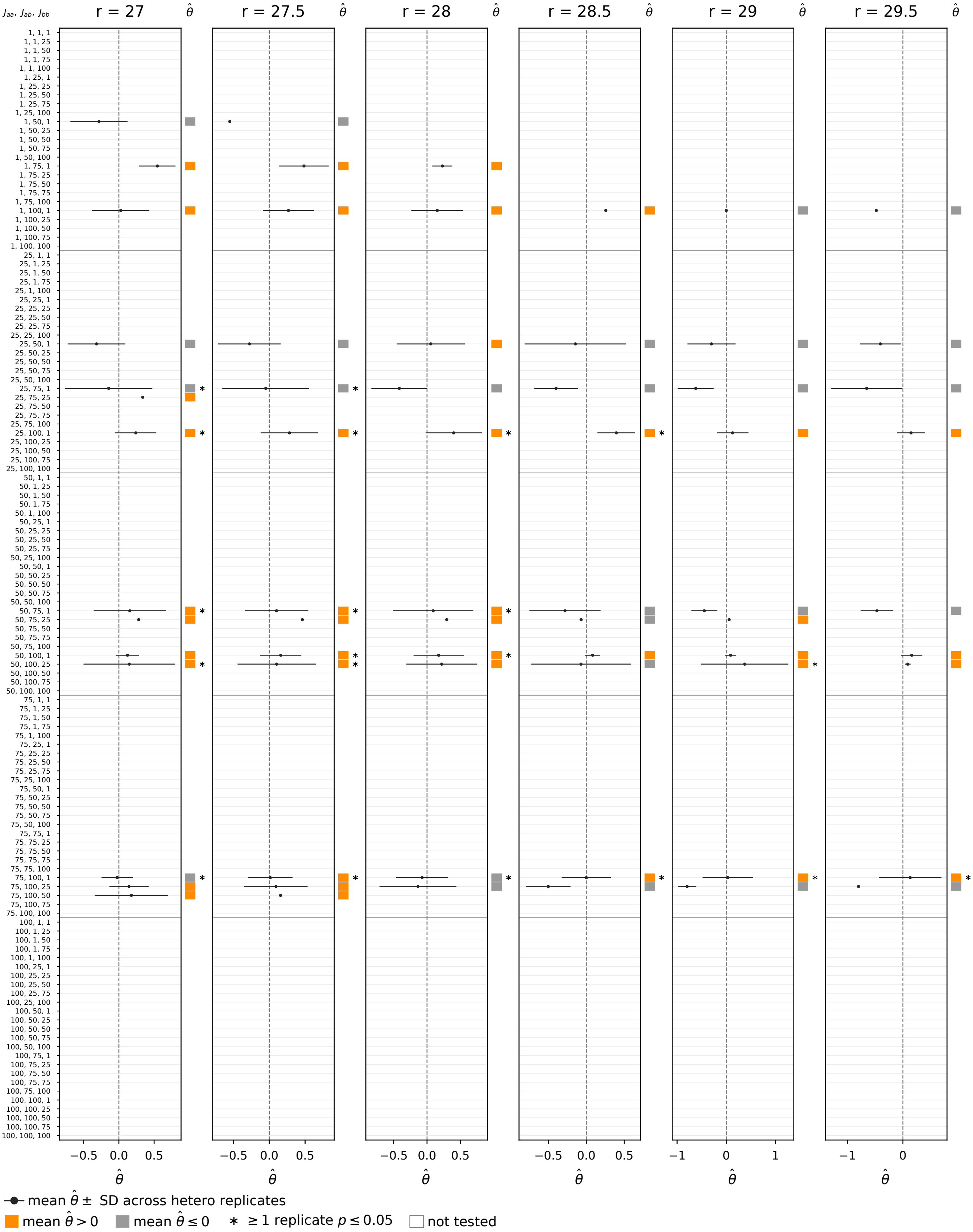

Differences in variance ratio ($F_1$/Parent) between hetero and homo, cell type A, $H_0$ (page 11/11)

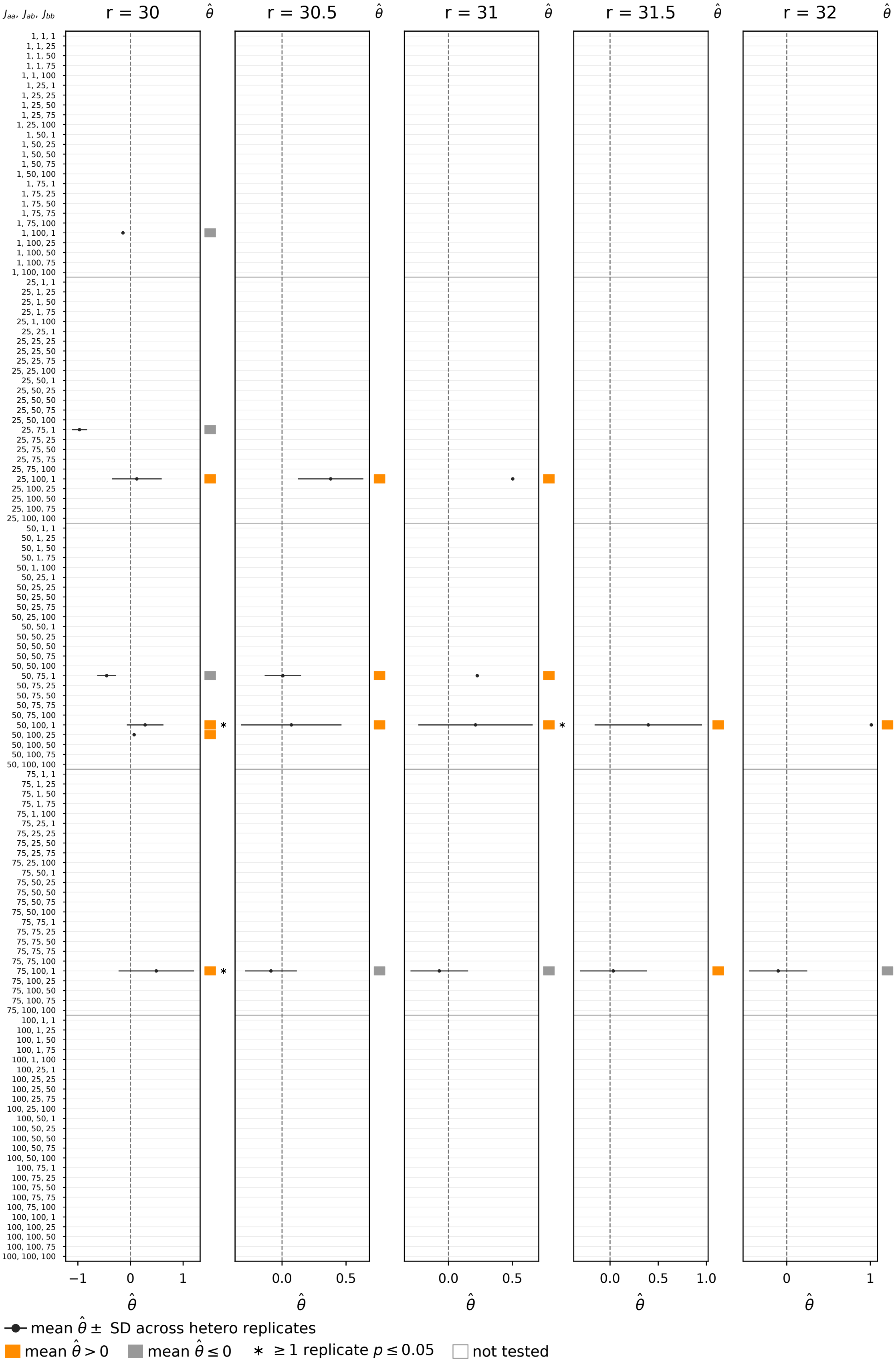

*<u>Supplementary Figure S11.3: Differences in parental to F1 variance ratio of the number of H0 between homogeneous and heterogeneous A-cell aggregates at all radii</u>*

Mean ± SD of differences between heterogeneous and homogeneous conditions in the F1-to-parental variance ratio of the number of $H_0$ features at all radii. Results are shown for the A-cell aggregates. Each plot corresponds to a single radius. The difference is measured using the test statistic $\hat{\theta}$ (see Methods), which represents the difference in the log-ratios of F1-to-parental variances between heterogeneous and homogeneous conditions. Values of $\hat{\theta} > 0$ indicate that variance increases more from parents to F1 in heterogeneous than in homogeneous aggregates. Mean ± SD are computed across the ten heterogeneous replicates. The dashed line marks $\hat{\theta} = 0$. Orange boxes on the right of the panel show the cases where mean $\hat{\theta} > 0$. White boxes mark groups that were not tested because the number of features was constant or nearly so. Asterisks mark the cases in which at least one test of the ten replicates was statistically significant ($p \leq 0.05$). Each row is one of the 125 contact energy combinations, labelled by its contact energies ($J_{aa}, J_{ab}, J_{bb}$).

### Differences in variance ratio ($F_1$/Parent) between hetero and homo, cell type A, $H_1$ (page 1/12)

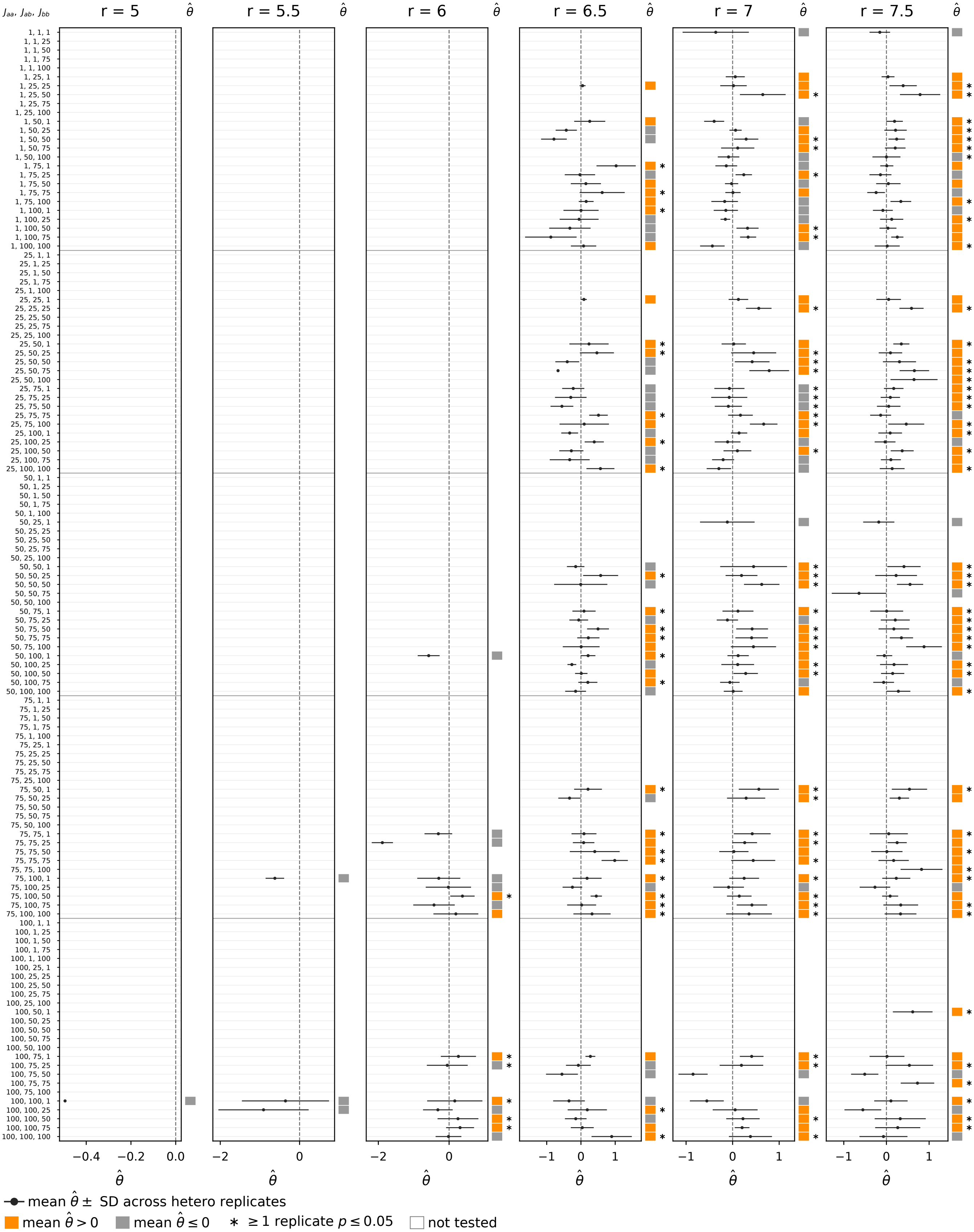

Differences in variance ratio ($F_1$/Parent) between hetero and homo, cell type A, $H_1$ (page 2/12)

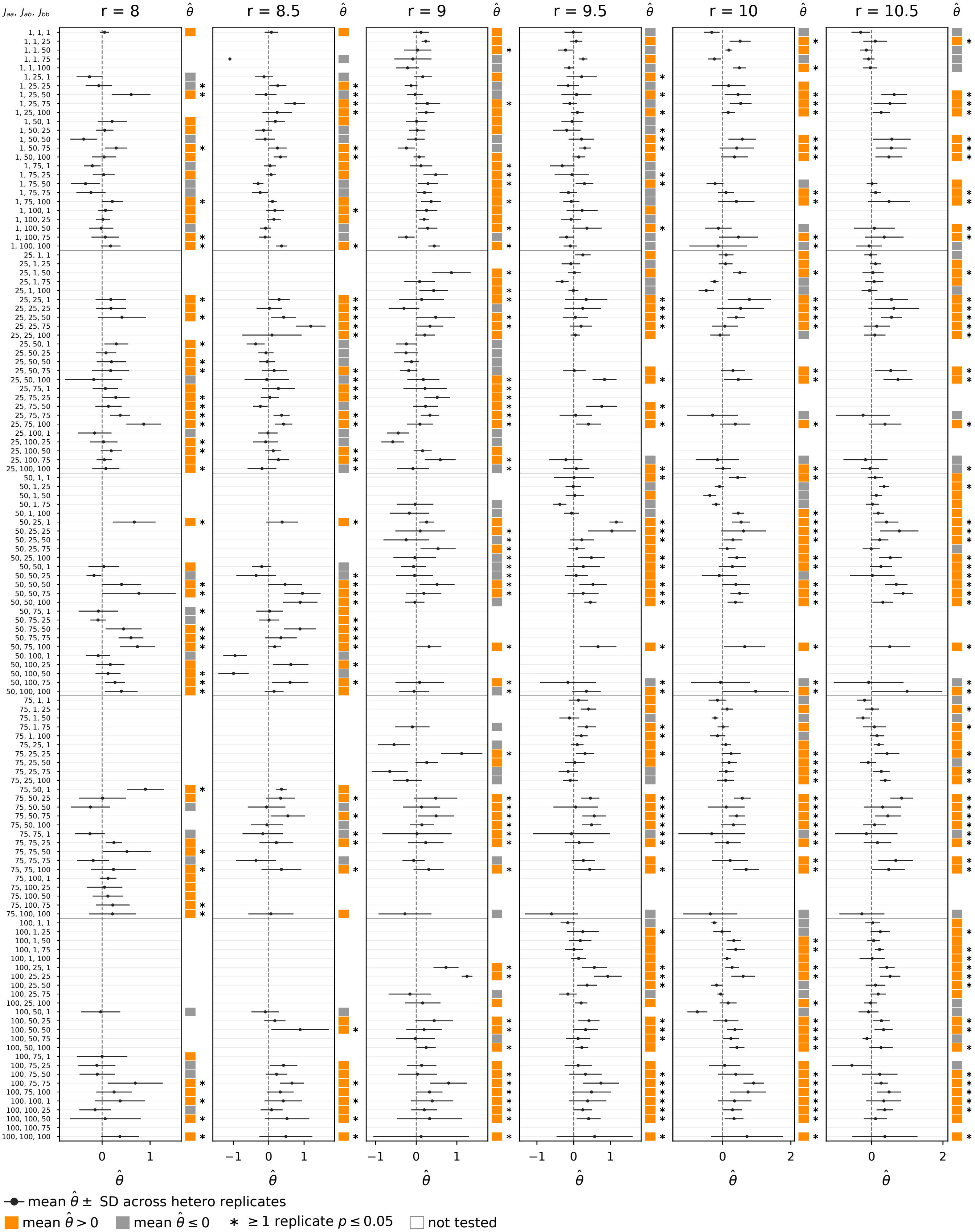

### Differences in variance ratio ($F_1$/Parent) between hetero and homo, cell type A, $H_1$ (page 3/12)

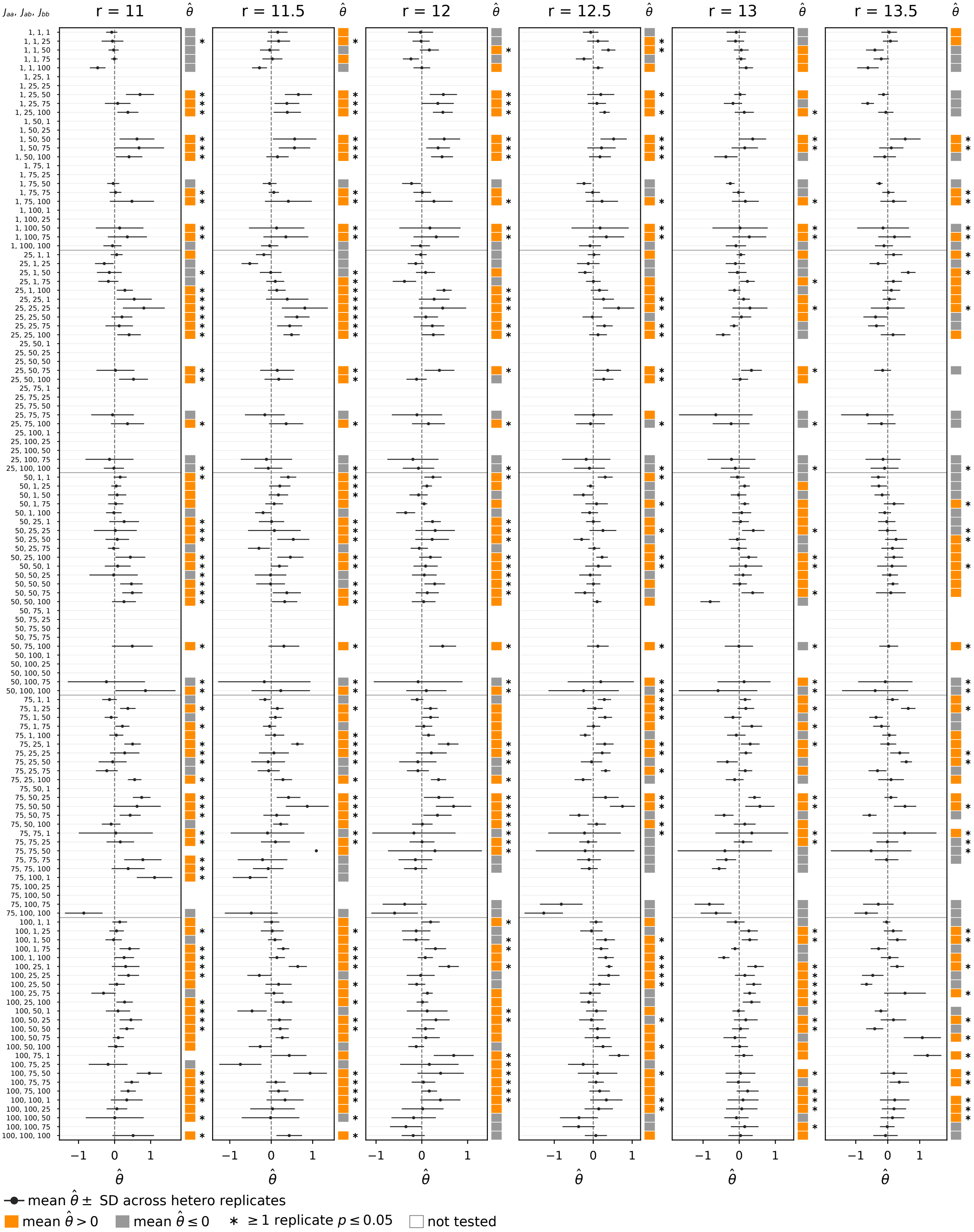

### Differences in variance ratio ($F_1$/Parent) between hetero and homo, cell type A, $H_1$ (page 4/12)

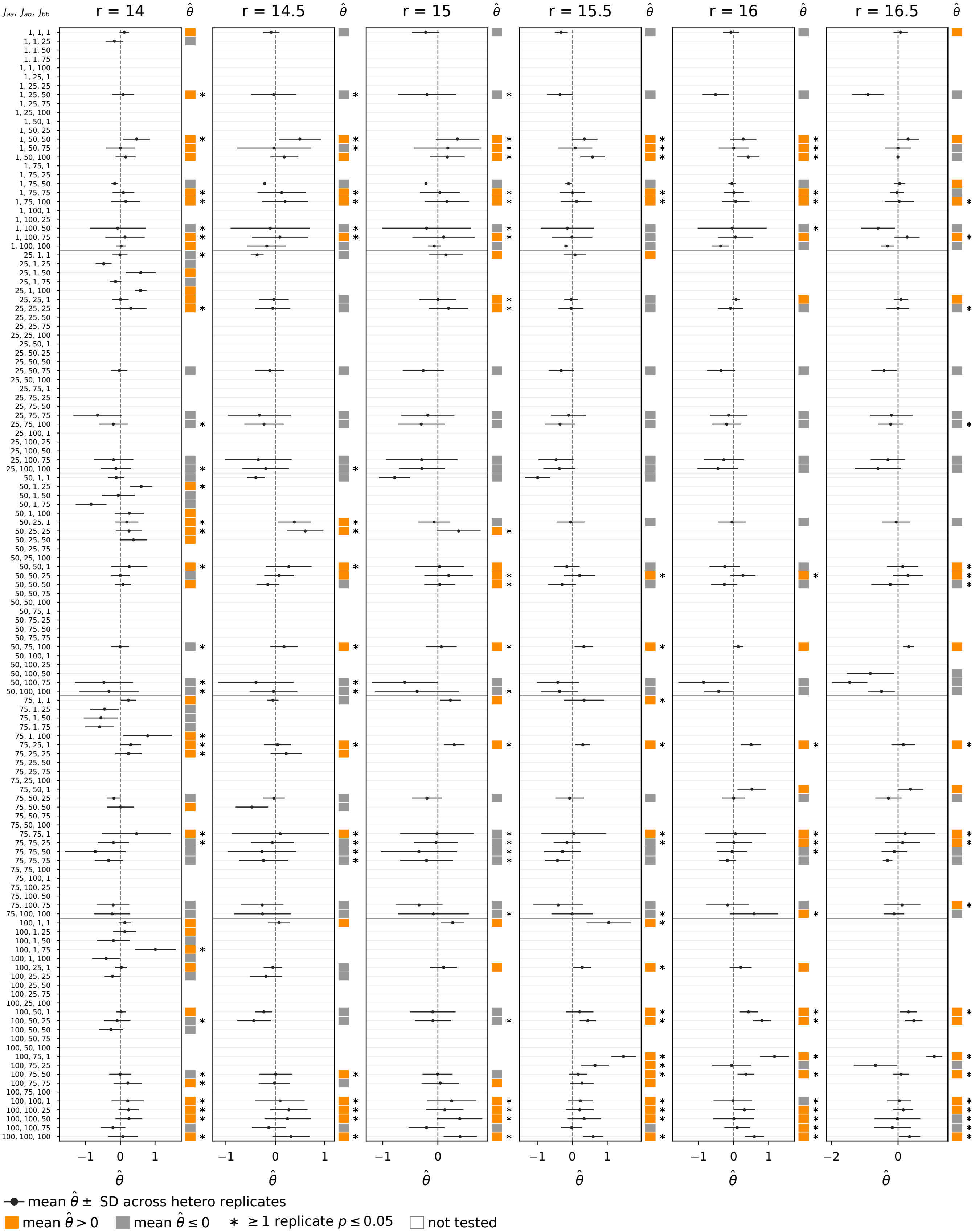

### Differences in variance ratio ($F_1$/Parent) between hetero and homo, cell type A, $H_1$ (page 5/12)

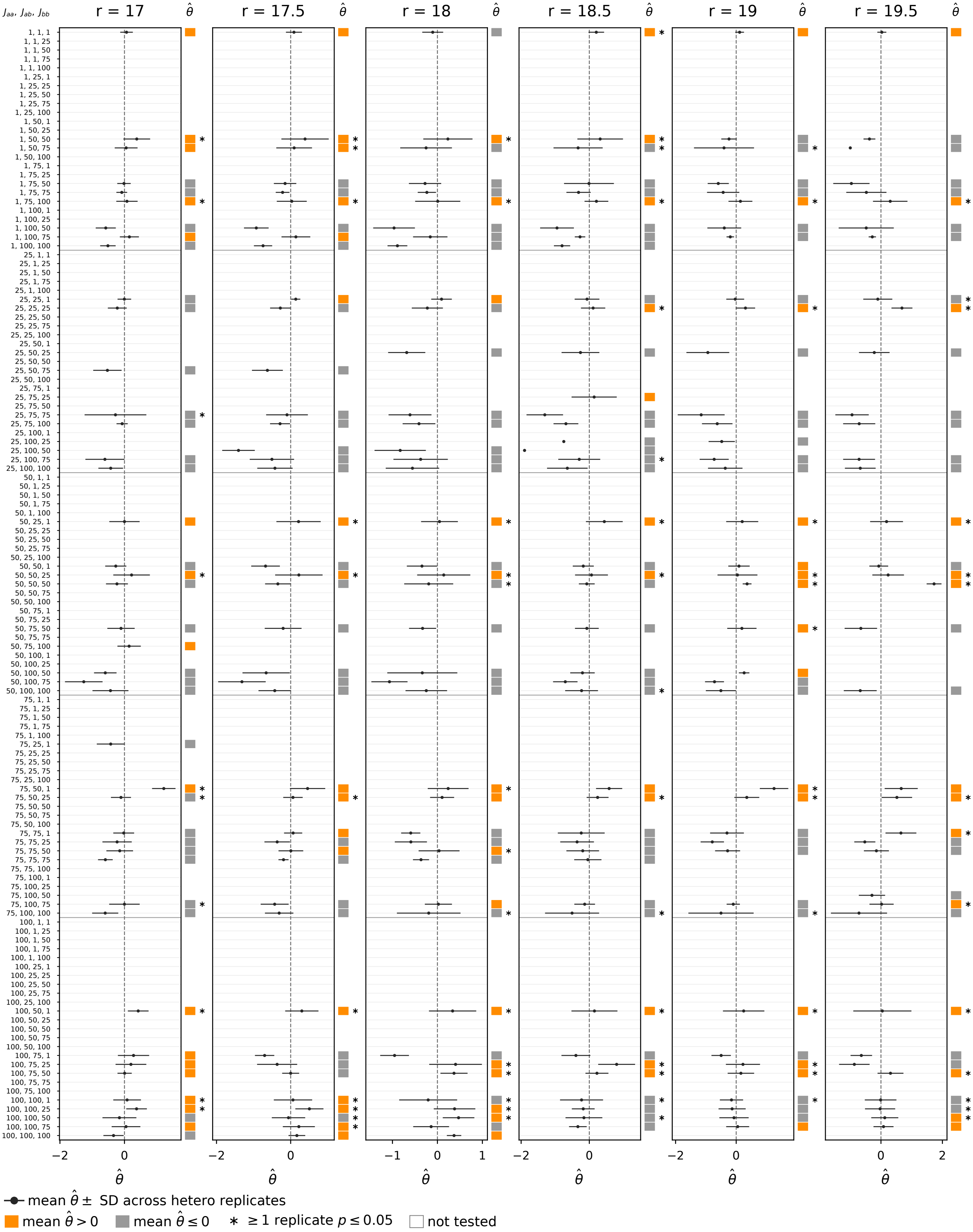

Differences in variance ratio ($F_1$/Parent) between hetero and homo, cell type A, $H_1$ (page 6/12)

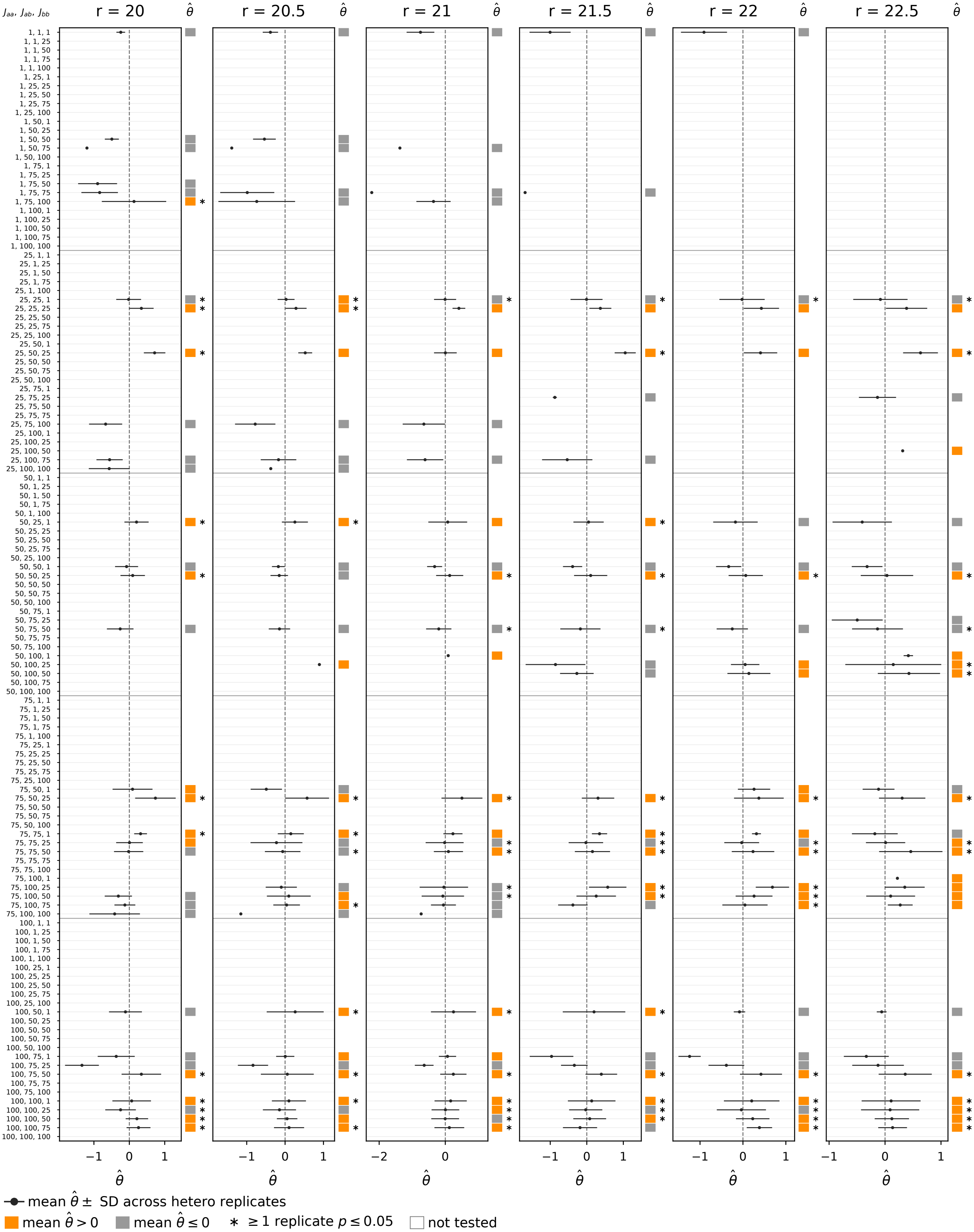

Differences in variance ratio ($F_1$/Parent) between hetero and homo, cell type A, $H_1$ (page 7/12)

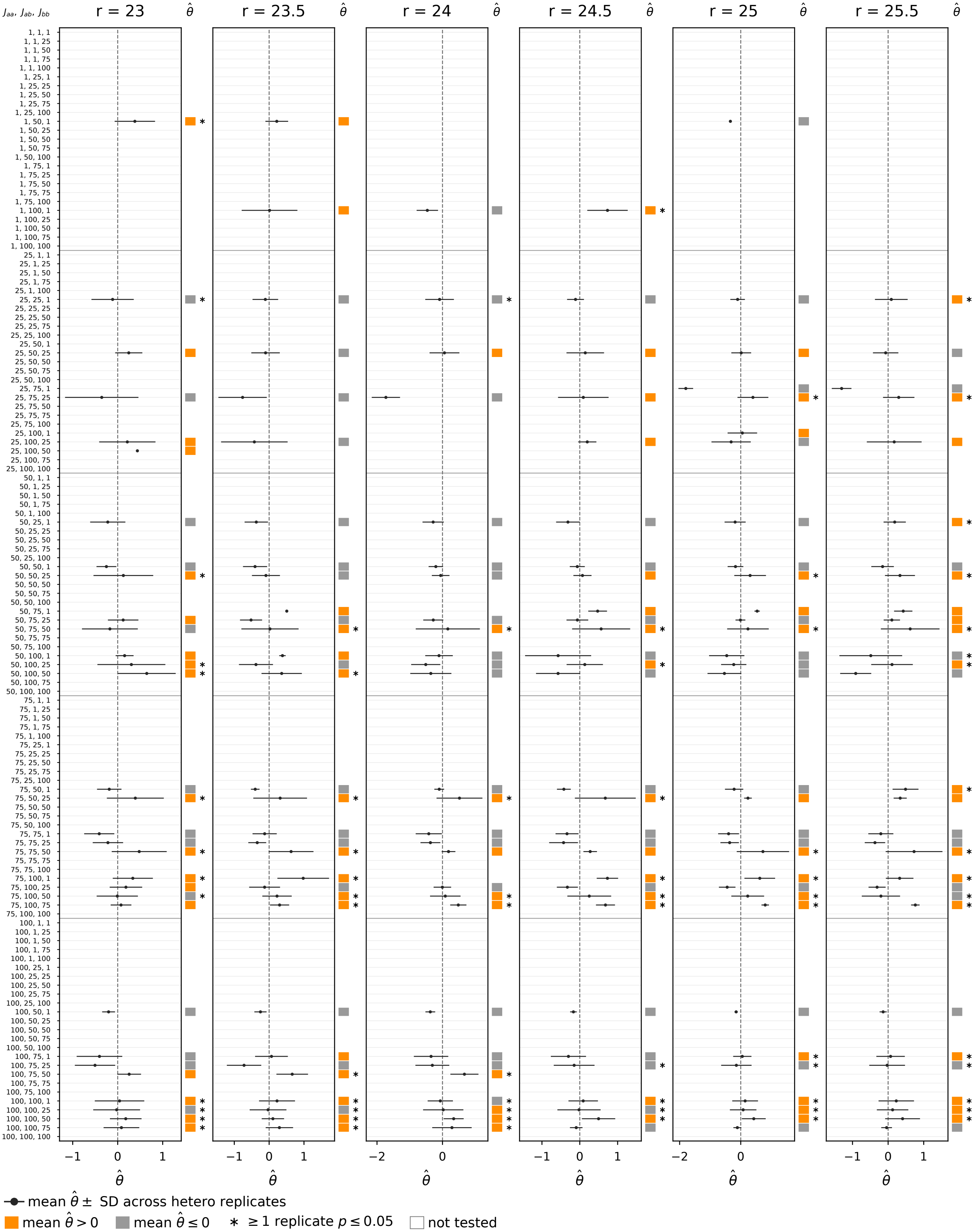

### Differences in variance ratio ($F_1$/Parent) between hetero and homo, cell type A, $H_1$ (page 8/12)

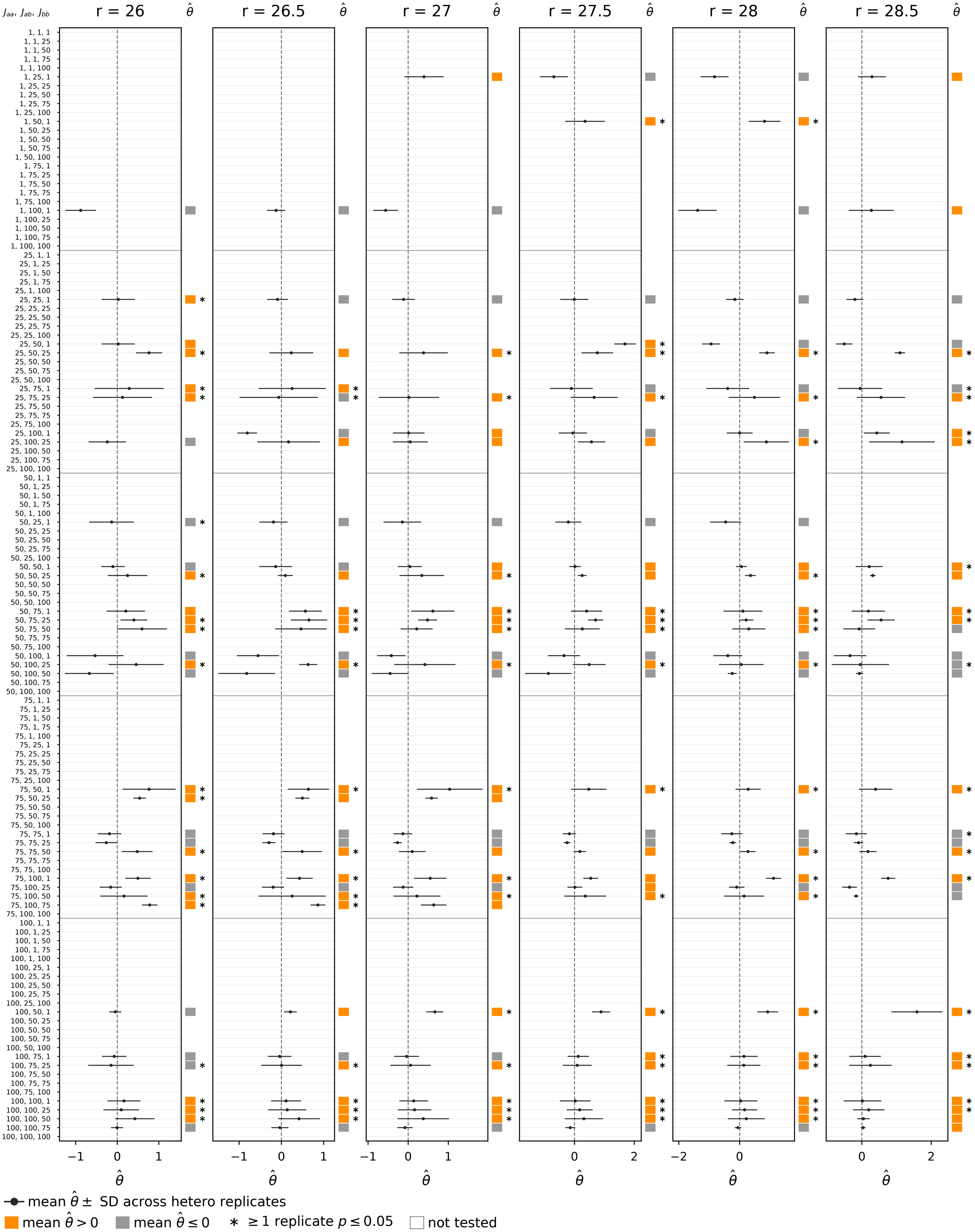

### Differences in variance ratio ($F_1$/Parent) between hetero and homo, cell type A, $H_1$ (page 9/12)

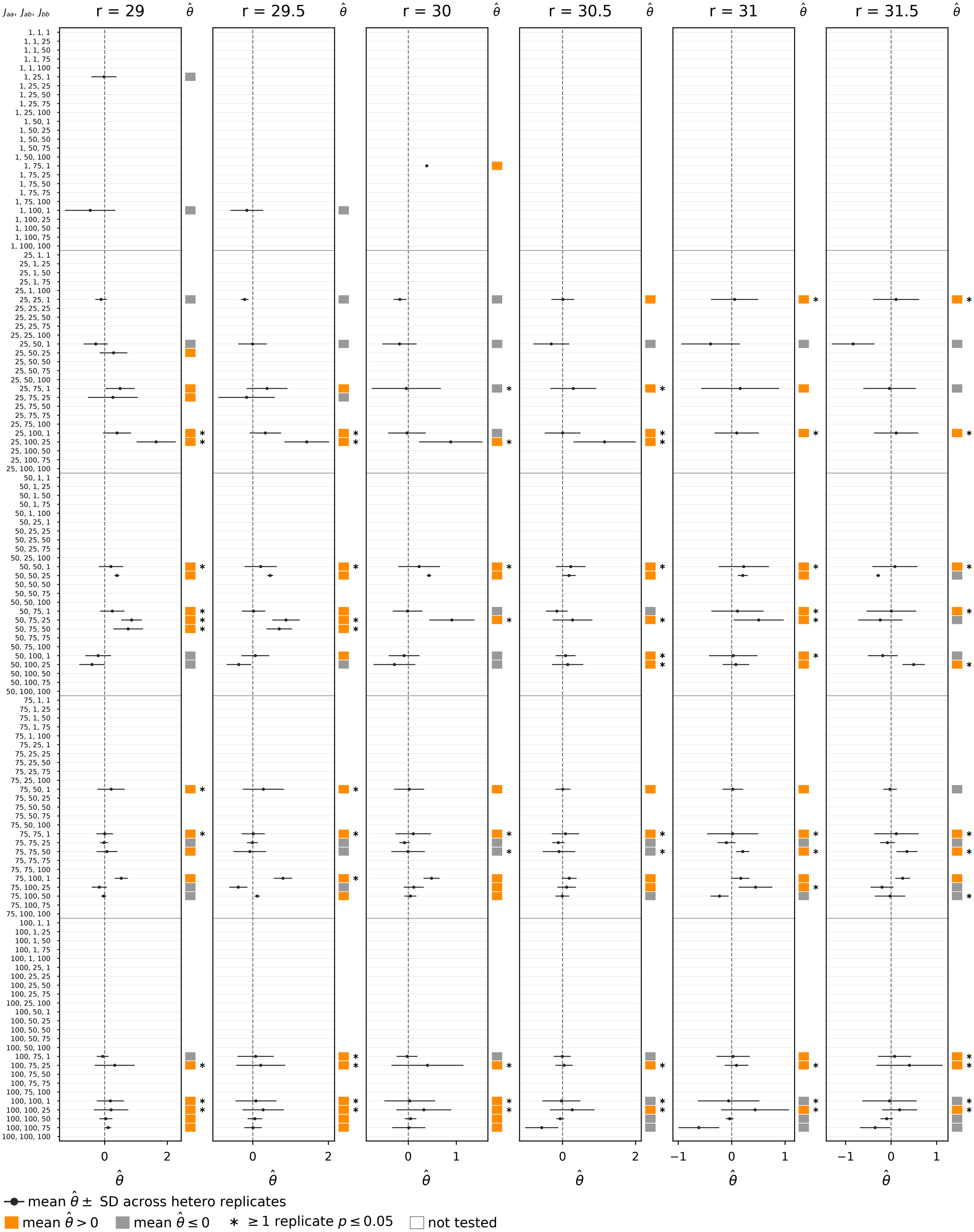

Differences in variance ratio ($F_1$/Parent) between hetero and homo, cell type A, $H_1$ (page 10/12)

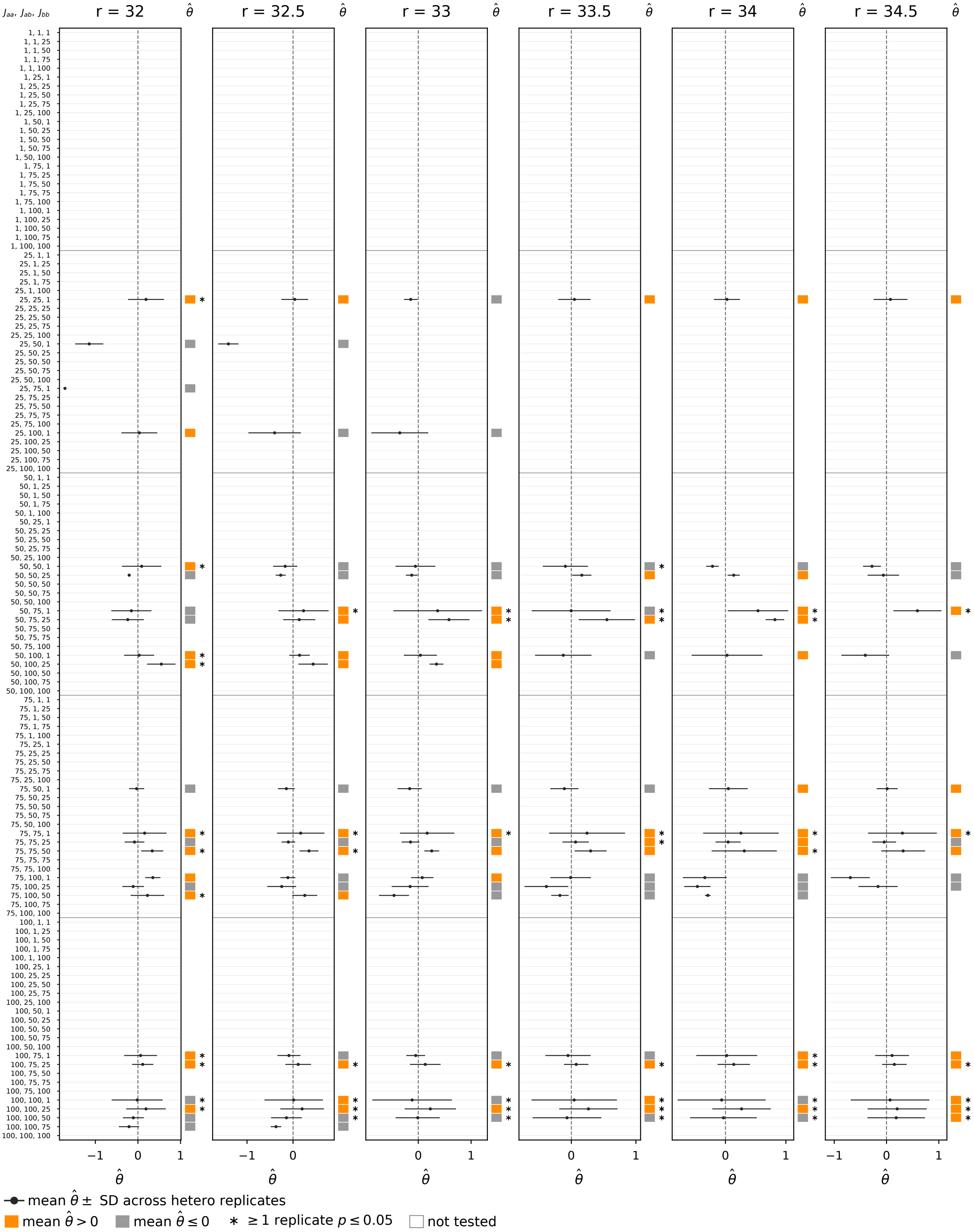

### Differences in variance ratio ($F_1$/Parent) between hetero and homo, cell type A, $H_1$ (page 11/12)

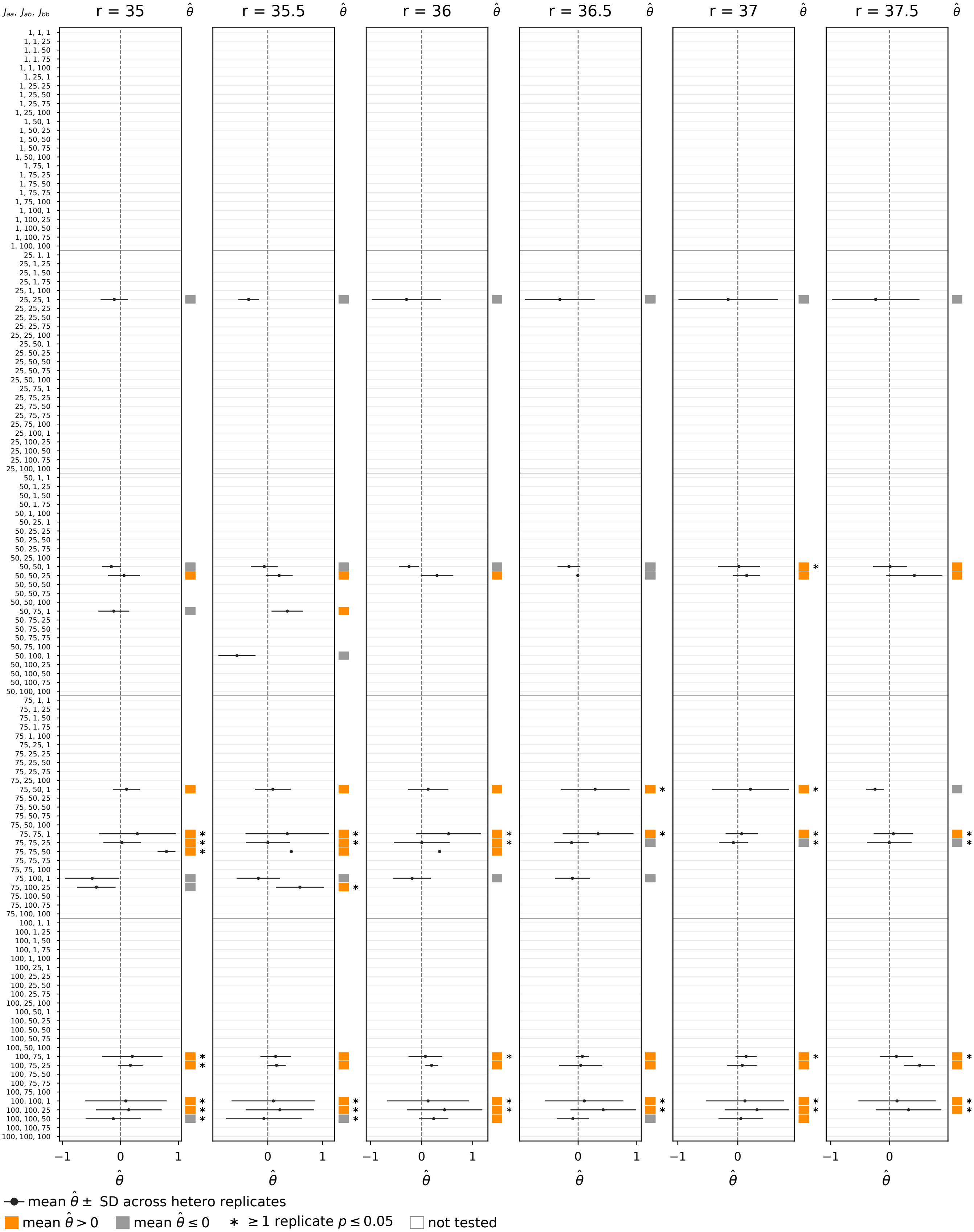

### Differences in variance ratio ($F_1$/Parent) between hetero and homo, cell type A, $H_1$ (page 12/12)

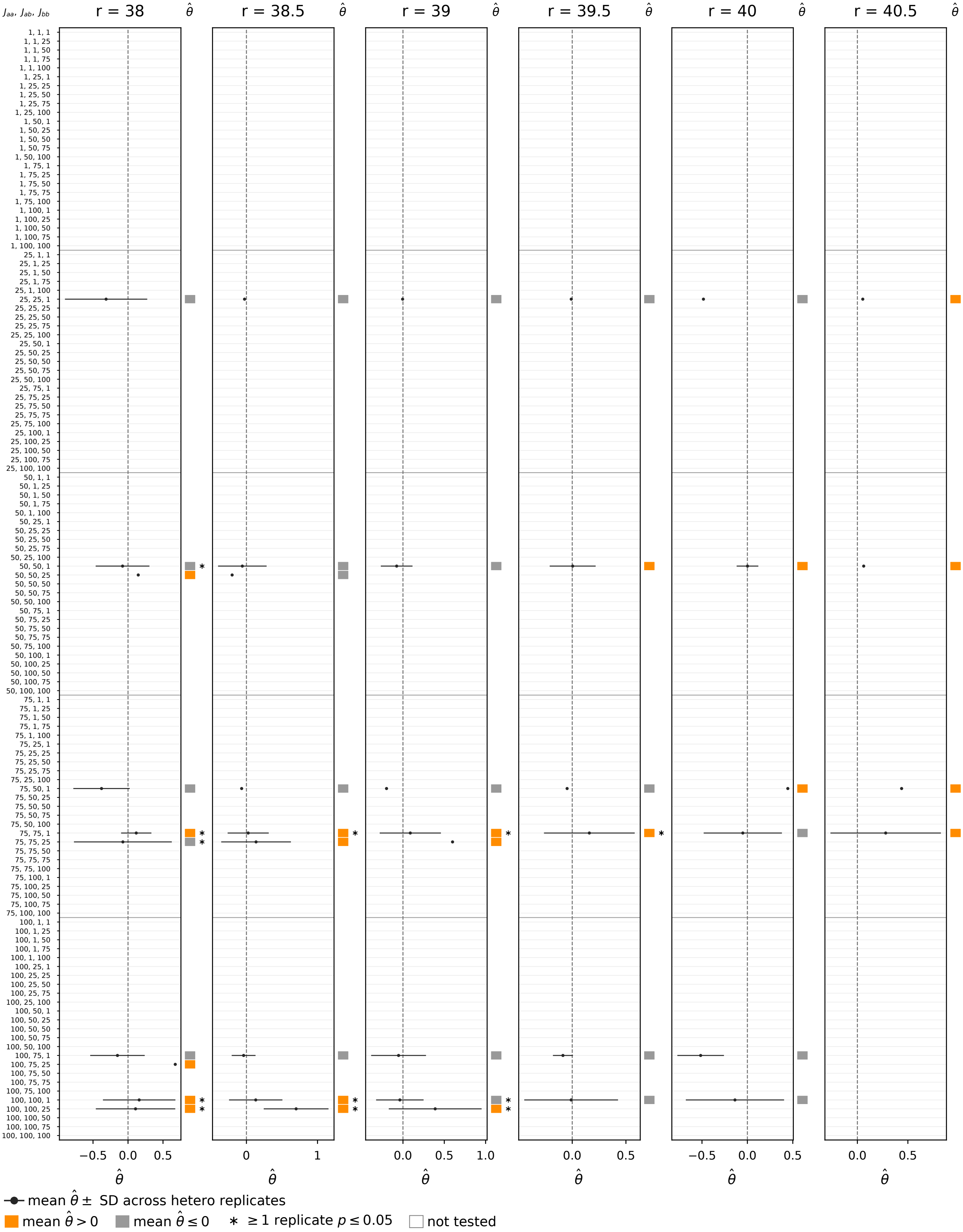

*<u>Supplementary Figure S11.4: Differences in parental to F1 variance ratio of the number of H1 between homogeneous and heterogeneous A-cell aggregates at all radii</u>*

Mean ± SD of differences between heterogeneous and homogeneous conditions in the F1-to-parental variance ratio of the number of $H_1$ features at all radii. Results are shown for the A-cell aggregates. Each plot corresponds to a single radius. The difference is measured using the test statistic $\hat{\theta}$ (see Methods), which represents the difference in the log-ratios of F1-to-parental variances between heterogeneous and homogeneous conditions. Values of $\hat{\theta} > 0$ indicate that variance increases more from parents to F1 in heterogeneous than in homogeneous aggregates. Mean ± SD are computed across the ten heterogeneous replicates. The dashed line marks $\hat{\theta} = 0$. Orange boxes on the right of the panel show the cases where mean $\hat{\theta} > 0$. White boxes mark groups that were not tested because the number of features was constant or nearly so. Asterisks mark the cases in which at least one test of the ten replicates was statistically significant ($p \leq 0.05$). Each row is one of the 125 contact energy combinations, labelled by its contact energies ($J_{aa}, J_{ab}, J_{bb}$).

### Differences in variance ratio ($F_1$/Parent) between hetero and homo, cell type B, $H_0$ (page 1/11)

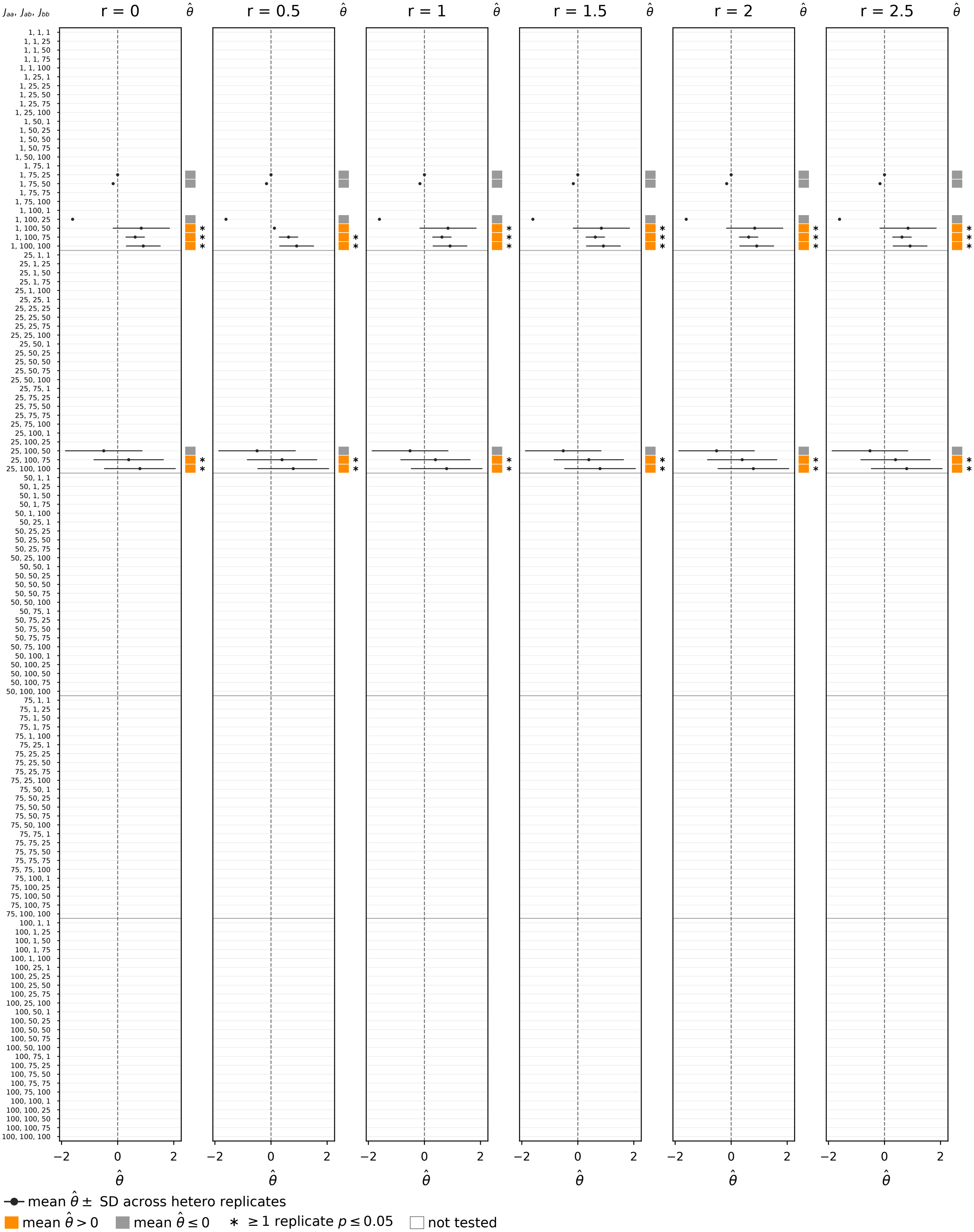

### Differences in variance ratio ($F_1$/Parent) between hetero and homo, cell type B, $H_0$ (page 2/11)

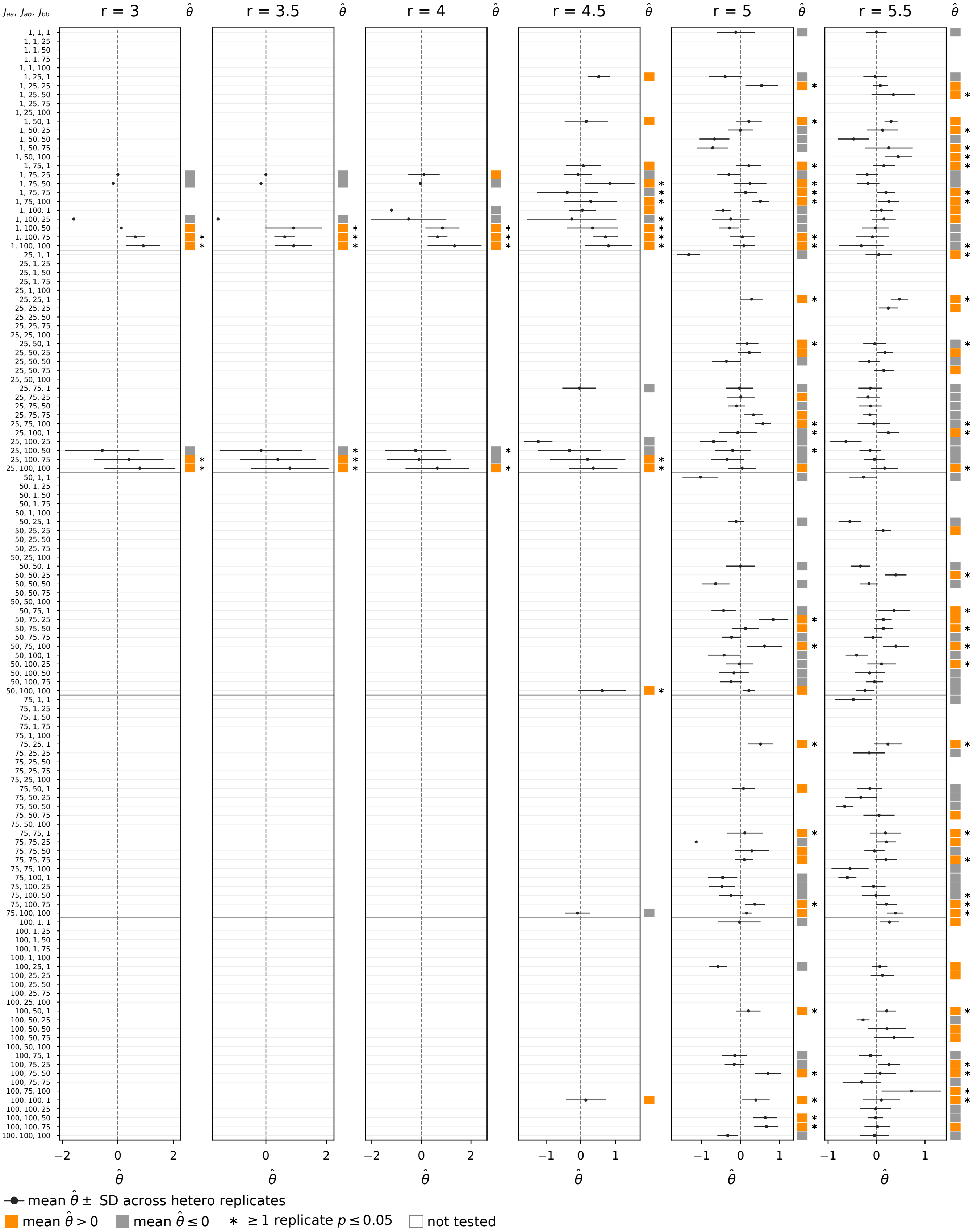

Differences in variance ratio ($F_1$/Parent) between hetero and homo, cell type B, $H_0$ (page 3/11)

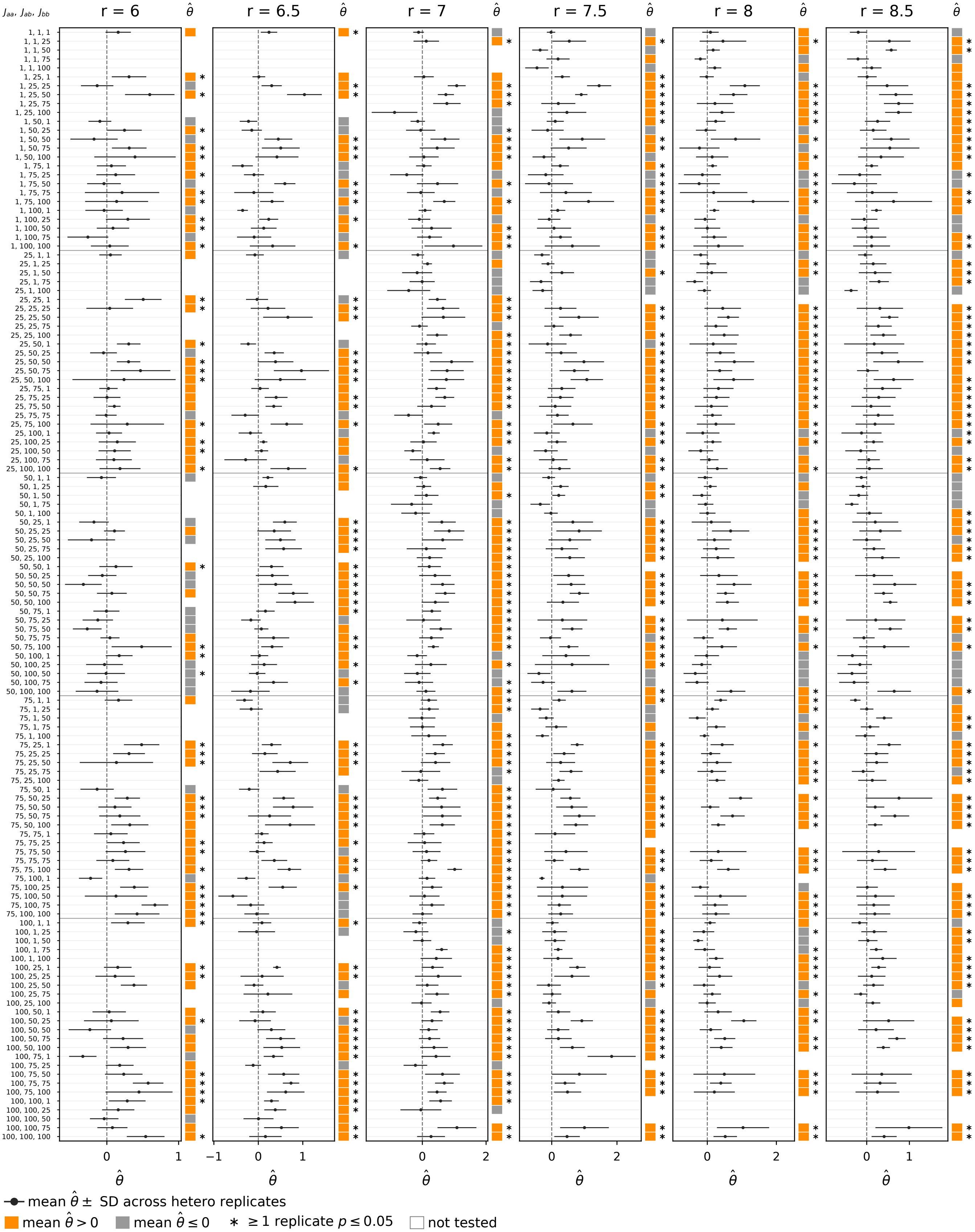

Differences in variance ratio ($F_1$/Parent) between hetero and homo, cell type B, $H_0$ (page 4/11)

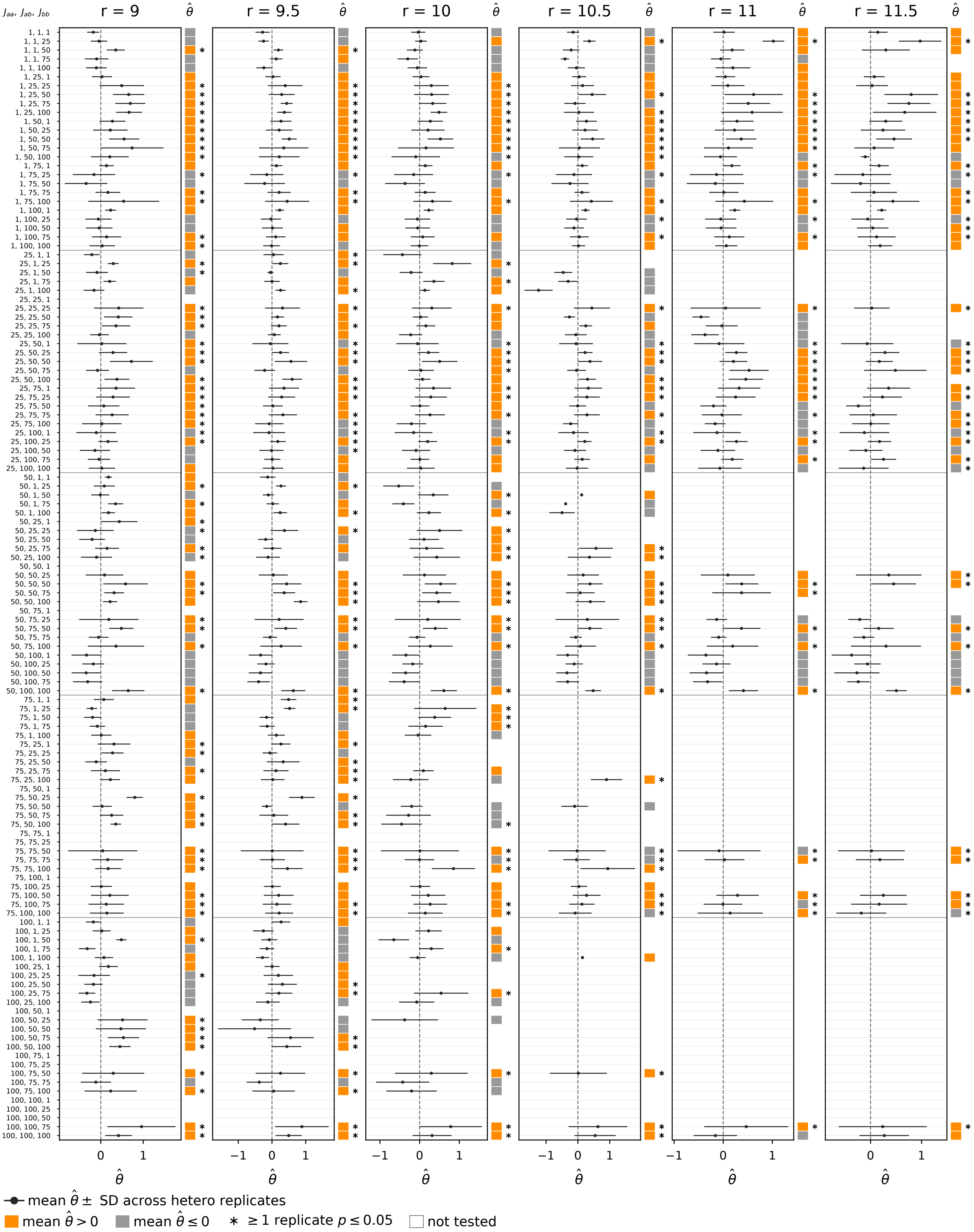

### Differences in variance ratio ($F_1$/Parent) between hetero and homo, cell type B, $H_0$ (page 5/11)

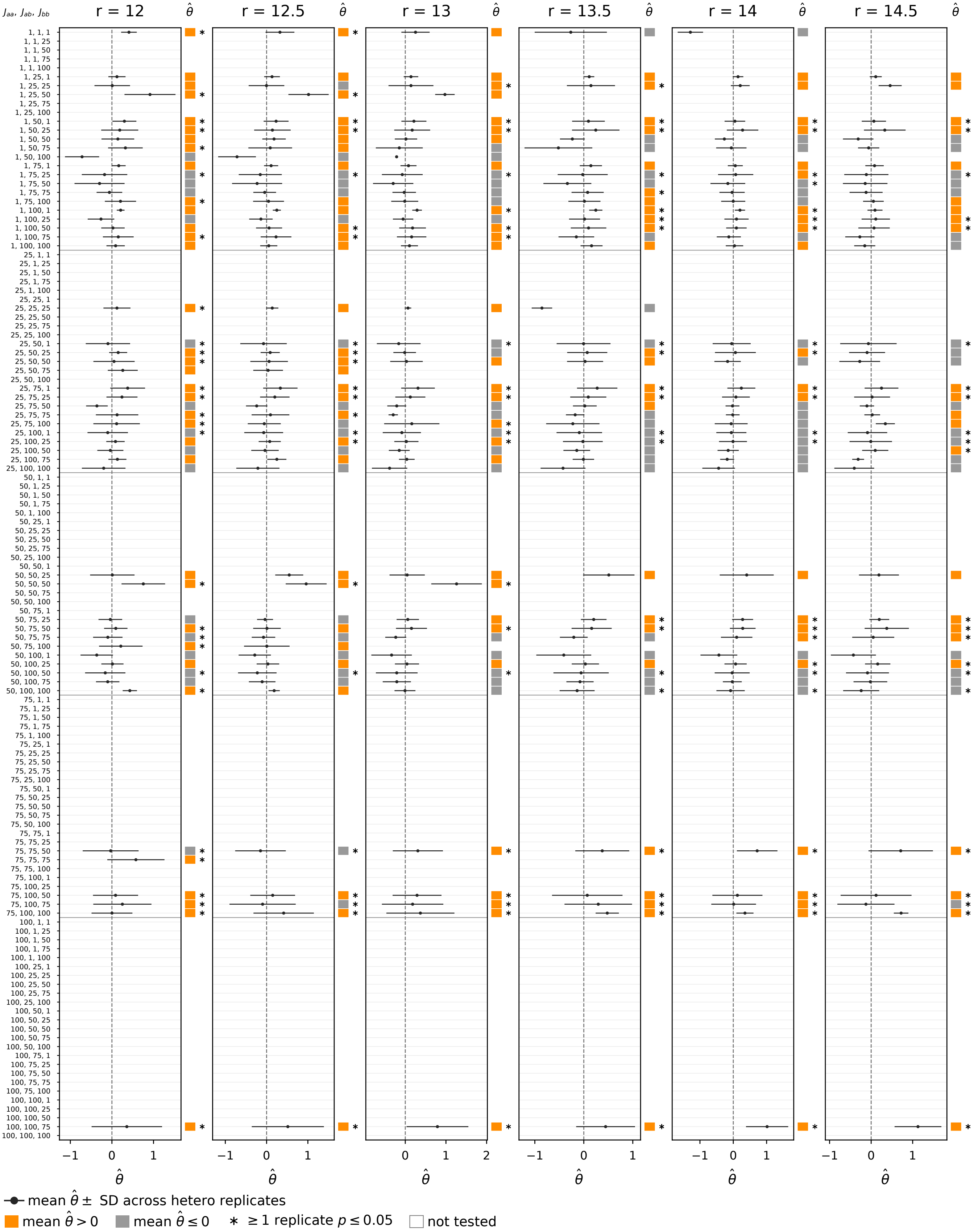

### Differences in variance ratio ($F_1$/Parent) between hetero and homo, cell type B, $H_0$ (page 6/11)

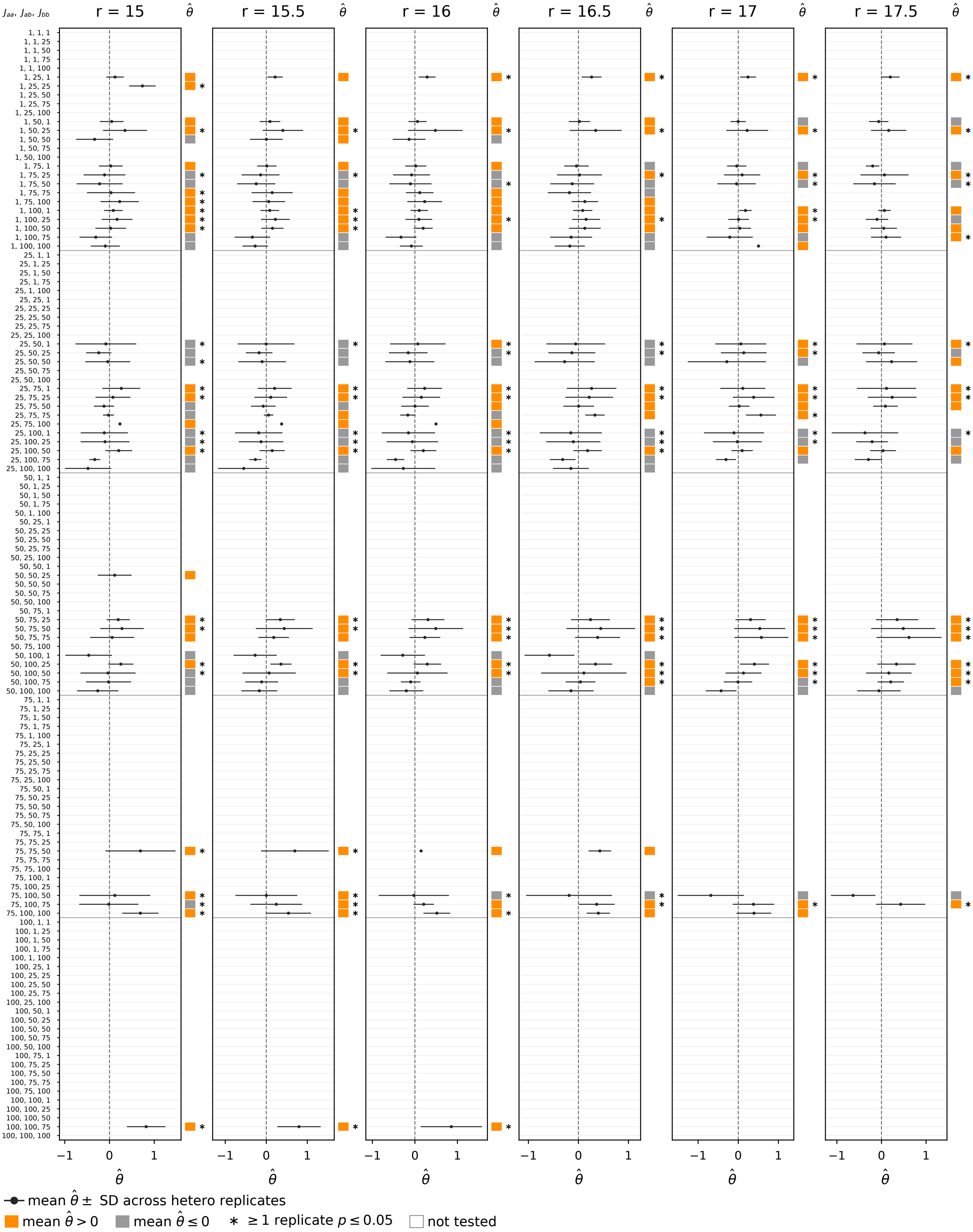

### Differences in variance ratio ($F_1$/Parent) between hetero and homo, cell type B, $H_0$ (page 7/11)

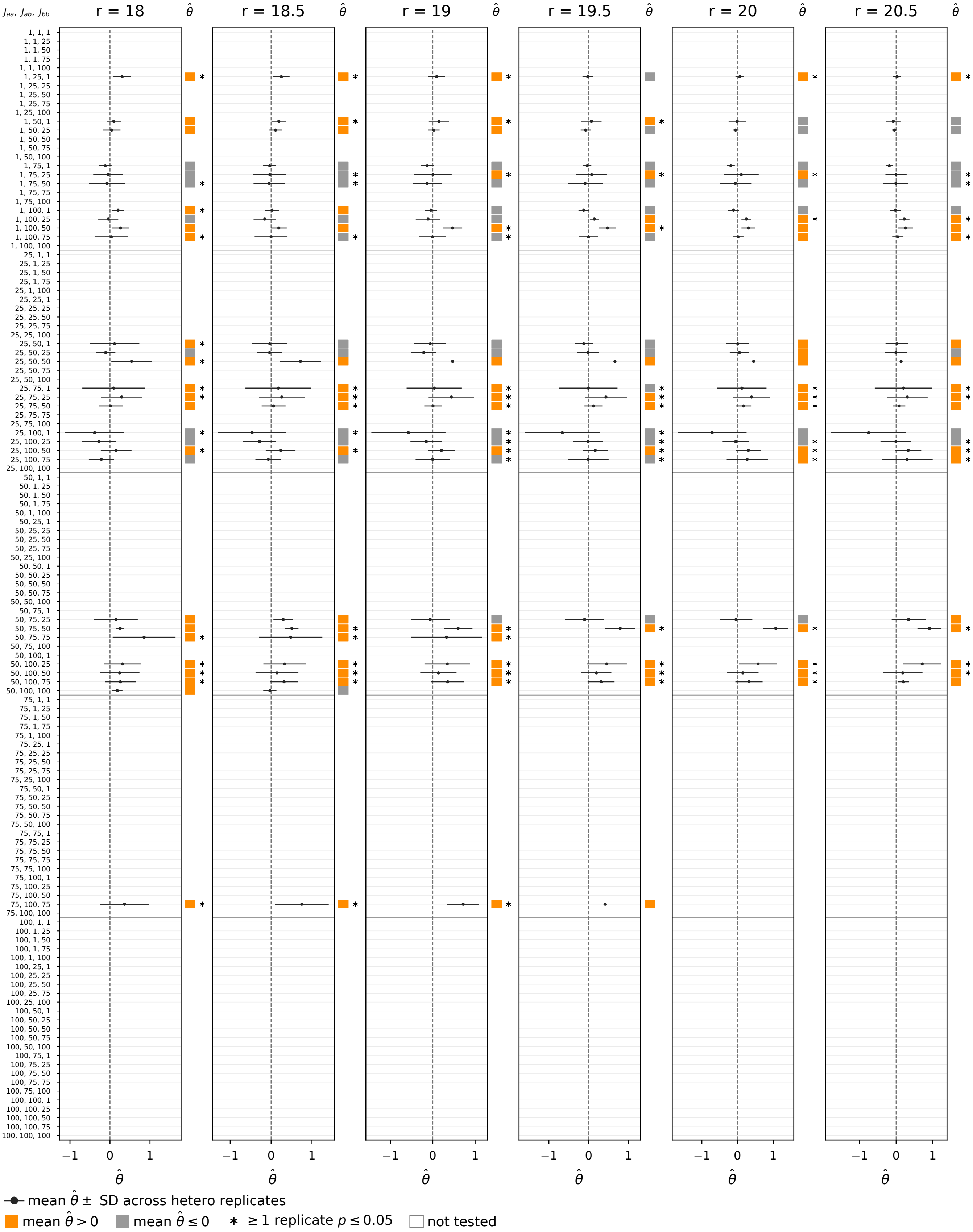

### Differences in variance ratio ($F_1$/Parent) between hetero and homo, cell type B, $H_0$ (page 8/11)

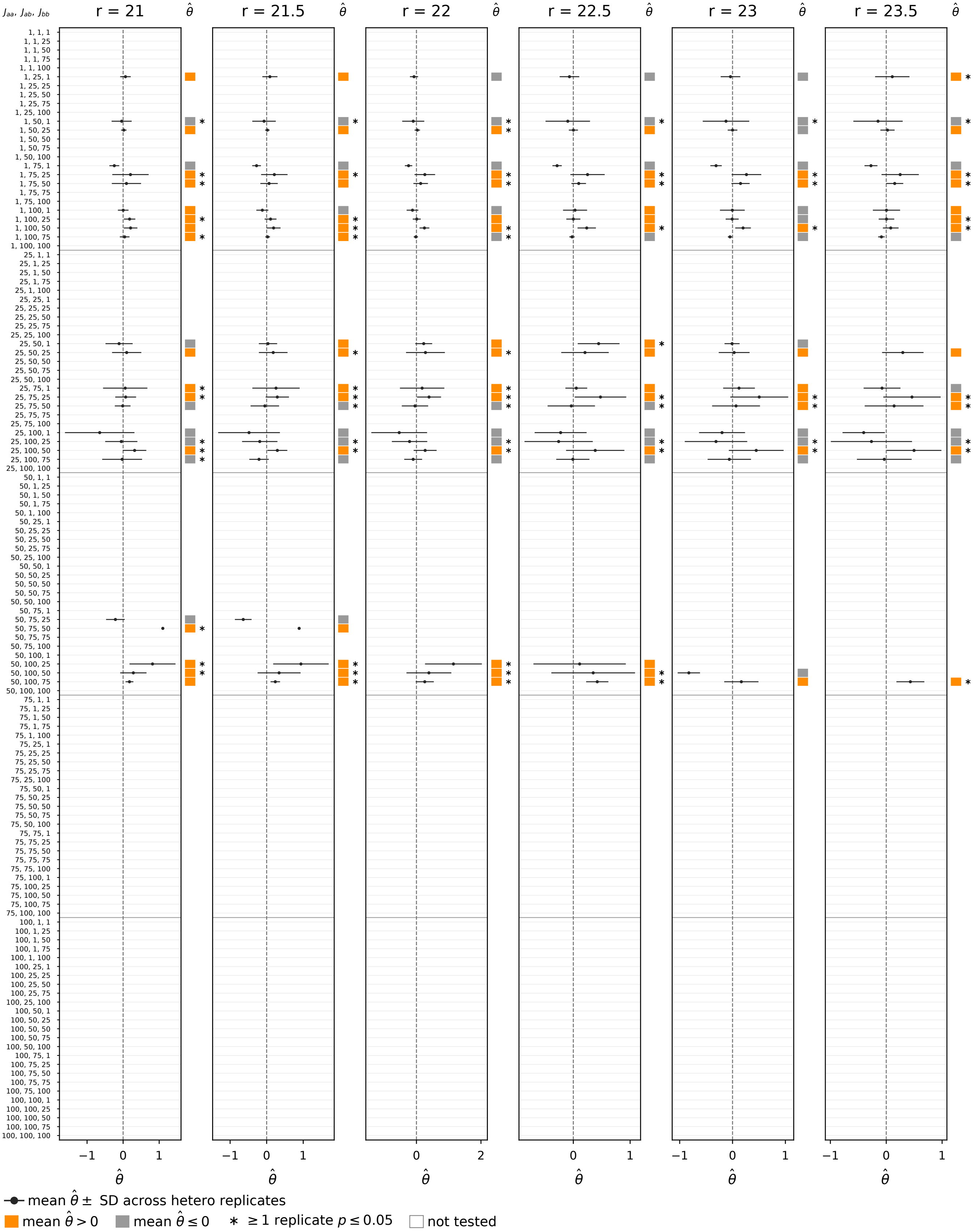

### Differences in variance ratio ($F_1$/Parent) between hetero and homo, cell type B, $H_0$ (page 9/11)

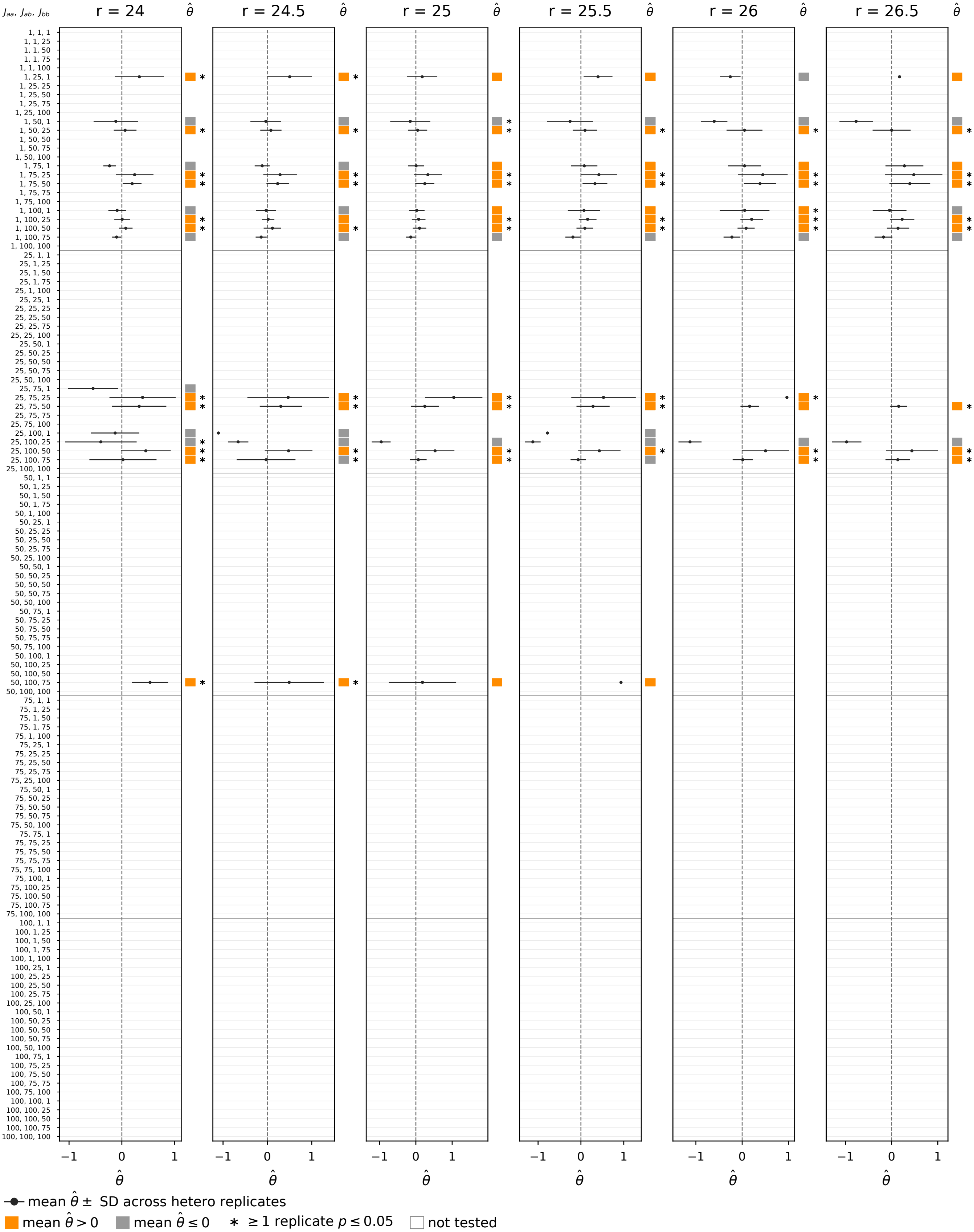

Differences in variance ratio ($F_1$/Parent) between hetero and homo, cell type B, $H_0$ (page 10/11)

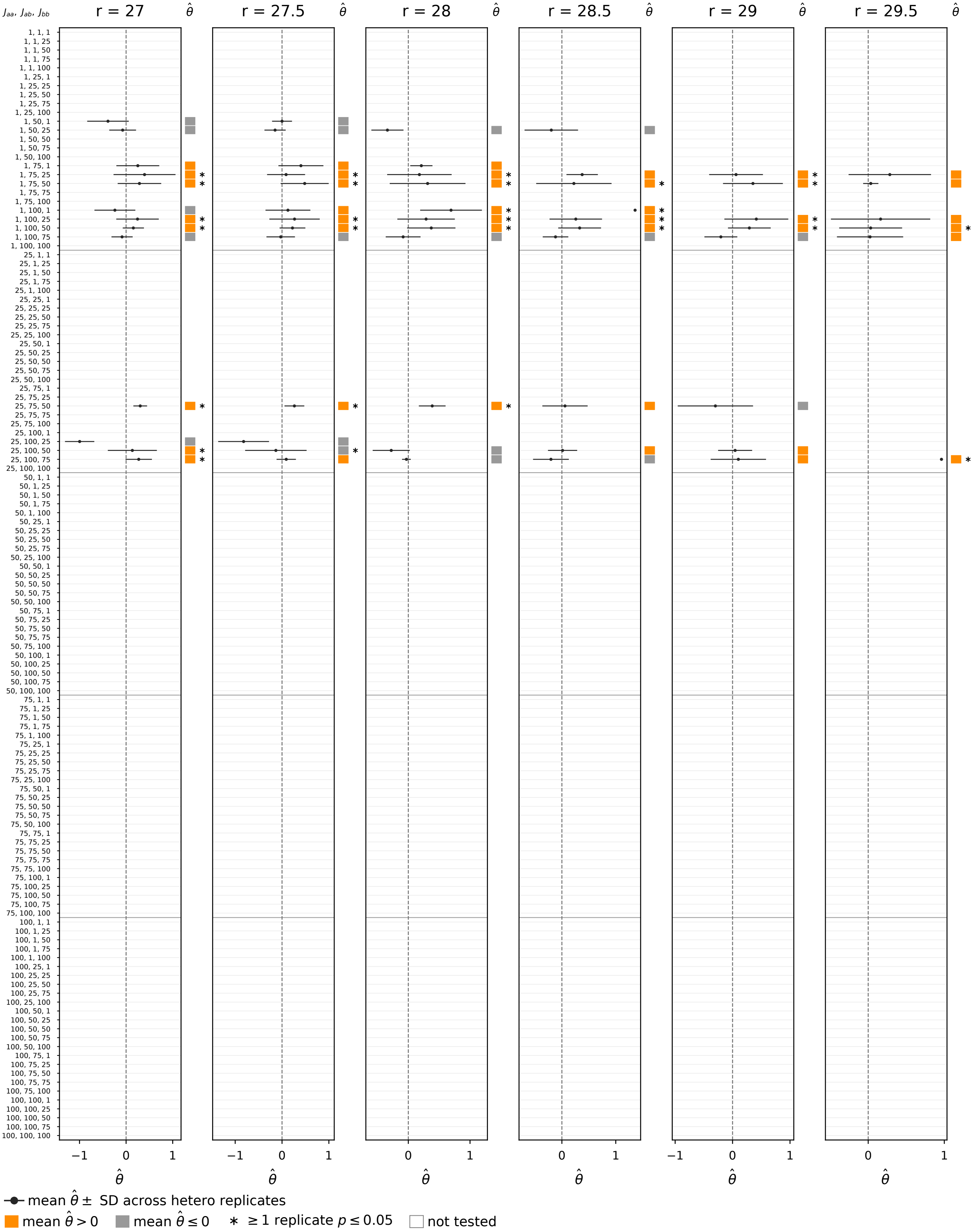

Differences in variance ratio ($F_1$/Parent) between hetero and homo, cell type B, $H_0$ (page 11/11)

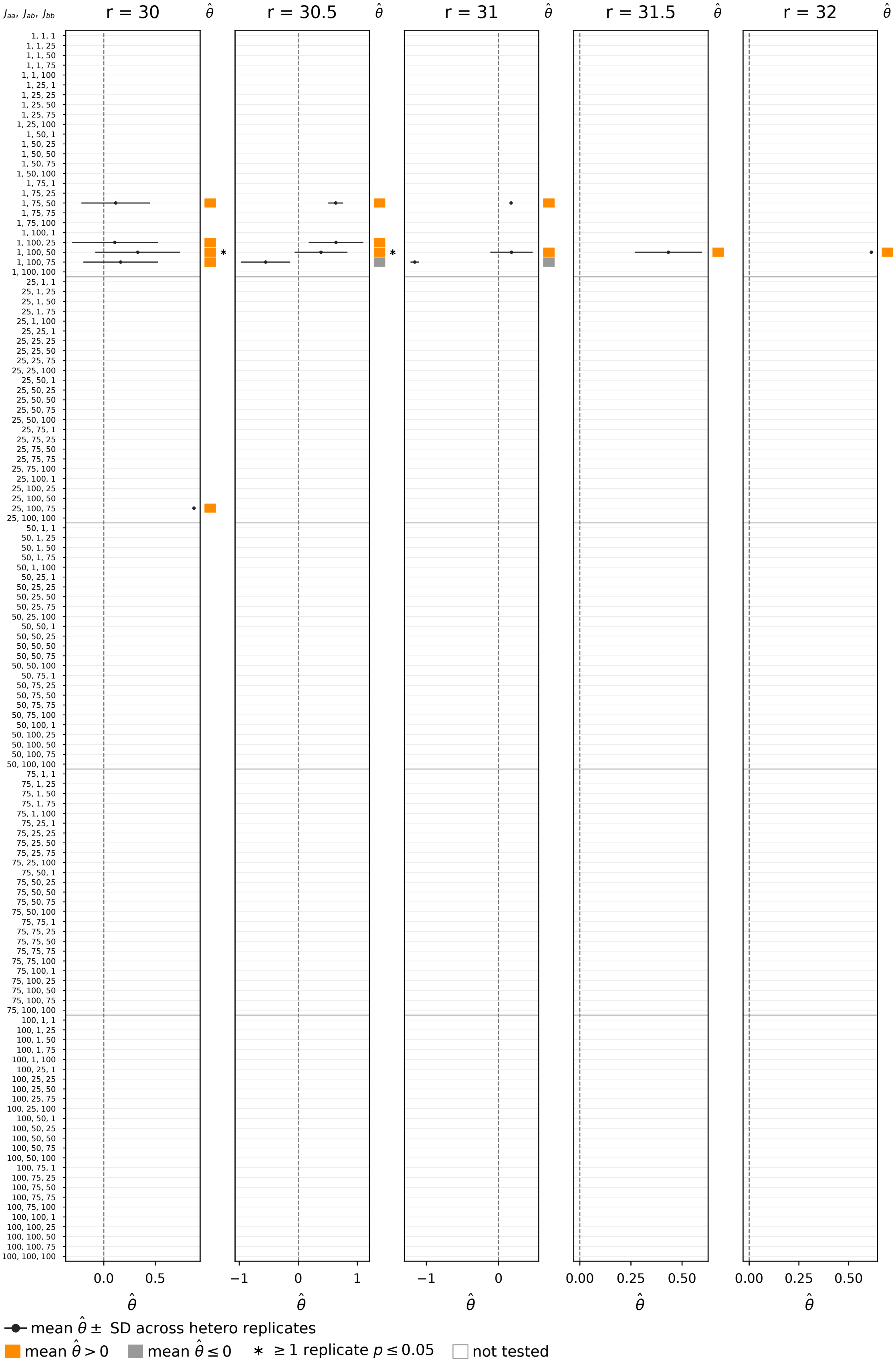

*Supplementary Figure S11.5: Differences in parental to F1 variance ratio of the number of H0 between homogeneous and heterogeneous B-cell aggregates at all radii*

Mean ± SD of differences between heterogeneous and homogeneous conditions in the F1-to-parental variance ratio of the number of $H_0$ features at all radii. Results are shown for the B-cell aggregates. Each plot corresponds to a single radius. The difference is measured using the test statistic $\hat{\theta}$ (see Methods), which represents the difference in the log-ratios of F1-to-parental variances between heterogeneous and homogeneous conditions. Values of $\hat{\theta} > 0$ indicate that variance increases more from parents to F1 in heterogeneous than in homogeneous aggregates. Mean ± SD are computed across the ten heterogeneous replicates. The dashed line marks $\hat{\theta} = 0$. Orange boxes on the right of the panel show the cases where mean $\hat{\theta} > 0$. White boxes mark groups that were not tested because the number of features was constant or nearly so. Asterisks mark the cases in which at least one test of the ten replicates was statistically significant ($p \leq 0.05$). Each row is one of the 125 contact energy combinations, labelled by its contact energies ($J_{aa}, J_{ab}, J_{bb}$).

### Differences in variance ratio ($F_1$/Parent) between hetero and homo, cell type B, $H_1$ (page 1/12)

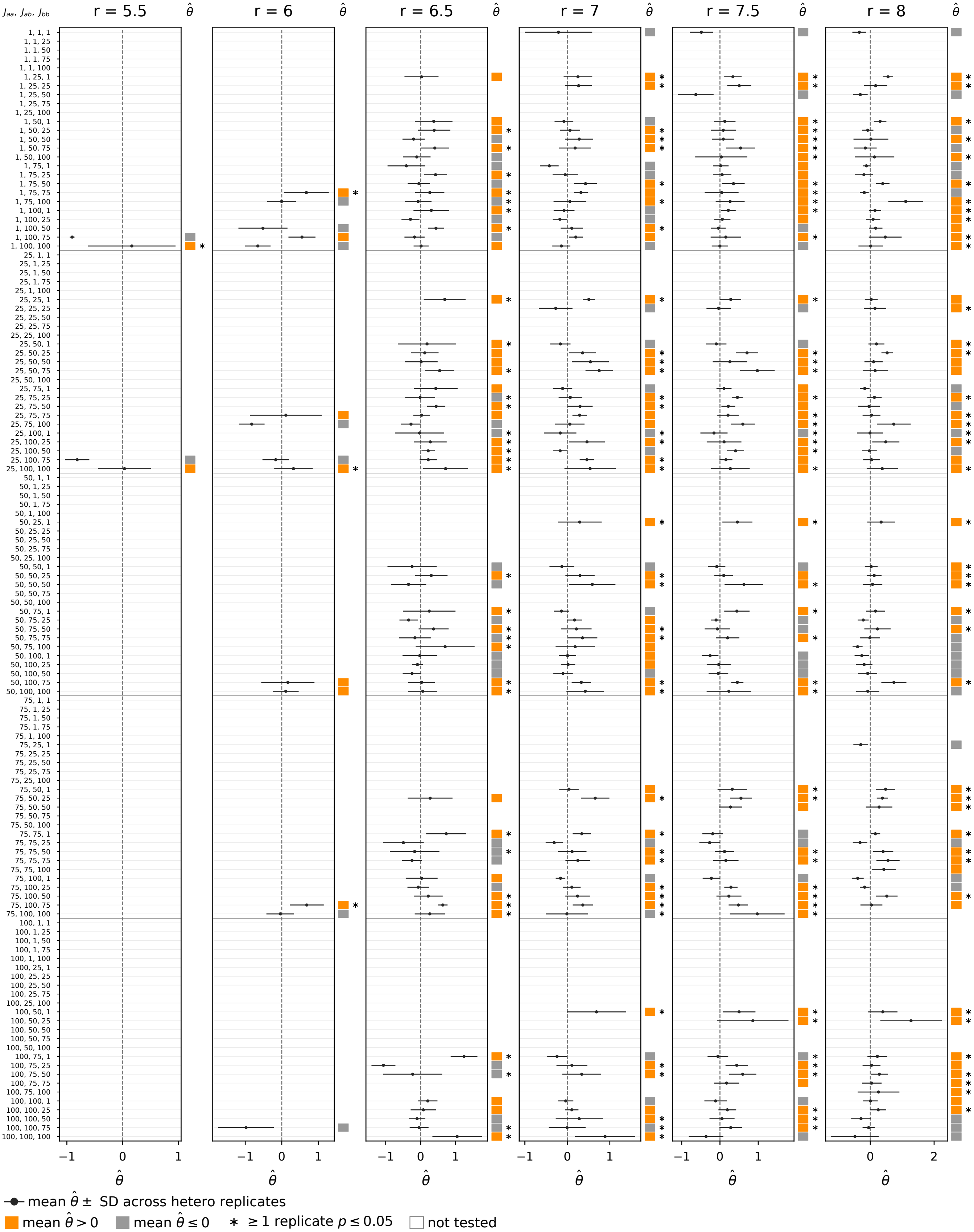

Differences in variance ratio ($F_1$/Parent) between hetero and homo, cell type B, $H_1$ (page 2/12)

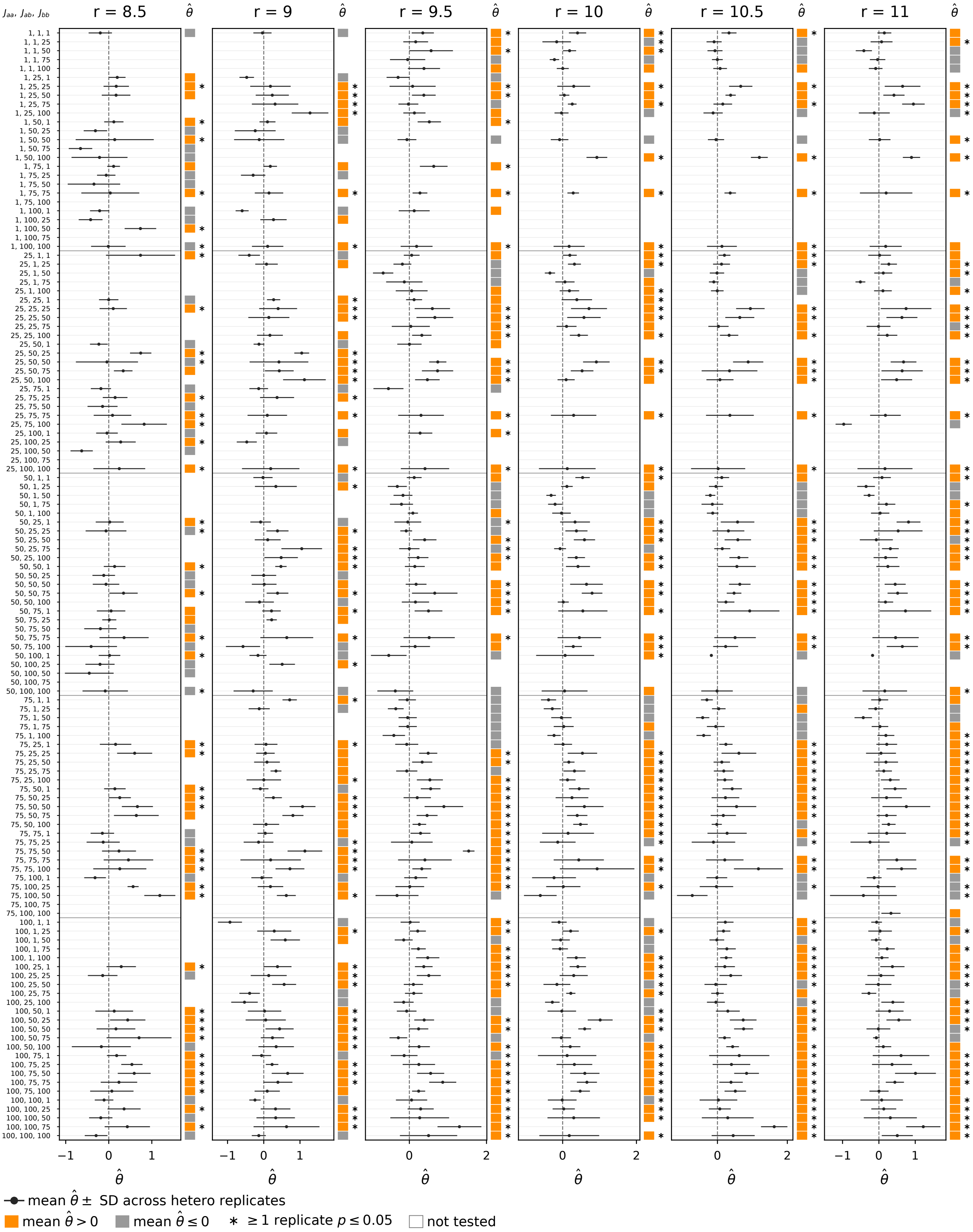

### Differences in variance ratio ($F_1$/Parent) between hetero and homo, cell type B, $H_1$ (page 3/12)

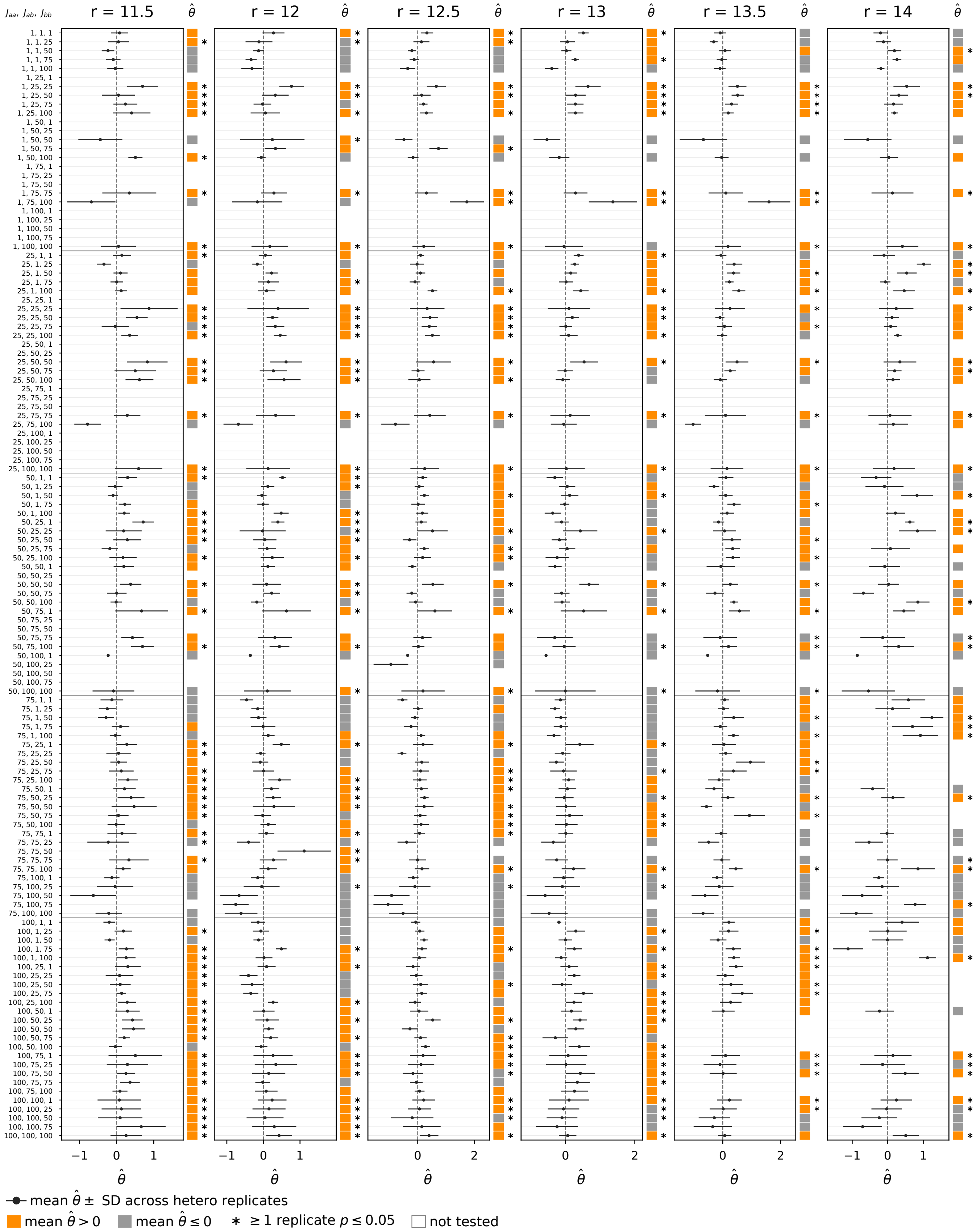

### Differences in variance ratio ($F_1$/Parent) between hetero and homo, cell type B, $H_1$ (page 4/12)

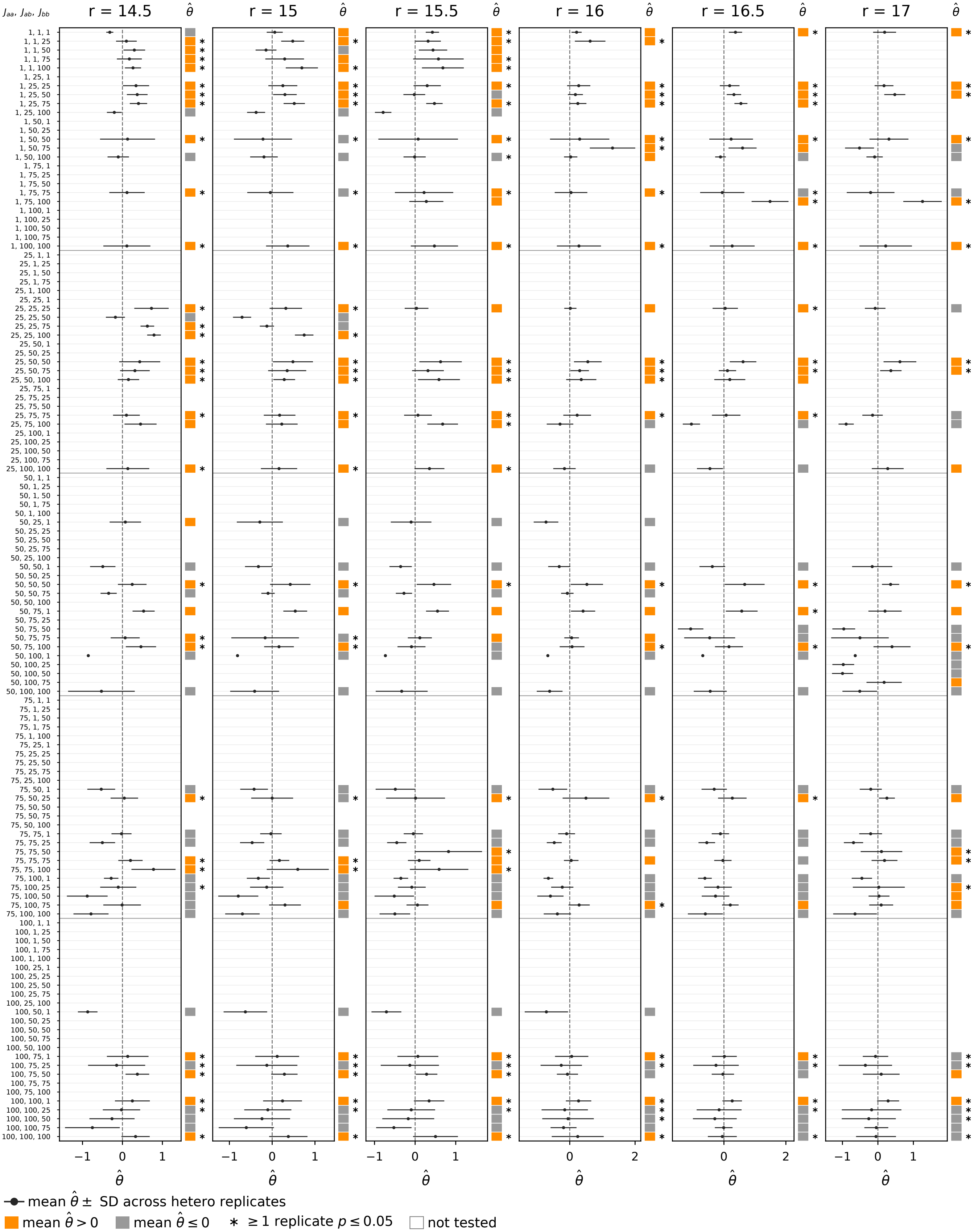

Differences in variance ratio ($F_1$/Parent) between hetero and homo, cell type B, $H_1$ (page 5/12)

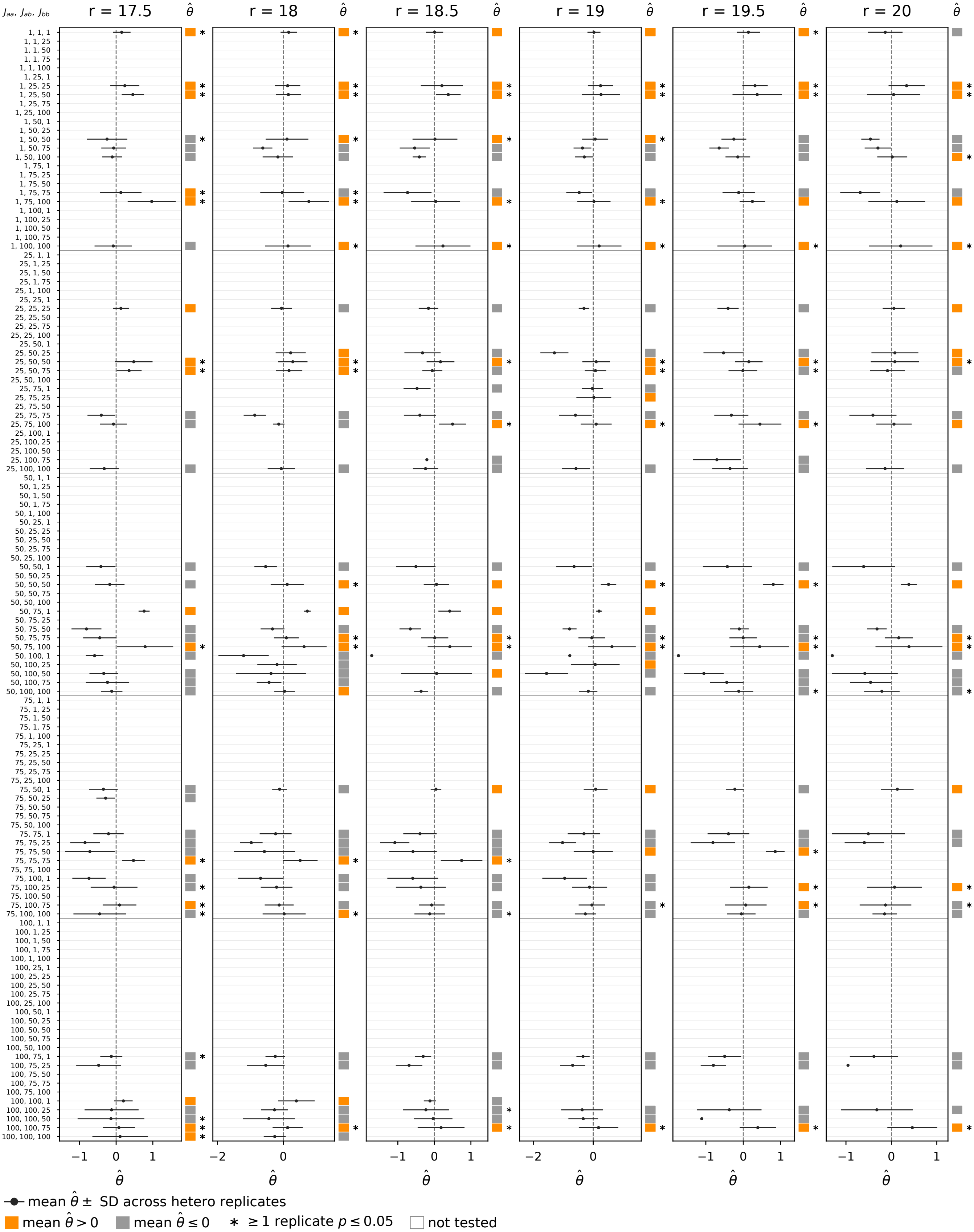

Differences in variance ratio ($F_1$/Parent) between hetero and homo, cell type B, $H_1$ (page 6/12)

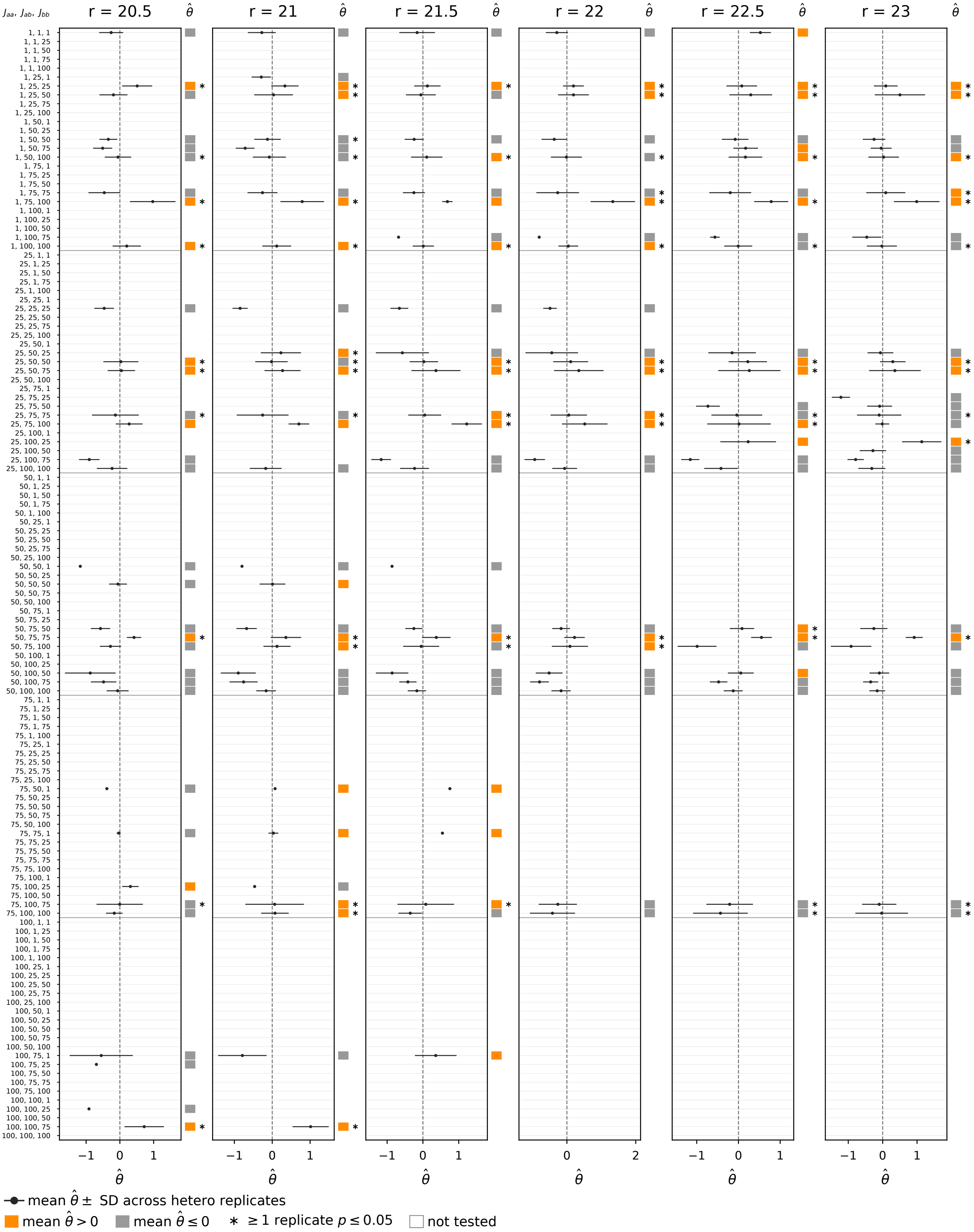

### Differences in variance ratio ($F_1$/Parent) between hetero and homo, cell type B, $H_1$ (page 7/12)

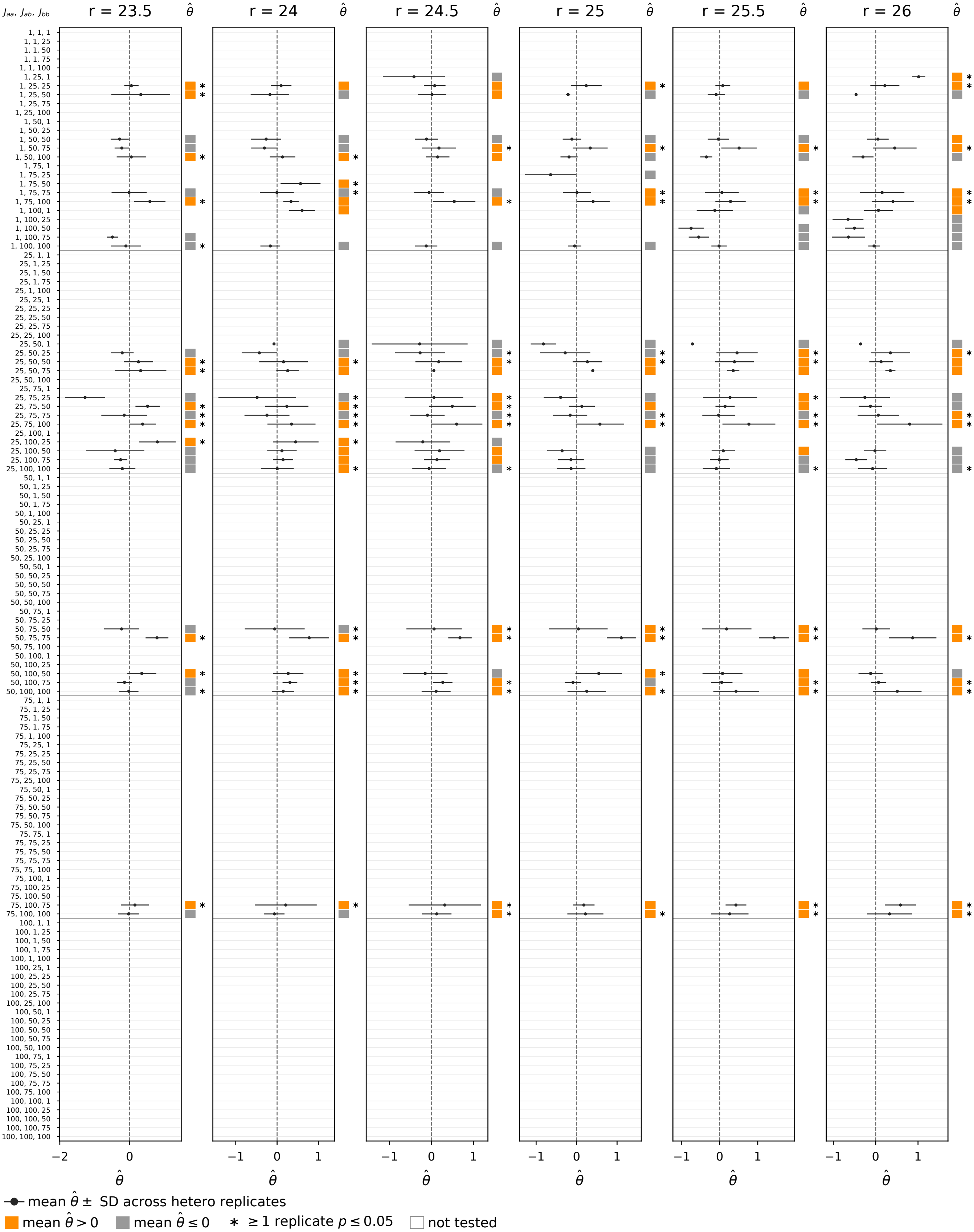

### Differences in variance ratio ($F_1$/Parent) between hetero and homo, cell type B, $H_1$ (page 8/12)

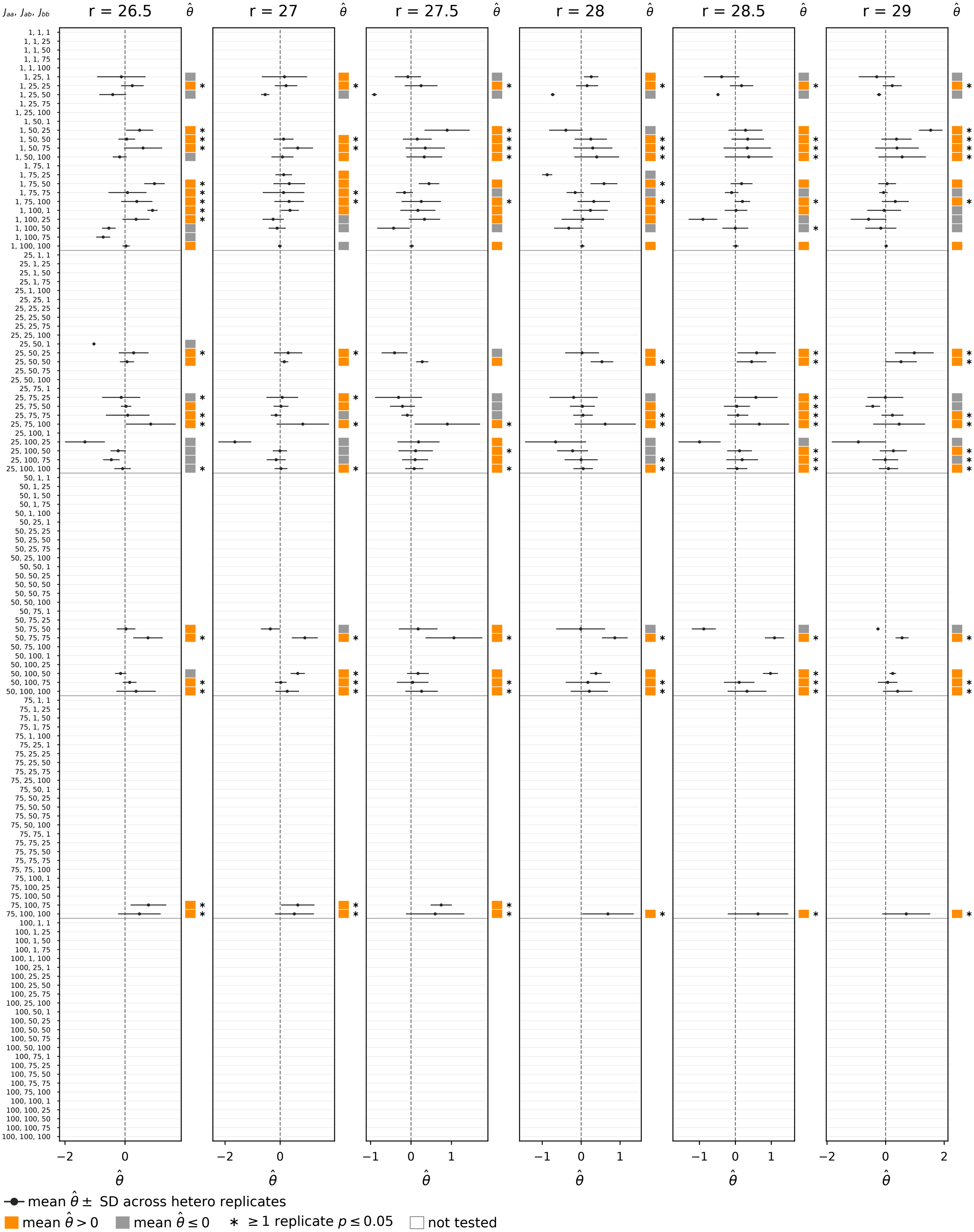

### Differences in variance ratio ($F_1$/Parent) between hetero and homo, cell type B, $H_1$ (page 9/12)

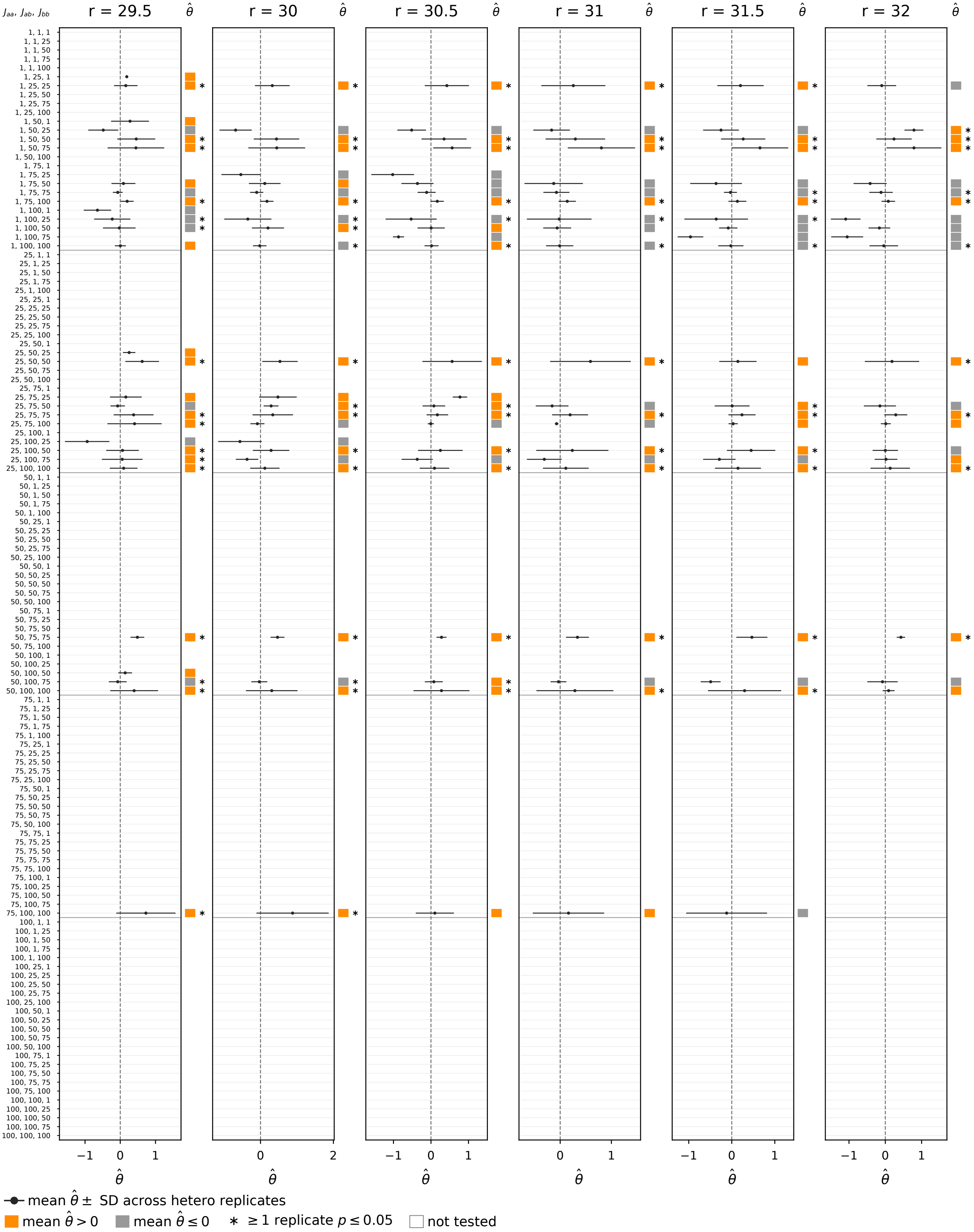

### Differences in variance ratio ($F_1$/Parent) between hetero and homo, cell type B, $H_1$ (page 10/12)

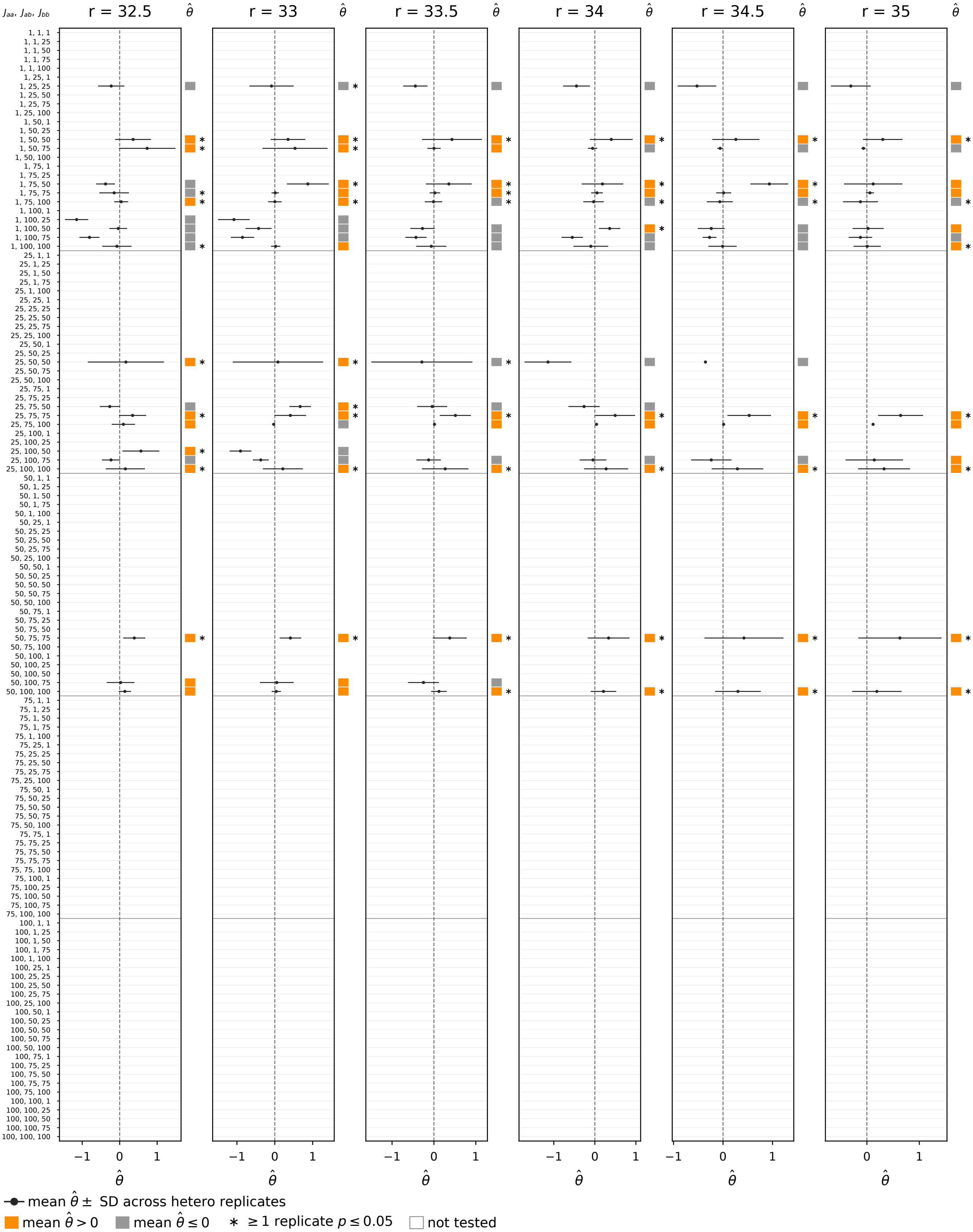

Differences in variance ratio ($F_1$/Parent) between hetero and homo, cell type B, $H_1$ (page 11/12)

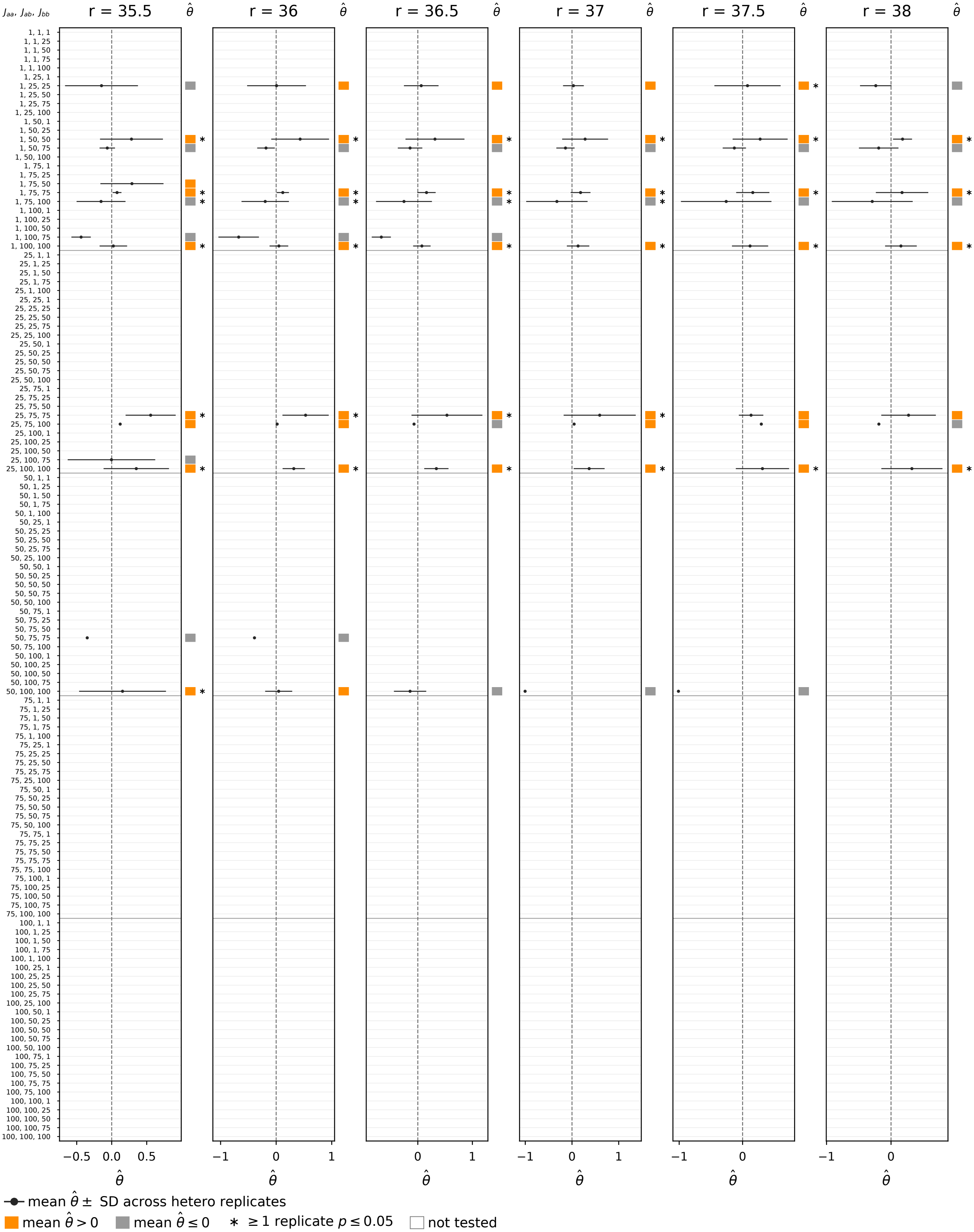

### Differences in variance ratio ($F_1$/Parent) between hetero and homo, cell type B, $H_1$ (page 12/12)

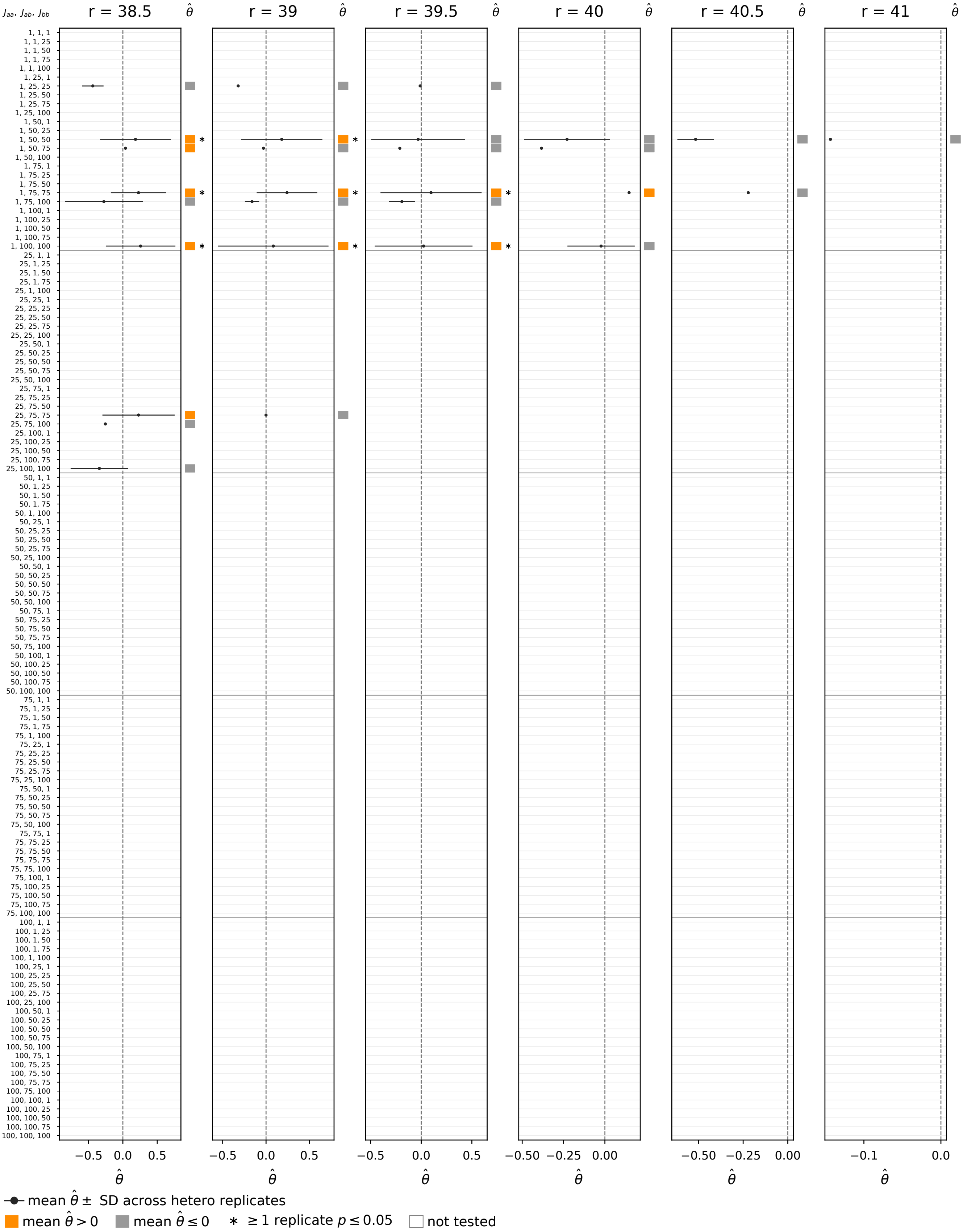

#### *Supplementary Figure S11.6: Differences in parental to F1 variance ratio of the number of H1 between homogeneous and heterogeneous B-cell aggregates at all radii*

Mean ± SD of differences between heterogeneous and homogeneous conditions in the F1-to-parental variance ratio of the number of $H_1$ features at all radii. Results are shown for the B-cell aggregates. Each plot corresponds to a single radius. The difference is measured using the test statistic $\hat{\theta}$ (see Methods), which represents the difference in the log-ratios of F1-to-parental variances between heterogeneous and homogeneous conditions. Values of $\hat{\theta} > 0$ indicate that variance increases more from parents to F1 in heterogeneous than in homogeneous aggregates. Mean ± SD are computed across the ten heterogeneous replicates. The dashed line marks $\hat{\theta} = 0$. Orange boxes on the right of the panel show the cases where mean $\hat{\theta} > 0$. White boxes mark groups that were not tested because the number of features was constant or nearly so. Asterisks mark the cases in which at least one test of the ten replicates was statistically significant ($p \leq 0.05$). Each row is one of the 125 contact energy combinations, labelled by its contact energies $(J_{aa}, J_{ab}, J_{bb})$.

#### *Supplementary References S12:*


Amézquita, E. J., Quigley, M. Y., Ophelders, T., Munch, E., & Chitwood, D. H. (2020). The shape of things to come: Topological data analysis and biology, from molecules to organisms. *Developmental Dynamics: An Official Publication of the American Association of Anatomists*, *249*(7), 816–833. https://doi.org/10.1002/dvdy.175

Bhaskar, D., Zhang, W. Y., Volkening, A., Sandstede, B., & Wong, I. Y. (2023). Topological data analysis of spatial patterning in heterogeneous cell populations:

Clustering and sorting with varying cell-cell adhesion. *Npj Systems Biology and Applications*, *9*(1), 43. https://doi.org/10.1038/s41540-023-00302-8

Georgiou, D., Kotsiantis, S., & Sereti, F. (2026). Topological Data Analysis: Foundations, Algorithms, and Emerging Applications. *Mathematics*, *14*(12), 2205. https://doi.org/10.3390/math14122205

Singh, Y., Farrelly, C. M., Hathaway, Q. A., Leiner, T., Jagtap, J., Carlsson, G. E., & Erickson, B. J. (2023). Topological data analysis in medical imaging: Current state of the art. *Insights into Imaging*, *14*(1), 58. https://doi.org/10.1186/s13244-023-01413-w
